# What do neuronal engulfment sites reveal about individual microglia in the developing brain?

**DOI:** 10.64898/2026.12.26.776855

**Authors:** Roberto Navarro Quiroz, Eloina Zárate Peñata, Katherine Escorcia Lindo, Andrea Jaruffe Pinilla, Beatriz Elena De Arco-Rodríguez, Yesit Bello Lemus, Ibeth Luna Rodríguez, Antonio Acosta Hoyos, Lisandro Pacheco Lugo, Leonardo Pacheco Londoño, Nataly Galán Freyle, Cecilia Fernández-Ponce, Noelia Geribaldi-Doldán, Ismael Sánchez-Gomar, Elkin Navarro Quiroz

## Abstract

During brain development, microglia engulf dying neurons at their branches or cell body (soma). When branch engulfments decrease and soma engulfments increase, how many individual cells must show both changes? In this exploratory reanalysis, we compared six cell records per hour in each of three developing zebrafish before and during photoactivation of PST-1, a microtubule destabilizer. Across fish, branch engulfments fell from 42 to 15 and soma engulfments rose from 15 to 38. Both changes occurred in each fish. We enumerated possible matches across hours within each fish. If the same 18 cells were recorded twice, five to 14 had to show both changes. If 13 appeared twice and only 11 engulfed neurons in both hours, it was possible for none to show both changes. If all 13 engulfed neurons in both hours, at least two had to show both changes. We identified six records whose continuity, still unverified, would guarantee at least five cells with both changes. Counts can guide which cells to track. Assessing tissue clearance also requires measuring how long dying neurons await removal.

## Introduction

During brain development, some neurons die by apoptosis. Microglia, the resident immune cells of the brain, help remove these neurons. A microglial cell can surround a dying neuron at the tip of an extension, here called a branch, or directly at its cell body, the soma [1]. Counting the neurons engulfed in an hour measures the collective activity of the microglia under observation. To learn how individual cells share this task, we also need to know where each engulfment occurs and which cell performs it.

Möller and colleagues studied this process in zebrafish embryos. When they activated photostatin-1 (PST-1) with light to destabilize microtubules, microglia lost extensions, became rounder and moved more. The proportion of engulfments at branches also fell [1]. In one fish, designated C here, the total changed little between the hour before photoactivation and the hour of activation. It rose from 21 to 22. Yet branch engulfments fell from 16 to eight and soma engulfments rose from five to 14 [1]. How many individual cells had to show both changes?

Cell shape may constrain which neurons a microglial cell can reach. In turn, what the cell has engulfed may affect its shape. In zebrafish, altering contractility changes process dynamics and migration [2]. In another zebrafish study, loss of the NPC1 protein enlarged a compartment that receives engulfed material and led to an amoeboid morphology dependent on efferocytosis, the uptake of dying cells [3]. Distinguishing these directions requires knowing what happened first and in which cell.

The neurons available to a microglial cell can change even if the cell retains the same shape. In the developing zebrafish brain, altering apoptosis changed the entry and positioning of microglia [4]. A branch may lose access to a target when it retracts, but the soma may then approach that neuron. A count at the soma alone cannot tell us whether the cell moved closer, a different neuron became available or another cell took over.

Contact with a neuron does not ensure engulfment. In zebrafish, microglia deficient in BAI1 or TIM-4 could recognize dying neurons despite defects in forming, transporting or stabilizing phagosomes [5]. The microglial membrane extends around the neuron to form a phagocytic cup. When the cup closes, the engulfed material is enclosed in a phagosome. Further processing depends on fusion with lysosomes [6]. Counting completed engulfments therefore leaves open how many attempts occurred and how long the engulfed material persisted.

Two cells can complete the same number of engulfments for different reasons. One might have more dying neurons within reach of its soma. Another might reach fewer neurons but close a larger fraction of the cups it forms. Distinguishing these explanations would require measuring the distance to nearby neurons before contact and following each cup until it closes or the attempt ends [1,2,5].

A larger share of engulfments at the soma need not mean more engulfments at that site. Suppose a cell completes one soma engulfment in each hour while its branch count falls from two to zero. The soma share rises from one third to the entire count, even though the soma count stays at one and the cell total falls from three to one.

Möller and colleagues described the collective shift in engulfment site [1]. Here we use counts per cell to determine the minimum and maximum numbers of cells that could have engulfed fewer neurons at branches and more at the soma. We varied assumptions about which cells were recorded in both hours and asked which identities would suffice to narrow these bounds. We also calculated how many failures could explain the counts with unchanged numbers of attempts per site. Finally, we examined whether archived images, event marks and tracks [7,8] allowed us to attribute engulfments to cells that became rounder.

## Results

### In all three fish, branch engulfments fell and soma engulfments rose

In fish A, B and C, branch engulfments fell from 12 to six, 14 to one and 16 to eight, respectively. Soma engulfments rose from three to ten, seven to 14 and five to 14 (Fig. 1a). Total counts rose by one in A and C and fell by six in B. Branches accounted for 42 of 57 engulfments before activation and 15 of 53 during activation. Among the 17 records per hour with at least one engulfment, the number with only soma engulfments rose from zero to eight (text following Supplementary Table S7). Even after removing one row per hour and reclassifying one retained event per fish, soma counts rose by at least three in A, two in B and three in C. In A, removing the two rows alone could erase the branch decline (Supplementary Data 3).

**Figure 1.**
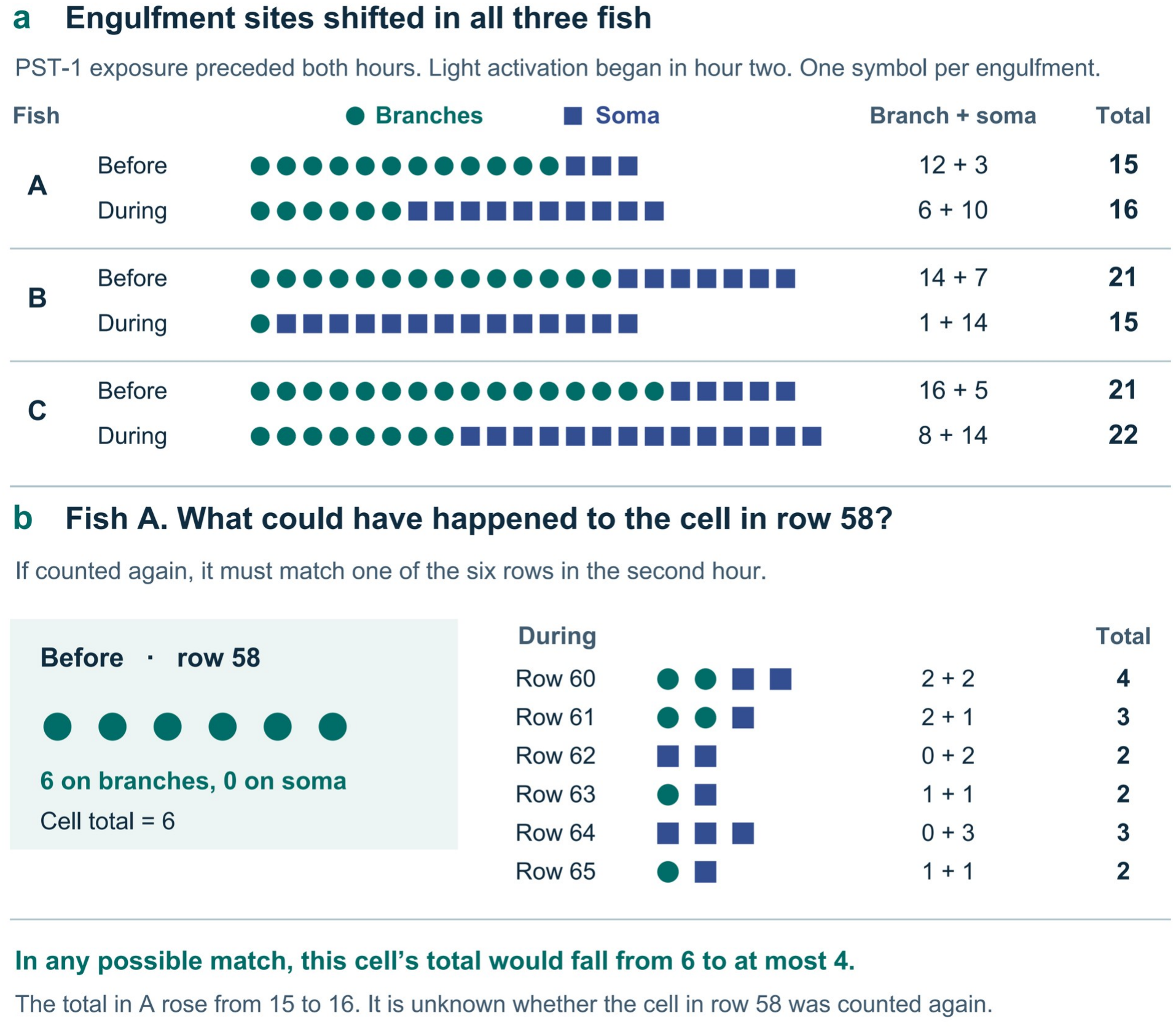
Fish and cell totals can change in opposite directions. (a) Six cell records per fish per hour. Embryos were exposed to PST-1 before both hours. Photoactivation began in the second hour. Each symbol marks one engulfment recorded in the first frame after cup closure. Circles indicate branches and squares the soma. Symbols are grouped by site, without temporal ordering. (b) If the cell in row 58 of fish A was counted again, it must match one of the six second-hour rows. Every possible pairing gives fewer branch and more soma engulfments. Source [1], Fig. 3, source data 4.

Each worksheet row gives the engulfment counts of one cell in one hour. Each fish contributed six rows per hour. Pairing two rows means assuming that they describe the same cell. What can we infer without knowing which later row belongs to a particular cell? In fish A, one cell had six branch engulfments and none at the soma. Every second-hour row had at most two branch engulfments and at least one at the soma. None of those six rows totalled more than four engulfments. If that cell was counted again, every possible match requires both changes. Its total would have fallen from six to at most four while the fish total rose from 15 to 16 (Supplementary Table S4). Figure 1b shows all six possible matches for row 58.

If all 18 cells were recorded twice, at least one in A, two in B and two in C had to show both count changes. Across fish, the possible total was five to 14 (Table 1). But an identified cell can have no engulfments. One record in A had none in the first hour and one in B had none in the second. Only 16 cells would therefore have a defined soma share in both hours.

**Table 1.** Possible changes by number of cells recorded and active in both hours.

| **Recorded twice** | **Active in both hours** | **Higher soma share** | **Fewer on branches, more at soma** |
|---|---|---|---|
| **13** | 11 | 8–11 | 0–11 |
| **13** | 12 | 9–12 | 1–12 |
| **13** | 13 | 10–13 | 2–13 |
| **18** | 16 | 13–15 | 5–14 |

Each row represents a scenario for the three fish. A cell recorded twice contributed one record per hour, even if the two records cannot be linked. A cell active in both hours had at least one engulfment in each. The last two columns count cells. The third compares the fraction of engulfments at the soma and the fourth compares the two site counts separately. Each range gives the extremes for that criterion without assigning probabilities (Supplementary Table S9).

The worksheet repeats cell numbers 1–6 within each fish in both hours. If each number denoted the same cell across hours, 11 cells would show both changes (three in A, four in B and four in C). Swapping two second-hour labels in one fish would give 10 to 12. These scenarios depend on unverified identities.

Why consider 13 cells? This is the largest number that could appear twice without any cell showing both changes. With 14, at least one must show both. If 13 appeared twice, five rows in each hour would remain unpaired. If 11 of the 13 engulfed neurons in both hours, none need have shown both count changes. If 12 did, at least one had to show both. If all 13 did, at least two had to do so.

Would checking that selected cells were counted twice suffice without reconstructing every pair? Under the published site labels, initial row 58 in A and later rows 36 and 37 in B and 51 in C require both changes with any counterpart in the same fish. In C, later rows 46 and 47 exceed every initial soma count and each has one branch engulfment. Only one initial row has so few branch engulfments. Thus, if the cells in these six records also appear in the other hour, at least five made both changes. Allowing one site reclassification across the series lowers the minimum to four. Selection was exploratory. All six inclusions remain unverified (Supplementary Data 3).

A larger soma share can accompany a smaller total. If rows 39 and 48 in C belonged to one cell, it would have one soma engulfment in each hour. Its share would rise from one third to one because branch engulfments fell from two to zero. Under full continuity, every pairing requires at least three cells with a rising soma share and a falling total, at least one per fish. Reclassifying the site of any single engulfment leaves at least two such cells across the three fish (Supplementary Table S9).

Consider again fish C, with 21 and 22 engulfments. In both pairings in Supplementary Table S7, the cells in rows 40, 42, 43 and 44 showed fewer branch and more soma engulfments. In one pairing all four kept their totals. In the other all four changed them. Across fish, even with all 18 cells observed twice, anywhere from zero to ten could have shown both site changes while keeping their own totals (Supplementary Table S7).

### Did the number of soma attempts increase, the fraction that succeeded, or both?

In fish B, soma engulfments rose from seven to 14 and branch engulfments fell from 14 to one. Suppose there were 14 attempts per site in each hour. Seven failures at the soma in the first hour and 13 at branches in the second reproduce the counts exactly. Unchanged attempts per site require at least 20 failures in B, 13 in A and 17 in C. These are hypothetical minima if each attempt retains its site and starts and ends within one hour.

What would rule out a constant number of soma attempts in B? If no attempt crossed the hour boundary, at most six first-hour failures would allow at most 7 + 6 = 13 soma attempts, versus at least 14 later. If one soma engulfment marked in the second hour began in the first, counting by onset would give eight versus 13 successes. With at most four initial failures, the maximum would be 8 + 4 = 12 and an increase would still be necessary. Five initial soma failures and none later would already allow 13 soma attempts in each hour. Onsets and failures were unavailable for this series.

In another series from the same study [1], 28 cells completed 323 engulfments in 530 recorded attempts. Branches accounted for more than half the successes in 24 cells. In six, branch successes alone exceeded half of all attempts. If each attempt retained its site, six to 28 cells could have initiated most attempts at branches, depending on the sites of the 207 failures.

Even site totals for each fish might leave the cellular question open. In a hypothetical example with 58 of 105 attempts at branches in the first fish of this series (km162-1), branch attempts could predominate in two cells or in all five. Both allocations preserve successes per site and failures for every cell. Only the sites of failures change. All four fish admitted examples with opposite cellular majorities (Supplementary Table S10 and Supplementary Data 3).

### How often did rounding coincide with a decrease in segmented volume?

To examine cell shape, we moved from counts in fish A–C to four imaging fields (M1–M4). Without assuming a correspondence between the two series, we compared the last five frames with the first five in each ten-frame window. Higher sphericity indicates a shape closer to a sphere. Of 95 worksheet sphericity profiles, 93 uniquely matched all ten archived measurements. In M4 one profile matched nine frames and another lacked an archived counterpart. Of the 93 complete matches, 89 also agreed with the recorded track identifier. All four discrepancies were in M4.

Before photoactivation, cells became rounder in 21 of 46 tracks and segmented volume fell in 24. Both changes occurred in 15. During photoactivation, cells became rounder in 40 of 47 tracks and volume fell in 42. Volume fell in 37 of the 40 tracks with rounding. In the other three it rose by 8.92%, 1.08% and 11.06% (activation rows 3, 17 and 41, respectively).

How much overlap was inevitable? In field M3 during activation, 11 of 12 tracks showed rounding and 11 showed a decrease in volume. Adding those counts must count at least 11 + 11 − 12 = 10 tracks twice. We observed exactly ten with both changes. Before activation only five of 13 showed rounding, so at most five could have shown both changes. In each field, the minimum proportion during activation exceeded the maximum before activation (Supplementary Data 1, bounds_field.csv).

Adding the bounds across fields gave 35–40 possible overlaps during activation and 2–17 beforehand (Table 2). The 37 observed during activation exceeded the minimum by two. Excluding M4 or requiring matching identifiers preserved the separation. Medians preserved the overall separation, although ranges overlapped in M1 and M4. Requiring both changes to exceed 5% gave 23/47 observed overlaps during activation and 2/46 beforehand.

**Table 2.** Tracks with increased sphericity and decreased segmented volume.

| **Criterion** | **Before observed** | **Before possible** | **During observed** | **During possible** |
|---|---|---|---|---|
| **Geometric means** | **15/46** | **2–17** | **37/47** | **35–40** |
| Matching identifiers | 15/44 | 2–17 | 35/45 | 33–38 |
| Omitting field M4 | 14/41 | 2–16 | 31/41 | 29–34 |
| Medians | 20/46 | 8–24 | 32/47 | 28–35 |
| Sixth vs first frame | 14/46 | 3–17 | 37/47 | 35–41 |
| Both changes >5% | 2/46 | 0–4 | 23/47 | 17–26 |

Each fraction shows how many tracks exhibited both changes. The adjacent range gives the possible count for that denominator using the separate counts in each field. Rows use the same recordings. The ranges are arithmetic bounds.

### For two of 15 marks, the nearest cell depended on the reference point

Linking an event to shape requires identifying the cell responsible. Imaging fields M1, M2 and M3 contained 29, 38 and 45 marks. In the counting series, A, B and C contributed 31, 36 and 43 engulfments. There is no verified key across series or events. Comparing the 112 marks with the 110 engulfments can only test a proposed correspondence.

One of the 112 marks, mark 18 in M1, fell on frame 127, outside the two 60-frame movement windows. Of the remaining 111 marks, only 15 coincided in time with both shape and movement measurements, seven before and eight during photoactivation. The cell responsible for each of these 15 events still had to be identified. Thirteen marks lay inside the bounding rectangle of one projected surface and two inside two rectangles. Shifting the assumed onset in M1 two frames later added one mark outside all rectangles.

For each mark we measured the distance to two points on each candidate cell. One was the point tracked to measure movement and the other was the center of the segmented surface. These references identified different candidates for two marks, even when we restricted both calculations to the same candidates.

At mark 17 in M2 (M2.17), both candidates became rounder. Sphericity rose by 6.11% for the nearest movement point and 4.18% for the nearest surface center. A half-pixel shift could change which movement point was closest.

At mark 14 in M3 (M3.14), the choice reversed the interpretation (Fig. 2). Sphericity fell by 5.16% in candidate 3, whose movement point was closer, and rose by 19.41% in candidate 4, whose surface center was closer. Both decreased in segmented volume. The references disagreed at all nine lateral positions examined. The measurements span frames before and after the mark.

**Figure 2.**
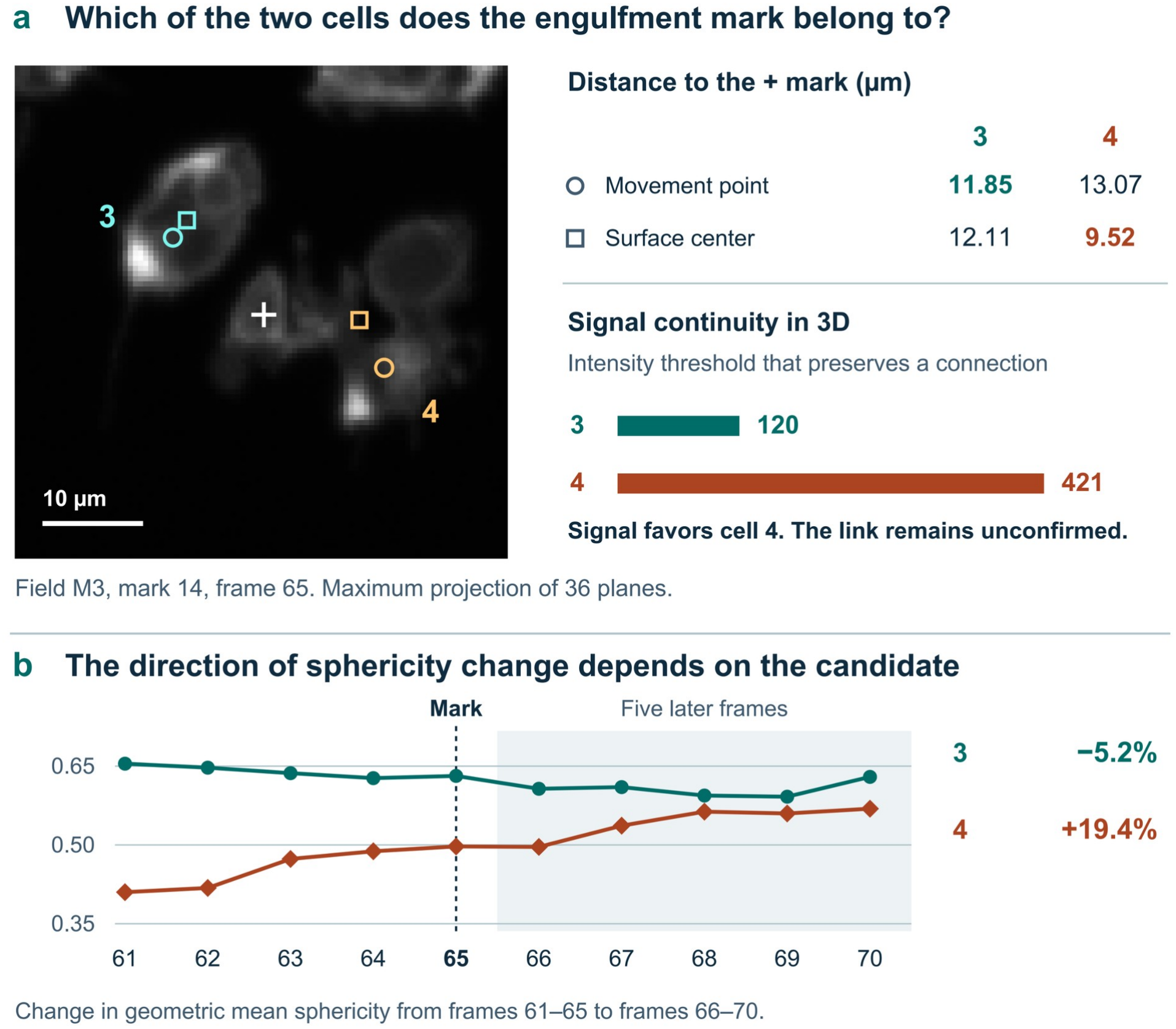
Sphericity rises in one candidate cell and falls in the other. (a) Field M3, mark 14, frame 65. Linear maximum projection of 36 planes. Cross, engulfment mark. Circles, movement points. Squares, surface centers. The highest intensity threshold retaining a six-neighbor 3D path favors candidate 4 (421 versus 120, original units). Optical continuity leaves identity unresolved. (b) Points show sphericity. Percentages compare geometric means in frames 66–70 with 61–65. All five shaded frames follow the mark, precluding a prospective interpretation. Images [7] and tracks [8].

### At M3.14, the fluorescence path to candidate 4 persisted at a higher threshold

We selected M3.14 for examination of the optical planes because the assignment reversed the direction of shape change. All 9,216 pixels of each reconstructed projection matched the corresponding movie crop at frames 64–66. As we raised the intensity threshold, the path from the mark to candidate 3 broke above 120 units. The path to candidate 4 persisted up to 421. Allowing diagonal neighbors gave thresholds of 121 and 424, respectively. The difference favored candidate 4 by 301–303 units across all 54 combinations of position and neighborhood. These are repeated checks on one mark. Signal continuity cannot unambiguously identify a cell membrane.

Could signal continuity reproduce the published counts? In the projected fields with four neighbors, 103 of 111 marks had a single candidate with the highest connection threshold. For seven of those 103, including M3.14, that candidate differed from the nearest one. Eight marks were tied.

Using the provisional links between M1–M3 and A–C, we compared branch and soma counts for each label and hour. Both counts had to agree for a record to match. Proximity reproduced 19 of 36 records. Across all 256 ways of resolving ties, four-neighbor connectivity reproduced 19–21 records. With eight neighbors, 19 to 23 records matched across 768 assignments. Reversing the provisional codes for branch and soma reduced agreement to six or seven of 36 records with four neighbors.

When we required agreement in both hours for the same label, proximity reproduced four of 18 labels. Connectivity reproduced two to four labels with four neighbors and two to six with eight. Different event assignments can yield identical counts.

## Discussion

In all three fish, microglia engulfed fewer neurons with branches and more with the soma. Did the same cells make both changes? If all 18 cells were counted twice, at least five did. With 13 cells counted twice, the minimum rises from zero to two as the number engulfing neurons in both hours rises from 11 to 13. The share of engulfments at the soma raises a different question. With all 18 cells counted twice, that share had to rise in at least one cell per fish that engulfed fewer neurons overall (Tables 1 and S9). Whether cells that changed engulfment sites also became rounder remains open.

Möller et al. reported comparable engulfment rates across conditions and described migration toward neurons during activation [1]. Hourly counts cannot distinguish pre-existing branches from any formed after activation. Our analysis identifies a further ambiguity. Even knowing which four cells in the example for C showed both count changes would leave open whether they maintained individual counts. A verified link from row 40 to 47 would establish that at least one cell retained six engulfments while shifting from six at branches to one at a branch and five at the soma (Supplementary Table S7).

Following the same cells matters even when the number of records is unchanged. Fate mapping in developing zebrafish has documented death of phagocytic microglia and uptake of their remnants by other microglia [9]. Here, simply entering or leaving the imaged region could change which cells were counted. Our bounds accommodate incomplete overlap without assigning a cause or assuming that cell death occurred during these two hours.

Site, cell and time answer different questions. To assess soma initiations in B, the first priority is to check cups open across the hour boundary. Once timing is resolved, a failure count may suffice to rule out unchanged attempts. Even with total attempts per hour, two explanations with different site allocations fit A (Supplementary Table S6). Attributing a change to a particular cell requires linking its attempts, including aborted attempts, to that cell. The number of neurons within reach before contact remains another possible explanation.

A separate comparison in Möller et al. illustrates why attempts and successes matter. Perturbing signaling involved in centrosome positioning yielded fewer successful engulfments despite attempt counts described as comparable to controls (Fig. 8E,F of [1]). That observation distinguishes contact from engulfment. It neither establishes equal attempt rates nor supplies missing failure counts for the PST-1 series.

In the separate attempt series from the same study, two cells in one fish each completed ten engulfments over two hours. One took 12 attempts and the other 18. In 14 of 49 comparable pairs, the cell with more engulfments completed a smaller fraction of its attempts. Random allocation of successes within fish and duration gave 13.73 expected reversals (Supplementary Table S5). This provides little basis for ranking cells by intrinsic efficiency. Recording which neurons were within reach of each cell before contact would help distinguish access from completion.

What did tracking cell shape add? The separate counts in each field already required at least 35 tracks with both changes during activation. We observed 37. The joint frequency alone tells us little about whether biological coupling grew stronger. Individual tracks revealed the three cases in which cells became rounder while their segmented volume increased.

Scaling every length by the same factor preserves sphericity. If sphericity rises while volume falls, surface area must fall by definition. This relationship also holds for geometric means over the same frames. It need not hold for medians. Counting all three changes as independent evidence would overstate the result. Thin extensions might retract, cross a segmentation boundary or become too dim to detect. Segmented volume alone does not quantify cellular material or engulfed cargo. Engulfed material can be reorganized within intracellular compartments [3,10], and digestion is a distinct step in neuronal clearance [11].

A relevant compartment is the gastrosome, where engulfed material accumulates [10]. In human microglia-like cells transplanted into zebrafish, its size varied with neuronal death [12]. The volume of the entire segmented cell cannot tell us how much of it the gastrosome occupies. Furthermore, disrupting cathepsin B led to accumulation of undigested material and fewer phagocytic events [11]. This raises the possibility that processing one cargo affects subsequent uptake. Our records cannot test that sequence. A change in shape before contact could itself follow an earlier engulfment.

At M2.17, changing the candidate preserved the direction of shape change. At M3.14, it reversed the direction. Optical continuity favors candidate 4, but movement, geometry, annotation order and fluorescence derive from related recordings. Agreement among them cannot replace direct observation of phagosomal closure and its connection to a particular soma. The full-field comparison shows why this selected case is insufficient to justify automatic reassignment across a study.

The shape window includes frames after engulfment. Testing whether sphericity anticipates the site of engulfment would require measuring it before contact. In new fish we would compare errors in estimating the probability of soma engulfment with and without that measure, retaining the same information on target position, prior cargo and activation phase. Movement in another fish, KM203 [1,7], illustrates why identity and timing matter. After deactivation, seven of 14 tracks exceeded their baseline mean distance per step when linked by list position and nine did so using archived links. The effect of including individual history on estimation error depended on the interval (Supplementary Tables S3 and S8).

Four fields contributed geometry and three fish contributed site counts. Activation always came second. The imaged regions varied and the minimum object size filter changed in three fields. In M3 it remained at ten voxels, but the region still changed. We used the deposited segmentations.

We inspected original optical planes only in the selected region. A different annotation frame, unresolved axial overlap or touching membranes could alter the attribution. The published counts and archived marks differ in number and have no verified event-by-event key. We cannot estimate an error rate for the original annotations.

The cell that first encloses a neuron can differ from the cell that removes its contents. In the zebrafish optic tectum, radial astroglia enveloped dying neurons before microglia removed their contents [13]. In the developing retina, imaging revealed cargo transfer involving Müller glia and microglia [14]. In zebrafish mutants in which microglia failed to develop, Müller glia carried a greater load of apoptotic material [15]. These observations suggest following the same neuron across contacts with different cells. Whether such transfers occurred in the recordings analyzed here remains unknown.

In the optic tectum, Barber et al. measured the interval from formation of the astroglial structure to first microglial contact and the interval from contact to its dispersal. The medians were 21 and six minutes, respectively [13]. These glial transfer times cannot be assigned to cup closure in fish B. The useful comparison is to distinguish waiting for contact from subsequent handling.

The interval from the onset of apoptosis to removal offers a tissue-level test. In the developing retina, inhibition of P2RY12 signaling delayed removal [16]. A similar hourly count could coexist with longer waits if more neurons entered apoptosis. In a zebrafish model of brain injury, impaired debris clearance increased secondary neuronal death [17]. That study measured a consequence of delayed removal that our developmental records cannot establish.

Which link is worth checking first? Betjes et al. estimated the probability of error for individual tracking links in organoids [18]. Here we ask how much a different link would change the conclusion. In fish A, confirming that the cell in initial row 58 was included in the second count would establish that it made both changes, even without identifying its later row. At M3.14, by contrast, the direction of shape change depends on which candidate cell is chosen.

Fish A and C had similar totals across hours. In fish B the total fell from 21 to 15. Within a fixed tissue volume, each new neuron awaiting removal adds to the outstanding load and each completed removal subtracts from it. Material moving into or out of the field must also be counted. Under comparable demand, longer waits or more neurons awaiting removal would challenge preserved clearance even with stable hourly engulfment counts. Engulfment counts per cell constrain how many microglia engulfed fewer neurons at branches and more at the soma. Determining whether dying neurons were removed as quickly would require following each neuron from the onset of apoptosis to removal.

## Methods

### Study design and source records

This exploratory secondary analysis used the worksheets for Figs. 1F, 1J, 3C and 3H–I of Möller et al. [1], deposited microscopy and annotation files [7], and the accompanying movement records [8]. We used existing observations of fluorescently labeled microglia in developing zebrafish (*Danio rerio*). We collected no new specimens and conducted no animal procedures. The original investigators describe animal handling and report using embryos younger than four days after fertilization [1]. The analysis questions emerged during inspection of the public data. No inferential analysis was preregistered.

Figure 3A of Möller et al. [1] shows 1.5 h of PST-1 exposure before imaging. Microscopy filenames [7] indicate 1.5 or 2 h. We used the onset of photoactivation as the time reference without assuming a uniform preincubation time. Imaging used 561 nm light in the first hour and 561 and 405 nm light in the second to activate PST-1. We used six cell records per fish per hour, including zeros. We retained the original classifications of branch-mediated engulfment and direct engulfment at the soma. Vehicle records lacked equivalent paired windows. This temporal comparison does not estimate an effect against a concurrent untreated group.

Within each fish we paired first-hour rows with second-hour rows without reusing any row. For each assumed number of shared cells, we tried every possible pairing and retained the lowest and highest counts of cells meeting each criterion. A double change required strictly fewer branch and strictly more soma engulfments in the same pair. We retained fish identity and varied the number of shared cells. We examined selected first-hour subsets, allowed one event to change site classification and checked whether individual totals rose and fell within the same fish (Supplementary Tables S2 and S4). For cells with both count changes, we counted equal totals and totals differing by at most one event separately (Supplementary Table S7). As a post hoc check, we matched equal numbers in column C within fish and tested 45 single swaps of second-hour labels, 15 per fish (Supplementary Data 3, check_labels.py).

In a post hoc analysis we also fixed the number of pairs with positive totals in both hours. We compared soma shares by cross-multiplication, counted increases accompanied by falling or rising totals, and checked the extrema independently by covering all pairs that could violate each criterion with the fewest possible worksheet rows. Each row can occur in at most one matched pair. We varied the site of one event at a time without changing totals and checked conditional arithmetic in Lean (Supplementary Table S9).

In post hoc analyses we removed one row per hour in all possible ways and reclassified one retained event per fish. We also searched for rows whose presence in both hours would force five double changes. For unchanged attempts at a site, each hour requires at least the larger of the two success counts there. We subtracted observed successes and summed minimum failures over hours and sites. This assumes complete records without open episodes, site switches or events shared between hours. In the attempt series from Fig. 1 of Möller et al. [1], we counted each recorded failure as one unsuccessful attempt (Supplementary Data 3). Möller et al. marked successful events in the first frame after cup closure and aborted attempts in the second frame of cup formation [1]. A mark does not date the onset of the attempt or subsequent digestion. For the PST-1 series, we reassigned soma successes to their hour of onset under varying numbers of episodes spanning the hour boundary. We kept sites fixed, classified failures by onset and assumed the outer boundaries were resolved. Crossing counts are hypothetical.

In the attempt series we enumerated allocations of failures to branch or soma, fixing successes per site and total failures per cell. A majority requires more than half. To illustrate fixing site totals per fish as well, we chose a 55% branch share after inspection, rounding the count to the nearest integer. In this example sites had to differ by at least two attempts per cell. We examined every possible site total (Supplementary Table S10).

For Fig. 1 of the original study [1], we summed successes and failures per cell and compared every pair within fish and recording duration. Holding attempts per cell and successes per fish and duration fixed, we calculated the expected number of reversals assuming that every allocation of successes to those attempts was equally likely. A reversal occurred when the cell with more engulfments completed a smaller fraction of its attempts. Pairs share cells (Supplementary Table S5). In KM203, we estimated mean three-dimensional distance per step in two subsequent blocks from one time origin. We added the half-current rule after examining initial errors (Supplementary Table S8).

A, B and C identify count records KM188 Exp2 F2, KM190 Exp5 F1 and KM190 Exp5 F2. M1– M4 are image fields originally coded A–D in geometry files. M1 is labeled KM188 Exp1 in morphology and fish 1 in movement. KM190 movement files specify Exp3. M4 denotes KM191. We compared numbered maps with projected frames, transformed positions using field centers and pixel calibration, and checked reciprocal nearest neighbors across the hour boundary. Only to compare marks with worksheet counts did we test provisional links between M1 and A, M2 and B, and M3 and C. Shape and count analyses can stand separately.

### Following shape and size within each window

We read the saved Imaris object tables and track membership from eight image files. We used the last ten frames before activation and the first ten during activation, sampled at approximately one-minute intervals. We required a single surface measurement per frame and a unique match to the ten sphericity values in the appropriate worksheet block, allowing an absolute rounding difference of 0.00000051 per value. We then compared the worksheet track identifier with Track0 in the archive. We repeated the analyses using only matching identifiers and again excluding M4.

Sphericity is the area of a sphere of equal volume divided by the measured surface area [1]. Within a track, we divided the geometric mean of each measurement in frames 6–10 by that in frames 1–5. Rounding meant a sphericity ratio above one and volume decrease a volume ratio below one. We repeated the contrasts using medians, frame 6 versus frame 1, and geometric mean changes exceeding 5% in both directions of interest. The 5% margin illustrates sensitivity to small changes. It is not a calibrated detection threshold.

### What the two counts alone require

For each field and window we retained the number of complete tracks n, the number that became rounder r and the number with lower volume v. We temporarily removed the link between the two change indicators after computing each change on its own trajectory. The overlap cannot exceed the smaller count. If r + v exceeds n, at least r + v − n tracks must be counted twice. Thus the possible overlap ranges from max(0, r + v − n) to min(r, v). Every integer in the interval gives a nonnegative two-by-two table. We added the bounds across fields without exchanging records between fields.

These limits describe binary tables with fixed margins. They are neither confidence intervals nor probabilities. They do not assume that sphericity and volume are independent. We verified the bounds by enumeration and in Lean 4.19.0. Tracks are clustered within imaging fields, and cells may recur across windows. Our target is the observed recordings. We report counts by field and do not treat tracks or image marks as independent animals.

### Linking image marks to candidate cells

The original study marked completed events in a maximum intensity projection at the first frame after phagosomal closure [1]. We provisionally numbered XML frames from 1. We numbered marks in file order within each field, across annotation types. We compared their timing with the shape measurement windows. For M1 we also tested activation starting at frame 63 instead of 61. We compared each position with the bounding rectangles of the projected models. A bounding rectangle includes empty space, so enclosing a mark cannot establish which cell produced it.

We compared the closest tracked movement point and the closest center of a segmented surface in the image plane. For each surface track we used the movement track with the smallest median three-dimensional distance over ten frames. We checked that the nearest selected surface had the same closest movement track at each frame and that the choice by median distance was reciprocal. We repeated the comparison with both references restricted to the same candidate set and after shifting marks by half a pixel in each direction. Numbered labels come from the original maps. We did not assign cells using the capture counts.

### An optical check and its limits

We selected mark 14 in field M3 (M3.14) after seeing that the two reference positions led to opposite changes in sphericity. After visual inspection we quantified fluorescent continuity in a 96 × 96 pixel region across 36 optical planes centered laterally on the mark. We compared each maximum projection pixel with the deposited movie. At the marked coordinates we selected the brightest plane. For each candidate movement point, we found the highest raw intensity threshold that preserved a connected path from that voxel to the point. At the next integer level we verified disconnection. A higher value indicates a path with a brighter weakest link. Cells bearing the same fluorescent marker can touch or appear continuous because of optical blur.

We used face-sharing voxels and then included edges and corners. At each of nine lateral positions within one pixel per axis, we found the brightest plane and tested it and both adjacent planes. Two neighborhoods, nine positions and three planes gave 54 comparisons. We also examined adjacent frames at fixed lateral coordinates.

In full-field projections we included all movement tracks spanning the 60 frames of each hour. We used four neighbors per pixel and then eight. Unnumbered candidates remained eligible for spatial assignment, but their events did not contribute to the six numbered labels. We enumerated all tied choices. Assuming first that type 1 denoted branch engulfment, we compared both counts per label and hour with the worksheet and repeated the analysis with the codes reversed. We examined annotation order separately as a possible recording convention (Supplementary Data 1).

### Computational verification

OpenAI Codex (GPT-6) assisted in framing the analysis, examining source files, writing code, checking annotations, drafting, translation, editorial review and verification with a second implementation. The original Python 3.10.20 scripts generated the initial results and plotted the measured optical signal. The microscopy panel shows the measured projection with graphical annotations. No generative image model produced or altered the microscopy data. The original computational checks included repeating extraction from cached byte ranges, recalculating tables and comparing files by SHA-256. Supplementary Data 1 details code, parameters, sources, versions and checks. These tests assess computational reproducibility. There is no independent reference standard for the cell assignments. We used Python 3.12.16 with Codex assistance for the additional worksheet comparisons and bilingual checks.

## Code availability

Supplementary Data 1 contains image analysis scripts, source_rows.csv, a formal proof, versions and reproduction instructions. Supplementary Data 2 covers movement, identity, counts and attempts. The continuidad, historia and actividad folders reproduce Supplementary Tables S7, S8 and S9, respectively. Supplementary Data 3 contains worksheets, inclusion checks and sitios.py for Supplementary Table S10. Supplementary Data 4 reproduces the current Figs. 1 and 2 from extracts of Supplementary Data 1 and 3. Earlier plotting scripts reproduce earlier versions.

## Data availability

We used Fig. 1 source data 2 and Fig. 3 source data 1, 3 and 4 from Möller et al. [1]. Images and annotations are available from the BioImage Archive under S-BIAD564 [7]. Movement records are in the authors’ repository [8]. Supplementary Data 1 contains derived tables, numerical image extracts, file identifiers and source manifests. Supplementary Data 2 includes the KM203 links, attempt records and sensitivity analyses.

### Source data and movement code

[eLife](https://elifesciences.org/articles/82094) · S-BIAD564 · [GitHub](https://github.com/max-brambach/microglia_centrosome/tree/b588b46398af76b96a3a69bb59b8e64852adda6c)

## Acknowledgements

We thank the original study teams for making their observations and annotations available.

## Funding

This work was supported by the General System of Royalties of Colombia (Sistema General de Regalías, SGR) under the research project code BPIN 2024000100078 (Ómicas Colombia, Lisandro Pacheco Lugo).

## Author contributions

All authors contributed to the critical interpretation of the findings and to the review and revision of the manuscript. Elkin Navarro Quiroz conceived the study and prepared the initial draft, which was subsequently developed through the collective contributions of the coauthors. Lisandro Pacheco Lugo secured funding.

## Additional information

### Competing interests

The authors declare no competing interests.

### Supplementary information

Supplementary information. Supplementary Tables S1–S10 and Supplementary Fig. S1.

Supplementary Data 1. Engulfment counts, shape tracks, alternative mark assignments, code and checks.

Supplementary Data 2. Analysis files for movement, cell identity and attempts. The actividad folder reproduces Supplementary Table S9.

Supplementary Data 3. Cell inclusion, attempts and hypothetical allocation of failures to sites. Supplementary Table S10 addresses onset timing and failures per cell.

Supplementary Data 4. Code and extracts for the current Figs. 1 and 2.

## Notes

https://uk1s3.embassy.ebi.ac.uk/bia-integrator-data/pages/S-BIAD564.html

### Competing Interest Statement

The authors have declared no competing interest.

