## Supplementary Information for "What do neuronal engulfment sites reveal about individual microglia in the developing brain?"

**Short title Where microglia engulf dying neurons**


Roberto Navarro Quiroz[1,2], Eloina Zárate Peñata[3], Katherine Escorcia Lindo[3], Andrea Jaruffe Pinilla[3], Beatriz Elena De Arco-Rodríguez[3], Yesit Bello Lemus[3], Ibeth Luna Rodríguez[3], Antonio Acosta Hoyos[3], Lisandro Pacheco Lugo[3], Leonardo Pacheco Londoño[3], Nataly Galán Freyle[3], Cecilia Fernández-Ponce[4,5], Noelia Geribaldi-Doldán[5,6], Ismael Sánchez-Gomar[4,5], Elkin Navarro Quiroz[3,*]

1 Center for Research in Critical Dynamics, Barranquilla 080002, Colombia

2 Facultad de Ingeniería, Tecnológico de Antioquia—Institución Universitaria, Medellín 050036, Colombia

3 Centro de Investigaciones en Ciencias de la Vida (CICV), Facultad de Ciencias Básicas y Biomédicas, Universidad Simón Bolívar, Barranquilla 080002, Colombia

4 Department of Biomedicine, Biotechnology and Public Health, Faculty of Medicine, Universidad de Cádiz, 11003 Cádiz, Spain

5 Instituto de Investigación e Innovación Biomédica de Cádiz (INiBICA), 11009 Cádiz, Spain

6 Department of Human Anatomy and Embryology, Faculty of Medicine, Universidad de Cádiz, 11003 Cádiz, Spain

* Correspondence elkin.navarro@unisimon.edu.co ORCID 0000-0001-7567-6409


#### Supplementary information / Reading guide

Tables S1 and S2 identify cells to look for in both hours. Table S3 examines links between movement tracks. Table S4 tests whether cells in one fish must show opposing changes.

#### Observations and constructed examples

Table S5 compares cells with equal counts in another series. Table S6 holds the counts for fish A fixed and constructs two hypothetical allocations of attempts. Each section identifies the relevant source records. Table S7 returns to fish C. Table S8 asks whether past movement helped anticipate the next block in another fish. Table S9 distinguishes shared cells from those with engulfments in both hours. Table S10 examines onset timing and the site of failed attempts. Its first fish (km162-1) belongs to the separate attempt series, distinct from counts A–C.

### Which cells should we look for in both hours?

Fish C had 21 engulfments in the first hour and 22 in the second. The totals are similar. How many cells would we need to recognize to establish that at least one engulfed fewer neurons on branches and more at the soma?

#### Table S1. Counts in fish C before and during PST-1 activation

| Hour | Source row | On branches | At the soma |
| --- | ---: | ---: | ---: |
| Before | 39 * | 2 | 1 |
| Before | 40 * | 6 | 0 |
| Before | 41 | 1 | 1 |
| Before | 42 | 2 | 2 |
| Before | 43 * | 2 | 1 |
| Before | 44 * | 3 | 0 |
| During | 46 | 1 | 3 |
| During | 47 | 1 | 5 |
| During | 48 | 0 | 1 |
| During | 49 | 5 | 0 |
| During | 50 | 1 | 2 |
| During | 51 | 0 | 3 |

* Four cells of interest in the first count. Each row represents one cell in one hour. Row order does not establish identity across hours.

#### Four cells, two possible exceptions

Cells in rows 39, 40, 43 and 44 started with at least two branch engulfments and at most one soma engulfment. In the second hour, rows 46, 47, 50 and 51 recorded at most one branch engulfment and at least two soma engulfments. Any pairing between these two sets satisfies both changes.

Only rows 48 and 49 could avoid this conclusion. If the four initial cells were included in the second count and each occupied a different row, at least two had to show both changes. If any three of the four were counted again, the minimum is one.

A possible pairing that attains the minimum of two is 39 with 46, 40 with 47, 43 with 48 and 44 with 49. The first two pairs meet both criteria. In the third, the soma count remains at one. In the fourth, the branch count increases. These matches are hypothetical.

#### Source and row identifiers

Möller K. et al. **eLife 11, e82094 (2022)**. **Figure 3H–I, source data 4**. First sheet, Km187_DMSO_Fish1, block km190-Exp5-Fish2. BM denotes branch engulfment and NBM direct engulfment at the soma. Row numbers start at one in the full worksheet.

### What if one site classification changes?

After examining the data, we looked for subsets whose inference would withstand one reclassification. We allowed a single engulfment to move from branch to soma or vice versa in one row of either hour. The total per cell per hour stayed fixed and counts could not be negative.

#### Table S2. Cells in each subset that would show both changes

| Fish and initial rows | Minimum | Maximum | Minimum with one reclassification |
| --- | ---: | ---: | ---: |
| A 58 | 1 | 1 | 0 |
| C 40, 44 | 1 | 2 | 0 |
| C 39, 40, 43 | 1 | 3 | 0 |
| C 39, 40, 44 | 1 | 3 | 1 |
| C 39, 43, 44 | 1 | 3 | 0 |
| C 40, 43, 44 | 1 | 3 | 1 |
| C 39, 40, 43, 44 | 2 | 4 | 1 |

Each row assumes all listed cells entered the second count. Only changes within that subset are counted. The last column takes the lowest value across allowed assignments and reclassifications. Row 58 belongs to block km188-Exp2-Fish2.

#### Why the third cell matters

If rows 40 and 44 are matched to 48 and 49, respectively, only the first pair meets both criteria. Reclassifying one event in row 40 changes its counts from 6 and 0 to 5 and 1. The soma count would stay at one across hours. If row 39 or 43 is also confirmed, at least one case survives any single reclassification.

#### Reproducing the counts and testing the assumption

In source_rows.csv in Supplementary Data 1, sheet_row identifies the row. For each subset, enumerate every assignment of initial rows to distinct second-hour rows in the same fish. Count pairs in which BM decreases and NBM increases. Four rows allow $6 \times 5 \times 4 \times 3 = 360$ assignments. Repeat for each possible reclassification and retain the bounds in Table S2.

Applying these bounds requires linking each selected initial row to a physical cell and confirming its inclusion in the second count. Connecting engulfment to shape also requires linking phagosome closure to a track. These links remain unverified. The test does not cover duplicates, assignment to the wrong cell or multiple errors.

### What changes when tracks are linked?

In a separate experiment by Möller et al., one fish (KM203) contributed 14 tracks. We compared mean speed before PST-1 activation (PRE), during activation (ON) and after deactivation (OFF). The lists remain fixed. What changes is which segments we assign to the same track.

#### Table S3. Two ways to match segments across the three full phases

| Comparison | List position | Archived links |
| --- | ---: | ---: |
| Strict maximum in ON | 14/14 | 14/14 |
| OFF speed above PRE | 7/14 | 9/14 |
| OFF closer to PRE than ON | 14/14 | 12/14 |
| Rank sums for PRE, ON, OFF | 21, 42, 21 | 19, 42, 23 |

List position pairs entries by their order in each phase. Closeness uses absolute differences from PRE. We ranked speeds from 1 to 3 within each triplet, lowest first. List position reproduces the published rank sums without establishing the authors’ pairing.

The change from seven to nine masks six reversals in the sign of OFF minus PRE. With archived links, four differences became positive and two became negative (PRE positions 1, 4, 5, 6, 8 and 12).

#### From worksheet to links

All 42 path lengths matched segments in Scene8/Content/Points1 by identifier. The largest discrepancy was below 0.00005 µm. All 1,137 points matched Points0 exactly by frame and XYZ coordinates. Points0 provided 14 links at each transition. We analyzed the first 60 of 80 frames. Clock jumps at segment boundaries preclude assuming exact elapsed times.

We divided lengths by 30, 10 and 20 nominal minutes. For the ninth entry (PRE segment 1000000008, linked track 1000022116), speeds were 1.2484, 1.2524 and 0.7283 µm/min. Dividing by 29, 9 and 19 intervals preserved all three counts in the archived links column.

#### Sensitivity to the time window

Each nonoverlapping block contained ten frames and nine steps. Three PRE, one ON and two OFF blocks gave six combinations. Across them, 12–14 tracks peaked in ON, 5–11 ended above PRE and 11–13 were closer to PRE in OFF than in ON.

In 12 of 14 tracks the first OFF block covered more distance than the second. Before activation this occurred in 8 of 14 tracks in each adjacent comparison. Tracking in one fish cannot identify the cells that engulfed neurons in the other fish.

**Möller et al., Figure 3G, source data 3**. **BioImage Archive S-BIAD564**, km203, file ending in Alltogether.ims. Supplementary Data 2, tracking_3G.csv and sensitivity_3G.csv.

### Did some cells engulf more neurons and others fewer within the same fish?

In fish A the total rose from 15 to 16. The cells in worksheet rows 53 and 58 accounted for zero and six engulfments in the first hour. All six second-hour totals were between two and four. If both cells remained in the count, the first gained at least two events and the second lost at least two. Knowing that both were present would suffice even without their exact second-hour rows.

#### Table S4. Minimum number of fish with changes in both directions

| Cells counted twice across all fish | Published counts | Allowing one count error |
| --- | ---: | ---: |
| 15 / 18 | 0 | 0 |
| 16 / 18 | 0 | 0 |
| 17 / 18 | 1 | 0 |
| 18 / 18 | 2 | 1 |

Each row fixes the number of cells observed in both hours. A fish qualifies when at least one cell increased its count and another decreased its count. We allowed one event to be added to or removed from a single record across all three fish, keeping counts nonnegative. The actual overlap is unknown.

#### Why the identity of the fish matters

We enumerated pairings within each fish. With 16 shared cells, all increases could occur in A and C and all decreases in B. With 17, at least one of A and C retains all six cells. In either fish, full overlap forces changes in both directions. In C, three final counts were at least four, compared with two initial counts. The minimum fell from two to one. Adding one event to row 48 would allow no decrease in any cell in C.

#### What could change the conclusion

We selected the extreme rows in A after examining the data. Of 45 within-fish pairs, only this pair requires opposite changes of at least two in all 30 possible assignments. A zero count requires evidence of full observation. Assigning marks to the nearest track gave four first-hour marks for the candidate for row 58. We cannot verify which closures these marks represent. An initial count of four would allow a tie. Contact opportunities and regression to the mean could also explain differences between hours.

Source Möller et al., Fig 3H–I, source data 4. Supplementary Data 2, captacion folder.

### What can ten engulfments hide?

In a series distinct from the activation recordings, 28 cell records from four fish yielded 323 engulfments and 207 failed attempts. Of 88 within-fish pairs, 49 had equal recording duration. Only two pairs tied on engulfments. Each cell in these pairs completed ten in two hours. Both pairs are shown.

#### Table S5. Cells matched on fish, count and recording duration

| Series and fish | Cell (row) | Successes / attempts |
| --- | ---: | ---: |
| km164 · 1 | 4 (12) | 10 / 18 |
| km164 · 1 | 6 (14) | 10 / 19 |
| km174 · 2 | 2 (28) | 10 / 12 |
| km174 · 2 | 4 (30) | 10 / 18 |

Attempts = branch engulfments + soma engulfments + failures. Column J gives failures per cell without the site or duration of each failure. Möller et al. describe the 1.5-minute criterion for centrosome tracking. Equal observation time does not guarantee simultaneous observation or equal access to neurons.

#### When the denominator matters

In km174, the fractions were 83.3% and 55.6%. Adding or removing one failure in either cell preserves their order. In km164 a one-failure change can make them equal. We selected these examples after examining the data.

#### Does a reversal reveal a cell strategy?

More engulfments coincided with a higher success fraction in 33 of 49 pairs. The order reversed in 14 and counts tied in two. We fixed attempts per cell and successes per fish and duration, then summed exact pairwise reversal probabilities when allocating successes uniformly among attempts. The expectation was 13.73. Pairs share cells. Proximity to this benchmark establishes neither equivalence nor coordination.

For $N$ attempts and $K$ successes, two cells with $i$ and $j$ attempts receive $a$ and $b$ successes with weight $C(i,a)\,C(j,b)\,C(N-i-j,K-a-b) / C(N,K)$, where $C$ counts combinations. A reversal requires $(a-b)(aj-bi) < 0$. Holding successes fixed by fish alone gave 13.52 for the same 49 pairs. Repeated attempts on one target could violate exchangeability.

Source Möller et al., Fig. 1F and J, source data 2, columns A–F and J. Supplementary Data 2, oportunidad folder.

### Two questions about engulfment site

#### Did the soma share of engulfments rise?

The soma share is the number of soma engulfments divided by all engulfments in the cell. Change is undefined if either hour has zero engulfments. For each pairing we counted cells with a demonstrable increase. With m shared cells, the minimum was the larger of zero and $m - 5$. For fewer branch and more soma engulfments together, it was the larger of zero and $m - 13$.

One feasible pairing with 13 shared cells yields 11 comparable shares. Eight rise and none of the 13 cells shows both count changes. The paired rows are in share_limits.csv. Actual identities remain unknown.

Independent check. At most three pairs in A, one in B and one in C can avoid a demonstrable rise in share. Even choosing all five leaves eight of 13. Moving one engulfment to the other site within the same cell and hour gave minima of seven to nine across 53 distinct reclassifications. The minimum for both count changes ranged from zero to one. We assigned no probabilities to these scenarios.

#### Did the fraction of attempts completed at each site change?

In A, site counts are known. Suppose each scenario has 34 attempts per hour. Only the numerators were observed. Each entry shows engulfments / hypothetical attempts.

##### Table S6. Two possible allocations of attempts in fish A

| Assumption and site | Before | During |
| --- | ---: | ---: |
| Fixed fraction · branch | 12 / 28 | 6 / 14 |
| Fixed fraction · soma | 3 / 6 | 10 / 20 |
| Fixed attempts · branch | 12 / 17 | 6 / 17 |
| Fixed attempts · soma | 3 / 17 | 10 / 17 |

In the first scenario, the fractions stay at 3/7 and 1/2. With 17 attempts per site, one fraction falls and the other rises. Both scenarios reproduce the data. Record site at initiation and check whether it agrees with the site of closure.

Source Möller et al., Fig. 3H–I, source data 4. Supplementary Data 2, identificacion folder.

### When is a change unavoidable?

Read each column from the bottom up. The square gives the minimum number of cells with fewer branch and more soma engulfments. The circle gives the minimum with a higher share at the soma. A cell can show this second change with just one soma engulfment in each hour.

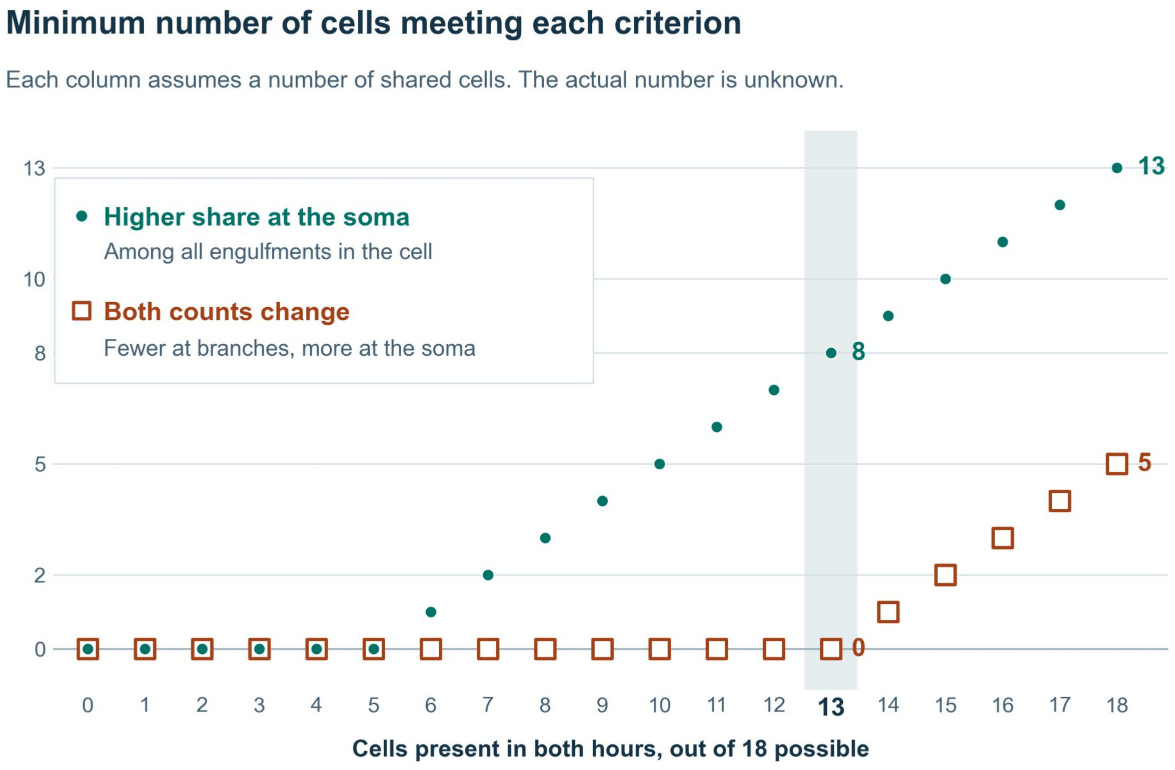


Figure S1. Lower bounds by the number of cells observed in both hours. With zero to five shared cells, both symbols coincide at zero. Shading highlights an assumed overlap of 13 cells. Points are integer bounds computed separately for each criterion from the same counts.

#### How to check the result against the original rows

In the 13-cell row of share_limits.csv, pair 39–48 in fish C goes from two branch and one soma engulfment to zero and one. The share rises from 1/3 to 1/1. The cell meets the circle criterion alone. This example fits the counts. Cell identity remains unresolved.

Source Möller et al., Fig. 3H–I, source data 4. Supplementary Data 2, identificacion/grafica.py.

### Does a shift in engulfment site preserve cell totals?

Fish C had 21 engulfments and then 22. Suppose the same six cells were recorded twice. Each pairing below uses every second-hour row once. Initial rows 40, 42, 43 and 44 have fewer branch and more soma engulfments in both pairings.

#### Table S7. Two possible pairings for the same counts in fish C

| Initial row | Branch + soma | I · final row and counts | II · final row and counts |
| --- | --- | --- | --- |
| 39 | 2 + 1 = 3 | 48 (0 + 1 = 1) | 48 (0 + 1 = 1) |
| 40 * | 6 + 0 = 6 | 47 (1 + 5 = 6) | 50 (1 + 2 = 3) |
| 41 | 1 + 1 = 2 | 49 (5 + 0 = 5) | 49 (5 + 0 = 5) |
| 42 * | 2 + 2 = 4 | 46 (1 + 3 = 4) | 51 (0 + 3 = 3) |
| 43 * | 2 + 1 = 3 | 50 (1 + 2 = 3) | 46 (1 + 3 = 4) |
| 44 * | 3 + 0 = 3 | 51 (0 + 3 = 3) | 47 (1 + 5 = 6) |

* Cells with both changes. All four retain their totals in I and none does in II. Allowing a one-event difference gives four and two. Parentheses give branch + soma = total. Row numbers refer to Table S1. We selected both examples after examining the possible pairings.

For initial row 40, the cell goes from six engulfments to six if linked to row 47, or to three if linked to row 50. Branch counts fall and soma counts rise in either case. Verifying that link would distinguish these two examples. Other assignments are possible.

#### What holds across the three fish

With six shared cells per fish, we examined 720 pairings per animal. At most 3, 4 and 4 cells in A, B and C keep their totals. At least 7 of 18 change them and at least 3 change by two or more. Between zero and ten show both site changes with exactly the same total. Allowing a difference of one event gives zero to eleven. The minimum for exact equality stays zero after any of the 53 site reclassifications.

#### Do eight soma-only records imply specialization?

We held cell counts and site totals fixed within fish and hour. If every allocation of $S$ soma labels among $T$ events were equally likely, an active cell with $n$ events would have probability $C(S,n)/C(T,n)$ of a soma-only record. Summing these probabilities gives expected counts of 0.54 and 7.03 versus zero and eight observed. Classification depends on site composition and event counts. Its persistence is unknown.

Source Möller et al., Fig. 3H–I, source data 4. Supplementary Data 2, continuidad/identidad.py.

### Does a cell’s own movement history help?

We followed 14 tracks in a single fish, KM203. At the end of activation, candidate inputs were movement during activation ($X$), each track’s previous movement ($P$) and the median of those 14 previous values ($M$). Each value is the mean three-dimensional distance between consecutive frames in µm per step. Fixed rules shared one forecast origin and used no later positions as predictors.

#### Table S8. Mean absolute error in two subsequent blocks (µm/step)

| Rule | Block 1 | Block 2 |
| --- | --- | --- |
| Carry X forward | 0.907 | 1.256 |
| Average of X and M | 0.470 | 0.647 |
| Average of X and P | 0.467 | 0.660 |
| M alone | 0.486 | 0.256 |
| P alone | 0.484 | 0.237 |
| Half of X * | 0.447 | 0.412 |
| Extend change † | 2.110 | 2.463 |

* We added $X/2$ after seeing the first errors. † The larger of zero and $2X - P$, calculated once for both blocks. Each track had equal weight. The series was already known when we evaluated these rules.

#### Which tracks benefited?

Comparing $(X + P)/2$ with $(X + M)/2$, the individual baseline reduced absolute error in eight of 14 tracks per block, six of them in both blocks. In the second block, losses in the other six outweighed the gains. Omitting one track at a time and recomputing $M$ gave first-block differences in mean error from −0.028 to +0.016 µm/step. $P$ alone gave lower mean error than $M$ alone in both blocks. In the second, either alone outperformed its average with $X$.

#### Time and biological scope

Frames 20–29, 30–39, 40–49 and 50–59, indexed from zero, each supplied nine internal steps. We excluded transitions between blocks because clocks differed and frames 49 and 50 were separated by 0.010 s. All 826 reciprocal nearest-neighbour links agreed with the archived graph. This checks computational linkage. A movement sequence in one fish cannot validate an engulfment forecast or generalisation to other fish.

Source Möller et al., Fig. 3G. S-BIAD564, KM203. Supplementary Data 2, historia/anticipar.py.

### When is a soma share comparable?

Let $m$ count cells recorded in both hours and $e$ count those with at least one engulfment in each. Two records have zero totals, A53 before activation and B35 during activation. Thus $m - e$ can be zero, one or two. We kept both records and left their shares undefined. Table 1 fixes $m$ and $e$. Fig. S1 fixes only $m$.

#### Table S9. Possible cell counts by number active in both hours

| Active in both (e) | Higher soma share | Fewer on branches, more at soma | Higher share, fewer total | Higher share, more total |
| --- | --- | --- | --- | --- |
| **11** | 8–11 | 0–11 | 0–10 | 0–9 |
| **12** | 9–12 | 1–12 | 0–10 | 0–9 |
| **13** | 10–13 | 2–13 | 0–10 | 0–9 |
| **14** | 11–14 | 3–14 | 1–10 | 0–9 |
| **15** | 12–15 | 4–14 | 2–10 | 0–9 |
| **16** | 13–15 | 5–14 | 3–10 | 1–9 |

Ranges apply to each column separately. For any feasible $e$, the four minima from left to right after $e$ are $e$ minus 3, 11, 13 and 15 respectively, truncated at zero. The first two minima can always occur together. At $e = 16$, at least one cell per fish must have a higher soma share with a smaller total.

#### Why can only three pairs avoid a rise in share?

In A, any comparable pair without an increase must start at row 54 or 56. In B, the lowest final share is 4/5, above the highest initial share of 2/3. In C, every pair without an increase must end at row 49. A row can be used only once. Thus at most three comparable cells can avoid an increase. The worksheet lists sites in columns D (soma) and E (branches).

#### Sensitivity to one site label

With all 18 cells shared, we moved one event between sites in one record, preserving totals. Across 53 distinct changes, the four lower bounds ranged from 12 to 14, 4 to 6, 2 to 3 and 0 to 1. This check leaves identities and missed events unresolved.

Source Möller et al., Fig. 3, source data 4. Supplementary Data 2, actividad. All 51 feasible combinations of $m$ and $e$ are in limits.csv. The file cover.csv lists the rows for each bound.

**TABLE S10 DEVELOPING MICROGLIA**

### The same total can arise from two cellular patterns

The first fish had 43 branch engulfments, 19 soma engulfments and 43 failures. How many of its five cells attempted engulfment mostly at branches? Suppose 15 failures started at branches. That gives 58 branch attempts among 105 attempts in all. Which cell made each attempt still matters.

#### Two possible allocations in the first fish

| Source row | Attempts | Branch successes | Branch failures Example 1 / 2 | Branch attempts Example 1 / 2 |
| --- | --- | --- | --- | --- |
| **2** | 22 | 8 | 13 / 4 | 21 / 12 |
| **3** | 18 | 6 | 1 / 4 | 7 / 10 |
| **4** | 30 | 15 | 1 / 1 | 16 / 16 |
| **5** | 16 | 6 | 0 / 3 | 6 / 9 |
| **6** | 19 | 8 | 0 / 3 | 8 / 11 |

Of 18 attempts in row 3, seven would start at branches in the first example and ten in the second. Both allocations give 58 branch attempts in total, but branches predominate in two cells in the first example and in five in the second.

#### The same comparison in all four fish

| Series and fish | Cells | Branch attempts / total | Cells with a branch majority[1] |
| --- | --- | --- | --- |
| **km162-1** | 5 | 58 / 105 | 2–5 |
| **km164-1** | 7 | 84 / 153 | 2–6 |
| **km164-2** | 7 | 65 / 119 | 3–6 |
| **km174-2** | 9 | 84 / 153 | 4–8 |

[1] Feasible limits in a post hoc illustration. We fixed branch attempts at 55% per fish, rounded to a whole count. Each cell had to differ by at least two attempts between sites. Its successes by site and total failures were held fixed. Failure sites are hypothetical. Each attempt is assumed to retain its site. These are not confidence intervals.

#### A different series. When did engulfment begin?

In B, if $q$ of the 14 second-hour soma successes began in the first hour, onset counts compare $7 + q$ with $14 - q$. For $q \le 3$ and all other boundaries resolved, up to $6 - 2q$ first-hour failures force a rise in soma attempts. For $q = 0, 1, 2$ and $3$ the limits are 6, 4, 2 and 0. With four crossings even zero first-hour failures cannot guarantee an increase. Crossings are unknown.

**Möller et al. [1], Fig. 1 source data 2 and Fig. 3 source data 4. Supplementary Data 3, sitios.py.**
