## Supplementary Data 1 for "What do neuronal engulfment sites reveal about individual microglia in the developing brain?": archive4.py

```
"""Read analysis objects and coordinates, never raw frame stacks. S-BIAD564."""
from volumes import *
import csv
def save(p,rows):
    if rows:
        with open(p,'w',newline='',encoding='utf8') as f:
            w=csv.DictWriter(f,fieldnames=rows[0]);w.writeheader();w.writerows(rows)
def read(i):
    with h5py.File(Reader(i),'r') as h:
        g=h['Scene8/Content/MegaSurfaces0']
        m=g['SurfaceModel'][:]; info=g['SurfaceModelInfo'][:]
        print(i,len(m),m[0],g['Track0'].dtype.names,g['Track0'][:1],flush=True)
        for name in ['SurfaceModel','SurfaceModelInfo','Track0','TrackSegment0','MainTrackTable']:
            t=g[name][:]
            if t.dtype.names:save(f'raw_{name}_{i}.csv',[{k:r[k].item() for k in t.dtype.names} for r in t])
        assert len(m)==len(info)
        t={l['ID']:l['Name'].decode() for l in g['StatisticsType'][:]}
        ss=g['StatisticsValue'][:]
        vals=[dict(time=int(r['ID_Time']),obj=int(r['ID_Object']),stat=int(r['ID_StatisticsType']),name=t[r['ID_StatisticsType']],value=float(r['Value'])) for r in ss if t[r['ID_StatisticsType']] in ['Number of Voxels','Intensity Mean','Intensity Sum','Volume','Area','Sphericity','BoundingBoxAA Length X','BoundingBoxAA Length Y','BoundingBoxAA Length Z','Track Position X Start','Track Position Y Start','Track Position Z Start','Track Number of Surfaces','Track Volume Mean']]
        save(f'raw_stats_{i}.csv',vals)
        print(i,sorted({(r['stat'],r['name']) for r in vals}),flush=True)
if __name__=='__main__':
    with ThreadPoolExecutor(3) as p:list(p.map(read,[0,1,2,3,4,5,12,13]))
```
