## Supplementary Data 1 for "What do neuronal engulfment sites reveal about individual microglia in the developing brain?": centres.py

```
"""Within-frame sensitivity to the reference position. No count-based assignment."""
from identity import *
def main():
    out=[];pairs=[];probes=[]
    byref={(r['field'],r['on'],r['xlsx_row']):r for r in read('morph_profiles.csv')}
    xysp={(r['index'],r['track_id'],r['time1']):[float(r[k+'_um']) for k in 'xy'] for r in read('check_tracks_points.csv') if r['track_id']}
    xml={(r['field'],r['xml_index']):r for r in read('xml_order.csv')}
    xyseg={(r['field'],r['on'],r['obj']):[float(r['Position '+k]) for k in 'XY'] for r in read('morph_frames.csv')}
    changes={(r['field'],r['on'],r['row']):r for r in read('profile_tests.csv') if r['rule']=='geometric'}
    rows=read('extent_check.csv')
    for m in read('marks_time.csv'):
        if m['activation_start']!='61' or m['covered']!='1':continue
        s=m['field'];z=m['xml_index'];r=xml[s,z]
        assert (int(r['frame']),r['marker_type'])==(int(m['frame']),m['code'])
        origin={'A':(21279,-2979.2),'B':(21525.3,6100.6),'C':(21841.8,-3332.2)}[s]
        cal=ET.parse(get(s+'.xml'));scale=[float(cal.findtext('.//'+k+'_Calibration')) for k in 'XY']
        px,py=int(m['x']),int(m['y'])
        pos=[o+(u-511.5)*d for o,u,d in zip(origin,[px,py],scale)]
        g=[x for x in rows if x['field']==s and x['xml_index']==z and x['activation_start']=='61']
        pool=[]
        for x in g:
            key=s,x['on'],x['row']
            p=byref[key];c=changes[key];xy=xyseg[s,x['on'],x['obj']]
            spot=xysp[p['index'],p['spot_track'],str(1+int(x['local_time0']))]
            info=dict(field=s,mark=z,frame=m['frame'],x=px,y=py,row=x['row'],on=x['on'],track_id=x['track_id'],label=p['label'],stable=int(p['reciprocal_stable']),inside=x['inside'],motility_id=p['spot_track'],psi_change_pct=c['psi_pct'],volume_change_pct=c['vol_pct'])
            for kind,v in [('segment',xy),('spot',spot)]:
                info[kind+'_distance']=round(math.dist(pos,v),6)
                for h,j in enumerate('xy'):info[kind+'_'+j]=round((v[h]-origin[h])/scale[h]+511.5,6)
            pool.append(info);pairs.append(info)
        ranked=sorted(pool,key=lambda d:d['segment_distance']);a,b=ranked[:2]
        same=min(pool,key=lambda d:d['spot_distance'])
        out.append(dict(field=s,mark=z,frame=m['frame'],type=m['code'],spot_all=r['nearest'],spot_matched=same['label'],surface=a['label'],stable=a['stable'],order=r['other_best'],first_um=a['segment_distance'],second_um=b['segment_distance'],rows_in_extents=m['rows'],top_row=a['row'],second_row=b['row']))
        for group,sub in [('all',pool),('stable',[p for p in pool if p['stable']])]:
            for kind in ['segment','spot']:
                wins=set()
                for i,j in itertools.product((-.5,0,.5),repeat=2):
                    win=min(sub,key=lambda t:math.hypot((t[kind+'_x']-px-i)*scale[0],(t[kind+'_y']-py-j)*scale[1]))
                    wins.add(win['label'] or 'unlabeled')
                probes.append(dict(field=s,mark=z,group=group,kind=kind,nominal=min(sub,key=lambda t:t[kind+'_distance'])['label'],labels='|'.join(sorted(wins))))
    assert len(out)==15
    save('centre_comparison.csv',out);save('candidates.csv',pairs);save('grid.csv',probes)
if __name__=='__main__':main()
```
