## Supplementary Data 1 for "What do neuronal engulfment sites reveal about individual microglia in the developing brain?": graphics.py

```
from identity import *
import numpy as np,matplotlib
matplotlib.use('Agg')
import matplotlib.pyplot as plt
from matplotlib.lines import Line2D
from matplotlib import font_manager
from PIL import Image
from io import BytesIO
font_manager.findfont('Arial',fallback_to_default=False)
navy='#142e42';mid='#405973';teal='#006d69';rust='#ac491e';blue='#3d5891';pale='#d5dfe3'
plt.rcParams.update({'font.family':'Arial','font.size':9.2,'figure.dpi':120,'axes.labelcolor':navy,'xtick.color':mid,'ytick.color':mid,'text.color':navy,'pdf.fonttype':42,'axes.spines.top':False,'axes.spines.right':False,'axes.spines.left':False,'axes.edgecolor':pale})
out=Path('art');out.mkdir(exist_ok=True)
def txt(x,y,s,bold=False,size=9.2,color=navy,ha='left'):
    fig.text(x,y,s,weight='bold' if bold else 'normal',fontsize=size,color=color,ha=ha,va='center')
def draw(n):
    fig.canvas.draw()
    for t in fig.texts:
        box=t.get_window_extent()
        assert box.x1<fig.bbox.width and box.x0>=0,t.get_text()
    f=out/f'Fig{n}_{lang}'
    fig.savefig(str(f)+'.pdf',metadata={'CreationDate':None})
    fig.savefig(str(f)+'.png',dpi=(360 if n==1 else 160))
    stream=BytesIO()
    fig.savefig(stream,format='png',dpi=450);stream.seek(0)
    Image.open(stream).convert('RGB').save(str(f)+'.tif',compression='tiff_lzw',dpi=(450,450))
    plt.close(fig)
def line(y):
    fig.add_artist(Line2D([.023,.975],[y,y],transform=fig.transFigure,color=pale,lw=.9))
for lang in ['EN','ES']:
    def L(a,b):return a if lang=='EN' else b
    def num(n):return str(n) if lang=='EN' else str(n).replace('.',',')
    # Figure 1. One row per fish and period. Counts of events (a) are
    # separate from counts of tracks (b); there is no cell key between them.
    from matplotlib.patches import Rectangle
    W,H=511.2,554.4  # points, 7.1 x 7.7 inches
    fig=plt.figure(figsize=(W/72,H/72))
    shade='#eef3f6'
    bar2='#293a68'
    branches='#00786f'
    marked='#583f77'
    stroke='#8999ab'
    periods=[L('Before','Antes'),L('During','Durante')]

    def lab(x,y,s,b=False,size=9.65,color=navy,anchor='center'):
        return fig.text(x/W,1-y/H,str(s),ha=anchor,va='center',
                        color=color,weight='bold' if b else 'normal',
                        fontsize=size,linespacing=1.02,zorder=6)

    def bar(x1,y1,x2,y2,color,z=1):
        fig.add_artist(Rectangle((x1/W,1-y2/H),(x2-x1)/W,(y2-y1)/H,
                                 transform=fig.transFigure,fc=color,ec='none',zorder=z))

    def segment(x1,y1,x2,y2,col=stroke,lw=1):
        fig.add_artist(Line2D([x1/W,x2/W],[1-y1/H,1-y2/H],transform=fig.transFigure,
                              color=col,lw=lw,solid_capstyle='round',zorder=3))
    def dot(x,y):
        fig.add_artist(Line2D([x/W],[1-y/H],transform=fig.transFigure,
                              lw=0,marker='o',ms=6.2,mfc=marked,mec='white',mew=.55,zorder=5))

    def label(y,panel,s):
        lab(12,y,panel,True,13.5,teal,'left')
        lab(32,y,s,True,12.05,navy,'left')

    def site_counts(rows):
        events=read('source_rows.csv')
        mapping=dict(zip('ABC',['km188-Exp2-Fish2','km190-Exp5-Fish1','km190-Exp5-Fish2']))
        assert len(rows)==6 and len(events)==36
        for fish,animal in mapping.items():
            for phase in (0,1):
                q,=[r for r in rows if int(r['phase'])==phase and r['fish']==animal]
                obs=[r for r in events if int(r['phase'])==phase and r['animal']==animal]
                assert len(obs)==6 and len(set(r['label'] for r in obs))==6
                a,b,total=[int(q[k]) for k in ('bm','nbm','total')]
                assert [a,b,total]==[sum(int(r[k]) for r in obs) for k in ('BM','NBM','total')]
                assert a+b==total
                yield fish,phase,a,b,total

    def shape_counts(rows):
        fields=read('within_origin.csv')
        assert len(rows)==8
        for fish in 'ABCD':
            for phase in (0,1):
                r,=[t for t in rows if t['field']==fish and int(t['on'])==phase]
                complete=[t for t in fields if t['field']==fish and int(t['on'])==phase and t['rounder']!='']
                N,R,V,C,lo,hi=[int(r[k]) for k in ('n','rounder','volume_down','both','minimum','maximum')]
                assert N==len(complete)
                assert all(int(t['frames'])==10 for t in complete)
                assert [R,V,C]==[sum(int(t[k]) for t in complete) for k in ['rounder','lower_volume','both']]
                assert all(int(t['both'])==int(float(t['sphericity_pct'])>0 and float(t['volume_pct'])<0)
                           for t in complete)
                assert (lo,hi)==(max(0,R+V-N),min(R,V)) and lo<=C<=hi
                yield fish,phase,N,R,V,C,lo,hi

    events=list(site_counts(read('por_pez.csv')))
    shapes=list(shape_counts([r for r in read('bounds_field.csv') if r['rule']=='geometric']))
    # For totals, preserve fish strata. Pooling marginals first would change the bounds.
    group=[tuple(sum(row[i] for row in shapes if row[1]==p) for i in range(2,8)) for p in (0,1)]
    assert group==[(46,21,24,15,2,17),(47,40,42,37,35,40)]
    assert [sum(r[4] for r in events if r[1]==p) for p in (0,1)]==[57,53]
    assert shapes[5]==('C',1,12,11,11,10,10,11)
    label(13,'a',L('Which part of the microglial cell engulfed the neuron?',
                   '¿Qué parte de la célula microglial envolvió a la neurona?'))
    lab(12,32,L('Six cells per hour. We do not know which cells were counted again during PST-1 photoactivation.',
                  'Seis células por hora. Se desconoce cuáles se contaron de nuevo al fotoactivar la PST-1.'),
        size=9.25,color=mid,anchor='left')
    lab(23,54,L('Fish','Pez'),True,9.55)
    lab(63,54,L('Period','Periodo'),True,9.55)
    for x,c,s in [(108,branches,L('Processes (branches)','Prolongaciones (ramas)')),
                  (285,bar2,L('Cell body (soma)','Cuerpo celular (soma)'))]:
        bar(x,50,x+11,58,c)
        lab(x+16,54,s,True,9.8,c,'left')
    lab(477,54,'Total',True,9.6)
    for i,(fish,phase,a,b,total) in enumerate(events):
        y=72+40*(i//2)+17*phase
        if not phase:
            lab(23,y+8.5,fish,True,10.8)
            if i>0:bar(10,y-11.8,501,y-11.2,pale)
        lab(63,y,periods[phase],size=9.4,color=mid)
        x=99
        for j,c in ((a,branches),(b,bar2)):
            width=16*j
            bar(x,y-7.4,x+width,y+7.4,c)
            lab(x+width/2,y,j,True,9.65,'white')
            x+=width
        bar(99+16*a-.48,y-7.4,99+16*a+.48,y+7.4,'white',z=3)
        lab(477,y,total,True,10.1)
    bar(10,189,501,190,pale)

    label(205,'b',L('How many tracks showed rounding and lower volume?',
                    '¿Cuántas trayectorias mostraron redondeamiento y menor volumen?'))
    lab(12,224,L('Each track follows one cell for ten frames. A rounder cell has higher sphericity. Four fields were analysed.',
                 'Cada trayectoria sigue una célula en diez imágenes. Al redondearse, aumenta su esfericidad. Se analizaron cuatro campos.'),
        size=8.8,color=mid,anchor='left')

    start,finish=380,491
    def xf(p):return start+(finish-start)*p
    bar(10,236,501,264,shade)
    for x,s in [(23,L('Field','Campo')),(63,L('Period','Periodo')),(101,'Total'),
                (151,L('Higher\nsphericity','Mayor\nesfericidad')),
                (213,L('Lower\nvolume','Menor\nvolumen')),
                (271,L('Both\nobserved','Ambos\nobservados')),
                (334,L('Possible\nrange','Intervalo\nposible'))]:
        lab(x,250,s,True,9.3)
    lab(xf(.5),243,L('Tracks with both','Con ambos cambios'),True,9.25)
    for v in (0,50,100):
        lab(xf(v/100),256.5,str(v)+'%',size=8.7,color=mid)
    for j in range(5):
        bar(10,264+j*38.5,501,264.65+j*38.5,pale)
    bar(10,419,501,459,'#e9f0f4')
    for v in (0,.5,1):
        segment(xf(v),265,xf(v),458,'#c9d7e0',.7)
    for i,(fish,phase,N,R,V,C,lo,hi) in enumerate(shapes+[('A–D',p,*g) for p,g in enumerate(group)]):
        grouped=i>=8
        y=274.75+38.5*(i//2)+17.5*phase
        if grouped:y=430+18*phase
        if not phase:lab(23,y+8.7,L('All','Total') if grouped else 'M'+str('ABCD'.index(fish)+1),True,8.45 if grouped else 10.1)
        lab(63,y,periods[phase],grouped,9.4,navy if grouped else mid)
        lab(101,y,N,grouped,9.6)
        for x,val in [(151,R),(213,V),(271,C)]:
            lab(x,y,f'{val}/{N}' if grouped else val,grouped or x==271,9.8,marked if x==271 else navy)
        lab(334,y,str(lo) if lo==hi else f'{lo}–{hi}',grouped,9.6)
        segment(xf(lo/N),y,xf(hi/N),y,stroke,3.4)
        dot(xf(C/N),y)
    segment(15,473,32,473,stroke,3.4)
    lab(40,473,L('Possible percentage with both changes','Porcentaje posible con ambos cambios'),False,9.55,mid,'left')
    dot(252,473)
    lab(261,473,L('Observed percentage','Porcentaje observado'),False,9.55,mid,'left')
    lab(12,492,L('In field M3 during photoactivation, the minimum number with both changes was 11 + 11 − 12 = 10.',
                 'En M3 durante la fotoactivación, el mínimo de trayectorias con ambos cambios era 11 + 11 − 12 = 10.'),
        size=9.15,anchor='left')
    lab(12,507,L('The total bounds sum the bounds for each field. Volumes were measured on segmented images.',
                 'Los límites del total se obtienen sumando los límites de cada campo. El volumen se mide en la imagen segmentada.'),
        size=9.05,color=mid,anchor='left')
    bar(10,520,501,521,pale)
    lab(12,536.5,L('The two series use separate codes. Individual engulfments could not be linked to shape tracks.',
                   'Las series tienen códigos propios. No pudimos vincular cada captación con una trayectoria de forma.'),
        True,9.3,navy,'left')
    draw(1)
    fig=plt.figure(figsize=(7.1,6.55))
    txt(.022,.969,L('a    A single mark between two candidates','a    Una marca entre dos candidatas'),True,11.4)
    txt(.54,.969,L('b    Which reference is closer?','b    ¿Qué referencia está más cerca?'),True,11.4)
    ax=fig.add_axes([.026,.481,.44,.45])
    a=np.load('stack_4.npy',allow_pickle=False)
    # Max projection, linear display across full signal range in this cutout.
    ax.imshow(a.max(0),cmap='gray',vmin=a.min(),vmax=a.max(),interpolation='nearest');ax.axis('off')
    z=[v for v in read('candidates.csv') if v['field']=='C' and v['mark']=='14' and v['label'] in ['3','4']]
    z.sort(key=lambda p:p['label']);assert len(z)==2
    colors=['#65dce6','#ffc76e']
    for i,p in enumerate(z):
        for k,m in [('spot','o'),('segment','s')]:
            x=float(p[k+'_x'])-504;y=float(p[k+'_y'])-610
            ax.scatter([x],[y],marker=m,s=40,facecolors='none',edgecolors=colors[i],lw=1.5)
    ax.scatter(48,48,c='white',marker='+',s=110,lw=1.7)
    for x,y,l,c in [(18,30,'3',colors[0]),(81,64,'4',colors[1])]:ax.text(x,y,l,color=c,weight='bold',fontsize=12,va='center',ha='center')
    ax.plot([5,5+10/.51015645],[88,88],color='white',lw=2.2);ax.text(5,84,'10 µm',color='white',fontsize=9)
    txt(.04,.451,L('M3.14   ·   frame 65   ·   maximum projection','M3.14   ·   imagen 65   ·   proyección máxima'),True,9)
    txt(.546,.909,L('Distance to the mark (µm)','Distancia a la marca (µm)'),color=mid)
    for x,s,col in [(.826,'3',blue),(.925,'4',rust)]:txt(x,.856,s,True,11,col,'center')
    for r,k in enumerate(['spot','segment']):
        top=.801-r*.065
        txt(.547,top,[L('Movement point','Punto de movimiento'),L('Surface center','Centro de superficie')][r],size=9)
        fig.add_artist(Line2D([.524],[top],marker=['o','s'][r],mfc='white',mec=mid,transform=fig.transFigure,lw=0,ms=5.6))
        for j,x in enumerate([.826,.925]):txt(x,top,num(f"{float(z[j][k+'_distance']):.2f}"),r==j,10,navy,'center')
    txt(.521,.655,L('c    Connection through fluorescence','c    Conexión por fluorescencia'),True,11.2)
    txt(.522,.606,L('Highest connected level in 3D','Máxima intensidad que mantiene la conexión 3D'),size=8.7,color=mid)
    ax=fig.add_axes([.582,.461,.326,.118]);ax.set_xlim(0,490);ax.set_ylim(-.62,1.62);ax.axis('off')
    row,=[v for v in read('optical_paths.csv') if v['frame']=='65' and v['neighbors']=='6' and all(v[t]=='0' for t in ['dx','dy','dz'])]
    for j in (0,1):
        n=int(row[f'level{3+j}']);ax.barh(1-j,n,.52,color=[blue,rust][j]);ax.text(-27,1-j,str(3+j),ha='right',va='center',weight='bold');ax.text(n+11,1-j,str(n),va='center',weight='bold')
    line(.414)
    txt(.024,.376,L('d    Opposite changes in sphericity over the same ten frames','d    Cambios opuestos de esfericidad durante las mismas diez imágenes'),True,11.6)
    ax=fig.add_axes([.113,.106,.534,.217])
    ax.set_xlim(.7,10.3);ax.set_xticks([1,3,5,7,10]);ax.set_ylim(.31,.74);ax.set_yticks([.35,.50,.65],[num(x) for x in [.35,.50,.65]])
    ax.grid(axis='y',color=pale);ax.axvline(5,color=mid,ls=':',lw=1.2)
    ax.tick_params(length=0);ax.set_ylabel(L('Sphericity','Esfericidad'));ax.set_xlabel(L('Frame in activation window','Imagen de la ventana de activación'))
    for j,t in enumerate(z):
        profile,=[p for p in read('morph_profiles.csv') if p['field']=='C' and p['on']=='1' and p['xlsx_row']==t['row']]
        series=sorted((int(p['t'])+1,float(p['Sphericity'])) for p in read('morph_frames.csv') if p['field']=='C' and p['on']=='1' and p['start_object']==profile['start_object'])
        assert len(series)==10
        ax.plot(*zip(*series),color=[blue,rust][j],marker=['o','D'][j],ms=4,lw=1.5)
        txt(.724,.268-.083*j,str(j+3)+'     '+num(f"{float(t['psi_change_pct']):+.1f}")+' %',True,11,[blue,rust][j])
        assert .31<min(q[1] for q in series)<max(q[1] for q in series)<.74
    txt(.705,.10,L('Last five vs first five','Últimas cinco frente a'),size=9,color=mid)
    txt(.705,.069,L('Geometric means','las primeras cinco'),size=9,color=mid)
    draw(2)
```
