## Supplementary Data 1 for "What do neuronal engulfment sites reveal about individual microglia in the developing brain?": identity.py

```
"""Trace source rows, derive sharp overlap bounds and match projected model extents."""
from pathlib import Path
import csv,itertools,math,statistics,xml.etree.ElementTree as ET
from collections import defaultdict
def get(n):
    return next(x for x in [Path(n),Path('sources')/n,Path('../atribucion_v3_20261213')/n,Path('../trazabilidad_20261213')/n,Path('../trazabilidad_20261213/sources')/n] if x.is_file())
def read(n):return list(csv.DictReader(get(n).open(encoding='utf-8-sig')))
def save(n,rows):
    with open(n,'w',encoding='utf8',newline='') as f:
        w=csv.DictWriter(f,list(rows[0]));w.writeheader();w.writerows(rows)
def pct(result):return round(100*(result-1),7)
def calc(v,rule):
    a=v[:5];b=v[5:]
    if rule=='median':return statistics.median(b)/statistics.median(a)
    if rule=='sixth':return v[5]/v[0]
    return math.exp(math.fsum([math.log(t/s) for t,s in zip(b,a)])/5)
def compatible(n,r,v):
    # Explicitly construct sign tables using both extreme overlaps. Every intermediate
    # integer is possible, by keeping r labels fixed and varying which v overlap.
    poss=[]
    for m in range(n+1):
        counts=[m,r-m,v-m,n-r-v+m]
        if min(counts)>=0:poss.append(m)
    lo=max(r+v-n,0);hi=min(r,v)
    assert poss==list(range(lo,hi+1))
    return lo,hi
def main():
    origins=read('within_origin.csv');links=read('within_link.csv'); morph=read('morph_profiles.csv')
    profiles=[];tests=[];perfield=[];intervals=[];boxes=defaultdict(list)
    for i in [0,1,2,3,4,5,12,13]:
        model=read(f'raw_SurfaceModel_{i}.csv');desc=read(f'raw_SurfaceModelInfo_{i}.csv')
        stats=defaultdict(dict)
        for r in read(f'raw_stats_{i}.csv'):stats[int(r['obj'])][r['name']]=float(r['value'])
        assert len(model)==len(desc)
        allrows={}
        for m,t in zip(model,desc):
            o=int(m['ID']);assert o not in allrows
            for k in ['Area','Volume','Sphericity']:assert float(t[k])==stats[o][k]
            for k in 'XY':
                L=float(m['ExtendMax'+k])-float(m['ExtendMin'+k])
                assert abs(L-stats[o]['BoundingBoxAA Length '+k])<.01
            allrows[o]=(m,t)
        order=[int(z['ID_Object']) for z in read(f'surface_TrackObject0_{i}.csv')]
        assert sorted(order)==sorted(allrows)
        graph=read(f'raw_Track0_{i}.csv')
        for g in graph:
            ids=order[int(g['IndexTrackObjectBegin']):int(g['IndexTrackObjectEnd'])]
            tid=int(g['ID']);assert stats[tid]['Track Number of Surfaces']==len(ids)
            match,=[a for a in links if int(a['index'])==i and int(a['object0']) in ids]
            row=int(match['row']); s=match['field'];phase=int(match['on'])
            org,=[a for a in origins if int(a['index'])==i and int(a['row'])==row]
            observed=int(org['track_id']); agree=int(observed==tid)
            assert agree==int(org['number_compatible'])
            lookup=[a for a in morph if int(a['index'])==i and int(a['xlsx_row'])==row]
            label=lookup[0]['label'] if lookup else ''
            frames=sorted([(int(allrows[j][0]['ID_Time']),j) for j in ids if int(allrows[j][0]['ID_Time'])>=(0 if phase else 50)])
            for time,o in frames:
                box=allrows[o][0]
                boxes[s,phase,time].append((box,tid,row,label))
            rec=dict(field=s,on=phase,row=row,archive=i,workbook_id=observed,track0=tid,id_match=agree,n=len(frames),label_candidate=label)
            profiles.append(rec)
            if len(frames)!=10:continue
            assert [j for j,_ in frames]==list(range(10) if phase else range(50,60))
            for rule in ['geometric','median','sixth','five_percent','track_id','without_D']:
                if rule=='track_id' and not agree:continue
                if rule=='without_D' and s=='D':continue
                psi,vol=[calc([stats[u][k] for _,u in frames],rule) for k in ('Sphericity','Volume')]
                if rule=='geometric':
                    assert abs(pct(psi)-float(org['sphericity_pct']))<1e-5 and abs(pct(vol)-float(org['volume_pct']))<1e-5
                e=.05 if rule=='five_percent' else 0
                tests.append(dict(**rec,rule=rule,psi_pct=pct(psi),vol_pct=pct(vol),r=int(psi>1+e),v=int(vol<1-e),larger=int(vol>1+e)))
    assert len(profiles)==94 and sum(x['id_match'] for x in profiles if x['n']==10)==89
    save('actual_track_ids.csv',profiles);save('profile_tests.csv',tests)
    for rule in sorted({t['rule'] for t in tests}):
        for phase in (0,1):
            for s in 'ABCD':
                z=[t for t in tests if (t['on'],t['rule'],t['field'])==(phase,rule,s)]
                if not z:continue
                n=len(z);r=sum(t['r'] for t in z);v=sum(t['v'] for t in z);b=sum(t['v']*t['r'] for t in z)
                lo,hi=compatible(n,r,v)
                assert lo<=b<=hi
                perfield.append(dict(rule=rule,on=phase,field=s,n=n,rounder=r,volume_down=v,minimum=lo,both=b,maximum=hi,rounder_up=sum(t['r']*t['larger'] for t in z)))
            sub=[q for q in perfield if q['rule']==rule and q['on']==phase]
            intervals.append(dict(rule=rule,on=phase,**{k:sum(x[k] for x in sub) for k in list(sub[0])[3:]}))
    save('bounds_field.csv',perfield);save('bounds_total.csv',intervals)
    marks=[];scenarios=[];boxesout=[]
    for s,center in [('A',(21279,-2979.2)),('B',(21525.3,6100.6)),('C',(21841.8,-3332.2))]:
        root=ET.parse(get(s+'.xml'))
        cal=[float(root.findtext('.//'+k+'_Calibration')) for k in 'XY']
        pts=[(int(t.findtext('Type')),int(m.findtext('MarkerZ')),[int(m.findtext('Marker'+k)) for k in 'XY']) for t in root.iter('Marker_Type') for m in t.findall('Marker')]
        for j,(kind,f,p) in enumerate(pts,1):
            for start in ([61,63] if s=='A' else [61]):
                on=int(f>=start);time=f-start if on else f-1
                objects=boxes[s,on,time]
                xy=[(k-511.5)*d+y for k,d,y in zip(p,cal,center)]
                eligible=bool(objects)
                rec=dict(field=s,xml_index=j,code=kind,frame=f,x=p[0],y=p[1],activation_start=start,on=on,local_time0=time,covered=int(eligible))
                hits={}
                for padding in [-.5,0,.5,2]:
                    rows=[]
                    for box,tid,row,label in objects:
                        ext=[[(float(box['Extend'+side+k])-y)/d+511.5 for side in ('Min','Max')] for k,d,y in zip('XY',cal,center)]
                        inside=all(a-padding<=w<=b+padding for (a,b),w in zip(ext,p))
                        if inside:rows.append(row)
                        if padding==0:
                            boxesout.append(dict(**rec,row=row,track_id=tid,obj=box['ID'],candidate_label=label,x1=round(ext[0][0],4),x2=round(ext[0][1],4),y1=round(ext[1][0],4),y2=round(ext[1][1],4),inside=int(inside)))
                    hits[padding]=sorted(rows)
                marks.append(dict(**rec,n_boxes=len(hits[0]),rows='|'.join(map(str,hits[0])),core=len(hits[-.5]),expand_half=len(hits[.5]),expand_two=len(hits[2])))
    save('marks_time.csv',marks);save('extent_check.csv',boxesout)
    for onset in [61,63]:
        for cond in ['nominal','core','expand_half','expand_two']:
            a=[m for m in marks if m['activation_start']==(onset if m['field']=='A' else 61)]
            k='n_boxes' if cond=='nominal' else cond
            eligible=[m for m in a if m['covered']]
            scenarios.append(dict(start_A=onset,region=cond,total=len(a),in_time=len(eligible),before=sum(1-m['on'] for m in eligible),during=sum(m['on'] for m in eligible),none=sum(m[k]==0 for m in eligible),one=sum(m[k]==1 for m in eligible),several=sum(m[k]>1 for m in eligible)))
    save('extent_summary.csv',scenarios)
if __name__=='__main__':main()
```
