## Supplementary Data 1 for "What do neuronal engulfment sites reveal about individual microglia in the developing brain?": light.py

```
"""Integer threshold connectivity in a deposited 3D image crop. All coordinates zero-based."""
from identity import *
import numpy as np,hashlib,json
from scipy import ndimage as ndi
from PIL import Image
def test(a,x,y,con):
    st=ndi.generate_binary_structure(a.ndim,con)
    def route(q):
        if min(int(a[x]),int(a[y]))<q:return False,False
        labels,_=ndi.label(a>=q,structure=st)
        def border(c):
            return any(np.any(np.take(labels,[0,labels.shape[k]-1],axis=k)==c) for k in range(a.ndim-2,a.ndim))
        return labels[x]==labels[y],border(labels[x]) and border(labels[y])
    lo=0;hi=min(int(a[x]),int(a[y]))+1
    while hi-lo>1:
        mid=(lo+hi)//2
        if route(mid)[0]:lo=mid
        else:hi=mid
    assert route(lo)[0] and not route(lo+1)[0]
    return lo,int(route(lo+1)[1])
def main():
    points=read('check_tracks_points.csv')
    rows=[];info=[]
    shape=json.loads(get('ims3.json').read_text())['shape']
    origin=[float(shape['ExtMin'+str(j)]) for j in range(3)]
    steps=[(float(shape['ExtMax'+str(j)])-origin[j])/int(shape[k]) for j,k in enumerate('XYZ')]
    for t in (4,3,5):
        p=Path(f'stack_{t}.npy')
        assert p.is_file()
        a=np.load(p,allow_pickle=False)
        assert a.shape==(36,96,96) and a.dtype==np.uint16
        b=np.load(f'projection_{t}.npy',allow_pickle=False)
        try:file=get('C.tif')
        except StopIteration:file=None
        if file:
            im=Image.open(file);im.seek(60+t)
            assert np.array_equal(b,np.array(im)[610:706,504:600])
        assert np.array_equal(a.max(0),b)
        dst={}
        for label,track in [(3,'1000000145'),(4,'1000000146')]:
            r,=[k for k in points if k['index']=='3' and k['track_id']==track and k['time1']==str(t+1)]
            loc=[math.floor((float(r[ax+'_um'])-origin[j])/steps[j]) for j,ax in enumerate('xyz')]
            dst[label]=(loc[2],loc[1]-610,loc[0]-504)
            assert all(0<=v<n for v,n in zip(dst[label],a.shape))
        info.append(dict(frame=61+t,sha256=hashlib.sha256(p.read_bytes()).hexdigest(),equal_pixels=int((b==a.max(0)).sum()),zmax=int(np.argmax(a[:,48,48])),max_signal=int(a[:,48,48].max()),anchor3_zyx=dst[3],anchor4_zyx=dst[4]))
        for dy,dx in (itertools.product([-1,0,1],repeat=2) if t==4 else [(0,0)]):
            y=48+dy;x=48+dx
            for dim in [3,2]:
                arr=a if dim==3 else b.astype(np.uint16)
                for dz in ([-1,0,1] if dim==3 and t==4 else [0]):
                    z=int(np.argmax(a[:,y,x]))+dz
                    assert 0<=z<36
                    for con in (1,dim):
                        item=dict(frame=61+t,dim=dim,neighbors={(3,1):6,(3,3):26,(2,1):4,(2,2):8}[dim,con],dx=dx,dy=dy,dz=dz,z_peak_offset=z if dim==3 else '')
                        for label,k in dst.items():
                            v,exit_=test(arr,(z,y,x)[-dim:],k[-dim:],con)
                            item['level'+str(label)]=v;item['outside_possible'+str(label)]=exit_
                        item['difference_4_minus_3']=item['level4']-item['level3']
                        rows.append(item)
    save('optical_sources.csv',info);save('optical_paths.csv',rows)
    for row in rows:
        if not any(row[k] for k in ['dx','dy','dz']):print(*(row[k] for k in ['frame','neighbors','level3','level4','outside_possible3','outside_possible4']))
    z=[r['difference_4_minus_3'] for r in rows if r['dim']==3 and r['frame']==65]
    print(len(z),min(z),max(z))
if __name__=='__main__':main()
```
