## Supplementary Data 1 for "What do neuronal engulfment sites reveal about individual microglia in the developing brain?": projected.py

```
from identity import *
from scipy import ndimage as ndi
import numpy as np
from PIL import Image
from collections import Counter
def solve(a,p,anchors,conn):
    st=ndi.generate_binary_structure(2,conn)
    def at(u):
        if a[p]<u:return []
        cc,_=ndi.label(a>=u,st)
        k=cc[p]
        return [i for i,w in enumerate(anchors) if cc[w]==k]
    lo=0;hi=int(a[p])+1
    while hi>lo+1:
        mid=(hi+lo)//2
        if at(mid):lo=mid
        else:hi=mid
    winners=at(lo);assert winners and not at(lo+1)
    return lo,winners
def main():
    tracks=defaultdict(list);count=Counter()
    pts=read('check_tracks_points.csv')
    for r in pts:
        if r['track_id']:count[r['index'],r['track_id']]+=1
    for r in pts:
        if count[r['index'],r['track_id']]==60:tracks[r['source'],r['state'],int(r['time1'])].append(r)
    byid={(r['source'],s,r[k]):r['candidate_label'] for f in ['geom_labels.csv','geom_A_labels.csv'] for r in read(f) for s,k in [('ON','on_id'),('OFF','off_id')]}
    items=[];summ=[]
    for s,center in [('A',(21279,-2979.2)),('B',(21525.3,6100.6)),('C',(21841.8,-3332.2))]:
        xml=ET.parse(get(s+'.xml'))
        scale=np.array([float(xml.findtext('.//'+k+'_Calibration')) for k in 'XY'])
        im=Image.open(get(s+'.tif'))
        for row in read('marks_time.csv'):
            f=int(row['frame']);start=int(row['activation_start'])
            if row['field']!=s or f>im.n_frames:continue
            if f>60 and f<start:continue
            state='ON' if f>=start else 'OFF'
            time=f-start+1 if state=='ON' else f
            if not 1<=time<=60:continue
            pool=tracks[s,state,time]
            assert len(pool)>6
            im.seek(f-1);a=np.array(im,dtype=np.uint16)
            x,y=int(row['x']),int(row['y'])
            xy=np.array([[float(p[k+'_um']) for k in 'xy'] for p in pool])
            pix=(xy-center)/scale+511.5
            anchors=[tuple(z[::-1]) for z in np.rint(pix).astype(int)]
            assert all(min(k)>=0 and max(k)<1024 for k in anchors)
            near=np.linalg.norm((pix-[x,y])*scale,axis=1).argmin()
            def label(j):return byid.get((s,state,pool[j]['track_id']),'?')
            for conn in (1,2):
                cut,win=solve(a,(y,x),anchors,conn)
                items.append(dict(field=s,mark=row['xml_index'],frame=f,phase=state,start=start,code=row['code'],neighbours=conn*4,level=cut,
                                  nearest=label(near),nearest_id=pool[near]['track_id'],n_centres=len(pool),n_winners=len(win),winners='|'.join(label(i) for i in win),winner_ids='|'.join(pool[i]['track_id'] for i in win),nearest_wins=int(near in win)))
    save('image_winners.csv',items)
    for onset in [61,63]:
        for mode in [4,8]:
            z=[q for q in items if q['neighbours']==mode and q['start']==(onset if q['field']=='A' else 61)]
            h=[r for r in z if r['n_winners']==1]
            d=[r for r in h if not r['nearest_wins']]
            summ.append(dict(A=onset,neighbors=mode,eligible=len(z),unique=len(h),ambiguous=len(z)-len(h),unique_diff=len(d),unique_diff_numbered=sum('?' not in (r['winners'],r['nearest']) for r in d),ambiguous_nearest_loses=sum(r['n_winners']>1 and not r['nearest_wins'] for r in z)))
    save('image_summary.csv',summ)
if __name__=='__main__':main()
```
