## Supplementary Data 1 for "What do neuronal engulfment sites reveal about individual microglia in the developing brain?": condition.py

```
"""Auditoría descriptiva del 13/12. Python 3.10+ y openpyxl. Run after retrieving the sources."""
from pathlib import Path
from collections import Counter,defaultdict
from fractions import Fraction as F
from math import comb
from itertools import product
from hashlib import sha256
import csv, json, sys, xml.etree.ElementTree as ET
import openpyxl
base=Path(__file__).resolve().parent
folder=base/'sources'
sources=json.loads((base/'sources.json').read_text(encoding='utf8'))
def load(i,tab):
    p=folder/sources[i]['file']
    assert sha256(p.read_bytes()).hexdigest()==sources[i]['sha256']
    return openpyxl.load_workbook(p,data_only=True,read_only=True)[tab]
def save(name,data):
    with (base/name).open('w',encoding='utf8',newline='') as f:
        w=csv.DictWriter(f,fieldnames=list(data[0]));w.writeheader();w.writerows(data)
def convolve(a,b):
    result=Counter()
    for x in a:
        for y in b:result[x+y]+=a[x]*b[y]
    return result
def model(group):
    # With fixed successes per cell and fixed BM events per fish-hour,
    # every subset of event slots of size BM is given the same weight.
    sizes=[sum(pair) for pair in group if sum(pair)>0]
    n=sum(sizes);bm=sum(pair[0] for pair in group)
    dist=Counter()
    for v in product(*[range(s+1) for s in sizes]):
        if sum(v)!=bm:continue
        k=1
        for s,x in zip(sizes,v):k*=comb(s,x)
        dist[v.count(0)]+=k
    assert sum(dist.values())==comb(n,bm)
    expected=sum(F(comb(n-bm,t),comb(n,t)) for t in sizes)
    assert expected==F(sum(k*w for k,w in dist.items()),sum(dist.values()))
    return expected,dist
# Check original tables independently of any assumed cell pairing.
data=defaultdict(dict)
for j,row in enumerate(load(1,'Km187_DMSO_Fish1').values,1):
    fid,phase,cell,nb,b,total=row[:6]
    if fid:fish=fid
    if phase not in ('Pre-PST-1','PST-1-ON'):continue
    t=int(phase=='PST-1-ON')
    assert b+nb==total and cell not in data[fish,t]
    data[fish,t][cell]=(b,nb)
assert len(data)==6
result=[];threshold=[];distributions=[];totals=[]
for t in [0,1]:
    combined=Counter({0:1});rows=[]
    for f,h in sorted(data):
        if h!=t:continue
        assert set(data[f,h])==set(range(1,7))
        g=list(data[f,h].values()); expect,dist=model(g);combined=convolve(combined,dist)
        a=sum(x for x,y in g);b=sum(y for x,y in g)
        st=Counter((x>0,y>0) for x,y in g)
        result.append(dict(phase=t,fish=f,bm=a,nbm=b,total=a+b,bm_percent=100*a/(a+b),
            no_events=st[False,False],bm_only=st[True,False],both=st[True,True],nbm_only=st[False,True],
            nbm_only_expected=float(expect),min_possible=min(dist),max_possible=max(dist)))
        rows.extend(g)
    for cut in range(1,5):
        g=[(x,y) for x,y in rows if x+y>=cut]
        threshold.append(dict(phase=t,minimum_events=cut,eligible=len(g),nbm_only=sum(x==0 for x,y in g)))
    for k,w in sorted(combined.items()):
        distributions.append(dict(phase=t,nbm_only=k,weight=w,total_weight=sum(combined.values()),probability=w/sum(combined.values())))
    totals.append(dict(phase=t,active=sum(x+y>0 for x,y in rows),observed=sum(x==0<y for x,y in rows),
                       expected=sum(k*w for k,w in combined.items())/sum(combined.values()),limits=[min(combined),max(combined)],
                       mode=max(combined,key=combined.get)))
save('por_pez.csv',result);save('sensibilidad.csv',threshold);save('referencia.csv',distributions)
assert [x['observed'] for x in totals]==[0,8]
# No assumption about MarkerZ, the meaning of types 1/2, or correspondence between experiments.
registered=[]
for i in (1,2,3,4,5):
    if i<=3:
        name='ABC'[i-1]+'.xml'
        meta=json.loads((folder/(name+'.json')).read_text())
        p=folder/name
        assert sha256(p.read_bytes()).hexdigest()==meta['sha256']
        xml=ET.parse(p);marks=xml.findall('.//Marker')
        assert {x.tag for m in marks for x in m}=={'MarkerX','MarkerY','MarkerZ'}
        registered.append(dict(filename=xml.findtext('.//Image_Filename'),marks=len(marks),
             type_counts={z.findtext("Type"):len(z.findall('Marker')) for z in xml.iter('Marker_Type') if z.findall('Marker')},
             url=meta['url'],sha256=meta['sha256']))
assert sum(r['marks'] for r in registered)==112
assert sum(r['total'] for r in result)==110
# Clock example for F6c rows 12/13; compare only records within the same movie.
barber=load(0,'F6c');pairs=[]
from itertools import combinations
E=[]
for j,r in enumerate(barber.iter_rows(min_row=2,max_row=20,values_only=True),2):
    m,h,a,c,e=r[2],r[3],r[5],r[8],r[10]
    if a>1 and isinstance(c,(int,float)) and isinstance(e,(int,float)):E.append((j,m,h,e-a,e-c))
for x,y in combinations(E,2):
    if x[1]!=y[1]:continue
    assert x[2]==y[2]
    d=x[3]-y[3];q=x[4]-y[4]
    pairs.append((x[0],y[0],d*q<0,min(abs(d),abs(q))>2))
assert len(pairs)==17 and [p for p in pairs if p[3]]==[(12,13,True,True)]
summary=dict(xlsx=sum(r['total'] for r in result),archive=registered,conditional=totals,
    pairs=len(pairs),reversed=sum(p[2] for p in pairs),strict=[p for p in pairs if p[3]])
(base/'comprobacion.json').write_text(json.dumps(summary,indent=2),encoding='utf8')
print(totals)
```
