## Supplementary Data 1 for "What do neuronal engulfment sites reveal about individual microglia in the developing brain?": fetch_sources.py

```
"""Optional download of public records only. Never replace an existing input."""
from pathlib import Path
import hashlib,json,urllib.request as u
import time
d=Path('sources');d.mkdir(exist_ok=True)
def sha(p):
    h=hashlib.sha256()
    with p.open('rb') as f:
        for a in iter(lambda:f.read(1024**2),b''):h.update(a)
    return h.hexdigest()
for a in json.loads(Path('inputs.json').read_text()):
    p=d/a['file']
    if p.name!=a['file'] or not a['url'].startswith('https://'):raise ValueError(a['file'])
    if not p.exists():
        temp=d/(p.name+'.download')
        with temp.open('wb') as f:
            n=a.get('bytes',0)
            for first in range(0,n or 1,8*1024**2):
                last=min(n,first+8*1024**2)-1
                for attempt in range(5):
                    try:
                        headers={'Range':f'bytes={first}-{last}'} if p.suffix=='.tif' else {}
                        with u.urlopen(u.Request(a['url'],headers=headers),timeout=90) as r:
                            if headers and r.headers['Content-Range']!=f'bytes {first}-{last}/{n}':
                                raise ValueError('HTTP byte range unavailable. Download this complete file separately.')
                            b=r.read()
                            if n and len(b)!=last-first+1:raise ValueError('Truncated block')
                        break
                    except Exception:
                        if attempt==4:raise
                        time.sleep(3+attempt)
                f.write(b)
        if sha(temp)!=a['sha256']:raise ValueError(f'Digest mismatch for {p.name}. Keep the reference version.')
        temp.rename(p)
    if sha(p)!=a['sha256']:raise ValueError('Mismatch '+str(p))
    print(p,'verified')
```
