## Supplementary Data 1 for "What do neuronal engulfment sites reveal about individual microglia in the developing brain?": frames.py

```
"""Map verification. No attribution of events to cells."""
import csv, hashlib, json, re, sys, xml.etree.ElementTree as ET
from pathlib import Path
from PIL import Image
import numpy as np
def write(name,rows):
    with open(name,'w',newline='') as f:
        w=csv.DictWriter(f,list(rows[0]));w.writeheader();w.writerows(rows)
data=Path('sources')
info=json.loads(Path('inventory.json').read_text())
def fn(k,ext):
    p=data/(k+'.'+ext)
    assert p.stat().st_size==int(info[p.name]['bytes'])
    with p.open('rb') as f:
        sha=hashlib.sha256()
        for chunk in iter(lambda:f.read(2**20),b''):sha.update(chunk)
    assert sha.hexdigest()==json.loads((data/(p.name+'.json')).read_text())['sha256']
    return p
def norm(x):
    xc=x.astype(np.float64)
    xc-=xc.mean()
    return xc/np.sqrt(np.sum(xc**2))
def view(im):return im[80:910:4,50:980:4]
maps={}
for i in 'ABC':
    rgb=view(np.array(Image.open(fn(i,'png')).convert('RGB')))
    valid=rgb.min(axis=2)==rgb.max(axis=2)
    maps[i]=valid,norm(rgb[:,:,0][valid])
frows=[];mrows=[];tot=[]
for i in sys.argv[1:] or 'ABC':
    file=fn(i,'tif')
    im=Image.open(file)
    root=ET.parse(fn(i,'xml'))
    assert root.findtext('.//Image_Filename')==info[file.name]['path'].split('/')[-1]
    n=im.n_frames
    lo,hi=map(float,re.findall(r'(?:min|max)=(\S+)',im.tag_v2[270]))
    start=im.tile[0][2]
    for j in range(n):
        im.seek(j)
        assert im.size==(1024,1024) and im.tag_v2[273]==(start+j*2**21,)
    with file.open('rb') as f:meta=f.read(start).decode('utf-16-le',errors='ignore')
    tm=re.findall(r'SansSerif(\d+:\d+)',meta)
    assert tm==[f'{j//60:02}:{j%60:02}' for j in range(n)],(tm[:4],tm[-4:],n)
    stack=np.memmap(file,offset=start,dtype='>u2',mode='r',shape=(n,1024,1024))
    for j,a in enumerate(stack):
        scaled=np.clip((view(a).astype(float)-lo)/(hi-lo),0,1)
        scores={k:round(float((norm(scaled[valid])*v).sum()),7) for k,(valid,v) in maps.items()}
        frows.append(dict(movie=i,frame=j+1,overlay=tm[j],**scores))
    for group in root.iter('Marker_Type'):
        for idx,m in enumerate(group.findall('Marker'),1):
            x,y,z=[int(m.findtext('Marker'+axis)) for axis in 'XYZ']
            assert 0<z<=n
            def patch(a,b):
                assert 3<=a<1021 and 3<=b<1021
                return stack[z-1,b-3:b+4,a-3:a+4].mean()
            mrows.append(dict(movie=i,category=group.findtext('Type'),index=idx,x=x,y=y,z=z,signal=patch(x,y),rotated=patch(1023-x,1023-y)))
    r=[c for c in mrows if c['movie']==i]
    vals=[c[i] for c in frows if c['movie']==i]
    tot.append(dict(movie=i,frames=n,start=tm[0],end=tm[-1],max_frame=1+int(np.argmax(vals)),first=vals[0],
                    best_later=max(vals[1:]),marks=len(r),max_z=max(c['z'] for c in r),
                    median_signal=np.median([c['signal'] for c in r]),median_rotated=np.median([c['rotated'] for c in r])))
    print(tot[-1],flush=True)
if len(tot)==3:
    for r in tot:
        i=r['movie']
        r['best_other_movie']=max(c[i] for c in frows if c['movie']!=i)
        assert r['first']>max(r['best_other_movie'],r['best_later'])
    write('map_checks.csv',tot);write('frames.csv',frows);write('marks.csv',mrows)
```
