## Supplementary Data 1 for "What do neuronal engulfment sites reveal about individual microglia in the developing brain?": geom_README.md

# Can the public marks and the movement tracks occupy the same field?

The three numbered maps are spatially compatible with subsets of the tracks archived for Figure 3J. **Which cell engulfed a target remains unresolved.** A measured spot, the cross beside a cell and the location of an engulfment annotation are different objects. Several cell processes can reach a single site. A match in a two-dimensional projection cannot establish who acted or which spreadsheet row an author used.

## Reproduce offline

Run `python -B geometry.py` from the folder containing `sources/`. The script writes eight CSVs in the current directory. Use `--sources PATH` and `--output PATH` to override paths. Tested with Python 3.10.20, NumPy 2.2.6, SciPy 1.15.3 and Pillow 12.0.0. No network access, workbook, movie or random sampling is needed. SHA-256 values in the script pin the original inputs. The script exits on altered inputs, including a repackaged archive.

- The [BioImage Archive study S-BIAD564](https://www.ebi.ac.uk/biostudies/bioimages/studies/S-BIAD564) contains maps, Cell Counter annotations and acquisition metadata. Use `A.png`, `A.xml` and `A.txt` from [km188](https://ftp.ebi.ac.uk/biostudies/fire/S-BIAD/564/S-BIAD564/Files/PST-1_experiments/km188/) and `B.png`, `B.xml`, `C.png`, `C.xml`, `B.txt` from [km190](https://ftp.ebi.ac.uk/biostudies/fire/S-BIAD/564/S-BIAD564/Files/PST-1_experiments/km190/). The paired TXT field definitions in B.txt describe both fields. See the local source receipts for the original filenames.
- Put `microglia_centrosome_b588b46.zip` in `sources/`. The fallback is `../revision_editorial_iscience_20261120/verification_sources/` relative to the script directory. The six [spot position files](https://github.com/max-brambach/microglia_centrosome/tree/b588b46398af76b96a3a69bb59b8e64852adda6c/data/photostatin_migration_persistence) have stems listed below and suffixes `_OFF.csv` and `_ON.csv`.
- [Möller et al., eLife 82094](https://elifesciences.org/articles/82094#fig3) reported engulfments and movement in separate panels. This is an exploratory reconstruction across files. No author-supplied key in these inputs maps XML locations or 3J tracks to 3H–I cells. In particular, the KM190 workbook and track experiment numbers differ.

| Source | Map and XML | Track stem | TXT field | Assumed XY centre in µm |
|---|---|---|---|---|
| A | KM188 Fish2 | km188_Exp2_20uM_PST-1_Fish1 | 4 | 21279.0, −2979.2 |
| B | KM190 Exp3 Fish1 | km190_Exp3_20uM_PST-1_Fish1 | 1 | 21525.3, 6100.6 |
| C | KM190 Exp3 Fish2 | km190_Exp3_20uM_PST-1_Fish2 | 2 | 21841.8, −3332.2 |

**A has discordant fish names.** The A tables retain `fish=2` from the MAX file and `track_fish=1` from the CSV. The stage field number is a separate identifier. Field 4 was selected after inspecting the coordinates. Comparison with field 1 tests the stage origin only. The difference of over 1 mm between origins makes this an easy control. It cannot adjudicate the animal name. No original identifier was changed.

## Geometry and scope

1. Use the separate XML X and Y calibrations in µm per pixel. Treat TXT field positions as millimetres and the midpoint of the 1024 × 1024 grid as pixel (511.5, 511.5). For each axis multiply the difference between the pixel and midpoint by the calibration and add the field position multiplied by 1000. Compare projected XY coordinates without fitting a translation, scale or rotation.
2. Each map displays 00:00. Extract the square yellow centre of each printed cross by four-connected components with red greater than blue, at least three pixels and bounding boxes of 3 × 3 pixels in B or 5 × 5 in A and C. The digit beside each cross was read manually. The top-to-bottom transcriptions are in `DIGITS`. Locate the nearest OFF time 1 spot to each cross in XY. Keep a candidate only when the nearest spot is unique and is not selected by another cross. The initial offsets range from 4.78 to 21.16 µm. For C label 1, the first and second neighbours are only 3.62 µm apart in distance from the cross.
3. Compare OFF time 60 with ON time 1 using XYZ in µm. Carry a candidate label across the boundary only if the two spots are strict nearest neighbours in both directions. Test the same link in XY and at OFF59–ON2 and OFF58–ON3 in XYZ. All 18 cross-derived links survive these checks with nominal XYZ distances of 0.69–6.78 µm. This is conditional on the selected starting spots and the original within-file tracking. No displacement threshold was imposed. Reciprocal neighbours can be far apart, as shown by an unlabelled A pair 57.35 µm apart. Among five repeated numeric IDs in A, four are 40.72–101.10 µm apart when joined by number. Track IDs need file context.
4. Treat MarkerZ in these MAX files as a candidate one-based frame. Nominal OFF covers frames 1–60 and ON covers 61–120. The two segments contain 60 track times each. The acquisition text alone does not establish the concatenation. The 177-frame limit for A and 120-frame limits for B and C come from the separate movie inventory check in `map_checks.csv`. A has two late-starting ON tracks, 1000001601 at time 11 and 1000002603 at time 18. They compete only at observed times. XML type numbers remain uninterpreted.
5. For each covered mark, find the nearest and second-nearest XY spots among **all** tracks present. A blank candidate means the closest track lacks a cross-derived label or the mark lacks coverage. No fallback to the closest labelled track. In the sensitivity columns for A, start ON at frame 63, motivated by the separate image comparison in `sync.py`. This changes the nearest spot for A mark 20 at frame 118 from candidate 2 to an unlabelled spot. A mark 18 at frame 127 lies outside both windows. It has no inferred position.
6. Compare the nominal geometry with X and Y reflections and with the other KM190 field after subtracting its own stage centre. As a time check, shift all mark-to-track times by the same 1–59 positions circularly within each 60-point segment, keeping the two phases separate. The true sequence is autocorrelated and wrapping creates artificial neighbours. These are descriptive challenges to geometric specificity, with no permutation p-value or claim of clock calibration.

## Read the results

| Map | Covered marks / XML | Closest spot carries a candidate / covered | Median distance, µm | Type 1 / 2 medians, µm | Shifts with lower median / 59 |
|---|---|---|---|---|---|
| A | 28/29 | 27/28 | 11.56 | 15.24 / 6.33 | 15 |
| B | 38/38 | 37/38 | 10.42 | 16.25 / 6.83 | 12 |
| C | 45/45 | 44/45 | 8.24 | 16.78 / 4.99 | 11 |

The nominal B and C fields give lower median distances than the exchanged fields at the original orientation (64.11 and 55.16 µm, respectively). Several alternative time shifts also improve the medians. The spatial evidence is stronger for field compatibility than for precise synchronization. The shorter distances for type 2 are an observation about annotation geometry. The type coding, possible differences in annotation placement and loss of depth prevent treating it as an independent classification of engulfment mechanisms.

- `geom_labels.csv` records the 12 B and C crosses, starting alternatives, candidate tracks and boundary controls. `geom_A_labels.csv` covers A separately.
- `geom_seam.csv` and `geom_A_seam.csv` list both directions for spots present at the boundary. Count one direction only when counting reciprocal pairs. The A file also reports the separation of identically numbered tracks.
- `geom_markers.csv` and `geom_A_markers.csv` give the XML order from one across types, projected distances and competitor gaps. The two stability flags test all four half-pixel diagonal offsets and the available adjacent frames within the segment. A value of zero means at least one perturbation changes the nearest spot. B marks 17 and 22 change between candidates 1 and 2 under an adjacent-frame check.
- `geom_summary.csv` and `geom_A_summary.csv` give all field, reflection and time controls. Nominal rows have both signs +1 and shift 0, using the named KM190 track fish or A field 4. Distances were compared before rounding to six decimals for export. Extra decimal places serve numerical checks only.

The denominator here is the number of marks or track positions, depending on the table. Marks share fields, cells and time. The results do not measure independent replicates, tracking accuracy, event attribution or a treatment effect. A definitive cell-level comparison would require the authors’ mapping or independent adjudication of the relevant image sequences and the event-selection rules.
