## Supplementary Data 1 for "What do neuronal engulfment sites reveal about individual microglia in the developing brain?": geometry.py

```
"""Offline geometric checks on KM190 Exp3 and KM188 Exp2. See geom_README.md."""
import argparse
import csv
import hashlib
import itertools
from pathlib import Path
import re
import xml.etree.ElementTree as ET
import zipfile

import numpy as np
from PIL import Image
from scipy import ndimage
from scipy.spatial.distance import cdist

COMMIT = "b588b46398af76b96a3a69bb59b8e64852adda6c"
ARCHIVE = "microglia_centrosome_b588b46.zip"
SHA = {
    "A.txt": "9b50d2764a5d4592f509f0ee218bc2b2474a7fdf48fe0a20ad3158c5946d5693",
    "A.xml": "5ae7b019ecdd613e28d50778f2e6f22ed083c43d45b7f05ac91c87be0ad9cb5e",
    "A.png": "d2b8b59cccc58b0543d3fc3f8a5fed43de034ca3cea1052d1e2c9559b7438701",
    "B.txt": "35351c3a4eec026d1a3a8e4bbd4491109e975fdb55b0b5ca7e4f1b84c8066eb8",
    "B.xml": "cd13ec02d6062053a96e55776bbe34abfde86e5ddbdeb6d967ede1e1c90222f6",
    "C.xml": "1f7988ac06aa3d51da0ffc182d374f09379e892ed6e153e01bf2d73a20674019",
    "B.png": "6a6ccba6239d13299cb374c142ade883cb2fd86a9837553b73ad79b47aeeb4e8",
    "C.png": "401b4d1298c7f9bb79c2599db9e2ad22e8db9de91d551b46dc15173446053027",
    ARCHIVE: "c8033f52ec3eb12de64f466d659cbb1b97173a1385e1fa358f55af3b67392950",
}
# Manually transcribed digits in order of increasing vertical coordinate.
DIGITS = {"A": [2, 1, 5, 6, 3, 4], "B": [6, 5, 4, 3, 2, 1], "C": [6, 1, 5, 2, 3, 4]}
FISH = {"A": 2, "B": 1, "C": 2}  # MAX names. A has a discordant track name.
STATES = ("OFF", "ON")
ORIGIN = np.array([511.5, 511.5])


def require(test, description):
    if not test:
        raise ValueError(description)


def save(out, name, rows):
    with (out / ("geom_" + name + ".csv")).open("w", encoding="utf-8", newline="") as f:
        writer = csv.DictWriter(f, list(rows[0]), lineterminator="\n")
        writer.writeheader()
        for row in rows:
            writer.writerow({key: f"{value:.6f}" if isinstance(value, (float, np.floating))
                             else value for key, value in row.items()})


def field_centres(path, km188=False):
    txt = path.read_text(encoding="utf-8-sig")
    for key, value in [("Width", 1024), ("Height", 1024), ("NumberOfTimePoints", 120 if km188 else 60)]:
        require(re.search(rf"(?m)^{key}={value}$", txt), key)
    locations = {}
    for block in txt.split("[FieldDefinition]")[1:]:
        d = dict(re.findall(r"(?m)^\s*(X|Y|FieldName)=([0-9.\-]+)$", block))
        locations[int(d["FieldName"])] = np.array([float(d[v]) for v in "XY"]) * 1000.
    require(set(locations) == {1, 4 if km188 else 2}, "field names")
    return locations


def landmarks(path, src):
    with Image.open(path) as im:
        rgb = np.asarray(im.convert("RGB"))
    require(rgb.shape == (1024, 1024, 3), "map dimensions")
    mask = rgb[:, :, 0] > rgb[:, :, 2]
    blobs = ndimage.label(mask)[0]
    rects = [r for r in ndimage.find_objects(blobs) if mask[r].sum() >= 3]
    width = 3 if src == "B" else 5
    squares = [r for r in rects if mask[r].shape == (width, width)]
    require(len(squares) == 6, "yellow cross centres")
    points = [[(v.start + v.stop - 1) / 2 for v in r[::-1]]
              for r in sorted(squares, key=lambda a: a[0].start)]
    return np.asarray(points)[np.argsort(DIGITS[src])]


def read_xml(path, fish, max_frame=120):
    xml = ET.parse(path)
    require(xml.findtext(".//Image_Filename").endswith(f"Fish{fish}.tif"), "map fish")
    require(xml.findtext(".//Calibration_Unit") == "micron", "XML unit")
    cal = np.array([float(xml.findtext(f".//{ax}_Calibration")) for ax in "XY"])
    marks = np.array([[int(m.findtext("Marker" + ax)) for ax in "XYZ"]
                      + [int(t.findtext("Type"))]
                      for t in xml.findall(".//Marker_Type") for m in t.findall("Marker")])
    require(np.all((marks[:, 2] >= 1) & (marks[:, 2] <= max_frame)), "candidate time index")
    require(set(marks[:, 3]) == {1, 2}, "marker types")
    return cal, marks


def read_tracks(z, fish, state, exp="km190_Exp3"):
    file = (f"microglia_centrosome-{COMMIT}/data/photostatin_migration_persistence/"
            f"{exp}_20uM_PST-1_Fish{fish}_{state}.csv")
    records = {}
    for row in csv.DictReader(z.read(file).decode("utf-8-sig").splitlines()[3:]):
        require(row["Unit"] == "µm", "track unit")
        key = row["TrackID"], int(row["Time"])
        require(key not in records, "duplicate track time")
        records[key] = [float(row["Position " + ax]) for ax in "XYZ"]
    ids = sorted({k[0] for k in records})
    expected = set(itertools.product(ids, range(1, 61)))
    if (exp, state) == ("km188_Exp2", "ON"):
        expected -= {("1000001601", t) for t in range(1, 11)}
        expected -= {("1000002603", t) for t in range(1, 18)}
    require(set(records) == expected, "unanticipated times or missing records")
    require(np.isfinite(list(records.values())).all(), "non-finite position")
    xyz = np.full((len(ids), 60, 3), np.nan)
    for (track, t), position in records.items():
        xyz[ids.index(track), t-1] = position
    return ids, xyz


def reciprocal(dist, i, j):
    # Strict minima on both sides. A tie cannot establish a candidate link.
    return bool(dist[i, j] < np.delete(dist[i], j).min()
                and dist[i, j] < np.delete(dist[:, j], i).min())


def boundary(src, tracks, cal, stage, crosses, out):
    fish = FISH[src]
    (off, a), (on, b) = tracks
    matrices = [cdist(a[:, -1-k, :dim], b[:, k, :dim])
                for dim, k in ((3, 0), (2, 0), (3, 1), (3, 2))]
    for matrix in matrices:
        matrix[np.isnan(matrix)] = np.inf  # missing positions are ineligible
    m = matrices[0]
    for state, first, second, mat in [("OFF", off, on, m), ("ON", on, off, m.T)]:
        for u, name in enumerate(first):
            if not np.isfinite(mat[u]).any():  # not present at the boundary
                continue
            v, w = np.argsort(mat[u], kind="stable")[:2]
            i, j = (u, v) if state == "OFF" else (v, u)
            flags = [int(reciprocal(mm, i, j)) for mm in matrices]
            out["seam"].append(dict(
                source=src, fish=fish, from_state=state, track_id=name, nearest_id=second[v],
                d3_um=mat[u, v], runner_id=second[w], runner3_um=mat[u, w],
                reverse_competitor3_um=np.delete(mat[:, v], u).min(),
                mutual3=flags[0], mutual2=flags[1], mutual3_59_2=flags[2],
                mutual3_58_3=flags[3]))
            if src == "A":
                # IDs repeated by value may denote spatially distant cells.
                out["seam"][-1]["same_numeric_id_d3_um"] = (
                    mat[u, second.index(name)] if name in second else "")
    distances = cdist((crosses - ORIGIN) * cal, a[:, 0, :2] - stage)
    nearest = distances.argmin(axis=1)
    # A cross is a printed landmark. No forced matching or label assignment for ties.
    candidates = [{}, {}]
    for label, dist in enumerate(distances, 1):
        i, alt = np.argsort(dist, kind="stable")[:2]
        j = m[i].argmin()
        flags = [int(reciprocal(mm, i, j)) for mm in matrices]
        unique = dist[i] < dist[alt] and np.sum(nearest == i) == 1
        if unique:
            candidates[0][i] = label
            if flags[0]:
                candidates[1][j] = label
        spot = (a[i, 0, :2] - stage) / cal + ORIGIN
        x, y = crosses[label - 1]
        out["labels"].append(dict(
            source=src, fish=fish, candidate_label=label, cross_x_px=x, cross_y_px=y,
            off_id=off[i], off1_x_px=spot[0], off1_y_px=spot[1], d_um=dist[i],
            runner_id=off[alt], runner_um=dist[alt], gap_um=dist[alt]-dist[i],
            unique=int(unique), on_id=on[j] if unique and flags[0] else "",
            seam3_um=m[i, j], forward_competitor3_um=np.delete(m[i], j).min(),
            reverse_competitor3_um=np.delete(m[:, j], i).min(),
            mutual3=flags[0], mutual2=flags[1], mutual3_59_2=flags[2],
            mutual3_58_3=flags[3]))
    return candidates


def match(src, tracks, cal, stage, marks, candidates, out, on_start=61):
    for pos, (x, y, frame, ty) in enumerate(marks, 1):
        seg, t = (0, frame-1) if frame <= 60 else (1, frame-on_start)
        if not 0 <= t < 60:
            out["markers"].append(dict(
                source=src, fish=FISH[src], marker_index=pos, marker_type=ty,
                x_px=x, y_px=y, frame=frame, state="", time="", track_id="",
                candidate_label="", d_um="", runner_id="", runner_label="", runner_um="",
                gap_um="", nearest_same_halfpx="", nearest_same_adjacent=""))
            continue
        ids, xyz = tracks[seg]
        point = (np.array([x, y]) - ORIGIN) * cal
        dif = xyz[:, t, :2] - stage - point
        dist = np.linalg.norm(dif, axis=1)
        i, alt = np.argsort(dist, kind="stable")[:2]
        labels = candidates[seg]
        shifts = [np.nanargmin(np.linalg.norm(dif + cal*np.array(offset), axis=1))
                  for offset in itertools.product((-0.5, 0.5), repeat=2)]
        nearby = [np.nanargmin(np.linalg.norm(xyz[:, tt, :2]-stage-point, axis=1))
                  for tt in (t-1, t+1) if 0 <= tt < 60]
        out["markers"].append(dict(
            source=src, fish=FISH[src], marker_index=pos, marker_type=ty,
            x_px=x, y_px=y, frame=frame, state=STATES[seg], time=t+1, track_id=ids[i],
            candidate_label=labels.get(i, "") if dist[i] < dist[alt] else "",
            d_um=dist[i], runner_id=ids[alt], runner_label=labels.get(alt, ""),
            runner_um=dist[alt], gap_um=dist[alt]-dist[i],
            nearest_same_halfpx=int(all(u == i for u in shifts)),
            nearest_same_adjacent=int(all(u == i for u in nearby))))


def controls(src, all_tracks, cal, stages, marks, out):
    # Compare relative XY coordinates in the two fields, removing the stage separation.
    marks = marks[marks[:, 2] <= 120]
    for field, tracks in all_tracks.items():
        fish = field if src != "A" else 1
        nominal = field == (4 if src == "A" else FISH[src])
        for sign in itertools.product((1, -1), repeat=2):
            shifts = range(60) if nominal and sign == (1, 1) else [0]
            for shift in shifts:
                values = np.zeros(len(marks))
                for seg, (_, xyz) in enumerate(tracks):
                    keep = (marks[:, 2]-1)//60 == seg
                    times = (marks[keep, 2]-1 + shift) % 60
                    obs = (marks[keep, :2]-ORIGIN)*cal*sign
                    errors = xyz[:, times, :2] - stages[field] - obs
                    values[keep] = np.nanmin(np.linalg.norm(errors, axis=2), axis=0)
                out["summary"].append(dict(
                    source=src, fish=FISH[src], track_fish=fish, sign_x=sign[0],
                    sign_y=sign[1], shift_within_hour=shift, n=len(marks),
                    median_um=np.median(values), n1=int(sum(marks[:, 3] == 1)),
                    median1_um=np.median(values[marks[:, 3] == 1]),
                    n2=int(sum(marks[:, 3] == 2)),
                    median2_um=np.median(values[marks[:, 3] == 2])))
                if src == "A":
                    out["summary"][-1]["field"] = field


def main():
    here = Path(__file__).resolve().parent
    p = argparse.ArgumentParser(description=__doc__)
    p.add_argument("--sources", type=Path,
                   default=Path("sources") if Path("sources/B.xml").is_file() else here/"sources")
    p.add_argument("--output", type=Path, default=Path.cwd())
    opts = p.parse_args()
    s = opts.sources
    archive = s/ARCHIVE
    if not archive.is_file():
        archive = here.parent/"revision_editorial_iscience_20261120"/"verification_sources"/ARCHIVE
    for key, hexhash in SHA.items():
        file = archive if key == ARCHIVE else s/key
        require(hashlib.sha256(file.read_bytes()).hexdigest() == hexhash, f"SHA256 {file}")
    stages = field_centres(s/"B.txt")
    with zipfile.ZipFile(archive) as z:
        data = {f: [read_tracks(z, f, state) for state in STATES] for f in (1, 2)}
        a_tracks = [read_tracks(z, 1, state, "km188_Exp2") for state in STATES]
    out = {name: [] for name in ("labels", "seam", "markers", "summary")}
    for src in ("B", "C"):
        fish = FISH[src]
        cal, marks = read_xml(s/(src+".xml"), fish)
        crosses = landmarks(s/(src+".png"), src)
        labels = boundary(src, data[fish], cal, stages[fish], crosses, out)
        match(src, data[fish], cal, stages[fish], marks, labels, out)
        controls(src, data, cal, stages, marks, out)
    # Keep the discordant file names explicit in a separate, exploratory branch.
    a_stages = field_centres(s/"A.txt", km188=True)
    a_cal, a_marks = read_xml(s/"A.xml", FISH["A"], max_frame=177)
    a_crosses = landmarks(s/"A.png", "A")
    a_out = {name: [] for name in out}
    a_labels = boundary("A", a_tracks, a_cal, a_stages[4], a_crosses, a_out)
    match("A", a_tracks, a_cal, a_stages[4], a_marks, a_labels, a_out)
    # Independent image inspection motivated a sensitivity check, no endpoint extension.
    alt = {"markers": []}
    match("A", a_tracks, a_cal, a_stages[4], a_marks, a_labels, alt, on_start=63)
    for ref, check in zip(a_out["markers"], alt["markers"], strict=True):
        require(ref["marker_index"] == check["marker_index"], "altered mark order")
        for key in ("time", "track_id", "candidate_label", "d_um"):
            ref[key + "_start63"] = check[key]
    controls("A", {k: a_tracks for k in a_stages}, a_cal, a_stages, a_marks, a_out)
    for name, rows in a_out.items():
        for row in rows:
            row.update(track_fish=1, field=row.get("field", 4))
        out["A_" + name] = rows
    opts.output.mkdir(parents=True, exist_ok=True)
    for name, rows in out.items():
        save(opts.output, name, rows)
        print(f"geom_{name}.csv  {len(rows)} rows")


if __name__ == "__main__":
    main()
```
