## Supplementary Data 1 for "What do neuronal engulfment sites reveal about individual microglia in the developing brain?": README.md

# Data S4 · How much cellular continuity is required by the count comparison?

This is an exploratory analysis after inspection of the public data. The two successive hours are observations of groups of six labeled cells per fish. The extent to which the groups contain the same individual cells is unknown. None of the derived image tables amends the published counts. The primary spatial result uses only the workbook. The time comparison in a separate study is reproduced in Data S3 and checked here.

## Reproduction

Use a fresh directory. Retain the distributed results as references and unpack a second copy to rerun. Python 3.10.20, openpyxl 3.1.5, NumPy 2.2.6, SciPy 1.15.3 and Pillow 12.0.0 were used. Run with assertions enabled. No GPU or random initialization is used. Allow about 1 GB for the public inputs. The source images are **maximum intensity projections**. They do not retain the original 3D optical sections.

1. Obtain the files listed in inputs.json using the supplied URLs and local names under sources/. The optional downloader checks hashes before accepting new files. A changed source must be checked separately.
2. In the directory containing this file run the following commands. The second runs offline and checks all 23 reference files after normalizing line endings. Some numerical libraries can differ in the last digit. Inspect any mismatch. Instructions for the underlying public records, coordinate assumptions and alternate matches are in geom_README.md.
3. The third command is an independent logical check, run with Lean 4.19.0 and Init. It is not needed to regenerate the tables.

```
python fetch_sources.py
python reproduce.py
lean Limites.lean
```

## From files to evidence

- **source_rows.csv** links each record to a row of [Figure 3 source data 4](https://cdn.elifesciences.org/articles/82094/elife-82094-fig3-data4-v1.xlsx). BM is a branch capture, NBM is non-branch capture at the soma. Phase 0 precedes activation and phase 1 is during activation. The rows are six records from each fish per hour, including zero captures. A, B and C in the comparison tables refer provisionally to KM188 Exp2 F2, KM190 Exp5 F1 and KM190 Exp5 F2 in that order.
- **condition.py** computes por_pez.csv, sensibilidad.csv and referencia.csv. An active record has at least one capture. Within each fish-hour fix cell totals and site totals. A vector with bᵢ branch slots among tᵢ events in cell i receives weight ∏ C(tᵢ,bᵢ). Convolve counts of soma-only records across the three fish by phase. This preserves the observed site shift and assumes that any event slot could carry either site label subject to the totals. It ignores spatial accessibility. No p value, population inference or cell specialization test follows. The code also checks the single strict reversal among 17 comparisons from the separate F6c sheet of [Barber et al.](https://doi.org/10.1016/j.celrep.2025.116509).
- **frames.py** verifies TIFF layout, timestamps and the file name in each XML. For each map, compare its grayscale pixels with every movie frame, sampling every fourth pixel in rows 80–909 and columns 50–979 (zero based), excluding colored pixels. Clip fluorescence to the ImageJ display range before computing Pearson correlations. All maps scored highest at their own first frame. See frames.csv and map_checks.csv. For each mark, marks.csv also compares mean signal in a 7 × 7 pixel patch with its rotation around the image center. This describes signal at a location and cannot identify the cell. MarkerZ is interpreted provisionally as a one-based frame index. The within-type index in marks.csv differs from the whole-file index in the geometry tables. Use source, type and coordinates when joining.
- **geometry.py** compares 3D movement tracks and 2D labels. See [the detailed audit](geom_README.md). The 18 candidates retained mutual proximity at the boundary, also for two wider frame spacings. Displacements of these candidates were 0.69–6.78 µm at the boundary. The numbers on a map, track identifiers and identities of cells that closed phagosomes are different quantities. There is no verified event key.
- **sync.py** scores every possible contiguous 60-frame window for each set of OFF and ON positions. At each projected center, average fluorescence at 36 pixels in a square (offsets −5, −3, −1, 1, 3 and 5 along both axes). Compare the mean log of positive averages and their median. These descriptive scores can be affected by brightness. The largest mean log in positions.csv favors starts at frames 1 and 63 in A and 1 and 61 in B and C. For C OFF the highest median occurs at frame 3. No frame was chosen to improve a workbook match. The nominal start remains 1 and 61 throughout.
- **reconcile.py** retains all 112 marks when comparing animal totals (animal_matches.csv). Even the best permutation requires at least six mark additions or removals if a mark is to equal a recorded success. Different eligibility rules or annotation versions could explain the discrepancy. Under the nominal timing assumption one A mark at frame 127 lacks coverage and one mark per fish is closest to a track outside the six. The remaining 108 yield provisional site counts in candidate_cells.csv. Blanks in the geometric tables indicate unavailable tracks or noncandidate neighbors. No missing mark is silently assigned to a cell.
- **candidate_check.csv** compares both coding directions. Absolute error sums the absolute differences over two types, two hours and six candidate labels. Each of 720 permutations per fish relabels candidate trajectories in the same way in both hours. Preserving the numbers minimizes error in each fish under type 1 = BM, with 1, 2 and 2 minimizing permutations including the original. This is distinct from permuting the two hours of spreadsheet records relative to one another. Agreement for both counts is 19/36 cell-hours including two zero records, versus 7/36 under reverse coding. Four labels match in both hours (A3, A4, B6 and C6). Shifting A ON to frame 63 leaves 107 assigned marks and the same agreement counts (coverage.json). This is a sensitivity check of an attribution rule, not a measure of the authors’ error rate.
- **retention.py** computes the extrema in retention.csv by dropping pairs from every complete matching. Different endpoints can have different extremizers. Joint means strictly fewer BM and strictly more NBM. Fixed joint also requires an identical total. BM_to_NBM_only requires at least one prior BM and a positive second total entirely NBM. Fraction fall requires both totals positive. Optimization is within each fish, followed by enumeration of feasible totals shared across fish. No matching crosses animals.
- **witness.py** independently enumerates all 13,327 partial one-to-one matches per fish. In witnesses.json each key is the total number m of cells represented in both hours. The two entries give first a minimizing and then a maximizing example. Each entry gives the pooled count, then the count and explicit [pre label, ON label] pairs by fish. validate.py checks the 38 examples against the source rows. There is no probability distribution over matches.
- **Limites.lean** checks a lower bound given a full matching minimum, the five-active-cell example, and the duration reversal under the stated intervals. It does not prove the observed data, spatial assumptions or the enumeration. See lean_output.txt for dependencies. Core numerical summaries are in comprobacion.json.

## What would resolve the remaining uncertainty?

For each scored closure, an unambiguous record would identify the source movie, frame, cell used for the workbook, site category, inclusion decision and correspondence across the two hours. A direct trace from the closing branch to the soma in the optical sections could challenge a nearest-center assignment. The geometric candidates are useful for locating those cases. They do not replace that observation.

[Original study](https://doi.org/10.7554/eLife.82094) · [Image archive](https://www.ebi.ac.uk/biostudies/bioimages/studies/S-BIAD564) · [Pinned repository](https://github.com/max-brambach/microglia_centrosome/tree/b588b46398af76b96a3a69bb59b8e64852adda6c).
