## Supplementary Data 1 for "What do neuronal engulfment sites reveal about individual microglia in the developing brain?": reconcile.py

```
"""Falsification checks only. No labels reconstructed from residuals."""
from pathlib import Path
import csv,itertools
import numpy as np
def read(n):return list(csv.DictReader(open(n,encoding='utf8')))
def write(n,rows):
    with open(n,'w',newline='') as f:
        w=csv.DictWriter(f,list(rows[0]));w.writeheader();w.writerows(rows)
d=read('source_rows.csv');m=read('marks.csv')
fish=sorted(set(x['animal'] for x in d))
table=np.zeros((3,2,6,2),dtype=int)
for r in d:table[fish.index(r['animal']),int(r['phase']),int(r['label'])-1]=int(r['BM']),int(r['NBM'])
xml=np.array([sum(r['movie']==i for r in m) for i in 'ABC'])
t=table.sum(axis=(1,2,3))
out=[]
for p in itertools.permutations(range(3)):
    error=abs(xml-t[list(p)])
    out.append(dict(match='|'.join(fish[k] for k in p),min_edits=int(error.sum())))
write('animal_matches.csv',out)
assert min(r['min_edits'] for r in out)==6
# Nominal windows use plain order and t=1..60 followed by 61..120.
# No attempts to reassign individual discrepant marks.
g=read('geom_markers.csv')
if Path('geom_A_markers.csv').exists():g+=read('geom_A_markers.csv')
res=[];rows=[]
for j,key in enumerate('ABC'):
    events=[r for r in g if r['source']==key and int(r['frame'])<=120]
    if not events:continue
    a=np.zeros((2,6,2),int)
    for r in events:
        if r['candidate_label'] in list('123456'):
            a[int(int(r['frame'])>60),int(r['candidate_label'])-1,int(r['marker_type'])-1]+=1
    b=table[j]
    for h,c in itertools.product(range(2),range(6)):
        rows.append(dict(source=key,phase=h,label=c+1,T1=a[h,c,0],T2=a[h,c,1],BM=b[h,c,0],NBM=b[h,c,1],same_total=int(a[h,c].sum()==b[h,c].sum()),same_both_nominal=int(np.all(a[h,c]==b[h,c]))))
    for order in (0,1):
        pred=a if not order else a[:,:,::-1]
        n=[abs(pred[:,p,:]-b).sum() for p in itertools.permutations(range(6))]
        res.append(dict(source=key,within_first120=len(events),assigned_to_six=a.sum(),T1_assumed='NBM' if order else 'BM',
            equal_site_pairs=int((pred==b).all(axis=2).sum()),equal_totals=int((pred.sum(axis=2)==b.sum(axis=2)).sum()),
            abs_error=n[0],min_abs_error_if_relabelled=min(n),permutations_as_good_or_better=sum(k<=n[0] for k in n)))
write('candidate_cells.csv',rows);write('candidate_check.csv',res)
for r in res:print(*r.values())
```
