## Supplementary Data 1 for "What do neuronal engulfment sites reveal about individual microglia in the developing brain?": reproduce.py

```
"""Run from this directory, with sources under sources/. No network."""
from pathlib import Path
import subprocess,sys,json,hashlib
if not __debug__:raise RuntimeError('Do not use python -O')
for obj in json.loads(Path('inputs.json').read_text()):
    p=Path('sources')/obj['file']
    sha=hashlib.sha256()
    with p.open('rb') as f:
        for x in iter(lambda:f.read(2**20),b''):sha.update(x)
    if sha.hexdigest()!=obj['sha256']:raise ValueError(p)
    if 'bytes' in obj:
        desc=Path(str(p)+'.json')
        if not desc.exists():desc.write_text(json.dumps(obj,indent=2),encoding='utf8')
for script in ['condition','retention','witness','frames','geometry','sync','reconcile','validate']:
    subprocess.run([sys.executable,'-B',script+'.py'],check=True)
if Path('expected.sha256').exists():
    for line in Path('expected.sha256').read_text().splitlines():
        h,p=line.split('  ',1)
        actual=hashlib.sha256(Path(p).read_bytes().replace(b'\r\n',b'\n')).hexdigest()
        if h!=actual:raise ValueError('Check computed file against reference or environment: '+p)
    print('Every reference result matches after normalizing line endings.')
```
