## Supplementary Data 1 for "What do neuronal engulfment sites reveal about individual microglia in the developing brain?": retention.py

```
"""Exact bounds over partial one-to-one correspondences, within each animal."""
import json, csv, itertools as it, hashlib, openpyxl
from pathlib import Path
sources=Path('sources')
path=sources/'elife-82094-fig3-data4-v1.xlsx'
assert hashlib.sha256(path.read_bytes()).hexdigest()==json.loads(Path('sources.json').read_text('utf8'))[1]['sha256']
d={};audit=[]
for i,row in enumerate(openpyxl.load_workbook(path,read_only=True,data_only=True)['Km187_DMSO_Fish1'].values,1):
    ident,t,k,s,b,n=row[:6]
    if ident:fish=ident
    if t not in ('Pre-PST-1','PST-1-ON'):continue
    assert b+s==n
    phase=int(t=='PST-1-ON')
    bucket=d.setdefault(fish,[{},{}])[phase]
    assert k not in bucket
    bucket[k]=(b,s)
    audit.append([fish,phase,k,b,s,n,i])
def write(file,fields,rows):
    with open(file,'w',newline='',encoding='utf8') as f:
        w=csv.writer(f);w.writerow(fields.split());w.writerows(rows)
write('source_rows.csv','animal phase label BM NBM total sheet_row',audit)
def bounds(x,y):
    if x is None:return y
    return [(min(l,u),max(r,v)) for (l,r),(u,v) in zip(x,y)]
def plus(x,y):return [(l+u,r+v) for (l,r),(u,v) in zip(x,y)]
def derive(u,v):
    a,b=u;c,e=v
    return (int(a>c and b<e),int(a>c and b<e and a+b==c+e),int(a>0 and c==0 and e>0),int(c*(a+b)<a*(c+e)))
def flatten(x):return [k for pair in x for k in pair]
rows=[];combined={0:[(0,0)]*4}
for fish,(u,v) in sorted(d.items()):
    assert list(u)==list(v)==list(range(1,7))
    lim={}
    for p in it.permutations(v):
        marks=[derive(u[a],v[b]) for a,b in zip(u,p)]
        # Any subset of m matched cells can be extended to a full permutation.
        # For each binary endpoint separately take the m lowest or highest values.
        for m in range(7):
            vals=[(max(0,sum(x)-(6-m)),min(m,sum(x))) for x in zip(*marks)]
            lim[m]=bounds(lim.get(m),vals)
    out={}
    for m,z in lim.items():
        rows.append([fish,m]+flatten(z))
        for n,w in combined.items():out[m+n]=bounds(out.get(m+n),plus(z,w))
    combined=out
for m,z in sorted(combined.items()):rows.append(['pooled',m]+flatten(z))
write('retention.csv','animal retained joint_min joint_max fixed_joint_min fixed_joint_max BM_to_NBM_only_min BM_to_NBM_only_max fraction_fall_min fraction_fall_max',rows)
assert combined[18][0]==(5,14) and combined[18][1]==(0,10)
print(rows[-1],rows[-5],rows[-6])
```
