## Supplementary Data 1 for "What do neuronal engulfment sites reveal about individual microglia in the developing brain?": sync.py

```
"""Check projected position support across time. Exploratory comparison, no re-labelling."""
import zipfile,csv,numpy as np,xml.etree.ElementTree as et
from pathlib import Path
from PIL import Image
src=Path('sources')
z=zipfile.ZipFile(src/'microglia_centrosome_b588b46.zip')
out=[]
for name,movie,centre in [('A','km188_Exp2_20uM_PST-1_Fish1_', [21279,-2979.2]),('B','km190_Exp3_20uM_PST-1_Fish1_',[21525.3,6100.6]),('C','km190_Exp3_20uM_PST-1_Fish2_',[21841.8,-3332.2])]:
    im=Image.open(src/(name+'.tif'))
    frames=im.n_frames
    a=np.memmap(src/(name+'.tif'),offset=im.tile[0][2],dtype='>u2',mode='r',shape=(frames,1024,1024))
    doc=et.parse(src/(name+'.xml'))
    px=[float(doc.findtext('.//'+k+'_Calibration')) for k in 'XY']
    for state in ('OFF','ON'):
        f=next(k for k in z.namelist() if 'photostatin_migration' in k and k.endswith(movie+state+'.csv'))
        rows=np.array([[float(k[0]),float(k[1]),int(k[6])-1] for k in csv.reader(z.read(f).decode().splitlines()[4:]) if len(k)>7])
        xy=np.round((rows[:,:2]-centre)/px+511.5).astype(int)
        offsets=np.array([(x,y) for x in range(-5,6,2) for y in range(-5,6,2)])
        pts=xy[:,None,:]+offsets[None,:,:]
        assert pts.min()>=0 and pts.max()<1024
        # Per position and film frame, intensity averaged across a small square.
        table=np.array([frame[pts[:,:,1],pts[:,:,0]].mean(axis=1) for frame in a])
        t=rows[:,2].astype(int)
        # Same set of coded positions for every possible 60-frame window.
        scores=[]
        for j in range(frames-59):
            v=table[t+j,np.arange(len(t))]
            scores.append((name,state,j+1,len(t),round(np.log(v).mean(),6),round(np.median(v),4)))
        out.extend(scores)
        print(name,state,'highest mean log',max(scores,key=lambda r:r[4]),'highest median',max(scores,key=lambda r:r[5]))
with open('positions.csv','w',newline='') as f:
    w=csv.writer(f);w.writerow(['source','state','start_frame','positions','mean_log_signal','median_signal']);w.writerows(out)
```
