## Supplementary Data 1 for "What do neuronal engulfment sites reveal about individual microglia in the developing brain?": validate.py

```
"""Independent consistency checks on the analytical files. Run only after the analyses."""
from pathlib import Path
from collections import Counter
import csv, json,hashlib
def read(p):
    return list(csv.DictReader(open(p,encoding='utf8')))
def digest(p):
    h=hashlib.sha256()
    with p.open('rb') as f:
        for b in iter(lambda:f.read(1024*1024),b''):h.update(b)
    return h.hexdigest()
for a in json.loads(Path('inputs.json').read_text()):
    p=Path('sources')/a['file']
    assert digest(p)==a['sha256'],p
summary=json.loads(Path('comprobacion.json').read_text())
assert summary['strict']==[[12,13,True,True]]
assert sorted([sum(int(o['total']) for o in read('source_rows.csv') if o['animal']==k) for k in set(r['animal'] for r in read('source_rows.csv'))])==[31,36,43]
r=read('candidate_cells.csv')
assert len(r)==36 and sum(int(t['same_both_nominal']) for t in r)==19
covers=read('geom_markers.csv')+read('geom_A_markers.csv')
assert len(covers)==112
labels=read('geom_labels.csv')+read('geom_A_labels.csv')
assert len(labels)==18 and all(q[k]=='1' for q in labels for k in ['mutual3','mutual2','mutual3_59_2','mutual3_58_3'])
assert [round(op(float(q['seam3_um']) for q in labels),2) for op in (min,max)]==[.69,6.78]
assert len(read('frames.csv'))==417
for a in read('map_checks.csv'):
    assert int(a['max_frame'])==1 and float(a['first'])>float(a['best_other_movie'])
def compare(rule):
    kept=Counter();total=0
    for a in covers:
        start=63 if rule and a['source']=='A' else 61
        z=int(a['frame'])
        if 60<z<start or z>=start+60:continue
        candidate=a['candidate_label_start63'] if start==63 and z>=start else a['candidate_label']
        if candidate in list('123456'):
            kept[a['source'],int(z>=start),candidate,a['marker_type']]+=1;total+=1
    ok=Counter()
    for a in r:
        k=(a['source'],int(a['phase']),a['label'])
        v=[kept[k+(t,)] for t in ['1','2']]
        if not rule:assert v==[int(a['T1']),int(a['T2'])]
        if v==[int(a['BM']),int(a['NBM'])]:ok[k[0],k[2]]+=1
    return dict(marks_to_six=total,rows_reproduced=sum(ok.values()),both_hours=[''.join(pair) for pair,j in sorted(ok.items()) if j==2])
m=compare(False)
assert m==dict(marks_to_six=108,rows_reproduced=19,both_hours=['A3','A4','B6','C6'])
# Witnesses are checked independently against the input row table and forbidden to reuse a cell.
d={(k['animal'],int(k['phase']),int(k['label'])):(int(k['BM']),int(k['NBM'])) for k in read('source_rows.csv')}
bounds={int(k['retained']):k for k in read('retention.csv') if k['animal']=='pooled'}
for n,cols in json.loads(Path('witnesses.json').read_text()).items():
    for side,(amount,vals) in zip(['min','max'],cols):
        N=K=0
        for f,(num,pairs) in vals.items():
            assert len(set(x for x,y in pairs))==len(set(y for x,y in pairs))==len(pairs)
            nhit=sum(d[f,0,x][0]>d[f,1,y][0] and d[f,0,x][1]<d[f,1,y][1] for x,y in pairs)
            assert nhit==num
            N+=len(pairs);K+=nhit
        assert N==int(n) and K==amount==int(bounds[N]['joint_'+side])
print('Validated 38 witnesses, 417 frames, 112 marks, 18 track candidates, 36 records and source digests.')
print(m,compare(True))
Path('coverage.json').write_text(json.dumps(dict(start61=m,A_start63=compare(True)),indent=2))
```
