## Supplementary Data 1 for "What do neuronal engulfment sites reveal about individual microglia in the developing brain?": witness.py

```
"""Direct enumeration of every partial matching, including explicit witnesses."""
from itertools import permutations, combinations, product
import csv,json
from collections import defaultdict
data=defaultdict(lambda:[{},{}])
for r in csv.DictReader(open('source_rows.csv')):
    data[r['animal']][int(r['phase'])][int(r['label'])]=(int(r['BM']),int(r['NBM']))
def indicator(before,after):
    b,s=before;j,k=after
    return int(j<b and k>s)
def all_m(u,v,n):
    for L in combinations(u,n):
        for R in permutations(v,n):
            matches=list(zip(L,R))
            yield sum(indicator(u[x],v[y]) for x,y in matches),matches
x={};count=0
for f,(u,v) in sorted(data.items()):
    z=[]
    for n in range(7):
        examples=list(all_m(u,v,n));count+=len(examples)
        z.append((min(examples),max(examples)))
    x[f]=z
assert count==3*13327
results={}
for t in range(19):
    candidates=[]
    for nums in product(range(7),repeat=3):
        if sum(nums)!=t:continue
        for index in (0,1):
            a={f:x[f][n][index] for f,n in zip(x,nums)}
            candidates.append((sum(w for w,p in a.values()),a))
    results[t]=[op(candidates,key=lambda a:a[0]) for op in [min,max]]
for r in csv.DictReader(open('retention.csv')):
    if r['animal']=='pooled':
        assert [k for k,v in results[int(r['retained'])]]==[int(r['joint_min']),int(r['joint_max'])]
assert [results[t][0][0] for t in range(19)]==[max(t-13,0) for t in range(19)]
open('witnesses.json','w').write(json.dumps(results,indent=1))
print(count,'partial mappings. Minimum joint shifts at 13, 14, 18:',*[results[k][0][0] for k in (13,14,18)])
```
