## Supplementary Data 1 for "What do neuronal engulfment sites reveal about individual microglia in the developing brain?": check_tracks.md

# Which links are actually present in the archived tracking data?

Every one of the 5,313 published 3D positions for the six selected windows has a unique time-and-coordinate match among 5,315 archived spots. The **within-window** files support the same 89 groups of linked positions. For one group, sorting by time changes an edge. The files contain separate OFF and ON windows. **The cross-window links remain geometric candidates.** No comparison here establishes which cell engulfed a target.

## Reproduce without a network connection

Run `python -B check_tracks.py` with Python 3.10 or newer. Only the standard library is used. The script writes eight CSVs next to itself. Inputs may be placed beside it or in `sources/`. It also searches the working directory and its `sources/`, the sibling `trazabilidad_20261213/` and its `sources/`, then the local editorial archive for the zip. `check_tracks_inputs.csv` gives SHA-256 digests for the actual local inputs. The archive digest is checked before use.

1. Use `spots0.csv` through `spots5.csv`, `edges0.csv` through `edges5.csv` and `ims0.json` through `ims5.json`. The extractor `tracks.py` reads `Scene/Content/Points0` arrays CoordsXYZR, Time and Edges from the [S-BIAD564 study](https://www.ebi.ac.uk/biostudies/bioimages/studies/S-BIAD564). The inputs are saved tracking objects within the IMS files. This check starts from their extracted tables and does not perform image segmentation or independently repeat the source extraction.
2. For C ON include `spot_Spot_3.csv`, `spot_TrackObject0_3.csv` and `spot_TrackEdge0_3.csv` from `Scene8/Content/Points0`. This is a second representation of the same recorded graph.
3. Use `microglia_centrosome_b588b46.zip` at [commit b588b46398af76b96a3a69bb59b8e64852adda6c](https://github.com/max-brambach/microglia_centrosome/tree/b588b46398af76b96a3a69bb59b8e64852adda6c/data/photostatin_migration_persistence). The six position tables are associated with [Möller et al., Figure 3J](https://elifesciences.org/articles/82094#fig3). Their exact names and the corresponding IMS paths are in `check_tracks.csv`.
4. Include `geom_labels.csv` and `geom_A_labels.csv` from the previous geometric comparison. The printed cross positions and proposed track identifiers come from those tables. The comparison tests their compatibility with higher-precision positions. It cannot validate the original reading of a printed digit or its biological meaning.

## Comparison and controls

| Input index | Map | Window | IMS spots | Public positions | Linked groups | IMS edges | Shared edges |
|---|---|---|---:|---:|---:|---:|---:|
| 0 | A | ON | 1,053 | 1,053 | 18 | 1,035 | 1,035 |
| 1 | A | OFF | 960 | 960 | 16 | 944 | 944 |
| 2 | B | ON | 900 | 900 | 15 | 885 | 885 |
| 3 | C | ON | 720 | 720 | 12 | 708 | 707 |
| 4 | B | OFF | 902 | 900 | 15 | 885 | 885 |
| 5 | C | OFF | 780 | 780 | 13 | 767 | 767 |
| Total | | | 5,315 | 5,313 | 89 | 5,224 | 5,223 |

**Positions.** The extracted IMS row index and `time0` are zero-based. Convert time to one-based indexing before comparison. Match within a window on time and three decimal coordinates in µm, with each IMS coordinate rounded to six significant digits, breaking exact ties away from zero. This export convention was inferred from the positions. The script requires a unique match and disallows reuse. The largest 3D discrepancy before rounding was 0.050244 µm. The closest alternative at the same time was 9.573724 µm away. These quantify correspondence between exports, not biological localization error. Across the 30 alternative file pairings, zero positions shared that four-part key. Two isolated IMS spots in B OFF, row indices 861 and 876 at times 58 and 59, had no incident edges and no public position. All 89 non-isolated graph components corresponded exactly to the sets of rows sharing a public TrackID within a file. The two partial tracks in A ON were retained.

**Edges.** The public position tables group spots by TrackID. We inferred an adjacency between each pair of successive times in the same group. These inferred links are a comparison rule. Only the IMS graph explicitly stores edges. Eight A ON pairs have the later time first in storage. Comparing endpoints without orientation gives 5,223 shared links among 5,224 in each representation. One pair appears only in each set, so the union contains 5,225 pairs.

In **C ON, TrackID 1000000272**, the IMS graph connects time 22 to both 23 and 26 and retains the path from 23 through 24 to 25. Time sorting instead links 25 to 26. The stored edge from spot 25043 to 25095 differs from the inferred edge from 25088 to 25095. The second IMS representation agrees on all 708 C ON edges, including their recorded orientation, on all 720 spot IDs and on all 2,160 coordinate values after conversion to binary32. The three incident edges at spot 25043 describe a tracking graph. They provide no evidence of cell division or process branching. This track is the ON candidate for map C label 6. A stable boundary correspondence can coexist with internal ambiguity.

**Between windows.** Recompute the closest projected OFF spot at time 1 for each of 18 numbered crosses. Map a zero-based cross coordinate p to the image extent by adding (p + 0.5) × (maximum − minimum) / size to the minimum on each axis. All 18 nearest starting spots agree with the earlier comparison. For OFF60 and ON1, all 18 candidate pairs remain strict mutual nearest neighbours in 3D, at 0.689–6.782 µm. They remain reciprocal in XY and at OFF59–ON2 and OFF58–ON3 in XYZ. The two isolated IMS spots could compete whenever present. All 348 directed neighbour checks on the 87 shared boundary endpoints across four comparisons preserved the identity of the nearest endpoint. The 348 checks are dependent. The temporal gap between files and the identity of the cell or process making a capture cannot be recovered from endpoint proximity.

These observations strengthen the correspondence between the selected IMS tracking objects and the movement tables. The KM188 map is named Fish2 and the position table Fish1. KM190 is labelled Exp3 for these movies and Exp5 in the capture workbook. Matching positions alone does not reconcile the workbook or prove a shared event key.

## Tables

- `check_tracks.csv` contains one summary row per file. `check_tracks_pairings.csv` reports all 36 file combinations.
- `check_tracks_points.csv` maps each zero-based IMS index to the public spot and track IDs, if present. Component indices are local minima of connected sets. Blank entries denote isolated spots.
- `check_tracks_edges.csv` lists the union of stored and inferred pairs. Filter unequal `ims_link` and `inferred_time_link` to inspect the discrepancy. The original direction is preserved in `ims_a` and `ims_b`.
- `check_tracks_scene8.csv` checks the C ON identifiers, coordinates, and outgoing edges. The object list row is not a time index.
- `check_tracks_boundary.csv` contains both directions for every public endpoint. `check_tracks_labels.csv` restricts the comparison to the 18 proposed links and records the nearest competitors.
- `check_tracks_inputs.csv` lists local input provenance. Extra decimal places throughout support computational checks only.
