## Supplementary Data 1 for "What do neuronal engulfment sites reveal about individual microglia in the developing brain?": check_tracks.py

```
"""Cross-check the six IMS position graphs, public 3J positions and v2 candidates.

Only local tables are read. Nothing here attributes an engulfment to a cell.
"""
from collections import Counter, defaultdict
import csv
from decimal import Decimal as D, ROUND_HALF_UP
from hashlib import sha256
import json
from math import dist
from pathlib import Path
import zipfile
from struct import pack

HERE = Path(__file__).resolve().parent
V2 = HERE.parent / "trazabilidad_20261213"
ARCHIVE = "microglia_centrosome_b588b46.zip"
COMMIT = "b588b46398af76b96a3a69bb59b8e64852adda6c"
SAMPLES = [("A", "ON"), ("A", "OFF"), ("B", "ON"),
           ("C", "ON"), ("B", "OFF"), ("C", "OFF")]
STEM = {"A": "km188_Exp2_20uM_PST-1_Fish1", "B": "km190_Exp3_20uM_PST-1_Fish1",
        "C": "km190_Exp3_20uM_PST-1_Fish2"}
FILES = []


def check(test, message):
    if not test:
        raise ValueError(message)


def source(name):
    for folder in (HERE, HERE/"sources", Path.cwd(), Path.cwd()/"sources", V2,
                   V2/"sources", HERE.parent/"revision_editorial_iscience_20261120"/"verification_sources"):
        path = folder/name
        if path.is_file():
            digest = sha256(path.read_bytes()).hexdigest()
            if name == ARCHIVE:
                check(digest == "c8033f52ec3eb12de64f466d659cbb1b97173a1385e1fa358f55af3b67392950",
                      "Unexpected archive hash")
            FILES.append(dict(file=name, sha256=digest, bytes=path.stat().st_size))
            return path
    raise FileNotFoundError(name)


def rows(name):
    with source(name).open(encoding="utf-8-sig", newline="") as f:
        return list(csv.DictReader(f))


def save(name, values):
    with (HERE/("check_tracks"+name+".csv")).open("w", encoding="utf-8", newline="") as f:
        w = csv.DictWriter(f, list(values[0]), lineterminator="\n")
        w.writeheader()
        for row in values:
            w.writerow({k: f"{v:.9f}" if isinstance(v, float) else v for k, v in row.items()})


def six(x):
    # Decimal input retains exact half cases in the local nine-decimal extracts.
    return x.quantize(D(1).scaleb(x.adjusted()-5), rounding=ROUND_HALF_UP)


def extract(i, archive, pt, links, reports):
    key, state = SAMPLES[i]
    meta = json.loads(source(f"ims{i}.json").read_text(encoding="utf-8-sig"))
    d = dict(index=i, source=key, state=state)
    path = meta["ims"]
    expect_field = "F0" if key == "B" else "F1"
    check(meta["index"] == i and meta["frames"] == 60 and path.endswith(expect_field+".ims")
          and STEM[key].split("_")[0]+"/" in path and ("405nm" in path) == (state == "ON"),
          f"Sample mapping {i}")
    centres = rows(f"spots{i}.csv")
    edges = [(int(r["a"]), int(r["b"])) for r in rows(f"edges{i}.csv")]
    check(len(centres) == meta["n_centres"] and len(edges) == meta["n_edges"], "IMS counts")
    t = [int(r["time0"])+1 for r in centres]
    xyz = [tuple(D(r[k]) for k in "xyz") for r in centres]
    index = defaultdict(list)
    for j, point in enumerate(xyz):
        index[t[j], tuple(map(six, point))].append(j)
    fname = (f"microglia_centrosome-{COMMIT}/data/photostatin_migration_persistence/"
             f"{STEM[key]}_{state}.csv")
    gh = list(csv.DictReader(archive.read(fname).decode("utf-8-sig").splitlines()[3:]))
    by_time = defaultdict(list)
    for j, time in enumerate(t):
        by_time[time].append(j)
    track = {}
    obs = {}
    errors, runner, steps = {}, {}, {}
    tids = defaultdict(dict)
    for row in gh:
        check(row["Unit"] == "µm", "Coordinate unit")
        time = int(row["Time"])
        pos = tuple(D(row["Position "+axis]) for axis in "XYZ")
        options = index[time, pos]
        check(len(options) == 1 and options[0] not in obs, f"Non-unique match {i} {row}")
        j = options[0]
        tid = row["TrackID"]
        check(tid and time not in tids[tid], f"Repeated time {i} {tid}")
        tids[tid][time] = j
        track[j] = tid
        obs[j] = pos
        steps[j] = row["ID"]
        errors[j] = dist(pos, xyz[j])
        runner[j] = min(dist(pos, xyz[q]) for q in by_time[time] if q != j)
    # A public track ID groups positions. Chronological adjacencies are reconstructed.
    chronological = {}
    for tid, times in tids.items():
        order = sorted(times)
        for a, b in zip(order, order[1:]):
            check(b-a == 1, f"Non-consecutive time {i} {tid}")
            chronological[times[a], times[b]] = tid
    # Canonicalize by recorded time, never by the order of rows.
    stored = {}
    adj = defaultdict(set)
    for a, b in edges:
        check(0 <= a < len(t) and 0 <= b < len(t) and t[a] != t[b], "IMS edge endpoints")
        pair = (a, b) if t[a] < t[b] else (b, a)
        check(pair not in stored, "Duplicate edge")
        stored[pair] = (a, b)
        adj[a].add(b)
        adj[b].add(a)
    # Compare the undirected connected components against complete public track sets.
    unseen = set(adj)
    component = {}
    while unseen:
        start = min(unseen)
        stack = [start]
        while stack:
            j = stack.pop()
            if j in unseen:
                unseen.remove(j)
                component[j] = start
                stack.extend(adj[j])
    check(set(track) == set(adj), f"Isolated exported or linked unexported position {i}")
    for tid, times in tids.items():
        check(len({component[j] for j in times.values()}) == 1, "Split track")
    check(len(set(component.values())) == len(tids), "Merged tracks")
    for j, point in enumerate(xyz):
        x, y, z = point
        xr, yr, zr = obs.get(j, ("", "", ""))
        pt.append(dict(**d, ims_index0=j, time1=t[j], degree=len(adj[j]),
                       component_index0=component.get(j, ""), track_id=track.get(j, ""),
                       spot_id=steps.get(j, ""), x_um=x, y_um=y, z_um=z, radius_um=centres[j]["r"],
                       public_x_um=xr, public_y_um=yr, public_z_um=zr,
                       rounding_distance_um=errors.get(j, ""), next_distance_um=runner.get(j, "")))
    for a, b in sorted(set(stored) | set(chronological)):
        u, w = stored.get((a, b), ("", ""))
        links.append(dict(**d, track_id=track[a], first_index0=a, last_index0=b,
                          first_time1=t[a], last_time1=t[b], ims_a=u, ims_b=w,
                          ims_link=int((a, b) in stored), inferred_time_link=int((a, b) in chronological),
                          reversed_storage=int((u, w) == (b, a)), distance_um=dist(xyz[a], xyz[b])))
    reports.append(dict(**d, ims_file=path, public_file=fname.split("/")[-1],
                        ims_points=len(centres), public_points=len(gh), unique_xyz_time=len(obs),
                        isolated=len(centres)-len(obs), components=len(set(component.values())),
                        tracks=len(tids), full_tracks=sum(len(o) == 60 for o in tids.values()),
                        ims_edges=len(edges), inferred_edges=len(chronological),
                        common_edges=len(stored.keys() & chronological.keys()),
                        ims_only=len(stored.keys()-chronological.keys()),
                        time_only=len(chronological.keys()-stored.keys()),
                        reversed_storage=sum(pair != edge for pair, edge in stored.items()),
                        degree_gt_two=sum(len(v) > 2 for v in adj.values()),
                        max_distance_um=max(errors.values()), min_other_um=min(runner.values())))
    # Full set includes isolated points. Public set is restricted to exported rows.
    all_frames, public = defaultdict(dict), defaultdict(dict)
    for j, time in enumerate(t):
        identity = track.get(j, f"isolated_{j}")
        all_frames[time][identity] = tuple(map(float, xyz[j]))
        if j in obs:
            public[time][identity] = tuple(map(float, obs[j]))
    return all_frames, public, meta["shape"]


def neighbours(a, b, dims):
    result = {}
    for i, x in a.items():
        (d1, j), (d2, _) = sorted((dist(x[:dims], y[:dims]), j) for j, y in b.items())[:2]
        check(d1 < d2, "Exact distance tie")
        result[i] = (j, d1, d2)
    return result


def boundary(data, labels):
    rivals, selected = [], []
    for key in "ABC":
        off = data[key, "OFF"]
        on = data[key, "ON"]
        sample = [r for r in labels if r["source"] == key]
        check(sorted(int(r["candidate_label"]) for r in sample) == list(range(1, 7)), "Labels")
        tag = {r["off_id"]: r for r in sample}
        # Independent first-frame check from rounded IMS image extents.
        shape = off[2]
        limits = [(float(shape[f"ExtMin{k}"]), float(shape[f"ExtMax{k}"])) for k in (0, 1)]
        for k, dimensions in ((0, 3), (0, 2), (1, 3), (2, 3)):
            lo, hi = 60-k, 1+k
            ims_off, ims_on = off[0][lo], on[0][hi]
            gh_off, gh_on = off[1][lo], on[1][hi]
            for state, l, r, u, v in (("OFF", ims_off, ims_on, gh_off, gh_on),
                                       ("ON", ims_on, ims_off, gh_on, gh_off)):
                forward, reverse = neighbours(l, r, dimensions), neighbours(r, l, dimensions)
                rounded, back = neighbours(u, v, dimensions), neighbours(v, u, dimensions)
                for tid in sorted(rounded):
                    dest, d1, d2 = forward[tid]
                    other, nominal, _ = rounded[tid]
                    mutual = reverse[dest][0] == tid
                    m0 = back[other][0] == tid
                    rivals.append(dict(source=key, off_time1=lo, on_time1=hi, dims=dimensions,
                                       from_state=state, track_id=tid, ims_nearest=dest,
                                       public_nearest=other, same_neighbor=int(dest == other),
                                       ims_um=d1, public_um=nominal, ims_runner_um=d2,
                                       ims_mutual=int(mutual), public_mutual=int(m0)))
                    if state != "OFF" or tid not in tag:
                        continue
                    x = tag[tid]
                    cross = [a + (float(x["cross_"+axis+"_px"])+0.5)*(b-a)/int(shape[axis.upper()])
                             for (a, b), axis in zip(limits, "xy")]
                    first = neighbours({"cross": cross}, off[0][1], 2)["cross"]
                    if k == 0 and dimensions == 3:
                        check(abs(nominal-float(x["seam3_um"])) < 0.000001, "v2 boundary distance")
                    selected.append(dict(source=key, candidate_label=x["candidate_label"],
                                         off_time1=lo, on_time1=hi, dims=dimensions, off_id=tid,
                                         expected_on_id=x["on_id"], ims_nearest=dest,
                                         first_nearest=first[0], first_um=first[1], first_runner_um=first[2],
                                         ims_um=d1, public_um=nominal, ims_runner_um=d2,
                                         reverse_runner_um=reverse[dest][2],
                                         v2_reproduced=int(first[0] == tid and dest == other == x["on_id"]
                                                           and mutual and m0)))
    return rivals, sorted(selected, key=lambda r: (r["source"], r["candidate_label"],
                                                    -r["off_time1"], -r["dims"]))


def alternatives(pts):
    # Same rounding rule applied to all 36 pairings without using IDs or filenames.
    ims, public = defaultdict(Counter), defaultdict(Counter)
    for r in pts:
        i = r["index"]
        ims[i][r["time1"], tuple(six(r[a+"_um"]) for a in "xyz")] += 1
        if r["track_id"]:
            public[i][r["time1"], tuple(r["public_"+a+"_um"] for a in "xyz")] += 1
    return [dict(ims_index=i, public_index=j, ims_count=ims[i].total(),
                 public_count=public[j].total(), shared_time_xyz=(ims[i] & public[j]).total())
            for i in sorted(ims) for j in sorted(public)]


def scene8(pts, edges):
    # Second encoding of C ON in the same IMS, with explicit object identifiers.
    ms = rows("spot_Spot_3.csv")
    me = rows("spot_TrackEdge0_3.csv")
    mo = rows("spot_TrackObject0_3.csv")
    by_id = {r["spot_id"]: r for r in pts if r["index"] == 3}
    by_idx = {r["ims_index0"]: r["spot_id"] for r in by_id.values()}
    check(Counter(r["ID"] for r in ms) == Counter(by_id.keys())
          == Counter(r["ID_Object"] for r in mo), "Spot identifier mismatch")
    order = {r["ID_Object"]: i for i, r in enumerate(mo)}
    coord = {r["ID"]: r for r in ms}
    new = Counter((r["ID_ObjectA"], r["ID_ObjectB"]) for r in me)
    old = Counter((by_idx[r["ims_a"]], by_idx[r["ims_b"]]) for r in edges
                  if r["index"] == 3 and r["ims_link"])
    check(new == old, "C ON edge lists differ")
    targets = defaultdict(list)
    for a, b in new:
        targets[a].append(b)
    out = []
    for key, r in by_id.items():
        matches = sum(pack("<f", float(coord[key]["Position"+a.upper()]))
                      == pack("<f", float(r[a+"_um"])) for a in "xyz")
        check(matches == 3, "C ON coordinates")
        out.append(dict(ims_index0=r["ims_index0"], spot_id=key, track_id=r["track_id"],
                        time1=r["time1"], equal_axes_float32=matches, object_row0=order[key],
                        stored_outgoing_ids="|".join(targets[key]), outgoing_count=len(targets[key])))
    return out


def main():
    pts, edges, summary = [], [], []
    with zipfile.ZipFile(source(ARCHIVE)) as z:
        data = {pair: extract(i, z, pts, edges, summary) for i, pair in enumerate(SAMPLES)}
    labels = rows("geom_A_labels.csv") + rows("geom_labels.csv")
    rivals, selected = boundary(data, labels)
    scene = scene8(pts, edges)
    for suffix, values in (("", summary), ("_points", pts), ("_edges", edges),
                           ("_boundary", rivals), ("_labels", selected),
                           ("_scene8", scene), ("_pairings", alternatives(pts)), ("_inputs", FILES)):
        save(suffix, values)
    print("IMS centres / public positions", len(pts), sum(r["public_points"] for r in summary))
    print("Shared / stored edges", sum(r["common_edges"] for r in summary), sum(r["ims_edges"] for r in summary))
    print("Reproduced v2 checks", sum(r["v2_reproduced"] for r in selected), "/", len(selected))
    print("Changes to nearest neighbours", sum(1-r["same_neighbor"] for r in rivals), "/", len(rivals))


if __name__ == "__main__":
    main()
```
