## Supplementary Data 1 for "What do neuronal engulfment sites reveal about individual microglia in the developing brain?": crop.py

```
"""Does the cropped example in Fig 3K identify a numbered cell in 3H-I?"""
import numpy as np,csv
from pathlib import Path
from PIL import Image
from scipy.signal import fftconvolve
from scipy.ndimage import distance_transform_edt
src=Path('sources')
def locate(name):
    p=src/name
    return p if p.exists() else Path('../trazabilidad_20261213/sources')/name
def frame(f,t):
    p=locate(f+'.tif');im=Image.open(p)
    raw=np.memmap(p,offset=im.tile[0][2],dtype='>u2',mode='r',shape=(im.n_frames,1024,1024))
    return np.clip(raw[t-1].astype(float)-100,0,650)
def crop(t):
    p=src/f'Fish1_405nmEngulfingCell2_T{t}.tif'
    a=np.array(Image.open(p))
    dot=np.ptp(a,axis=2)>50
    y,x=np.unravel_index(distance_transform_edt(dot).argmax(),dot.shape)
    return a[2::4,2::4,1].astype(float),~dot[2::4,2::4],x,y
def correlate(a,b,valid):
    c=a[valid];d=b[valid]
    return np.corrcoef(c,d)[0,1]
def best(first,template,mask):
    def cc(a,b):return fftconvolve(a,b[::-1,::-1],mode='valid')
    centred=mask*(template-template[mask].mean())
    s=cc(first,mask.astype(float))
    var=cc(first**2,mask.astype(float))-s**2/mask.sum()
    m=cc(first,centred)/np.sqrt(np.maximum(var,1e-6)*np.sum(centred**2))
    i,j=np.unravel_index(m.argmax(),m.shape)
    return m[i,j],i,j
r=[]
tracks=list(csv.DictReader(open('check_tracks_points.csv')))
labels=list(csv.DictReader(open('geom_labels.csv' if Path('geom_labels.csv').exists() else '../trazabilidad_20261213/geom_labels.csv')))
for t in [1,9,14,34,42]:
    a,v,x,y=crop(t);b=frame('B',60+t)
    if t==1:
        orientations=[]
        for transpose in (0,1):
            for dx,dy in [(1,1),(-1,1),(1,-1),(-1,-1)]:
                transform=lambda k:(k.T if transpose else k)[::dy,::dx]
                peak,row,col=best(b,transform(a),transform(v))
                orientations.append((peak,transpose,dx,dy,row,col))
        assert max(orientations)[1:4]==(0,1,-1)
        with open('orientations.csv','w',newline='') as fout:
            writer=csv.writer(fout);writer.writerow(['correlation','transpose','step_x','step_y','y','x']);writer.writerows(orientations)
    a=a[::-1];v=v[::-1]
    mx,i,j=best(b,a,v)
    if t==1:y0,x0=i,j
    med=correlate(a,b[y0:y0+a.shape[0],x0:x0+a.shape[1]],v)
    xx=x0+(x-2)/4; yy=y0+a.shape[0]-1-(y-2)/4
    ids=[k for k in tracks if k['source']=='B' and k['state']=='ON' and int(k['time1'])==t]
    ds=[np.linalg.norm([float(k['x_um'])-21525.3-(xx-511.5)*.51015645,float(k['y_um'])-6100.6-(yy-511.5)*.51019549]) for k in ids]
    uid=ids[np.argmin(ds)]['track_id']
    nearest=next((k['candidate_label'] for k in labels if k['source']=='B' and k['on_id']==uid),'unlabelled')
    r.append(dict(t=t,x_origin=j,y_origin=i,peak=mx,fixed=med,x_dot=xx,y_dot=yy,closest_track=uid,candidate=nearest,nearest=min(ds),second=sorted(ds)[1]))
    print(t,j,i,round(mx,3),round(med,3),xx,yy,nearest,round(min(ds),2))
with open('crop_match.csv','w',newline='') as f:
    w=csv.DictWriter(f,list(r[0]));w.writeheader();w.writerows(r)
```
