## Supplementary Data 1 for "What do neuronal engulfment sites reveal about individual microglia in the developing brain?": links.py

```
from volumes import *
import csv,subprocess
def extract(i):
    with h5py.File(Reader(i),'r') as h:
        for key,label in [('MegaSurfaces0','surface'),('Points0','spot')]:
            g=h['Scene8/Content/'+key]
            for name in ('TrackEdge0','TrackObject0','Spot'):
                if name not in g:continue
                tb=g[name][:]
                assert len(tb)<10000
                with open(f'{label}_{name}_{i}.csv','w',newline='') as f:
                    w=csv.writer(f);w.writerow(tb.dtype.names);w.writerows(tuple(row) for row in tb)
            if label=='surface':
                x=g['CreationParameters'][0].decode(errors='replace')
                Path(f'criteria{i}.txt').write_text(x,encoding='utf8')
            print(i,label,len(g['LabelSetObjectIDs']),len(g['LabelSets']),len(g['TrackEdge0']),flush=True)
if __name__=='__main__':
    if len(sys.argv)==2:extract(int(sys.argv[1]))
    else:
        def go(i):
            with open('links'+i+'.txt','w') as f:
                r=subprocess.run([sys.executable,'-u','links.py',i],stdout=f,stderr=f)
            print(i,r.returncode,flush=True)
        with ThreadPoolExecutor(3) as p:list(p.map(go,sys.argv[1:]))
```
