## Supplementary Data 1 for "What do neuronal engulfment sites reveal about individual microglia in the developing brain?": morphology.py

```
from surface_io import *
points=load('check_tracks_points.csv')
folder=Path('sources')
wb=folder/'elife-82094-fig3-data1-v1.xlsx'
sht=list(openpyxl.load_workbook(wb,read_only=True,data_only=True).active.values)
labels=[]
for name in ('geom_labels.csv','geom_A_labels.csv'):
    lp=Path(name)
    if not lp.exists():lp=Path('../trazabilidad_20261213')/name
    labels.extend(load(lp))
results=[];surface_rows=[];matches=[];measures=[];fieldsummary=[]
names=['Area','Volume','Sphericity']
for s,order in [('A',(1,0)),('B',(4,2)),('C',(5,3))]:
    across=[]
    for on,i in enumerate(order):
        gr=components(i)
        assert all([r['t'] for r in g]==list(range(0 if on else 50,10 if on else 60)) for g in gr)
        S=np.array([[[r[u] for u in names] for r in g] for g in gr])
        A,V,P=S.transpose(2,0,1)
        diff=abs(np.cbrt(np.pi)*(6*V)**(2/3)/A-P)
        assert diff.max()<1e-6
        # Compare each vector of ten values against ALL complete rows in the corresponding column block.
        j=12*on
        rows=[k for k,row in enumerate(sht) if k>=2 and all(type(x) in (int,float) for x in row[j+2:j+12])]
        wbvec=np.array([sht[k][j+2:j+12] for k in rows])
        err=cdist(P,wbvec,metric='chebyshev')
        tstart=0 if on else 50
        qtracks=defaultdict(dict)
        for r in points:
            if int(r['index'])!=i or not r['track_id']:continue
            qtracks[r['track_id']][int(r['time1'])-1]=[float(r[f'{k}_um']) for k in 'xyz']
        track_ids=sorted(k for k,g in qtracks.items() if all(t in g for t in range(tstart,tstart+10)))
        X=np.array([[qtracks[k][t] for t in range(tstart,tstart+10)] for k in track_ids])
        Y=np.array([[[r['Position '+ax] for ax in 'XYZ'] for r in g] for g in gr])
        dist=np.linalg.norm(Y[:,None,:,:]-X[None,:,:,:],axis=-1)
        M=np.median(dist,axis=2);val=[]
        for p,g in enumerate(gr):
            q=M[p].argmin();uid=track_ids[q]
            nearest=np.argmin(dist[p],axis=0)
            flag=int(M[:,q].argmin()==p and np.all(nearest==q))
            label=next((k['candidate_label'] for k in labels if k['source']==s and k['on_id' if on else 'off_id']==uid),'')
            u=err[p].argmin()
            wbrow=rows[u]+1
            base=dict(field=s,on=on,index=i,start_object=g[0]['obj'],xlsx_row=wbrow,profile_max_error=err[p,u],next_error=np.sort(err[p])[1],spot_track=uid,label=label,nearest_distance_median=M[p,q],nearest_distance_max=dist[p,q].max(),nearest_frames=int(sum(nearest==q)),reciprocal_stable=flag)
            results.append(dict(base,**dict(zip(names,geom(S[p])))))
            for h in g:surface_rows.append(dict(field=s,on=on,start_object=g[0]['obj'],**h))
            val.append(dict(base,series=S[p],xyz=Y[p]))
        across.append(val)
        crit=ET.parse(f'criteria{i}.txt').getroot()
        reg=crit.find('.//bpRegionOfInterest')
        measures.append(dict(field=s,on=on,index=i,n=len(gr),frames=S.shape[1],threshold=crit.attrib.get('mManualThresholdValue'),grain=crit.attrib.get('mSurfaceGrainSize'),ROI_min=reg.attrib.get('mMinXYZ'),ROI_max=reg.attrib.get('mMaxXYZ'),max_abs_error=diff.max(),**dict(zip(names,geom(S.reshape(-1,3))))))
        print(i,len(gr), 'verified',sum(err.min(axis=1)<=5.1e-7),'largest',round(err.min(axis=1).max(),8),'mapped',sum(r['reciprocal_stable'] for r in val),'labels',[(r['label'],r['nearest_frames']) for r in val if r['label']])
    pre,post=across
    m=cdist([a['xyz'][-1] for a in pre],[b['xyz'][0] for b in post])
    for u,a in enumerate(pre):
        j=m[u].argmin();b=post[j]
        if m[:,j].argmin()!=u:continue
        # Independent movement centres must also be reciprocal at the seam.
        def centres(i,t):
            return {r['track_id']:[float(r[k+'_um']) for k in 'xyz'] for r in points if int(r['index'])==i and int(r['time1'])==t and r['track_id']}
        aa=centres(order[0],60);bb=centres(order[1],1)
        e=cdist(list(aa.values()),list(bb.values()))
        k=list(aa).index(a['spot_track']);l=list(bb).index(b['spot_track'])
        ok=int(a['reciprocal_stable'] and b['reciprocal_stable'] and e[k].argmin()==l and e[:,l].argmin()==k)
        x=geom(a['series']);y=geom(b['series'])
        item=dict(field=s,pre_object=a['start_object'],on_object=b['start_object'],pre_label=a['label'],on_label=b['label'],distance=m[u,j],spot_distance=e[k,l],dual_match=ok)
        for z,k in enumerate(names):
            item[k+'_pre']=x[z];item[k+'_on']=y[z];item['ratio_'+k]=y[z]/x[z]
        matches.append(item)
    for key in ['all','dual','dual_labelled']:
        if key=='all':
            x,y=[np.array([r[k] for k in names]) for r in measures[-2:]]
            n0,n1=len(pre),len(post)
        else:
            incl=[r for r in matches if r['field']==s and r['dual_match'] and (key=='dual' or (r['pre_label'] and r['pre_label']==r['on_label']))]
            if not incl:continue
            x,y=[geom([[r[k+phase] for k in names] for r in incl]) for phase in ['_pre','_on']]
            n0=n1=len(incl)
        fieldsummary.append(dict(field=s,group=key,pre=n0,on=n1,**dict(zip(names,y/x))))
        print(s,key,n0,n1,np.round(y/x,3))
save('morph_summary.csv',fieldsummary)
save('morph_segments.csv',measures)
save('morph_profiles.csv',results)
save('morph_candidates.csv',matches)
save('morph_frames.csv',surface_rows)
```
