## Supplementary Data 1 for "What do neuronal engulfment sites reveal about individual microglia in the developing brain?": origin.py

```
"""Audit a numerical convention seen in A–C against a separate profile match.
The offset is an empirical consistency check, never a cross-file cell identifier."""
from surface_io import *
import math
sheet=list(openpyxl.load_workbook('sources/elife-82094-fig3-data1-v1.xlsx',data_only=True,read_only=True).active.values)
key=lambda r:(int(r['on']),int(r['row']))
links={key(r):r for r in load('within_link.csv')}
changes={key(r):r for r in load('within_profiles.csv') if r['width']=='5'}
idx={'km188-Exp1':('A',1,0),'km190-Fish1':('B',4,2),'km190-Fish2':('C',5,3),'km191-Fish3':('D',13,12)}
graphs={i:components(i) for i in [0,1,2,3,4,5,12,13]}
rows=[]; out=[]
for on in (0,1):
    j=12*on
    for rr,cols in enumerate(sheet[2:],3):
        if cols[j]:name=cols[j]
        if not all(isinstance(x,(int,float)) for x in cols[j+2:j+12]):continue
        field,off,active=idx[name];i=(off,active)[on]
        track=int(cols[j+1])
        record=links.get((on,rr)); group=[];low=ok=''; status='no_profile'
        if record:
            assert int(record['index'])==i
            group,=[g for g in graphs[i] if int(record['object0']) in {o['obj'] for o in g}]
            low=min(o['obj'] for o in group)
            ok=int(track==10**9+low)
            status='short' if record['included']=='0' else 'profile_and_number' if ok else 'profile_only'
        p=changes.get((on,rr)); result=dict(field=field,on=on,sheet='Sheet1',row=rr,series=name,track_id=track,index=i,
            min_object=low,number_compatible=ok,frames=record['matched_frames'] if record else 0,status=status,
            area_pct='',volume_pct='',sphericity_pct='',rounder='',lower_volume='',both='')
        if p:
            # Recompute with scalar logarithms from the individual archived objects.
            block=[o for o in group if on or o['t']>=50]
            assert len(block)==10
            for var,col,logcol in [('Volume','volume_pct','vol_log'),('Area','area_pct','area_log'),('Sphericity','sphericity_pct','psi_log')]:
                d=math.fsum((1 if k>=5 else -1)*math.log(o[var]) for k,o in enumerate(block))/5
                assert abs(d-float(p[logcol]))<1e-12
                result[col]=round(100*math.expm1(d),8)
            result['rounder']=int(result['sphericity_pct']>0)
            result['lower_volume']=int(result['volume_pct']<0)
            result['both']=result['rounder']*result['lower_volume']
            assert result['both']==int(p['all_three'])
        rows.append(result)
assert len(rows)==95 and sum(r['status']=='profile_and_number' for r in rows)==89
assert all(r['status']=='profile_and_number' for r in rows if r['field']!='D')
for rule in ('complete','also_number','without_D'):
    for phase in (0,1):
        z=[r for r in rows if r['on']==phase and r['frames']=='10' and
           (rule!='also_number' or r['number_compatible']) and (rule!='without_D' or r['field']!='D')]
        out.append(dict(rule=rule,on=phase,n=len(z),rounder=sum(r['rounder'] for r in z),both=sum(r['both'] for r in z),
                        rounder_larger=sum(r['rounder'] and r['volume_pct']>0 for r in z)))
save('within_origin.csv',rows);save('within_number.csv',out)
```
