## Supplementary Data 1 for "What do neuronal engulfment sites reveal about individual microglia in the developing brain?": projection.py

```
"""Sensitivity of field-level 2D fluorescence concentration to timing, region and background."""
from surface_io import *
from PIL import Image
out=[]; rows=[]
for s,files in [('A',(1,0)),('B',(4,2)),('C',(5,3))]:
    regs=[ET.parse(f'criteria{i}.txt').find('.//bpRegionOfInterest').attrib for i in files]
    bounds=lambda k:np.array([a[k].split() for a in regs],int)
    l,t,_=bounds('mMinXYZ').max(0);r,b,_=bounds('mMaxXYZ').min(0)
    file=Path('sources',s+'.tif')
    if not file.exists():file=Path('../trazabilidad_20261213')/file
    im=Image.open(file)
    stack=np.memmap(file,dtype='>u2',offset=im.tile[0][2],mode='r',shape=(im.n_frames,1024,1024))
    for start in ([51,61,63] if s=='A' else [51,61]):
        for area,sub in [('full',np.s_[:,:]),('common',np.s_[t:b+1,l:r+1])]:
            values=stack[start-1:start+9]
            v=values[:,sub[0],sub[1]].astype(float)
            base=np.median(v,axis=(1,2),keepdims=True)
            mad=np.median(abs(v-base),axis=(1,2),keepdims=True)
            for cutoff in [0,1,2]:
                u=np.maximum(0,v-base-mad*cutoff)
                total=u.sum(axis=(1,2))
                eff=total**2/(u*u).sum(axis=(1,2))
                for j in range(10):rows.append(dict(field=s,start=start,region=area,cutoff=cutoff,frame=start+j,background=base[j,0,0],mad=mad[j,0,0],integrated=total[j],effective_px=eff[j]))
                delta=lambda a:100*(geom(a[5:])/geom(a[:5])-1)
                out.append(dict(field=s,start=start,region=area,cutoff=cutoff,integrated_percent=delta(total),effective_px_percent=delta(eff)))
                if cutoff==0:print(s,start,area,np.round([delta(total),delta(eff)],2))
save('projection_signal.csv',rows);save('projection_change.csv',out)
```
