## Supplementary Data 1 for "What do neuronal engulfment sites reveal about individual microglia in the developing brain?": README.md

# Data S5 · What can be traced within a cell?
Möller et al., [eLife 82094](https://doi.org/10.7554/eLife.82094), Figure 3, and [BioImage Archive S-BIAD564](https://www.ebi.ac.uk/biostudies/bioimages/studies/S-BIAD564). Exploratory reanalysis, 13 December 2026. Read with Figures 2, S2 and S3. The surfaces and tracks originate from the deposited image analysis. We did not independently segment the full 3D images.

## Read first
During activation, sphericity increased in 40 of 47 ten-frame profiles. Segmented volume fell in 37 of the 40 and rose in the other three. Before activation the corresponding counts were 21/46 and 15/21. Each of four fish contributes several profiles. Comparing profile counts across windows cannot identify a cell's change across the two hours. These results concern development in zebrafish. They do not measure clearance rate, energy use or control of inflammation.

**Lectura en español.** Cada fila de within_profiles.csv representa una trayectoria corta dentro de una ventana de un pez. Los 37 casos combinan mayor esfericidad con menor volumen segmentado. La superficie de contorno se deriva de esas magnitudes. Los tres casos en que también aumentó el volumen impiden equiparar redondeamiento y reducción de volumen. Falta identificar la célula de cada captación para relacionar geometría y función. Las diferencias entre filtros de segmentación limitan la comparación.

## From a result back to its source

Start with **within_origin.csv**. It lists all 95 Figure 3C records once, with the original sheet, phase, row, track ID, archive index, object number, inclusion status and changes in percent. Use columns A–L before and M–X during activation. Match field, phase and row to within_link.csv. Use width 5 in within_profiles.csv for the principal comparison. Indices refer to files.json. The label of a cell is local to a recording. The labels for KM188 differ across the morphology workbook (Exp1), the capture workbook (Exp2 F2) and the movement archive (Exp2 F1). For KM190 the capture workbook uses Exp5 and the movement archive Exp3. Use the positional checks in Data S4. Never join capture and shape on the row or numeric ID alone.

In all 82 complete records of A–C, the workbook track identifier equalled one billion plus the **smallest object number** in the corresponding archived connected component, including frames outside the analysis window. The smallest number can differ from the first in time. In D this empirical convention held in 7 of 11 complete profiles. OFF rows 48 and 49 and ON rows 49 and 50 agreed by ten-frame sphericity alone. The numerical check is exploratory, not an assumed file standard. within_number.csv reports the results after removing these four profiles and after removing D. In the three ON records with increasing sphericity and increasing volume, inspect rows 3, 17 and 41. origin.py also recomputes all geometric changes with scalar logarithms. No match here links a capture to a surface.

**Guía breve.** En within_origin.csv, on = 0 corresponde a la ventana previa y on = 1 a la de activación. La clave para volver a la planilla es ventana y fila. El código profile_only identifica las cuatro coincidencias por forma que no siguen la misma regla de numeración. Se conservan también el perfil incompleto y el ausente. La prueba en Lean comprueba identidades aritméticas y cotas condicionadas. No decide la identidad de una célula.

## Reproduce
Use a fresh extracted directory, Python 3.10.20 and the versions recorded in requirements.txt. Install with `python -m pip install -r requirements.txt`. Run `python reproduce5.py --fetch` to download the pinned 3C workbook, three annotation XMLs and the public movement archive. Omit --fetch when the exact files in inputs5.json are already in sources/. Original downloads are not redistributed. The derived input tables source_rows.csv and geom*labels.csv come from Data S4 and can be regenerated there. Available CSVs can also be inspected without downloads. Run `python robust.py` for the exact count sensitivity alone, with no third-party dependencies.

Add --films to include A–C projections and five 3K crops. Allow about 1 GB. Add --archive to actually re-extract the saved Imaris layers using HTTP byte ranges or the original cached ranges in sources/. Its network access is independent of --fetch. The range names encode index, first and inclusive last byte. files.json gives paths relative to https://ftp.ebi.ac.uk/biostudies/fire/S-BIAD/564/S-BIAD564/Files/ . Only indices 0,1,2,3,4,5,12,13 are used for the IMS analysis. The five published crops are indices 6–10. Index 11 is unused. blocks.json pins the locally read ranges, not entire IMS files. Alternative HDF5 builds may request different ranges. Inspect any digest mismatch. Do not silently change a reference hash.

expected.json records SHA-256 after CRLF normalization for the tables. The individual input audit in check_tracks_inputs.csv records exact file bytes, which can vary by platform after re-extraction. Numerical libraries can also differ in their last digit. Inspect mismatches against an unmodified extraction. Lean 4.19.0 can independently check `lean Cambio.lean`. Its output is lean_v3.txt. The proof concerns logical implications under specified premises. It cannot authenticate a biological link.

## Data map
* A, B, C and D refer to four fish. The OFF/ON file indices are 1/0, 4/2, 5/3 and 13/12 respectively. D contributes geometry only. The two phase codes 0 and 1 refer to before and during activation. Each profile uses ten frames, local indices 50–59 or 0–9. within_link.csv compares archived sphericity with workbook rows by maximum absolute deviation. Profile matching locates a published measurement in its source, without inferring an identity between columns. within_WB.csv retains the two exclusions. The incomplete D series in the first window contributes nine frames, and row 44 in the second has no corresponding complete archived series.
* within_change.csv uses width 5 for last five relative to first five, and widths 3 and 1 as checks. Each change is based on geometric means. within_timecourse.csv uses native units (µm², µm³ and unitless sphericity). Figure S3 rebases each curve to its first frame. window_sensitivity.csv compares summaries and a descriptive 5% margin. all_three and triple include area, which must fall when volume falls and sphericity rises by the geometric definition. There are only two independent geometric quantities here. criteria*.txt preserve the saved segmentation choices.
* See check_tracks.md for movement and robust_README.md for exact lower bounds. check_tracks_pairings.csv and morph_candidates.csv retain geometric candidates only. Neither proximity nor repeated identifiers establish the cell responsible for an event. The 3C, 3H–I and 3J denominators differ.
* field_*.csv describe projected distances to fixed annotations. projection_*.csv describe projected image intensity and effective area. crop_match.csv and orientations.csv check the location of five representative images. These are dependent diagnostics and do not identify a time of contact or a cell of origin. The full movies and crops are processed projections.
