## Supplementary Data 1 for "What do neuronal engulfment sites reveal about individual microglia in the developing brain?": reproduce5.py

```
"""Run from a freshly extracted Data S5 directory, with Python 3.10 and pinned dependencies."""
import sys,json,hashlib,subprocess,os,argparse
from pathlib import Path
if not __debug__:raise RuntimeError('Assertions must be enabled')
os.chdir(Path(__file__).resolve().parent)
p=argparse.ArgumentParser()
p.add_argument('--films',action='store_true')
p.add_argument('--archive',action='store_true')
p.add_argument('--fetch',action='store_true')
opt=p.parse_args()
def calc(f,lines=False):
    h=hashlib.sha256()
    with f.open('rb') as s:
        if lines:h.update(s.read().replace(b'\r\n',b'\n'))
        else:
            for buf in iter(lambda:s.read(2**20),b''):h.update(buf)
    return h.hexdigest()
def run(script,*args):
    print('Running',script,*args,flush=True)
    subprocess.run([sys.executable,'-B','-X','utf8',script+'.py',*map(str,args)],check=True,stdout=subprocess.DEVNULL)
def verify(name):
    return json.loads(Path(name+'.json').read_text(encoding='utf8'))
if opt.fetch:run('fetch_sources',*(['--films'] if opt.films else []))
for f in verify('inputs5'):
    if f['file'].endswith('.tif') and not opt.films:continue
    path=Path('sources',f['file'])
    if not path.is_file():raise SystemExit('Missing '+str(path)+'. Run with --fetch or provide the pinned source.')
    if calc(path)!=f['sha256']:raise SystemExit('Wrong source version '+str(path))
expected=verify('expected')
def check(tables):
    bad=[k for k in tables if not Path(k).exists() or calc(Path(k),True)!=tables[k]]
    if bad:raise SystemExit('Review differences in '+', '.join(bad)+' (versions, line endings, numerical precision or changed records).')
    print(len(tables),'matching files',flush=True)
check(expected['legacy'])
if opt.archive:
    # Extract all layers afresh instead of accidentally using an earlier CSV after a failed fetch.
    for i in (0,1,2,3,4,5,12,13):
        if i<6:run('tracks',i)
        run('shapes',i);run('links',i)
    blocks=verify('blocks')
    used=[f for f in Path('sources').glob('[0-9]*_*_*')]
    for f in used:
        if blocks.get(f.name)!=calc(f):raise SystemExit('Unrecorded or changed range '+f.name)
    print(len(used),'archived ranges present and verified. No whole-file IMS digest claimed.')
check(expected['archive'])
for s in ['check_tracks','robust','within','origin','sensitivity','morphology','spatial']:run(s)
check(expected['analysis'])
if opt.films:
    for s in ['projection','crop']:run(s)
    check(expected['films'])
print('PASS. Coverage: tables; archive extraction =',opt.archive,'; film controls =',opt.films)
```
