## Supplementary Data 1 for "What do neuronal engulfment sites reveal about individual microglia in the developing brain?": robust.py

```
"""Exact finite sensitivity analysis. Run with Python 3.10+ in the folder containing robust.py."""
import csv
import hashlib
import itertools as it
from pathlib import Path

if not __debug__:
    raise RuntimeError("Run without -O so all validation checks are enabled")
src = Path("source_rows.csv")
if not src.is_file():
    src = Path("../trazabilidad_20261213/source_rows.csv")
assert hashlib.sha256(src.read_bytes().replace(b"\r\n", b"\n")).hexdigest() == \
       "22d66714b81b142baeef780a4d3fc4172cbc4ea056070de4fd8c5ecdce826796"
names = {"A": "km188-Exp2-Fish2", "B": "km190-Exp5-Fish1", "C": "km190-Exp5-Fish2"}
L = tuple(range(6))
P = tuple(it.permutations(L))
assert len(P) == 720
d = {}
with src.open(newline="", encoding="utf8") as f:
    for row in csv.DictReader(f):
        key = row["animal"], int(row["phase"]), int(row["label"]) - 1
        pair = int(row["BM"]), int(row["NBM"])
        assert key not in d and min(pair) >= 0 and sum(pair) == int(row["total"])
        d[key] = pair
assert len(d) == 36 and sum(map(sum, d.values())) == 110
tables = {s: tuple(tuple(d[name, t, i] for i in L) for t in (0, 1)) for s, name in names.items()}


def save(filename, data):
    with open("robust_" + filename + ".csv", "w", newline="", encoding="utf8") as f:
        writer = csv.DictWriter(f, list(data[0]), lineterminator="\n")
        writer.writeheader()
        writer.writerows(data)


def labels(p):
    return "|".join(str(i + 1) for i in p)


def cost_matrix(z):
    """Minimum site flips to prevent each possible joint change considered on its own."""
    return [[max(0, min(b - b2, s2 - s)) for b2, s2 in z[1]] for b, s in z[0]]


def direct(z, p):
    return sum(z[0][i][0] > z[1][j][0] and z[0][i][1] < z[1][j][1] for i, j in enumerate(p))


def exact_bound(z):
    # Method 1. Count all pre/post pairings for this animal.
    minimum, p = min((direct(z, p), p) for p in P)
    # Method 2. Any rectangle of positive edges U x V forces at least |U|+|V|-6.
    # Take the largest such lower bound over all possible choices of pre labels U.
    m = cost_matrix(z)
    forced = max(len(u) + sum(all(m[i][j] > 0 for i in u) for j in L) - 6
                 for n in range(7) for u in it.combinations(L, n))
    assert minimum == forced
    return minimum, p


def contrasts(z):
    return tuple(sum(r[k] for r in z[1]) - sum(r[k] for r in z[0]) for k in (0, 1))


def edit(z, op):
    # One numbered event remains within its fish and hour. Labels are zero-based internally.
    t, i, k, j, h = op
    assert (i, k) != (j, h) and z[t][i][k] >= 1
    zz = [[list(r) for r in phase] for phase in z]
    zz[t][i][k] -= 1
    zz[t][j][h] += 1
    new = tuple(tuple(map(tuple, phase)) for phase in zz)
    if i == j:
        assert all(sum(z[t][a]) == sum(new[t][a]) for a in L)
    if k == h:
        assert contrasts(z) == contrasts(new)
    return new


def scenarios(z, mode):
    for t, i, k, j, h in it.product((0, 1), L, (0, 1), L, (0, 1)):
        if z[t][i][k] and (i != j, h != k) == modes[mode]:
            yield (t, i, k, j, h)


# Direct certificates in the recorded counts. These sets need no same-number assumption.
rectangles = {"A": ((5,), L), "B": (L, (4, 5)), "C": ((0, 1, 4, 5), (0, 1, 4, 5))}
blocks, fmin = [], {}
site_prices = {}
for s, z in tables.items():
    U, V = rectangles[s]
    pre_min_b = min(z[0][i][0] for i in U)
    pre_max_s = max(z[0][i][1] for i in U)
    on_max_b = max(z[1][j][0] for j in V)
    on_min_s = min(z[1][j][1] for j in V)
    assert pre_min_b > on_max_b and pre_max_s < on_min_s
    fmin[s], p = exact_bound(z)
    assert len(U) + len(V) - 6 == fmin[s]
    db, ds = contrasts(z)
    assert db < 0 < ds
    blocks.append(dict(field=s, animal=names[s], pre_labels=labels(U), on_labels=labels(V),
                       pre_min_BM=pre_min_b, on_max_BM=on_max_b,
                       pre_max_NBM=pre_max_s, on_min_NBM=on_min_s,
                       forced=fmin[s], attaining_permutation=labels(p),
                       change_BM=db, change_NBM=ds, flips_to_erase_one_sign=min(-db, ds)))
    m = cost_matrix(z)
    # For a fixed pairing the six pairs are disjoint. To leave at most r joint
    # changes, remove the six-r least costly edges, including the zero-cost edges.
    costs = [sorted(m[i][j] for i, j in enumerate(q)) for q in P]
    site_prices[s] = [min(sum(row[:6-r]) for row in costs) for r in range(7)]
assert fmin == {"A": 1, "B": 2, "C": 2}
assert [site_prices[s][0] for s in names] == [1, 2, 4]
base = sum(fmin.values())
save("blocks", blocks)

# All distinct one-event perturbations. No assumption about their frequency or equal likelihood.
modes = {"site": (False, True), "cell": (True, False), "both": (True, True)}
kind = ["BM", "NBM"]
variations = []
summary = []


def summary_row(mode, lo, hi, count):
    return dict(mode=mode, distinct_tables=count, worst_full_min=lo, best_full_min=hi,
                worst_min_at_14=max(0, lo - 4), worst_min_at_15=max(0, lo - 3),
                worst_min_at_16=max(0, lo - 2), first_overlap_for_one=19-lo)


summary.append(summary_row("unchanged", base, base, 1))
for mode in modes:
    candidates = []
    for s, z in tables.items():
        seen = set()
        for op in scenarios(z, mode):
            t, i, k, j, h = op
            new = edit(z, op)
            assert new not in seen
            seen.add(new)
            new_min, p = exact_bound(new)
            pooled = base - fmin[s] + new_min
            candidates.append(pooled)
            db, ds = contrasts(new)
            assert db < 0 < ds
            variations.append(dict(mode=mode, field=s, phase=t, from_label=i+1, from_site=kind[k],
                                   to_label=j+1, to_site=kind[h], change_BM=db, change_NBM=ds,
                                   fish_min=new_min, attaining_permutation=labels(p), pooled_min=pooled))
    summary.append(summary_row(mode, min(candidates), max(candidates), len(candidates)))
assert [r["distinct_tables"] for r in summary] == [1, 53, 265, 265]
assert [r["worst_full_min"] for r in summary] == [5, 4, 4, 3]
save("one_event", variations)
save("summary", summary)

# Witnesses use only events in the pre window and one-based label numbers for legibility.
# Each edit is (old label, old site, new label, new site), with 0=BM and 1=NBM.
examples = {
    "site": {"A": [(6,0,6,1)], "B": [(5,0,5,1),(6,0,6,1)],
             "C": [(1,0,1,1),(2,0,2,1),(5,0,5,1),(5,0,5,1)]},
    "cell": {"A": [(2,1,6,1)], "B": [(1,0,2,0),(1,1,3,1)],
             "C": [(1,0,4,0),(3,1,2,1),(5,0,4,0),(5,0,4,0)]},
    "both": {"A": [(2,0,6,1)], "B": [(1,0,3,1)], "C": [(1,0,2,1),(5,0,4,1)]},
}
witnesses = []
for mode, sets in examples.items():
    capacity = 2 if mode == "both" else 1
    for s, changes in sets.items():
        orig = z = tables[s]
        # Any fixed matching has initial summed margin >= min_sum. One edit
        # reduces that sum by at most capacity. The witness attains the bound.
        min_sum = site_prices[s][0]
        lower = (min_sum + capacity - 1) // capacity
        used = {}
        for i, k, j, h in changes:
            assert (i != j, h != k) == modes[mode]
            used[i,k] = used.get((i,k), 0) + 1
            assert used[i,k] <= orig[0][i-1][k]
            z = edit(z, (0, i-1, k, j-1, h))
        val, p = exact_bound(z)
        assert val == 0 and len(changes) == lower
        db, ds = contrasts(z)
        assert db < 0 < ds
        desc = "|".join(f"{i}.{kind[k]}->{j}.{kind[h]}" for i,k,j,h in changes)
        witnesses.append(dict(mode=mode, field=s, min_initial_margin_sum=min_sum,
                              max_loss_per_edit=capacity, guaranteed_min_edits=lower,
                              pre_edits=desc, final_permutation=labels(p), final_joint_count=val,
                              final_change_BM=db, final_change_NBM=ds))
assert [sum(r["guaranteed_min_edits"] for r in witnesses if r["mode"] == mode)
        for mode in modes] == [7, 7, 4]
save("witnesses", witnesses)

# Exact budget curve for site-only flips. Remaining labels are shared in all 18 records.
costs = []
for remaining in it.product(range(7), repeat=3):
    price = sum(site_prices[s][r] for s, r in zip(names, remaining))
    costs.append((price, sum(remaining)))
curve = []
for budget in range(8):
    lo = min(r for price, r in costs if price <= budget)
    curve.append(dict(site_flip_budget=budget, worst_full_min=lo,
                      first_overlap_for_one=19-lo if lo else "none"))
assert [r["worst_full_min"] for r in curve] == [5, 4, 3, 2, 1, 1, 1, 0]
save("site_budget", curve)
print("Verified 3 certificates, 583 distinct single-event alternatives, 9 zero witnesses and 8 site budgets.")
```
