## Supplementary Data 1 for "What do neuronal engulfment sites reveal about individual microglia in the developing brain?": robust_README.md

# How much of the change must occur within cells?

The published tally shows fewer branch captures (BM) and more soma captures (NBM) in the second hour in each fish. A **joint change** means that both strict inequalities hold in one pair of records from the two hours. This analysis asks how many such changes are unavoidable if the same six cells per fish were represented in both hours, allowing all possible correspondences. It then relaxes the assumption that we know the number of cells in common or that all event labels are correct.

## Reproduce

Run `python -B robust.py` with Python 3.10 or later in this directory. No packages or network access are needed. Keep assertions enabled. The only input is `source_rows.csv` in the current directory or the prior analysis directory. A SHA-256 check pins its contents after line-ending normalization. The file contains 36 cell-hour records, including zeros, derived from the [Möller et al. source workbook](https://cdn.elifesciences.org/articles/82094/elife-82094-fig3-data4-v1.xlsx), sheet Km187_DMSO_Fish1. Data S4 provides the extraction code, row numbers and original input digest.

Phase 0 is the hour before activation and phase 1 is the hour during activation. The six numbers within a phase are local labels. All comparisons stay within each fish. Changes in the output tables are second hour minus first hour. The letters A, B and C refer to workbook groups, without requiring any identification of movies or tracked centers. Each file is regenerated in the current directory.

## A proof from the counts

In each fish, find a set U of first-hour labels and a set V of second-hour labels such that **every** U-to-V pair has a joint change. In a complete matching only 6 − |V| members of U can avoid V. Thus at least max(0, |U| + |V| − 6) of the pairs have both changes. This proof makes no use of same-number matches.

| Fish | First hour U | Second hour V | Forced |
|---|---|---|---:|
| A · KM188 Exp2 F2 | Label 6 had six BM and zero NBM | All six had at most two BM and at least one NBM | 1 |
| B · KM190 Exp5 F1 | All six had at least one BM and at most two NBM | Labels 5 and 6 had zero BM and at least three NBM | 2 |
| C · KM190 Exp5 F2 | Four had at least two BM and at most one NBM | Four had at most one BM and at least two NBM | 2 |

In C, labels 1, 2, 5 and 6 satisfy the first-hour criterion and the same four numbers satisfy the second-hour criterion. Even if the numbering were arbitrary, two sets of four among six must share at least two cells. Thus the lower bound is 1 + 2 + 2 = 5. The permutations in **robust_blocks.csv** attain these three bounds. A permutation lists the second-hour partner for each first-hour label in order 1 through 6. The program checks the two independent counting methods, direct enumeration of 720 permutations and maximization of the forced count over all 64 choices of U with the largest possible V.

### How the bound changes if some cells differ

Write L for the minimum assuming all 18 cells are shared and m for the total number represented in both hours. Every partial pairing extends to a complete one within each fish. Removing 18 − m pairs can remove at most that many joint changes. Starting from a minimizing complete pairing, deleting pairs with joint changes first achieves the lower bound max(0, L + m − 18). This last step permits **any distribution of the m shared cells among the three fish**. If the three overlap counts are known individually, compute max(0, Lᵢ + mᵢ − 6) in each fish and sum them. For example, with five shared cells in every fish the minimum is 0 + 1 + 1 = 2.

## One event described differently

Each hypothetical edit involves a single completion, retaining the same fish and hour. No capture is inserted or deleted. The number of recorded cells stays six per fish and hour, including zero records. The scenarios differ in what an edit preserves.

| Scenario | Fixed by an edit | Distinct alternative tables | Worst minimum with 18 shared | First overlap that guarantees at least one |
|---|---|---:|---:|---:|
| Original counts | All measurements | 1 | 5 | 14 |
| Site only | Cell and its total | 53 | 4 | 15 |
| Cell only | Site and fish-hour counts by site | 265 | 4 | 15 |
| Cell and site together | Fish-hour total | 265 | 3 | 16 |

There are 53 occupied combinations of fish, phase, label and site. Reclassifying one event in any such combination gives one alternative. Moving an event to a different cell gives five possible destination labels, either retaining the site or changing it as well. Events within a combination are indistinguishable in the workbook. These are **583 alternative tables**, not errors detected in the data or equally probable outcomes. The scenarios are deliberately adversarial. Anatomical accessibility and the reliability of specific annotations are unknown.

The summary is in **robust_summary.csv**. Each row of **robust_one_event.csv** gives an edited animal, phase, origin, destination, animal-specific minimum, attaining permutation, and the pooled minimum with the other two animals unchanged. The minimum and maximum of these minima across edits are the worst and best guarantees under each scenario. Neither is an estimate of the true number of changes.

Both aggregate directions survive all 583 alternatives. With site changes alone, erasing either directional contrast in a fish requires at least the smaller of its BM loss and NBM gain. This gives 6, 7 and 8 events, respectively. Flipping prior BM to NBM attains each threshold. Cell reassignment alone cannot affect either fish-level count.

## How many edited events would make zero joint changes compatible with complete overlap?

For a pair of labels define the integer margin

```
D = max(0, min(BM_pre − BM_on, NBM_on − NBM_pre)).
```

D is positive exactly when both strict changes hold. Reclassifying a single event in one cell can reduce its D by at most one. Moving an event between cells while retaining its site can reduce D in at most one of the two affected pairs. For example, moving a prior BM can reduce the branch difference for its source while increasing that difference for the destination. A simultaneous change of site and cell can reduce the sum of the two margins by at most two.

For any possible final permutation, the initial sum of D is at least its minimum over all 720 permutations. These minima are 1, 2 and 4 in A, B and C. Reaching zero therefore costs at least 1 + 2 + 4 = 7 site-only or cell-only changes. When both labels can change together, the corresponding minimum costs per animal are rounded up separately, giving 1 + 1 + 2 = 4. These are sharp. **robust_witnesses.csv** gives explicit examples in the first hour and final permutations allowing zero joint changes. An entry such as `2.NBM->6.NBM` moves one soma event from label 2 to label 6. Each repeated entry moves a separate event. All examples retain the direction of both aggregate changes in every fish.

**robust_site_budget.csv** extends the site-only calculation. For a fixed pairing, exactly D flips of prior BM to NBM suffice to remove a given joint change, with enough prior BM available by definition. The pairs are disjoint. For each desired upper limit r on the remaining changes in one animal, sum the six minus r smallest D values, including zeros, and minimize over permutations. Combine the three animal-specific costs over all choices of r. The full-overlap minima for budgets of zero through seven flips are 5, 4, 3, 2, 1, 1, 1 and 0.

These conditional results concern the source counts and the explicitly defined perturbations. The archive comparison cannot supply an empirical error rate. A lost trajectory, a missing event, a shifted time boundary or a systematic coding error can alter several entries and requires its own analysis. No result here identifies an individual phagocyte, estimates the number of cells in common, tests treatment effects or establishes a biological mechanism.
