## Supplementary Data 1 for "What do neuronal engulfment sites reveal about individual microglia in the developing brain?": sensitivity.py

```
from surface_io import *
summ=[]
for s,order in [('A',(1,0)),('B',(4,2)),('C',(5,3)),('D',(13,12))]:
    for on,i in enumerate(order):
        x=np.array([[[o[k] for k in ('Area','Volume','Sphericity')] for o in g if on or o['t']>=50] for g in components(i) if len([a for a in g if on or a['t']>=50])==10])
        f=ET.parse(f'criteria{i}.txt')
        v=f.find('.//mSurfacesFilter/bpStatisticsFilter')
        th=v.attrib.get('mLowerThresholdManualValue') if v.attrib.get('mLowerThresholdEnable')=='true' else 'off'
        for rule,d in [('geometric',np.exp(np.log(x[:,5:]).mean(1)-np.log(x[:,:5]).mean(1))),('median',np.median(x[:,5:],1)/np.median(x[:,:5],1)),('sixth_over_first',x[:,5]/x[:,0])]:
            a,b,c=d.T
            summ.append(dict(field=s,on=on,n=len(a),summary=rule,minimum_voxels=th,rounder=sum(c>1),smaller_vol=sum(b<1),both=sum((c>1)&(b<1)),triple=sum((c>1)&(b<1)&(a<1)),both_5pct=sum((c>1.05)&(b<.95)),triple_5pct=sum((c>1.05)&(b<.95)&(a<.95))))
save('window_sensitivity.csv',summ)
for rule in ('geometric','median','sixth_over_first'):
    for phase in (0,1):
        g=[k for k in summ if k['summary']==rule and k['on']==phase]
        print(rule,phase,*(sum(a[z] for a in g) for z in ('n','rounder','both','triple','both_5pct','triple_5pct')))
```
