## Supplementary Data 1 for "What do neuronal engulfment sites reveal about individual microglia in the developing brain?": shapes.py

```
from volumes import *
import csv,subprocess
def extract(i):
    inp=Reader(i)
    with h5py.File(inp,'r') as h:
        for key in ('MegaSurfaces0','Points0'):
            s=h['Scene8/Content/'+key]
            print(i,key,[(k,s[k].shape) for k in ['LabelSets','LabelValues','LabelGroupNames','LabelSetObjectIDs'] if k in s],flush=True)
            if key=='Points0':continue
            a=s['StatisticsType'][:]
            t={r['ID']:r['Name'].decode() for r in a}
            vals=s['StatisticsValue'][:]
            print(i,[(k,t[k]) for k in sorted(set(vals['ID_StatisticsType'])) if t[k] in ('Position X','Position Y','Position Z','Sphericity','Volume','Area')],len(vals),flush=True)
            with open(f'morph{i}.csv','w',newline='') as f:
                w=csv.writer(f);w.writerow(['time_id','object_id','stat_id','name','value'])
                for r in vals:
                    k=r['ID_StatisticsType']
                    if t[k] in ('Position X','Position Y','Position Z','Sphericity','Volume','Area'):w.writerow([r['ID_Time'],r['ID_Object'],k,t[k],r['Value']])
if __name__=='__main__':
    if len(sys.argv)==2:extract(int(sys.argv[1]))
    else:
        def go(i):
            with open('shapes'+i+'.txt','w') as f:
                r=subprocess.run([sys.executable,'-u','shapes.py',i],stdout=f,stderr=f)
            print(i,r.returncode,flush=True)
        with ThreadPoolExecutor(3) as p:list(p.map(go,sys.argv[1:]))
```
