## Supplementary Data 1 for "What do neuronal engulfment sites reveal about individual microglia in the developing brain?": spatial.py

```
"""Event-centred geometry of complete tracks, using projected XY only."""
from pathlib import Path
import csv,json,xml.etree.ElementTree as ET
import numpy as np
def load(p):return list(csv.DictReader(open(p,encoding='utf8')))
def save(n,r):
    with open(n,'w',newline='',encoding='utf8') as f:
        w=csv.DictWriter(f,list(r[0]));w.writeheader();w.writerows(r)
def tracks(i):
    xyz=np.loadtxt(f'spots{i}.csv',delimiter=',',skiprows=1)
    edges=np.loadtxt(f'edges{i}.csv',delimiter=',',skiprows=1,dtype=int)
    # Stored edges need not follow time. Only membership of a component
    # with one coordinate per minute is used, never a single-cell velocity.
    from scipy.sparse import coo_matrix
    from scipy.sparse.csgraph import connected_components
    g=coo_matrix((np.ones(len(edges)),edges.T),shape=(len(xyz),len(xyz)))
    n,ids=connected_components(g,directed=False)
    paths=[]
    for k in range(n):
        nodes=sorted(np.where(ids==k)[0],key=lambda j:xyz[j,0])
        if list(xyz[nodes,0])==list(range(60)):paths.append(nodes)
    assert len(paths)==[16,16,15,12,15,13][i]
    assert len(set(np.array(paths).ravel()))==len(paths)*60
    return xyz[np.array(paths),1:3]
def md(x):return round(float(np.median(x)),6)
raw=[];summ=[];profile=[]
for s,files,center in [('A',(1,0),(21279,-2979.2)),('B',(4,2),(21525.3,6100.6)),('C',(5,3),(21841.8,-3332.2))]:
    xml=Path('sources',s+'.xml')
    if not xml.exists():xml=Path('../trazabilidad_20261213')/xml
    doc=ET.parse(xml)
    cal=np.array([float(doc.findtext('.//'+x+'_Calibration')) for x in 'XY'])
    markers=[(np.array([int(m.findtext('Marker'+v)) for v in 'XY']),int(m.findtext('MarkerZ')),t.findtext('Type')) for t in doc.iter('Marker_Type') for m in t.findall('Marker')]
    for on,i in enumerate(files):
        xy=tracks(i)
        for start in ([1] if not on else ([61,63] if s=='A' else [61])):
            for gap in [5,2,10]:
                subset=[]
                for ix,(p,z,category) in enumerate(markers,1):
                    k=z-start
                    if not gap<=k<60-gap:continue
                    loc=(p-511.5)*cal+center
                    d=np.linalg.norm(xy-loc,axis=2)
                    closest=d.argmin(axis=0)
                    v=d.min(axis=0)
                    prior=v[k-gap]-v[k];after=v[k+gap]-v[k]
                    row=dict(source=s,on=on,start=start,lag=gap,marker=ix,kind=category,z=z,ntracks=len(xy),before=v[k-gap],at=v[k],later=v[k+gap],before_minus_at=prior,later_minus_at=after,prior_minus_later=prior-after,other_minus_at=np.delete(v,k).mean()-v[k],same_nearest=int(closest[k-gap]==closest[k]==closest[k+gap]),same_pre=int(closest[k-gap]==closest[k]),same_post=int(closest[k]==closest[k+gap]),time_rank=(np.sum(v<v[k])+.5*np.sum(v==v[k]))/len(v))
                    raw.append(row);subset.append(row)
                    if gap==5:
                        for u in range(-gap,gap+1):profile.append(dict(source=s,on=on,start=start,marker=ix,minute=u,d_min=v[k+u]))
                for filt in ('all','1','2','same'):
                    g=[a for a in subset if filt=='all' or (filt=='same' and a['same_nearest']) or filt==a['kind']]
                    if not g:continue
                    r=dict(source=s,on=on,start=start,lag=gap,group=filt,n=len(g),positive_before=sum(a['before_minus_at']>0 for a in g),positive_later=sum(a['later_minus_at']>0 for a in g))
                    for key in ('before','at','later','before_minus_at','later_minus_at','prior_minus_later','other_minus_at','time_rank'):
                        r[key]=md([a[key] for a in g])
                    summ.append(r)
                    if filt=='all' and gap==5:print(s,on,start,len(g),[round(r[k],2) for k in ['before','at','later','before_minus_at','later_minus_at','prior_minus_later','other_minus_at','time_rank']],r['positive_before'],r['positive_later'])
save('field_marks.csv',raw);save('field_summary.csv',summ);save('field_profiles.csv',profile)
```
