## Supplementary Data 1 for "What do neuronal engulfment sites reveal about individual microglia in the developing brain?": surface_io.py

```
"""Cross-check 3C sphericity time series against archived segmented surfaces.
Never use a cell's shape, site, or motion response to choose a pairing."""
import csv, json,hashlib,openpyxl
import numpy as np
from scipy.spatial.distance import cdist
from pathlib import Path
from collections import defaultdict
from xml.etree import ElementTree as ET
def load(p):
    return list(csv.DictReader(open(p,encoding='utf8')))
def save(file,rows):
    with open(file,'w',newline='',encoding='utf8') as f:
        w=csv.DictWriter(f,fieldnames=list(rows[0]));w.writeheader();w.writerows(rows)
def geom(x):return np.exp(np.mean(np.log(x),axis=0))
def components(i):
    paths={}
    for r in load(f'morph{i}.csv'):
        idx=int(r['object_id']);d=paths.setdefault(idx,dict(t=int(r['time_id'])))
        assert r['name'] not in d and d['t']==int(r['time_id'])
        d[r['name']]=float(r['value'])
    groups={k:{k} for k in paths}
    for r in load(f'surface_TrackEdge0_{i}.csv'):
        a,b=[int(r[k]) for k in ('ID_ObjectA','ID_ObjectB')]
        allids=groups[a]|groups[b]
        for k in allids:groups[k]=allids
    out=[]
    for g in sorted(set(tuple(sorted(x)) for x in groups.values())):
        ids=sorted(g,key=lambda k:paths[k]['t'])
        out.append([dict(obj=k,**paths[k]) for k in ids])
    return out
```
