## Supplementary Data 1 for "What do neuronal engulfment sites reveal about individual microglia in the developing brain?": tracks.py

```
from volumes import *
import subprocess
def one(i):
    inp=Reader(i)
    with h5py.File(inp,'r') as h:
        def attrs(p):return {k:v.tobytes().decode('ascii') for k,v in p.attrs.items() if k in ['X','Y','Z','ExtMin0','ExtMin1','ExtMax0','ExtMax1','ExtMin2','ExtMax2']}
        a=h['Scene/Content/Points0']
        b=h['Scene8/Content/MegaSurfaces0']
        p=h['Scene8/Content/Points0']
        ds=h['DataSet/ResolutionLevel 0']
        def name(obj):return obj.attrs['Name'][0].decode()
        print(i,name(b),name(p),list(b.keys()),list(p.keys()),flush=True)
        arrays={}
        for k in ('CoordsXYZR','Time','Edges'):
            assert a[k].size<200000
            arrays[k]=a[k][:]
            print(k,a[k].shape,a[k].dtype.str,arrays[k][:1],flush=True)
        print('extent',attrs(h['DataSetInfo/Image']),flush=True)
        record=dict(index=i,ims=files[i]['path'],shape=attrs(h['DataSetInfo/Image']),surface=name(b),spots=name(p),frames=len(ds),n_channels=len(ds['TimePoint 0']),objects=list(h['Scene8/Content']),n_centres=len(arrays['Time']),n_edges=len(arrays['Edges']))
        with open(f'ims{i}.json','w') as f:json.dump(record,f,indent=2)
        data=np.column_stack([arrays['Time'].ravel(),arrays['CoordsXYZR']])
        np.savetxt(f'spots{i}.csv',data,delimiter=',',fmt=['%d','%.9f','%.9f','%.9f','%.9f'],header='time0,x,y,z,r',comments='')
        np.savetxt(f'edges{i}.csv',arrays['Edges'],delimiter=',',fmt='%d',header='a,b',comments='')
        for key in ['Surface','SurfaceTime','TimeIndex','StatisticsType','StatisticsValue','Track','Vertex','Statistics','Spot','StatisticsID']:
            if key in b:
                t=b[key];print(key,t.shape,str(t.dtype)[:170],flush=True)
if __name__=='__main__':
    if len(sys.argv)==2:one(int(sys.argv[1]))
    else:
        def go(i):
            with open('tracks'+i+'.txt','w') as f:
                r=subprocess.run([sys.executable,'-u','tracks.py',i],stdout=f,stderr=f)
            print(i,r.returncode,flush=True)
        with ThreadPoolExecutor(3) as p:list(p.map(go,sys.argv[1:]))
```
