## Supplementary Data 1 for "What do neuronal engulfment sites reveal about individual microglia in the developing brain?": volumes.py

```
"""Fetch only the cited V3 files or verified byte ranges. Read-only HDF5."""
from pathlib import Path
import io,requests,h5py,sys,json,time,hashlib
import numpy as np
from concurrent.futures import ThreadPoolExecutor
root=Path('sources')
root.mkdir(exist_ok=True)
files=json.loads(Path('files.json').read_text(encoding='utf-8-sig'))
def download(i,a,b):
    obj=files[i];n=int(obj['bytes'])
    assert 0<=a<=b<n and obj['path'].startswith('PST-1_experiments/')
    url='https://ftp.ebi.ac.uk/biostudies/fire/S-BIAD/564/S-BIAD564/Files/'+obj['path']
    p=root/(f'{i}_{a}_{b}' if a>0 or b<n-1 else obj['path'].split('/')[-1])
    if p.exists() and p.stat().st_size==b-a+1:return p
    for j in range(4):
        try:
            with requests.get(url,headers={'Range':f'bytes={a}-{b}'},timeout=55,stream=True) as r:
                assert r.status_code==206 and r.headers['Content-Range']==f'bytes {a}-{b}/{n}',r.status_code
                body=r.content
                assert len(body)==b-a+1
                p.write_bytes(body)
                return p
        except Exception as e:
            if j==3:raise
            time.sleep(2**j)
class Reader(io.RawIOBase):
    def __init__(self,i,block=65536):
        self.pos=0;self.i=i;self.n=int(files[i]['bytes']);self.block=block;self.cache={}
    def tell(self):return self.pos
    def readable(self):return True
    def seekable(self):return True
    def seek(self,n,whence=0):
        self.pos=(0,self.pos,self.n)[whence]+n;return self.pos
    def readinto(self,b):
        s=self.pos;end=min(s+len(b),self.n)
        if s>=end:return 0
        for k in range((s//self.block)*self.block,end,self.block):
            if k not in self.cache:self.cache[k]=download(self.i,k,min(k+self.block,self.n)-1).read_bytes()
            l=max(k,s);r=min(k+self.block,end)
            b[l-s:r-s]=self.cache[k][l-k:r-k]
        self.pos=end;return end-s
def probe(i):
    inp=Reader(i)
    with h5py.File(inp,'r') as h:
        ds=h['DataSet'];z=ds['ResolutionLevel 0'];t=z['TimePoint 0'];d=t['Channel 0']['Data']
        print(i,list(h.keys()),len(ds),len(z),len(t),d.shape,d.chunks,d.compression,d.dtype,flush=True)
        image=h['DataSetInfo/Image']
        print(i,{k:v.tobytes().decode() for k,v in image.attrs.items() if k in ['X','Y','Z','ExtMin0','ExtMin1','ExtMax0','ExtMax1']},len(inp.cache),flush=True)
        if 'Scene8' in h:print(i,list(h['Scene8']),flush=True)
if __name__=='__main__':
    if sys.argv[1]=='fig':
        with ThreadPoolExecutor(4) as pool:print([p.name for p in pool.map(lambda i:download(i,0,int(files[i]['bytes'])-1),range(6,11))])
    else:probe(int(sys.argv[1]))
```
