## Supplementary Data 1 for "What do neuronal engulfment sites reveal about individual microglia in the developing brain?": within.py

```
"""Individual changes only within continuous 10-frame segments of 3C."""
from surface_io import *
from scipy.spatial.distance import cdist
from collections import Counter
import math
w=Path('sources/elife-82094-fig3-data1-v1.xlsx')
sheet=list(openpyxl.load_workbook(w,read_only=True,data_only=True).active.values)
rows=[];out=[];ledger=[];timecourse=[];individual=[]
used=set();allrows=set();raw={}
for s,order in [('A',(1,0)),('B',(4,2)),('C',(5,3)),('D',(13,12))]:
    for on,i in enumerate(order):
        paths=components(i); j=12*on
        starts=0 if on else 50
        # Do not pad a trajectory that lacks a measurement.
        cols=[k for k,r in enumerate(sheet) if k>=2 and all(type(x) in (int,float) for x in r[j+2:j+12])]
        allrows.update((on,k+1) for k in cols)
        wb=np.array([sheet[k][j+2:j+12] for k in cols])
        prof=[];rowids=[]
        for g in paths:
            p=[o for o in g if starts<=o['t']<starts+10]
            assert [a['t'] for a in p]==list(range(starts,starts+len(p)))
            values=np.array([[a[name] for name in ('Area','Volume','Sphericity')] for a in p])
            a,v,phi=values.T
            assert np.max(abs(np.cbrt(np.pi)*(6*v)**(2/3)/a-phi))<1e-6
            err=abs(wb[:,:len(p)]-phi).max(1)
            assert np.sum(err<=5.1e-7)==1
            u=cols[err.argmin()]+1
            assert (on,u) not in used
            used.add((on,u))
            ledger.append(dict(field=s,on=on,index=i,object0=p[0]['obj'],row=u,matched_frames=len(p),max_error=err.min(),next_closest=np.sort(err)[1],included=int(len(p)==10)))
            if len(p)!=10:continue
            rowids.append(u);prof.append(values)
        x=np.log(prof)
        raw[s,on]=x
        for t in range(10):
            ag=np.exp(np.mean(x[:,t,:],axis=0))
            timecourse.append(dict(field=s,on=on,frame=t+1,n=len(x),area=ag[0],volume=ag[1],psi=ag[2]))
        for h in [5,3,1]:
            change=x[:,-h:,:].mean(1)-x[:,:h,:].mean(1)
            assert np.max(abs(change[:,2]-(2*change[:,1]/3-change[:,0])))<1e-6
            joint=(change*[-1,-1,1]>0).all(axis=1)
            triples=100*np.expm1(change.mean(0))
            omit=np.array([100*np.expm1(np.delete(change,k,axis=0).mean(0)) for k in range(len(change))])
            r=dict(field=s,on=on,n=len(x),width=h,area_fell=sum(change[:,0]<0),vol_fell=sum(change[:,1]<0),psi_rose=sum(change[:,2]>0),all_three=sum(joint))
            for k,key in enumerate(('area','vol','psi')):
                r[key]=triples[k]
                r[key+'_omit_lo']=omit[:,k].min()
                r[key+'_omit_hi']=omit[:,k].max()
                r[key+'_median']=100*np.expm1(np.median(change[:,k]))
            out.append(r)
            for u,e,q in zip(rowids,change,joint):
                individual.append(dict(field=s,on=on,row=u,width=h,area_log=e[0],vol_log=e[1],psi_log=e[2],all_three=int(q)))
            if h==5:print(s,on,len(x),np.round(triples,2),sum(joint))
        # Sensitivity using all ten-value workbook trajectories, including the unmatched ON row in D.
        nms={'A':'km188-Exp1','B':'km190-Fish1','C':'km190-Fish2','D':'km191-Fish3'}
        ids=[]
        for k in cols:
            if sheet[k][j]: label=sheet[k][j]
            if label==nms[s]:ids.append(k+1)
        assert set(rowids)<=set(ids)
        psi=np.log([sheet[t-1][j+2:j+12] for t in ids])
        rows.append(dict(field=s,on=on,n=len(ids),figure_3c_all_percent=100*np.expm1(psi[:,5:].mean()-psi[:,:5].mean()),excluded_rows='|'.join(map(str,sorted(set(ids)-set(rowids))))))
assert allrows-used=={(1,44)} and sum(k['included'] for k in ledger)==93 and len(allrows)==95
save('within_change.csv',out);save('within_link.csv',ledger);save('within_timecourse.csv',timecourse);save('within_WB.csv',rows);save('within_profiles.csv',individual)
print('unrepresented',allrows-used)
```
