## Supplementary Data 1 for "What do neuronal engulfment sites reveal about individual microglia in the developing brain?": README.md

# Supplementary Data 1 | Reading guide

This archive supports checks on count records and image assignments. Plotting instructions below describe earlier displays. Use Supplementary Data 4 for the two current figures. Imaging fields and count series have different identifiers.

# 20 December 2026 · Field codes and reproduction

This release changes the display labels of imaging fields in figures 1b and 2. The historical field column A, B, C, D in imaging tables maps to M1, M2, M3, M4 respectively. Field C mark 14 is M3.14. These codes carry no link to count fish A, B, C. The provisional comparison of annotations with counts tests a candidate mapping only. The revision does not change the original numerical inputs, masks or intensity values. Use Supplementary Data 4 to reproduce the article figures. In this archive, python -B rebuild.py --figures produces historical plots. The older code embedded in provenance archives is preserved for traceability.

# Supplementary Data 1 · Which cell completed engulfment?

Exploratory secondary analysis, 13 December 2026. The accompanying study concerns developmental zebrafish microglia. K. Möller and colleagues published the underlying experiment and observed changes in microglial shape, motility and site of engulfment. The reanalysis asks which statements require knowing the identity of a cell.

## Reproduction
Use a fresh extraction, Python 3.10.20 without -O. Tested on Windows with numpy 2.2.6, scipy 1.15.3, Pillow 12.0.0, h5py 3.15.1, requests 2.31.0, matplotlib 3.10.8, openpyxl 3.1.5. The first command needs only NumPy, SciPy and Pillow beyond the standard library.

* Run `python rebuild.py` to regenerate the attribution, sign bounds, 3D connectivity and assignment summaries from distributed extracts. This mode consumes the two projected-field tables after checking their hashes. Add --figures to produce English and Spanish figures with Arial installed. The figures are plotted from numerical measurements, with no generative imagery.
* For --movies, first place the three exact published projection files A.tif, B.tif and C.tif in sources/ according to inputs5.json. This regenerates the projected-field tables and verifies that the three 96 × 96 cutouts agree with the movies. This needs about 1 GB of additional storage. The optional downloader in provenance/Data_S5.zip uses --films. It verifies pinned hashes, including those of the three projections.
* Add --archive to read selective HTTPS ranges from the eight IMS files in files.json, via archive4.py and voxel.py. The archive may respond slowly. Cached ranges are reused under sources/ and have filenames index_firstbyte_lastbyte (inclusive). digests.json pins the ranges read in the test environment, not the entire IMS files. Different HDF5 versions may request other blocks. Inspect any mismatch against the original. Do not automatically replace reference hashes. The test of this version used pinned local copies and the cached ranges. Line endings in text and tables are normalized to LF for checks.
* Run `lean Limits.lean` with Lean 4.19.0. The proof uses binary tables. The calculation concerns logically possible intersections after retaining only two sign counts within a given field and window. It imposes no physical model on hypothetical joint configurations. The proof cannot certify a segmentation, a cell label or a causal link.

## Where to find each number

1. The starting Figure 3C [workbook](https://cdn.elifesciences.org/articles/82094/elife-82094-fig3-data1-v1.xlsx) contains two blocks of trajectories, columns A–L and M–X, on Sheet1. In within_origin.csv, field and phase plus row identify an observation, on = 0 before and 1 during activation. Read actual_track_ids.csv for direct archived Track0 numbers. Labels are local to a dataset. Ninety-four trajectories have some matching values and 93 have ten. Row 44 in the second block in D lacks a corresponding archive trajectory. Row 45 in D in the first block has nine matching images. The other four discrepancies concern numbers only.
2. profile_tests.csv and bounds_field.csv are the per-track and per-fish sources for the geometric contrast. bounds_total.csv adds the four separate bounds. In the five_percent analysis larger means volume gain over 5%. This margin is illustrative. In the other analyses any strict gain counts. The 93 profiles are clustered in four fish. Repeated windows do not establish that the same cells were sampled.
3. The [capture workbook](https://cdn.elifesciences.org/articles/82094/elife-82094-fig3-data4-v1.xlsx) gives 36 records on Km187_DMSO_Fish1. por_pez.csv and source_rows.csv retain the counts including zeros. A–C denote KM188 Exp2 F2, KM190 Exp5 F1 and KM190 Exp5 F2 in that source. Field associations with the positional data are provisional. The morphology label for A reads KM188 Exp1. Movement records for A use fish 1, and B and C use Exp3. Files are related by spatial checks, not by renaming source data.
4. marks_time.csv gives field and one-based XML file index, counting all types in file order. MarkerZ is provisionally the one-based frame. For A use activation_start 61 for the nominal analysis or 63 for the sensitivity check. extent_check.csv records the XY extents of the saved models, not occupied pixels. centre_comparison.csv and candidates.csv compare position references in calibrated micrometers. grid.csv checks lateral shifts. See xml_order.md for the annotation-order sensitivity. Neither the file ordering nor a proximity rule has an authenticated cell key.
5. optical_sources.csv identifies the cuts used in Fig 2. The archive index is 3, channel 0, Imaris time indices 3, 4, 5. Arrays are unsigned 16-bit in ZYX order. Use optical planes 0–35, Y 610–705, X 504–599. The reference point is (x,y) = (552,658) at movie frame 65, zero-based XY. The adjacent frame comparisons fix XY and update the centers. They do not track the target. optical_paths.csv gives the maximum connected raw level, the ±1 pixel and plane checks and a crop-boundary diagnostic. outside_possible indicates that both components touch a lateral crop edge immediately above their connection threshold. This could allow a better route outside the crop. The full registered depth is present. Shifts are deterministic checks of one case.
6. image_winners.csv and image_summary.csv record the full-image calculation. The nearest_among_tracked reference uses all complete movement tracks. Question marks denote tracks without a numbered cross. Ties stay explicit. A win is a ranking on the fluorescence image, not an observed uptake. tally_choices.csv enumerates all combinations of tied assignments in the original file order. In tally_summary.csv neighbors = 0 selects the nearest center, 4 or 8 selects pixel connectivity. Each of the 36 comparisons is an exact match on both event counts for one label and hour. Both_hours also requires matching both hours for a label. Branch code 1 is an assumption tested in reverse. Observed counts played no role in choosing the spatial candidates.

## Provenance
[Möller et al., eLife 2022](https://doi.org/10.7554/eLife.82094), [S-BIAD564, Möller & Villani](https://www.ebi.ac.uk/biostudies/bioimages/studies/S-BIAD564), [Brambach, original analysis](https://github.com/max-brambach/microglia_centrosome/tree/b588b46398af76b96a3a69bb59b8e64852adda6c). Archive cutouts, annotations and derived measurements are attributed to these sources. No manuscript or full movie is included. provenance/ retains two earlier analytical packages with their historical filenames and numbering. Use Data_S4 for the capture worksheet, numbered maps and geometry, then Data_S5 for surfaces, trajectory matching and the single-event stress test. Their extra analyses are not additional replications. Only the current paper and the outputs at the root of Supplementary Data 1 define the present claims.


## Reproducing the conditional statement in the abstract

Create a sources directory if needed. Download the capture workbook linked in item 3 as sources/elife-82094-fig3-data4-v1.xlsx and run python verify_abstract.py. The script checks the original workbook hash, then solves separate minimum and maximum cost assignments for each possible number of cell identities shared by the two hours. It compares all 19 pairs of bounds to the enumerated results in provenance/Data_S4.zip (retention.csv). The conditional minima of 5, 1 and 0 correspond to 18, 14 and 13 identities shared, respectively. They cannot determine the number actually shared. The comparison file is assignment_check.json.


## 15 December 2026, reading Figure 1
For the previous plots, run python -B rebuild.py --figures. In panel b the totals for each period sum the bounds calculated within each fish. The lines are arithmetic limits, not sampling intervals. The correspondence of fields between panels is provisional. The published files do not link each engulfment to a specific morphological track.
