## Supplementary Data 1 for "What do neuronal engulfment sites reveal about individual microglia in the developing brain?": rebuild.py

```
"""Reproduce the paper using the distributed analysis inputs. Run in a fresh extraction."""
from pathlib import Path
import sys,subprocess,hashlib,os,json,zipfile
if not __debug__:raise RuntimeError('Enable assertions')
os.chdir(Path(__file__).resolve().parent)
def sha(p):
    b=p.read_bytes()
    if p.suffix in ('.csv','.txt','.json','.xml'):b=b.replace(b'\r\n',b'\n')
    return hashlib.sha256(b).hexdigest()
def run(n):
    print('Run',n,flush=True);subprocess.run([sys.executable,'-B','-X','utf8',n+'.py'],check=True)
def verify(d):
    bad=[p for p,x in d.items() if not Path(p).is_file() or sha(Path(p))!=x]
    if bad:raise SystemExit('Inspect changes in '+str(bad))
    print('Matched',len(d),'files',flush=True)
manifest=json.loads(Path('digests.json').read_text())
if '--archive' in sys.argv:
    run('archive4');run('voxel')
    for p in Path('sources').glob('[0-9]*_*_*'):
        assert sha(p)==manifest['blocks'][p.name],p
verify(manifest['inputs'])
for step in ['identity','xml_order','centres']:run(step)
if '--movies' in sys.argv:
    for s in 'ABC':
        f=Path('sources')/(s+'.tif')
        a,=[j for j in json.loads(Path('inputs5.json').read_text('utf8')) if j['file']==f.name]
        h=hashlib.sha256()
        with f.open('rb') as t:
            for b in iter(lambda:t.read(1024*1024),b''):h.update(b)
        assert h.hexdigest()==a['sha256']
    run('projected')
else:verify({'image_winners.csv':manifest['results']['image_winners.csv'],'image_summary.csv':manifest['results']['image_summary.csv']})
run('light');run('tallies')
verify(manifest['results'])
if '--figures' in sys.argv:run('graphics')
print('PASS. Recovered IMS layers =', '--archive' in sys.argv,'; re-read movies =','--movies' in sys.argv)
```
