## Supplementary Data 1 for "What do neuronal engulfment sites reveal about individual microglia in the developing brain?": tallies.py

```
"""Tally after assigning all candidates. No reference counts in projected.py."""
from identity import *
from collections import Counter
def main():
    data=read('image_winners.csv')
    names={'km188-Exp2-Fish2':'A','km190-Exp5-Fish1':'B','km190-Exp5-Fish2':'C'}
    ref={(names[r['animal']],['OFF','ON'][int(r['phase'])],r['label']):(int(r['BM']),int(r['NBM'])) for r in read('source_rows.csv')}
    assert len(ref)==36
    results=[];rows=[]
    for start,conn,code in itertools.product([61,63],[0,4,8],[1,2]):
        use=[x for x in data if int(x['start'])==(start if x['field']=='A' else 61) and int(x['neighbours'])==(conn or 4)]
        marks=[(x['field'],x['phase'],int(x['code'])!=code) for x in use]
        options=[(x['winners'] if conn else x['nearest']).split('|') for x in use]
        assert len(use)==111
        ways=list(itertools.product(*options));assert len(ways)<4096
        for i,assignment in enumerate(ways):
            freq=Counter((*k,lab) for k,lab in zip(marks,assignment))
            exact={};delta=0
            for (s,on,l),target in ref.items():
                pred=tuple(freq[s,on,j,l] for j in [False,True])
                exact[s,on,l]=int(pred==target)
                delta+=sum(abs(a-b) for a,b in zip(pred,target))
            rows.append(dict(start=start,neighbors=conn,branch_code=code,solution=i,assignments=''.join(assignment),matches=sum(exact.values()),both_hours=sum(exact[s,'ON',k]*exact[s,'OFF',k] for s,on,k in ref if on=='ON'),absolute_error=delta))
        part=rows[-len(ways):]
        a=dict(start=start,neighbors=conn,branch_code=code,n_ways=len(ways))
        for k in ['matches','both_hours','absolute_error']:
            v=[x[k] for x in part];a[k+'_min']=min(v);a[k+'_max']=max(v)
        results.append(a)
    save('tally_choices.csv',rows);save('tally_summary.csv',results)
if __name__=='__main__':main()
```
