## Supplementary Data 1 for "What do neuronal engulfment sites reveal about individual microglia in the developing brain?": verify_abstract.py

```
"""Check conditional bounds with a minimum cost matching, independent of permutation code."""
from pathlib import Path
import os,json,zipfile,hashlib,csv,io
from collections import defaultdict
from itertools import product
import openpyxl
import numpy as np
from scipy.optimize import linear_sum_assignment
os.chdir(Path(__file__).resolve().parent)
with zipfile.ZipFile('provenance/Data_S4.zip') as support:
    src=json.loads(support.read('sources.json'))[1]
    expected={int(t['retained']):(int(t['joint_min']),int(t['joint_max'])) for t in csv.DictReader(io.StringIO(support.read('retention.csv').decode())) if t['animal']=='pooled'}
book=Path('sources')/src['file']
assert hashlib.sha256(book.read_bytes()).hexdigest()==src['sha256']
sh=openpyxl.load_workbook(book,read_only=True,data_only=True)['Km187_DMSO_Fish1']
records=defaultdict(lambda:[[],[]])
for r in sh.values:
    if r[0]:who=r[0]
    if r[1] in ('Pre-PST-1','PST-1-ON'):
        assert r[3]+r[4]==r[5]
        records[who][int(r[1]=='PST-1-ON')].append((r[4],r[3]))
assert len(records)==3
bounds=[];totals=[]
for key,(pre,on) in records.items():
    assert len(pre)==len(on)==6
    totals.append([np.array(t).sum(axis=0).tolist() for t in (pre,on)])
    cost=np.array([[int(a>c and b<d) for c,d in on] for a,b in pre])
    limits=[]
    for shared in range(7):
        # Add six minus shared dummy rows and columns. Forbid dummy-to-dummy matching.
        m=np.zeros((12-shared,12-shared),dtype=int)
        m[:6,:6]=cost
        m[6:,6:]=100
        u,v=linear_sum_assignment(m)
        assert sum((u<6)&(v<6))==shared
        lo=int(m[u,v].sum())
        m[:6,:6]=-cost
        u,v=linear_sum_assignment(m)
        assert sum((u<6)&(v<6))==shared
        limits.append((lo,int(-m[u,v].sum())))
    bounds.append(limits)
assert sorted(totals)==sorted([[[12,3],[6,10]],[[14,7],[1,14]],[[16,5],[8,14]]])
out={}
for n in range(19):
    combinations=[np.sum([b[i] for b,i in zip(bounds,alloc)],axis=0) for alloc in product(range(7),repeat=3) if sum(alloc)==n]
    out[n]=(int(min(k[0] for k in combinations)),int(max(k[1] for k in combinations)))
assert expected==out
assert [out[k][0] for k in [13,14,18]]==[0,1,5]
Path('assignment_check.json').write_text(json.dumps(dict(source=src['url'],sha256=src['sha256'],branch_and_soma=totals,shared_cell_bounds=out),indent=2),'utf8')
print('All 19 lower and upper bounds reproduced. 13, 14, 18 shared cells:',out[13],out[14],out[18])
```
