## Supplementary Data 1 for "What do neuronal engulfment sites reveal about individual microglia in the developing brain?": voxel.py

```
"""Read a single field's three archived optical stacks around XML mark 14 in C."""
from volumes import *
def extract():
    inp=Reader(3,block=524288)
    with h5py.File(inp,'r') as h:
        print({k:h[f'DataSetInfo/Channel {k}'].attrs['Name'].tobytes() for k in [0,1]},flush=True)
        xyz=[]
        for t in (4,3,5):
            d=h[f'DataSet/ResolutionLevel 0/TimePoint {t}/Channel 0/Data']
            print(t,d.shape,d.dtype,d.compression,d.chunks,flush=True)
            assert d.shape[0]>=36 and d.shape[1]>=1024 and d.shape[2]>=1024
            # Localise only around (552,658) in the published 1024-pixel projection.
            a=d[:36,610:706,504:600]
            np.save(f'stack_{t}.npy',a,allow_pickle=False)
            print(t,len(inp.cache),a.shape,np.min(a),np.max(a),flush=True)
if __name__=='__main__':extract()
```
