## Supplementary Data 1 for "What do neuronal engulfment sites reveal about individual microglia in the developing brain?": xml_order.md

# What can the order of marks tell us about a projected cell label?

In field C, the closest projected center to marker 14 was labeled 3. The surrounding markers were closest to center 4. Could the sequence in the file preserve clues to how the marks were entered? This exploratory question arose after inspecting the sequences. The test concerns annotation structure. It cannot establish who engulfed a target.

## Read the example

For the 22 type 2 marks in field C, the provisional nearest-center labels in XML order are `1111122222333445555666`. Of the 720 orders of six labels, only 123456 yields zero disagreements with that sequence. We used this order to read the **other** type. Near C14, the type 1 labels are `4 4 [3] 4 4 4`, from frames 14, 30, 65, 87, 97 and 119. The numbers in the brackets represent the single withheld geometric label.

Hide the center label of C14. Suppose labels occur in blocks in the order 123456, allowing empty blocks. How many other observed labels must be changed to accommodate each candidate at that position?

| Candidate label for C14 | 1 | 2 | 3 | 4 | 5 | 6 |
|---|---:|---:|---:|---:|---:|---:|
| Minimum disagreements elsewhere | 9 | 3 | 3 | 1 | 4 | 7 |

Only 4 minimizes disagreement. It remains the sole candidate if one extra discrepancy above the minimum is allowed. It also persists under each possible filling of the missing label, and in all six optimal orders fitted to the type 1 sequence with C14 withheld. If the order is unrestricted, each of the six labels occurs among solutions for at least one fixed order. In 24 of 720 orders, label 3 is among the minimizing labels. These orders are sensitivity scenarios without probability weights.

## What was hidden and what was available

For each field and each XML type, retain file order within type. Nominal projected-center labels were obtained in the separate geometry analysis using the original marker coordinates, maps and tracking positions. The type codes are treated as categories. No capture workbook, surface measurement, site total, biological outcome or time sorting enters this test. The source is [S-BIAD564](https://www.ebi.ac.uk/biostudies/bioimages/studies/S-BIAD564) accompanying [Möller and colleagues](https://doi.org/10.7554/eLife.82094). The field mappings and candidate centers retain the qualifications in Data S4.

Within a fixed order, fit a nondecreasing sequence of ranks. A mismatch costs one and a blank costs zero. The model allows empty blocks. For every queried position, withhold its provisional label and minimize the number of disagreements in all other positions. For rank k, add the minimum cost of the prefix restricted to ranks at most k to the minimum cost of the suffix restricted to ranks at least k. Dynamic programming computes these minima. The program checks the least cost against a longest nondecreasing subsequence calculation after each omission and independently enumerates the ordered prefixes and suffixes for C14.

For the cross-type comparison, take every order that minimizes disagreements for the other XML type of the same field. For each such order, retain all optimal candidate labels in the target sequence. Union across these orders. A singleton means that this modeling choice yields one candidate. It gives no assurance that the annotator followed that order. The two types share the same field, tracked cells and spatial reconstruction. Holding out one label cannot remove those dependencies or the exploratory choice of model.

Of 112 marks, 108 had a provisional label and four had none. The procedure returned one candidate for 49 of those 108. In 46 of 49 it matched the closest center. B17, B18 and C14 disagreed, each favoring the second closest labeled center. The remaining 59 had multiple candidates. Allowing one additional disagreement within each selected order left 16 singleton calls, of which 15 agreed. Under exhaustive replacement of the blanks by labels 1–6, 42 singleton calls remained and 39 agreed. These are internal consistency counts, without a reference standard for event ownership.

## Reproduce and inspect

Run `python -B xml_order.py` in a directory containing `geom_A_markers.csv` and `geom_markers.csv` from Data S4. Python 3.10 or newer suffices. The local fallback directory is `../trazabilidad_20261213`. No network access or third-party packages are used. The four output CSVs are regenerated in the working directory.

- **xml_order_inputs.csv** gives SHA-256 values after CRLF-to-LF normalization.
- **xml_order_series.csv** contains the six sequences, using a dash for a missing nearest-center label, and the orders selected with all labels available in that series. The field A order 125346 is recovered from either type. For B both types select 123456. In C only type 2 determines a unique order.
- **xml_order_orders.csv** gives the fit of all 720 orders for each of the six sequences. These costs use all available labels and are used to choose orders for the opposite type.
- **xml_order.csv** lists the results for each queried mark. Join by field and xml_index, the one-based index across types within a file. The field and within_type index alone do not identify a mark. The frame and phase columns are contextual metadata. Labels in a set are concatenated, so 12 means that 1 and 2 are both possible. A blank nearest or second means the relevant center had no numbered label or tracking coverage was missing.
- **fixed_123456** is the result under numerical order. **fixed_errors_by_label** holds the six conditional costs separated by vertical bars. **target_best** re-estimates the order within the queried sequence after hiding the queried label. **other_best** uses orders from the other type. The **plus_one** versions allow one additional mismatch among other observed labels in the respective sequence, keeping each order fixed. **other_missing_all** enumerates every label for each gap in both types, fits the other type again for each filling and takes the union of the resulting calls. The queried label still contributes zero. This sensitivity addresses unassigned positions already in the file. It cannot recover events absent from the XML. The **n_any_order** fields count orders among all 720 with the stated property. **other_single_correct** denotes agreement with a geometric label only and is blank when the label is missing or the call is ambiguous.

Cell boundaries, event timing, curatorial choices or an explicit annotation key could support a different assignment. This comparison must not be used to overwrite the source labels.
