## Supplementary Data 1 for "What do neuronal engulfment sites reveal about individual microglia in the developing brain?": xml_order.py

```
"""Order of markers as an exploratory check of annotation structure, not event ownership.
Input: two geometry tables derived from XML and projected positions in Data S4.
Run with python -B xml_order.py from this folder. Standard library only.
"""
from pathlib import Path
from itertools import permutations, product, combinations_with_replacement
from hashlib import sha256
from bisect import bisect_right
import csv

if not __debug__:
    raise RuntimeError("Run with assertions enabled")
labels = '123456'
orders = tuple(''.join(o) for o in permutations(labels))
assert len(orders) == 720
groups = {(s, k): [] for s in 'ABC' for k in '12'}
digests = {}

for name in ('geom_A_markers.csv', 'geom_markers.csv'):
    path = Path(name)
    if not path.exists():
        path = Path('../trazabilidad_20261213') / name
    digests[name] = sha256(path.read_bytes().replace(b'\r\n', b'\n')).hexdigest()
    with path.open(encoding='utf-8-sig', newline='') as f:
        for m in csv.DictReader(f):
            assert m['candidate_label'] in ('', *labels)
            groups[m['source'], m['marker_type']].append(m)
for s in 'ABC':
    ids = [int(m['marker_index']) for k in '12' for m in groups[s, k]]
    assert ids == list(range(1, 1 + len(ids)))  # XML file order, across types
assert [len(g) for g in groups.values()] == [16, 13, 15, 23, 23, 22]

def save(name, rows):
    with open(name, 'w', encoding='utf8', newline='') as f:
        writer = csv.DictWriter(f, list(rows[0]))
        writer.writeheader()
        writer.writerows(rows)

def strings(values):
    return ''.join(sorted(set(values)))

def fill(seq):
    """Every assignment to unknown labels, with a bound on the input size."""
    missing = [j for j, c in enumerate(seq) if not c]
    assert len(missing) <= 2
    for vals in product(labels, repeat=len(missing)):
        out = list(seq)
        for j, v in zip(missing, vals):
            out[j] = v
        yield tuple(out)

def loss(seq, order):
    # Minimum disagreements allowing empty blocks = observed count minus the
    # longest nondecreasing subsequence. Blank labels carry zero cost.
    ends, observed = [], 0
    for c in seq:
        if not c:
            continue
        observed += 1
        rank = order.index(c)
        k = bisect_right(ends, rank)
        if k == len(ends):
            ends.append(rank)
        else:
            ends[k] = rank
    return observed - len(ends)

def ordered_fit(seq):
    costs = {o: loss(seq, o) for o in orders}
    best = min(costs.values())
    return [o for o in orders if costs[o] == best]

def costs_before(seq, order):
    # Before position i, state[k] is the least loss with all
    # preceding ranks <= k. A nondecreasing sequence may skip a rank.
    state = [0] * 6
    saved = []
    for c in seq:
        saved.append(tuple(state))
        best = len(seq) + 1
        for k, lab in enumerate(order):
            best = min(best, state[k] + int(bool(c) and c != lab))
            state[k] = best
    return saved

def leave_out(seq, order):
    # A forced rank at i costs only the previous and following mismatches.
    left = costs_before(seq, order)
    right = costs_before(seq[::-1], order[::-1])[::-1]
    return [{lab: a[k] + b[5-k] for k, lab in enumerate(order)}
            for a, b in zip(left, right)]

def pool(options, slack=0):
    best = min(min(v.values()) for v in options)
    return strings(k for d in options for k, n in d.items() if n <= best + slack)

def unions(options):
    return strings(c for d in options for c, n in d.items() if n == min(d.values()))

def options_for_missing(seq, permset):
    # Filling the held-out position cannot change its prediction. This
    # sensitivity deliberately treats blanks as potentially any of six labels.
    supports = [set() for _ in seq]
    for alt in fill(seq):
        for o in permset:
            for i, result in enumerate(leave_out(alt, o)):
                supports[i].update(pool([result]))
    return [''.join(sorted(x)) for x in supports]

seqs = {g: tuple(m['candidate_label'] for m in items) for g, items in groups.items()}
optimal = {g: ordered_fit(seq) for g, seq in seqs.items()}
completed = {g: sorted({o for a in fill(seq) for o in ordered_fit(a)}) for g, seq in seqs.items()}
records, summary, order_table = [], [], []
for (s, k), items in groups.items():
    seq = seqs[s, k]
    other = s, ('2' if k == '1' else '1')
    cross = optimal[other]
    alt_cross = completed[other]
    labelings = {o: leave_out(seq, o) for o in orders}
    for o in orders:
        order_table.append(dict(field=s, marker_type=k, order=o, errors=loss(seq, o),
                                optimal=int(o in optimal[s,k]), selected_by_other=int(o in cross)))
    filled = options_for_missing(seq, alt_cross)
    series = []
    for i, m in enumerate(items):
        opts = [labelings[o][i] for o in orders]
        assert all(min(d.values()) == loss(seq[:i]+seq[i+1:], o) for d,o in zip(opts,orders))
        ref = labelings[labels][i]
        subset = [labelings[o][i] for o in cross]
        selected = unions(subset)
        target = pool(opts)
        best_target = min(min(a.values()) for a in opts)
        known = seq[i]
        vals = {o: pool([labelings[o][i]]) for o in orders}
        row = dict(field=s, marker_type=k, xml_index=m['marker_index'], within_type=i+1,
                   frame=m['frame'], phase=m['state'], nearest=known, second=m['runner_label'],
                   fixed_123456=pool([ref]), fixed_plus_one=pool([ref],1),
                   min_fixed_errors=min(ref.values()),
                   possible_if_any_order=unions(opts), target_best=target,
                   n_target_orders=sum(min(d.values()) == best_target for d in opts),
                   other_best=selected, other_plus_one=strings(c for d in subset for c in pool([d],1)),
                   other_missing_all=filled[i],
                   fixed_errors_by_label='|'.join(str(ref[c]) for c in labels),
                   n_any_order_singleton=sum(len(x)==1 for x in vals.values()),
                   n_any_order_singleton_as_other=sum(len(selected)==1 and x==selected for x in vals.values()),
                   n_any_order_permit_nearest=sum(known in x for x in vals.values()) if known else '',
                   other_single_correct=int(selected==known) if known and len(selected)==1 else '')
        series.append(row)
    records.extend(series)
    summary.append(dict(field=s, marker_type=k, n=len(seq), missing=seq.count(''),
                        sequence=''.join(c or '-' for c in seq),
                        min_errors=loss(seq,optimal[s,k][0]), chosen='|'.join(optimal[s,k]),
                        from_other='|'.join(cross), n_other_filled_orders=len(alt_cross),
                        n_with_label=sum(bool(r['nearest']) for r in series),
                        n_unique_among_labelled=sum(r['other_single_correct']!='' for r in series),
                        n_agree_unique=sum(r['other_single_correct']==1 for r in series)))
# For C14 check the full conditional cost profile independently by listing
# every sorted prefix and suffix. This is feasible at this sequence length.
def brute(segment, allowed):
    return min(sum(bool(c) and c != j for c,j in zip(segment, candidate))
               for candidate in combinations_with_replacement(allowed, len(segment)))

c14, = [r for r in records if r['field']=='C' and r['xml_index']=='14']
seq = seqs['C','1']
assert c14['within_type']==14
check = [brute(seq[:13],labels[:j+1])+brute(seq[14:],labels[j:]) for j in range(6)]
assert '|'.join(map(str,check)) == c14['fixed_errors_by_label']
assert check == [9,3,3,1,4,7]
assert c14['other_best'] == c14['other_plus_one'] == c14['other_missing_all'] == '4'
assert c14['possible_if_any_order']==labels
save('xml_order.csv', records)
save('xml_order_series.csv', summary)
save('xml_order_orders.csv', order_table)
save('xml_order_inputs.csv', [dict(input=n,sha256_LF=h) for n,h in digests.items()])
print(len(records), 'marker rows,', len(order_table), 'order comparisons')
```
