## Supplementary Data 2 for "What do neuronal engulfment sites reveal about individual microglia in the developing brain?": covers.py

```
"""Independently bound all positive-total pairings by covering edges of finite bipartite graphs.
All sheet links are possibilities. No event totals are interpolated. Python 3.10+, openpyxl.
"""
from pathlib import Path
from hashlib import sha256
from itertools import combinations,product
from csv import DictReader,DictWriter
from openpyxl import load_workbook
from statistics import median
P=Path(__file__).resolve().parent
f=P.parent/'fuentes/elife-82094-fig3-data4-v1.xlsx'
assert __debug__ and sha256(f.read_bytes()).hexdigest()=='8c00402f5f349c387e54cf7078fca2046d0c02fbbd1e97130650e3cd3a1b5d84'
sheet=load_workbook(f,data_only=True).active
starts={'A':53,'B':25,'C':39}
cells={}
for fish,start in starts.items():
    for r in list(range(start,start+6))+list(range(start+7,start+13)):
        s,b,t=(sheet.cell(r,c).value for c in [4,5,6])
        assert b+s==t and min(b,s)>=0
        cells[r]=(b,s)
assert {k for k,x in cells.items()if sum(x)==0}=={53,35}
keys=['share_up','dual','share_up_total_down','share_up_total_up']
def evaluate(a,c):
    b,s=cells[a];d,t=cells[c]
    assert b+s>0 and d+t>0
    higher=t*(b+s)>s*(d+t)
    dual=d<b and t>s
    assert (not dual) or higher
    return higher,dual,higher and d+t<b+s,higher and d+t>b+s
def active(start):
    return tuple(i for i in range(start,start+6)if sum(cells[i]))
def cover(left,right,arcs):
    # Any admissible set of row-disjoint edges touches distinct vertices of this cover.
    # For each subset of left rows, all right neighbours of uncovered left rows must be used.
    choices=[]
    for n in range(len(left)+1):
        for sub in combinations(left,n):
            scope=tuple(sub)+tuple(sorted({v for u,v in arcs if u not in sub}))
            choices.append(scope)
    C=min(choices,key=lambda x:(len(x),x))
    assert all(u in C or v in C for u,v in arcs)
    return C
def covers():
    rows=[];cap={}
    for fish,start in starts.items():
        left,right=active(start),active(start+7)
        edges={edge:evaluate(*edge)for edge in product(left,right)}
        for k,out in enumerate(keys):
            for status in (False,True):
                arcs=[ij for ij,x in edges.items() if x[k]==status]
                C=cover(left,right,arcs)
                cap[out,status]=cap.get((out,status),0)+len(C)
                rows.append(dict(fish=fish,outcome=out,value=int(status),capacity=len(C),rows=' '.join(map(str,C)),edges=' '.join(f'{a}-{b}'for a,b in arcs)))
    return rows,cap
def save(name,rows):
    with (P/name).open('w',encoding='utf8',newline='') as o:
        w=DictWriter(o,fieldnames=list(rows[0]),lineterminator='\n');w.writeheader();w.writerows(rows)
def read(f):
    with (P/f).open('r',encoding='utf8',newline='')as s:return list(DictReader(s))
rows,cap=covers()
save('cover.csv',rows)
print('Capacities',cap)
limits=read('limits.csv')
assert len(limits)==51
for row in limits:
    m,e=int(row['shared']),int(row['evaluable'])
    assert 0<=m-e<=2 and 0<=e<=16
    for key in keys:
        assert max(0,e-cap[key,False])==int(row['min_'+key]),row
        assert min(e,cap[key,True])==int(row['max_'+key]),row
# Verify witnesses for simultaneous attainment of the first two minima.
for r in read('joint_share_dual_examples.csv'):
    e=m=0; events=[0]*4
    for fish,start in starts.items():
        pairs=[tuple(map(int,edge.split('-')))for edge in r[fish].split()]
        assert len({a for a,b in pairs})==len({b for a,b in pairs})==len(pairs)
        for a,b in pairs:
            m+=1
            assert start<=a<start+6 and start+7<=b<start+13
            if sum(cells[a])*sum(cells[b]):
                e+=1;events=[x+y for x,y in zip(events,evaluate(a,b))]
    assert (m,e)==(int(r['shared']),int(r['evaluable']))
    assert events[:2]==[max(0,e-3),max(0,e-11)]
# One event relabelled in one worksheet row, keeping that cell's total unchanged.
perturb=[]
for r,original in list(cells.items()):
    b,s=original
    for delta in (-1,1):
        if min(b+delta,s-delta)<0:continue
        cells[r]=b+delta,s-delta
        _,caps=covers()
        perturb.append(dict(row=r,add_to_branch=delta,**{k:16-caps[k,False]for k in keys}))
        cells[r]=original
save('one_event.csv',perturb)
print('relabellings',len(perturb),{k:(min(q[k]for q in perturb),max(q[k]for q in perturb)) for k in keys})
# Separately check the paired forecast comparisons in KM203.
w=read('../historia/expected/windows.csv')
M=median([float(r['pre3']) for r in w])
for key in ['off1','off2']:
    for fraction in (0.5,1):
        def err(r,p):
            return abs((1-fraction)*float(r['on'])+fraction*p-float(r[key]))
        co=[err(r,M)for r in w];own=[err(r,float(r['pre3'])) for r in w]
        print(key,fraction,round(sum(co)/len(w),3),round(sum(own)/len(w),3),[i+1 for i,(a,b) in enumerate(zip(co,own))if b<a])
print('PASS')
```
