## Supplementary Data 2 for "What do neuronal engulfment sites reveal about individual microglia in the developing brain?": enumerate_links.py

```
"""Enumerate partial bijections between six records in each hour within each fish.

Reads one published spreadsheet from the earlier package. No network. Run with
Python >=3.10 and openpyxl >=3.0. Output contains counts and row identifiers,
never probabilities of identifying the same cell. Zero totals have no share.
"""
from __future__ import annotations
import csv
from hashlib import sha256

from pathlib import Path

from collections import defaultdict
from itertools import product
from math import factorial, comb
from openpyxl import load_workbook

HERE = Path(__file__).resolve().parent

WORKBOOK = "fuentes/elife-82094-fig3-data4-v1.xlsx"
EXPECTED = "8c00402f5f349c387e54cf7078fca2046d0c02fbbd1e97130650e3cd3a1b5d84"
FISH = {"A": 53, "B": 25, "C": 39}
METRICS = ("share_up", "dual", "share_up_total_down", "share_up_total_up")


def load():
    source = (HERE.parent / WORKBOOK).read_bytes()
    if sha256(source).hexdigest() != EXPECTED:
        raise ValueError("Unexpected source data. Review file identity before analysis.")
    book = load_workbook(HERE.parent / WORKBOOK, data_only=True)
    sheet = book.active
    cells = {}
    for code, start in FISH.items():
        records = []
        for offset, condition in [(0, "Pre-PST-1"), (7, "PST-1-ON")]:
            curr = []
            for row in range(start + offset, start + offset + 6):
                assert sheet.cell(row, 2).value == condition
                soma, branch, total = (sheet.cell(row, c).value for c in [4, 5, 6])
                assert total == soma + branch and min(soma, branch) >= 0
                assert all(isinstance(x, int) for x in (soma, branch, total))
                curr.append((row, soma, branch, total))
            records.append(curr)
        cells[code] = records
    book.close()
    return cells


def matchings(initial, final):
    """Each initial row is either omitted or linked to one unused final row."""
    if not initial:
        yield ()
        return
    row, rest = initial[0], initial[1:]
    yield from matchings(rest, final)
    for k, other in enumerate(final):
        for tail in matchings(rest, final[:k] + final[k + 1:]):
            yield ((row, other),) + tail


def score(pairs):
    evaluable = rises = dual = lower = higher = 0
    for (_, s0, b0, n0), (_, s1, b1, n1) in pairs:
        both = (s1 > s0 and b1 < b0)
        if n0 * n1 == 0:
            assert not both
            continue
        evaluable += 1
        # Compare soma fractions by cross-multiplication of positive denominators.
        up = (s1 * n0 > s0 * n1)
        assert not both or up
        rises += up
        dual += both
        lower += up and n1 < n0
        higher += up and n1 > n0
    return (len(pairs), evaluable), (rises, dual, lower, higher)


def fish_states(initial, final):
    # Group all attainable outcomes. Keep a witness and count multiplicities separately.
    by_result = {}
    by_size = defaultdict(int)
    for pairs in matchings(initial, final):
        state = score(pairs)
        by_size[len(pairs)] += 1
        if state not in by_result:
            by_result[state] = " ".join(f"{a[0]}-{b[0]}" for a, b in pairs)
    for k in range(7):
        assert by_size[k] == comb(6, k) ** 2 * factorial(k)
    assert sum(by_size.values()) == 13327
    return by_result


def totals(sets):
    # Exact sum across fish. Do not construct any link across animals.
    joined = {((0, 0), (0,) * len(METRICS)): ()}
    for fish in sets:
        next_states = {}
        for ((counts0, score0), links0), ((counts1, score1), links1) in product(joined.items(), fish.items()):
            counts = (counts0[0] + counts1[0], counts0[1] + counts1[1])
            values = tuple(x + y for x, y in zip(score0, score1))
            next_states.setdefault((counts, values), links0 + (links1,))
        joined = next_states
    return joined


def summary(states):
    grouped = defaultdict(list)
    for counts, points in states:
        grouped[counts].append(points)
    for (m, e), vectors in sorted(grouped.items()):
        row = dict(shared=m, evaluable=e)
        for j, key in enumerate(METRICS):
            row["min_" + key] = min(v[j] for v in vectors)
            row["max_" + key] = max(v[j] for v in vectors)
        yield row


def save(path, rows):
    rows = list(rows)
    with (HERE / path).open("w", encoding="utf-8", newline="") as out:
        writer = csv.DictWriter(out, fieldnames=list(rows[0]), lineterminator="\n")
        writer.writeheader()
        writer.writerows(rows)


def main():
    if not __debug__:
        raise RuntimeError("Run without -O to keep checks active.")
    records = load()
    per_fish = {k: fish_states(*v) for k, v in records.items()}
    save("fish.csv", (dict(fish=k, **r) for k, s in per_fish.items() for r in summary(s)))
    joined = totals(per_fish.values())
    bounds = list(summary(joined))
    assert {r["shared"] for r in bounds} == set(range(19))
    # The witnesses below check whether the first two minima can hold together.
    witnesses = []
    for row in bounds:
        m, e = row["shared"], row["evaluable"]
        assert row["min_share_up"] == max(0, e - 3)
        assert row["min_dual"] == max(0, e - 11)
        for (counts, values), links in sorted(joined.items()):
            if counts != (m, e):
                continue
            if values[0] == row["min_share_up"] and values[1] == row["min_dual"]:
                witnesses.append(dict(shared=m, evaluable=e, **dict(zip(METRICS, values)),
                                      **dict(zip(FISH, links))))
                break
        else:
            raise AssertionError((m, e, "The two minima do not coincide in any matching."))
    save("limits.csv", bounds)
    save("joint_share_dual_examples.csv", witnesses)
    for r in bounds:
        if r["shared"] in [13, 18]:
            print(r)


if __name__ == "__main__":
    main()
```
