## Supplementary Data 2 for "What do neuronal engulfment sites reveal about individual microglia in the developing brain?": README.md

# Table S9 and Table 1 · How many shared cells had events in each hour?

The only biological input to the pairing analysis is the worksheet in ../fuentes/elife-82094-fig3-data4-v1.xlsx, Fig. 3 source data 4 of Möller et al., eLife 11:e82094, https://doi.org/10.7554/eLife.82094. The trajectory check at the end of covers.py separately reads ../historia/expected/windows.csv. All analyses here are exploratory and post hoc.

Use Python 3.10 or later, openpyxl and enabled assertions. From Supplementary Data 2 run the following commands on an extracted copy.

    python -B actividad/enumerate_links.py
    python -B actividad/covers.py
    python -B verify_csv.py

The first program enumerates 13,327 possible partial one-to-one matchings per fish. It combines attainable counts across fish. The second independently reads the worksheet, covers all possible pairs meeting or avoiding a criterion by a minimum set of worksheet rows, and checks the endpoints and witnesses. A paired cell may use each row only once. For example a comparable pair without a rise in soma share must touch initial row 54 or 56 in A, or final row 49 in C. There is no such pair in B. Thus at most three comparable cells avoid a rise. Column D is the soma count, E the branch count and F the total. Rows 53 and 35 have zero totals. Their soma shares are undefined regardless of the worksheet's stored fraction.

- limits.csv gives lower and upper counts by number of cells observed twice (shared) and with positive counts in each hour (evaluable). fish.csv separates animals. Endpoints for different outcomes need not occur in one pairing.
- joint_share_dual_examples.csv gives a possible pairing attaining both minima for share and counts at each of the 51 feasible combinations. It is not recovered cell identity.
- cover.csv gives possible edges and the size and members of each cover by fish, outcome and truth value. For an outcome, at most as many disjoint pairs can avoid it as there are rows in the value-zero cover.
- one_event.csv changes the site assigned to one engulfment in one row. Each line is a different perturbation of the counts, not an estimate of error probability. Columns give guaranteed minima for 16 comparable cells under full continuity. A change can affect at most one pair per fixed matching. This does not address missing events, moving an event between cells or loss of follow-up.
- Optional Lean 4.19.0 check, lean --trust=0 -DwarningAsError=true actividad/Activity.lean. It proves the arithmetic implications given the counts and capacities. The spreadsheet, biological assumptions and matching algorithm are checked separately.
