## Supplementary Data 2 for "What do neuronal engulfment sites reveal about individual microglia in the developing brain?": coexistencia.py

```
"""Exact finite sensitivity analysis of count changes. Python 3.10+, openpyxl."""
from pathlib import Path
from itertools import combinations, permutations, product
from hashlib import sha256
import csv, json, sys
import openpyxl
P=Path(__file__).resolve().parent
W=P.parent
file=W/'fuentes'/'elife-82094-fig3-data4-v1.xlsx'
assert __debug__
assert sha256(file.read_bytes()).hexdigest()=='8c00402f5f349c387e54cf7078fca2046d0c02fbbd1e97130650e3cd3a1b5d84'
ws=openpyxl.load_workbook(file,data_only=True).active
labels={'A':'km188-Exp2-Fish2','B':'km190-Exp5-Fish1','C':'km190-Exp5-Fish2'}
raw={}
for f,j in zip("ABC",[53,25,39]):
    assert ws.cell(j,1).value==labels[f]
    for row in list(range(j,j+6))+list(range(j+7,j+13)):
        phase,idx,s,b,t=[ws.cell(row,k).value for k in range(2,7)]
        assert (idx,phase)==((row-j)%7+1,'Pre-PST-1' if row<j+6 else 'PST-1-ON')
        assert b+s==t and min(b,s)>=0
        raw[row]=t
assert raw[53]==0 and raw[58]==6 and ws.cell(53,7).value=='#DIV/0!'
def save(filename,rows):
    with (P/filename).open('w',encoding='utf8',newline='') as h:
        w=csv.DictWriter(h,fieldnames=rows[0].keys(),lineterminator='\n')
        w.writeheader();w.writerows(rows)
def score(d):return int(min(d,default=0)<0<max(d,default=0))
def pairs_text(pairs):return ' '.join('%d-%d'%ij for ij in pairs)
# E is the change in a cell's TOTAL, not site. A transfer among two cells changes
# the two deltas by opposite units. Correcting one count changes only one delta.
groups={};distinct=[];focus=[];tests=[]
for f,j in zip('ABC',[53,25,39]):
    pre=range(j,j+6);post=range(j+7,j+13)
    for a,b in combinations(pre,2):
        vals=[]
        for y,z in permutations(post,2):
            v,w=raw[y]-raw[a],raw[z]-raw[b]
            vals.append(min(abs(v),abs(w)) if v*w<0 else 0)
            if (a,b)==(53,58):
                assert v>=2 and w<=-2
                assert all((v+i)*(w+k)<0 for i,k in product(range(-1,2),repeat=2))
                focus.append(dict(final_for_53=y,final_for_58=z,delta53=v,delta58=w))
        distinct.append(dict(fish=f,first=a,second=b,first_count=raw[a],second_count=raw[b],
                             opposite=sum(r>0 for r in vals),possible=len(vals),margin=min(vals)))
    count=0
    for m in range(7):
        for x,y in product(combinations(pre,m),permutations(post,m)):
            count+=1
            pairs=list(zip(x,y))
            changes=[raw[b]-raw[a] for a,b in pairs]
            up=sum(d>0 for d in changes);down=sum(d<0 for d in changes)
            # Can opposite signs be removed with one missed / extra event?
            for scenario in ['base','one_count','one_transfer']:
                values=[(score(changes),'unchanged')]
                # At most one unit in one row of either hour. For transfer, also
                # allow unpaired row as donor/recipient when present in that hour.
                if scenario!='base' and values[0][0]:
                    for k,sgn in product(range(m),[-1,1]):
                        for l in ([None] if scenario=='one_count' else [a for a in range(m) if a!=k]+([None] if m<6 else [])):
                            if scenario=='one_count':
                                ok=(sgn>0 or raw[y[k]]>0)  # final correction
                                desc=f'post row {y[k]} {sgn:+}'
                                if not ok:
                                    ok=sgn<0;desc=f'pre row {x[k]} +1'
                            else:
                                post_donor=([y[k]] if sgn<0 else [y[l]] if l!=None else list(set(post)-set(y)))
                                pre_donor=([x[k]] if sgn>0 else [x[l]] if l!=None else list(set(pre)-set(x)))
                                ok=any(raw[r]>0 for r in post_donor+pre_donor)
                                desc=f'change of paired delta {k+1} {sgn:+} and '+(f'{l+1} {-sgn:+}' if l!=None else 'unmatched')
                            if not ok:continue
                            new=changes.copy();new[k]+=sgn
                            if l!=None:new[l]-=sgn
                            values.append((score(new),desc))
                lo,desc=min(values)
                key=(f,m,scenario)
                candidate=(lo,pairs_text(pairs),desc)
                if key not in groups or candidate<groups[key]:groups[key]=candidate
            tests.append((f,m,up,down))
    assert count==13327
assert [(r['first'],r['second']) for r in distinct if r['margin']>0]==[(53,58),(55,58)]
assert sum(r['margin']>=2 for r in distinct)==1
save('parejas.csv',distinct)
save('filas_53_58.csv',focus)
result=[]
for m in range(19):
    for rule in ['base','one_count','one_transfer']:
        choices=[]
        for ns in product(range(7),repeat=3):
            if sum(ns)!=m:continue
            for local in ([('base',)*3] if rule=='base' else [(rule,'base','base'),('base',rule,'base'),('base','base',rule)]):
                picks=[groups[k] for k in zip("ABC",ns,local)]
                choices.append((sum(p[0] for p in picks),ns,picks))
        low,ns,picks=min(choices)
        if rule=='base':assert low==max(0,m-16)
        result.append(dict(common=m,scenario=rule,min_fish_both=low,nA=ns[0],nB=ns[1],nC=ns[2],
                      **{f:pair+' ['+desc+']' for f,(_,pair,desc) in zip('ABC',picks)}))
save('por_animal.csv',result)
print([(r['common'],r['scenario'],r['min_fish_both']) for r in result if r['common']>=16])
print('OK',len(tests),'partial assignments,',len(distinct),'initial pairs and',len(focus),'assignments of 53 + 58')
```
