## Supplementary Data 2 for "What do neuronal engulfment sites reveal about individual microglia in the developing brain?": RESULTADO.md

# Cuando un aumento y un descenso pertenecen al mismo pez

**Revisión interna, 14 de diciembre de 2026.** Se releyeron las [figuras 3H–I de Möller y colaboradores](https://elifesciences.org/articles/82094#fig3) desde [la planilla fuente](https://cdn.elifesciences.org/articles/82094/elife-82094-fig3-data4-v1.xlsx). Las captaciones indican cierres registrados. Su número depende también de la visibilidad, las oportunidades de contacto y el seguimiento. El experimento conserva el orden de las dos horas en todos los peces.

## Dos preguntas distintas

Si conocemos solo el número de células comunes a las dos horas, **16 de 18** bastan para exigir al menos un aumento y dos descensos del total individual en el conjunto. Para que al menos un pez tenga tanto una célula que aumente como otra que disminuya, hacen falta **17 de 18** con los conteos publicados. Con 18, se exige en dos peces. Ninguna de estas cantidades de células comunes ha sido confirmada.

Ejemplo posible con 16. En A use las parejas de filas 53–60, 54–61, 55–62, 56–64 y 57–63. En B, 25–32, 26–33, 27–34, 28–36, 29–37 y 30–35. En C, 39–46, 40–47, 41–49, 43–50 y 44–51. Los aumentos quedan en A y C, los descensos en B. Este contraejemplo es una asignación permitida por las cifras y no reconstruye identidades observadas.

En A, dos totales iniciales (0 y 1) quedan por debajo de todos los finales (2–4) y uno (6) por encima. En C, tres totales finales son de al menos cuatro, frente a dos iniciales, y el mínimo baja de dos a uno. Así, si todas las células de A o de C reaparecen, ambos sentidos son necesarios en ese animal. En B se pueden evitar los aumentos aun con las seis presentes. Con 17, al menos A o C está completo. Una sola captación adicional en la fila 48 de C permite evitar que baje ningún total en C. El mínimo de peces con cambios opuestos baja entonces de uno a cero si hay 17 comunes, y de dos a uno si hay 18.

## Qué dos identidades importan más

Entre 45 pares de filas iniciales del mismo pez, solo 53 y 58 en A aseguran aumentos y descensos de al menos dos captaciones para todas las 30 asignaciones a dos filas finales diferentes. La fila 53 contiene un cero numérico en los dos sitios y en el total. La fracción de sitios es indefinida con cero eventos. Se debe confirmar seguimiento completo de la célula sin eventos. La fila 55 junto con la 58 también obliga a ambos signos, con margen mínimo de un evento.

Los registros de cercanía ofrecen una prueba adversaria. La [extracción archivada de las posiciones](https://www.ebi.ac.uk/biostudies/bioimages/studies/S-BIAD564) y los puntos anotados son fuentes diferentes de la planilla. El archivo geom_A_markers.csv fue calculado en COSMOS con posiciones de las pistas y marcas de las proyecciones, asignadas por proximidad en dos dimensiones. Las etiquetas candidatas 1 y 6 se corresponden hipotéticamente con las filas 53 y 58. Con los dos inicios ensayados las marcas pasan de 0 a 3 y de 4 a 2, respectivamente. La identidad entre archivos y la relación marca–cierre no están verificadas. Las diferencias entre esas cifras y los recuentos no son estimaciones de error.

Si solo sustituimos como ejercicio las seis captaciones iniciales de la fila 58 por cinco, las 720 correspondencias completas del pez A siguen exigiendo algún descenso. Con cuatro, 12 admiten que nadie baje. Ejemplo 53–62, 54–61, 55–63, 56–64, 57–65 y 58–60. Las 12 posibilidades no son una probabilidad. Se conservan los datos originales. La elección posterior de extremos y la posible regresión a la media impiden inferir compensación o regulación.

## Pruebas que se pueden repetir

Ejecutar desde la carpeta que contiene captacion y fuentes, con Python 3.10 o posterior y openpyxl.

1. `python -B captacion/coexistencia.py` enumera 13 327 correspondencias parciales por pez, incluidas las completas y la vacía. Se permiten por separado un error de una unidad en un registro o transferir una captación entre dos filas de la misma hora y pez. Se permite un solo error en todo el conjunto. Clasificar un evento en otro sitio dentro de la misma célula deja su total intacto.
2. `python -B captacion/verificar.py` recalcula los totales sumando los dos sitios. En cada escenario evalúa cuántas parejas pueden formarse sin que coexistan aumentos y descensos. Ordena los dos conjuntos y asigna el menor valor inicial disponible al primer valor final que lo iguala o supera. Repite invirtiendo las horas. Cambia directamente cada total o cada par de totales admisible y coteja las 57 cotas. Además comprueba el recuento temprano de KM203 a partir de las distancias entre centros en steps.csv. Es un experimento distinto.
3. `lean --trust=0 -DwarningAsError=true captacion/Presencia.lean` en Lean 4.19.0 comprueba las implicaciones condicionadas por las cotas, sin certificar identidades biológicas.

[Resultados y testigos](por_animal.csv) · [Límites por pez](control_independiente.csv) · [45 pares](parejas.csv) · [Asignaciones de dos filas](filas_53_58.csv) · [Marcas](proximidad.csv) · [Sensibilidad](sensibilidad_58.csv). En los testigos se numeran las parejas según el orden de la lista. La información de las etiquetas corresponde al archivo de captaciones. No usar estas letras para emparejar por nombre con otros análisis.
