## Supplementary Data 2 for "What do neuronal engulfment sites reveal about individual microglia in the developing brain?": verificar.py

```
"""Comprobación independiente por cardinalidad máxima de emparejamientos monótonos."""
import itertools as it, csv, collections, json, hashlib
from pathlib import Path
import openpyxl
p=Path(__file__).resolve().parent
q=p.parent/'fuentes'
def read(f):
    with f.open(encoding='utf-8-sig',newline='') as a:return list(csv.DictReader(a))
def save(name,data):
    with (p/name).open('w',encoding='utf-8',newline='') as g:
        s=csv.DictWriter(g,fieldnames=list(data[0]),lineterminator='\n');s.writeheader();s.writerows(data)
ws=openpyxl.load_workbook(q/'elife-82094-fig3-data4-v1.xlsx',data_only=True).active
# Calculate totals independently from the two site columns.
def totals(i):return tuple(ws.cell(j,4).value+ws.cell(j,5).value for j in range(i,i+6))
def mono(x,y):
    # Maximum support for all x<=y. Greedy smallest-first, each y can be used once.
    a=sorted(x);i=0
    for b in sorted(y):
        if i<len(a) and a[i]<=b:i+=1
    return i
def capacity(x,y):return max(mono(x,y),mono(y,x))
# Exhaustively change actual counts instead of perturbing pairwise deltas.
def alternatives(x,y,scenario):
    yield x,y
    if scenario=='base':return
    for a in [0,1]:
        for i in range(6):
            for j in ([-1,1] if scenario=='one_count' else range(6)):
                z=[list(x),list(y)]
                if scenario=='one_count':z[a][i]+=j
                elif i!=j:z[a][i]-=1;z[a][j]+=1
                if min(z[a])>=0:yield z
rows=[]
for f,i in zip('ABC',(53,25,39)):
    x,y=totals(i),totals(i+7)
    for s in ('base','one_count','one_transfer'):
        rows.append(dict(fish=f,scenario=s,max_without_both=max(capacity(a,b) for a,b in alternatives(x,y,s))))
save('control_independiente.csv',rows)
lookup={(r['fish'],r['scenario']):r['max_without_both'] for r in rows}
for r in read(p/'por_animal.csv'):
    k=int(r['common'])
    m=min(sum(n>lookup[f,r['scenario'] if z==f else 'base'] for f,n in zip('ABC',v))
          for z in 'ABC' for v in it.product(range(7),repeat=3) if sum(v)==k)
    assert int(r['min_fish_both'])==m
pts=read(q/'geom_A_markers.csv')
assert len(pts)==29
byhour=[]
for col in ('candidate_label','candidate_label_start63'):
    for label in ('1','6'):
        x,y=[sum(r[col]==label and r['state']==t for r in pts) for t in ('OFF','ON')]
        assert (x,y)==({'1':(0,3),'6':(4,2)})[label]
        byhour.append(dict(column=col,label=label,pre=x,on=y))
save('proximidad.csv',byhour)
v=totals(53);w=totals(60)
loss=[]
for change in [0,1,2]:
    x=v[:-1]+(v[-1]-change,)
    n=sum(all(a<=b for a,b in zip(x,y)) for y in it.permutations(w))
    loss.append(dict(initial58=x[-1],no_individual_decline=n,permutations=720))
assert [r['no_individual_decline'] for r in loss]==[0,0,12]
save('sensibilidad_58.csv',loss)
# Extract KM203 contrasts using the 18 kept step lengths.
ds=collections.defaultdict(lambda:collections.defaultdict(list))
for r in read(q/'steps.csv'):ds[r['track']][r['block']].append(float(r['distance_um']))
assert len(ds)==14 and all(len(d)==6 and all(len(v)==9 for v in d.values()) for d in ds.values())
counts=[sum(sum(d[a])>sum(d[b]) for d in ds.values()) for a,b in [('pre1','pre2'),('pre2','pre3'),('post1','post2')]]
assert counts==[8,8,12]
print('57 exact bounds checked',rows,counts)
```
