## Supplementary Data 2 for "What do neuronal engulfment sites reveal about individual microglia in the developing brain?": continuidad.py

```
"""Continuidad selectiva. Python 3.10+ con biblioteca estándar, sin -O.
El directorio puede moverse si se suministra el libro original como argumento.
"""
import csv
import hashlib
import sys
from itertools import combinations, permutations, product
from pathlib import Path
from xml.etree import ElementTree as ET
from zipfile import ZipFile

if not __debug__:
    raise ValueError("Ejecutar sin -O para conservar los controles")
HERE = Path(__file__).resolve().parent
if len(sys.argv) == 2:
    workbook = Path(sys.argv[1])
else:
    base = HERE.parents[2] / "RELACIONES_INMUNES_DENV_SARS2_VSR_2026-10-29/complemento_empirico_2026-11-01"
    workbook = base / "results/trazabilidad_20261213/sources/elife-82094-fig3-data4-v1.xlsx"
    old_csv = base / "deliveries/Microglia_v5_20261213/qa/repro/source_rows.csv"
names = {"km188-Exp2-Fish2": "A", "km190-Exp5-Fish1": "B", "km190-Exp5-Fish2": "C"}
assert hashlib.sha256(workbook.read_bytes()).hexdigest() == "8c00402f5f349c387e54cf7078fca2046d0c02fbbd1e97130650e3cd3a1b5d84"
records = {}
with ZipFile(workbook) as book:
    strings = [s.findtext("{*}t") for s in ET.fromstring(book.read("xl/sharedStrings.xml"))]
    animal = ""
    for row in ET.fromstring(book.read("xl/worksheets/sheet1.xml")).findall(".//{*}row"):
        values = {}
        for x in row:
            value = x.findtext("{*}v")
            if value is not None:
                values[x.get("r").rstrip("0123456789")] = strings[int(value)] if x.get("t") == "s" else value
        animal = values.get("A", animal)
        if values.get("B") in ("Pre-PST-1", "PST-1-ON"):
            values_ordered = [int(values[k]) for k in "CEDF"]  # etiqueta, rama, soma, total
            assert values_ordered[1] + values_ordered[2] == values_ordered[3]
            records[int(row.get("r"))] = (animal, int(values["B"] == "PST-1-ON"), *values_ordered)
assert len(records) == 36
if len(sys.argv) != 2:
    with old_csv.open(encoding="utf-8-sig") as f:
        extracted = {int(r["sheet_row"]): (r["animal"], *(int(r[k]) for k in ["phase","label","BM","NBM","total"]))
                     for r in csv.DictReader(f)}
    assert extracted == records

def save(filename, columns, rows):
    with (HERE / filename).open("w", newline="", encoding="utf-8") as f:
        out = csv.writer(f, lineterminator="\n")
        out.writerow(columns.split())
        out.writerows(rows)

def subsets(pool):
    for k in range(len(pool)+1):
        yield from combinations(pool, k)

def join(identifiers):
    return "|".join(map(str, identifiers)) or "-"

save("registros.csv", "pez fila animal hora etiqueta ramas soma total",
     ((names[v[0]], i, v[0], v[1]+1, *v[2:]) for i,v in sorted(records.items())))
all_sets, minimal, all_fish = [], [], []
for name, fish in names.items():
    before, after = [[i for i, v in records.items() if v[:2] == (name, phase)] for phase in [0,1]]
    assert len(before) == len(after) == 6
    counts = {i: records[i][3:5] for i in before+after}
    scenarios = [("-", counts)]
    for row,(r,s) in counts.items():
        for dr,direction in ((-1,"ramas_a_soma"),(1,"soma_a_ramas")):
            if min(r+dr,s-dr) >= 0:
                scenarios.append((str(row)+"_"+direction, {**counts,row:(r+dr,s-dr)}))
    # Filas posteriores que permitirían evitar el cambio doble en cada escenario.
    avoid = [{i: {j for j in after if d[j][0] >= d[i][0] or d[j][1] <= d[i][1]} for i in before}
             for _,d in scenarios]
    stats = {}
    for subset in subsets(before):
        # Cálculo directo para todas las inyecciones de las filas cuya presencia se supone.
        # Una reclasificación afecta como máximo a una pareja. Deshace el cambio
        # si y solo si el menor margen estricto de una de las parejas es uno.
        results = []
        for dest in permutations(after, len(subset)):
            margins = [min(counts[i][0]-counts[j][0],counts[j][1]-counts[i][1]) for i,j in zip(subset,dest)]
            changed = sum(x>0 for x in margins)
            error = "-"
            if 1 in margins:
                error = str(subset[margins.index(1)])+"_ramas_a_soma"
            results.append((changed,changed-int(1 in margins),dest,error))
        nominal = min(results)
        adverse = min(results, key=lambda x:x[1])
        maximum = max(x[0] for x in results)
        # Comprobación por otra vía. La deficiencia máxima de Hall equivale
        # al mínimo de parejas obligadas a cambiar. Se recalcula alteración por
        # alteración, en cualquiera de las dos horas y ambos sentidos lícitos.
        hall = [max(len(t)-len(set().union(*(adj[i] for i in t))) for t in subsets(subset)) for adj in avoid]
        lower, robust = nominal[0], adverse[1]
        assert (lower, robust) == (hall[0], min(hall))
        assert 0 <= lower-robust <= 1
        loss = max(0, lower-1)  # Se puede quitar una pareja que cumplía en la asignación mínima.
        predecessors = [stats[tuple(j for j in subset if j!=i)] for i in subset]
        assert loss == min((x[0] for x in predecessors), default=0)
        stats[subset] = (lower,robust,maximum)
        all_sets.append((fish,len(subset),join(subset),lower,maximum,join(nominal[2]),robust,
                         join(adverse[2]),adverse[3],loss,len(results),len(scenarios)-1))
        for idx,scenario in enumerate(["original","una_reclasificacion"]):
            level = stats[subset][idx]
            if level and all(x[idx]<level for x in predecessors):
                minimal.append((fish,scenario,level,len(subset),join(subset)))
    all_fish.append([(len(s),*v) for s,v in stats.items()])
    print(fish, "inyectivas", sum(r[-2] for r in all_sets if r[0]==fish),
          "reclasificaciones", len(scenarios)-1, "cotas y robustez",stats[tuple(before)])
    if fish == "C":
        assert stats[40,44][:2]==(1,0)
        assert stats[39,40,44][:2]==stats[40,43,44][:2]==(1,1)
        assert stats[39,40,43,44][:2]==(2,1)
        # Sensibilidad distinta. Reducir en una las captaciones en ramas de la
        # fila 40 sin mover el evento al soma ni a otra célula. Véase trazado.
        alternatives = {"hoja": counts, "una_menos_40": {**counts,40:(5,0)},
                        "40_a_43": {**counts,40:(5,0),43:(3,1)}}
        assert sum(x[0] for x in alternatives["40_a_43"].values()) == sum(x[0] for x in counts.values())
        sensitive = []
        for label,alternative in alternatives.items():
            for i in before:
                for j in after:
                    def margin(d):
                        return min(d[i][0]-d[j][0],d[j][1]-d[i][1])
                    assert (margin(counts)>0) == (margin(alternative)>0)
                    if label != "40_a_43":
                        assert min(2,max(0,margin(counts))) == min(2,max(0,margin(alternative)))
            for t in subsets([39,40,43,44]):
                if len(t)<3:
                    continue
                possible = [sum(alternative[i][0]>alternative[j][0] and alternative[i][1]<alternative[j][1]
                                for i,j in zip(t,p)) for p in permutations(after,len(t))]
                assert (min(possible),max(possible)) == (len(t)-2,len(t))
                sensitive.append((label,alternative[40][0],alternative[43][0],join(t),min(possible),max(possible)))
        save("sensibilidad_C.csv","supuesto ramas40 ramas43 filas minimo maximo",sensitive)
assert len(all_sets)==192
save("subconjuntos.csv","pez n filas minimo maximo_en_esas_filas destino_minimo minimo_reclasif destino_reclasif ejemplo_reclasif minimo_una_ausente inyecciones reclasificaciones",all_sets)
save("minimos.csv","pez supuesto garantiza n filas",minimal)
# Tres peces distintos. Un solo error en total puede afectar un solo pez.
global_bounds = [[m,18,18,0,0,0] for m in range(19)]
for combination in product(*all_fish):
    m = sum(x[0] for x in combination)
    low = sum(x[1] for x in combination)
    robust = low - max(x[1]-x[2] for x in combination)
    high = sum(x[3] for x in combination)
    base = global_bounds[m]
    base[1:] = [min(base[1],low),min(base[2],robust),max(base[3],high),max(base[4],low),max(base[5],robust)]
for m,lo,rob,hi,best,bestrob in global_bounds:
    assert (lo,rob,hi)==(max(0,m-13), max(0,m-14), min(m,14))
    assert bestrob<=best
save("global.csv","m minimo_sin_seleccion minimo_sin_seleccion_reclasif maximo_si_exactamente_m mejor_minimo_selectivo mejor_minimo_selectivo_reclasif",global_bounds)
print("36 registros cotejados, 192 subconjuntos locales, 262144 selecciones conjuntas, 19 tamaños.")
```
