## Supplementary Data 2 for "What do neuronal engulfment sites reveal about individual microglia in the developing brain?": identidad.py

```
"""Complete enumeration of full within-fish pairings. No estimated probabilities.
Run from an extracted Supplementary Data 2 folder using Python 3.10+ with openpyxl.
"""
from pathlib import Path
from itertools import permutations, product
from math import comb, factorial
from fractions import Fraction as F
import hashlib,csv,openpyxl
P=Path(__file__).resolve().parent
source=P.parent/'fuentes/elife-82094-fig3-data4-v1.xlsx'
if not __debug__: raise ValueError("Assertions must be enabled")
assert hashlib.sha256(source.read_bytes()).hexdigest()=='8c00402f5f349c387e54cf7078fca2046d0c02fbbd1e97130650e3cd3a1b5d84'
w=openpyxl.load_workbook(source,data_only=True).active
def write(name,rows):
    with (P/(name+'.csv')).open('w',encoding='utf8',newline='') as f:
        out=csv.DictWriter(f,fieldnames=list(rows[0]),lineterminator='\n')
        out.writeheader();out.writerows(rows)
def changes(x,y):
    b,s=x;c,t=y
    return int(c<b and t>s)
def measure(data,i,j):
    x=data[i];y=data[j]; b,s=x;c,t=y
    dual=changes(x,y)
    delta=abs(b+s-c-t)
    return (dual,int(delta==0),dual*int(delta==0),dual*int(delta<=1),int(delta>1),int(b>0 and s==0 and c==0 and t>0))
names=['dual','same','dual_same','dual_within_one','changed_by_two_or_more','branch_only_to_soma_only']
def matrix(data,r,s):
    return {(i,j):measure(data,i,j) for i,j in product(r,s)}
def score(a,links):
    return tuple(map(sum,zip(*(a[k] for k in links))))
def ways(mat,lst,idx):
    return [score(mat,tuple(zip(lst,q))) for q in permutations(idx)]
def direct(data,r,s):
    # Independent maximum possible equality from total counts only.
    from collections import Counter
    totals=lambda v:Counter(sum(data[i])for i in v)
    return sum((totals(r)&totals(s)).values())
def expected(data,idx):
    counts=[sum(data[k])for k in idx]
    t=sum(counts);s=sum(data[k][1]for k in idx)
    obs=sum(b==0 and f>0 for b,f in (data[k]for k in idx))
    ex=sum(F(comb(s,n),comb(t,n))for n in counts if n)
    # Verify the first moment from the entire joint distribution of soma labels.
    mass=ev=0
    for z in product(*(range(n+1)for n in counts)):
        if sum(z)!=s:continue
        mult=1
        for n,a in zip(counts,z):mult*=comb(n,a)
        mass+=mult;ev+=mult*sum(n==a and n>0 for n,a in zip(counts,z))
    assert mass==comb(t,s) and F(ev,mass)==ex
    return obs,ex,sum(n>0 for n in counts)
summary=[];examples=[];sites=[];sensitivity=[];witnesses=[];pairings=[];restr=[]
for fish,k in zip('ABC',[53,25,39]):
    r=tuple(range(k,k+6));s=tuple(range(k+7,k+13));raw={}
    for i in r+s:
        status,cell,soma,branch,total=[w.cell(i,j).value for j in range(2,7)]
        assert status==('Pre-PST-1' if i in r else 'PST-1-ON') and soma+branch==total and min(soma,branch)>=0
        raw[i]=branch,soma
    for phase,idx in enumerate([r,s]):
        obs,ex,n=expected(raw,idx)
        sites.append(dict(fish=fish,phase=phase,active=n,soma_only=obs,expected_soma_only=ex,branch_only=sum(raw[i][1]==0 and raw[i][0]>0 for i in idx),both_sites=sum(min(raw[i])>0 for i in idx)))
    mat=matrix(raw,r,s)
    outcomes=ways(mat,r,s)
    assert len(outcomes)==factorial(6)
    allq=list(permutations(s))
    for q,v in zip(allq,outcomes):
        pairings.append(dict(fish=fish,end_rows_in_start_order=' '.join(map(str,q)),**dict(zip(names,v))))
    for a,x in enumerate(names):
        vals=[v[a]for v in outcomes]
        summary.append(dict(fish=fish,criterion=x,low=min(vals),high=max(vals)))
        if x=='same':assert max(vals)==direct(raw,r,s)
    for i in r+s:
        b,u=raw[i]
        for delta in (-1,1):
            if min(b+delta,u-delta)<0: continue
            new={**raw,i:(b+delta,u-delta)}
            v=ways(matrix(new,r,s),r,s)
            sensitivity.append(dict(fish=fish,row=i,branch_delta=delta,min_dual_same=min(y[2]for y in v),max_dual_same=max(y[2]for y in v),min_same=min(y[1]for y in v),max_same=max(y[1]for y in v)))
    if fish!='C':continue
    focus=(40,42,43,44)
    def flags(pair):return tuple(i for i,j in zip(r,pair) if mat[i,j][0])
    for name,pair in [('I',(48,47,49,46,50,51)),('II',(48,50,49,51,46,47))]:
        assert set(pair)==set(s)and flags(pair)==focus
        for i,j in zip(r,pair):
            examples.append(dict(case=name,start=i,end=j,before_B=raw[i][0],before_S=raw[i][1],after_B=raw[j][0],after_S=raw[j][1],total_before=sum(raw[i]),total_after=sum(raw[j]),dual=mat[i,j][0],same=mat[i,j][1]))
        v=score(mat,tuple(zip(r,pair)))
        assert v[:4]==((4,4,4,4) if name=='I' else (4,0,0,2))
    for q,v in zip(allq,outcomes):
        if q[0]==48 and q[2]==49 and flags(q)==focus:
            witnesses.append(dict(end_rows=' '.join(map(str,q)),same=v[1],within_one_among_four=v[3]))
    for i,j in product(r,s):
        selected=[v for v,q in zip(outcomes,allq) if q[i-k]==j]
        restr.append(dict(start=i,end=j,possible=len(selected),min_dual_same=min(v[2] for v in selected),max_dual_same=max(v[2] for v in selected)))
def bounds(n):
    return tuple(sum(z[t]for z in summary if z['criterion']==n) for t in ('low','high'))
assert bounds('same')==(0,11)and bounds('dual_same')==(0,10)and bounds('dual_within_one')==(0,11)
assert len(sensitivity)==53
assert bounds('branch_only_to_soma_only')==(0,5)
print('Full overlap (18) only:',{k:bounds(k) for k in names})
print('C, fixed two links and same 4 initial cells showing dual changes',len(witnesses),min(v['same']for v in witnesses),max(v['same']for v in witnesses))
print('row 40:',[list(y.values())for y in restr if y['start']==40])
for j in range(2):
    print('Site labels by phase',j,[float(sum(y[key]for y in sites if y['phase']==j))for key in list(sites[0])[2:]])
for k in ['min_dual_same','max_dual_same','max_same','min_same']:
    print(k,sorted(set(v[k]-next(t['high' if k.startswith('max') else 'low']for t in summary if t['fish']==v['fish']and t['criterion']==k[4:])for v in sensitivity)))
for f,t in [('summary',summary),('examples',examples),('modes',sites),('edits',sensitivity),('pairs',pairings),('restricted',witnesses),('one_link_C',restr)]:write(f,t)
```
