## Supplementary Data 2 for "What do neuronal engulfment sites reveal about individual microglia in the developing brain?": README.md

# Table S7. Are the same cells retaining their totals?

To verify the example independently of the Python enumeration, run `lean --trust=0 -DwarningAsError=true continuidad/Celdas.lean` with Lean 4.19.0. The theorem uses the twelve count pairs in Fig. 3H–I, rows 39–44 and 46–51. Given those counts, knowing the initial cells with both strict changes does not identify how many of them kept their total. The proof does not test the biological validity of any link.

Input is the unchanged Fig. 3H–I source worksheet in fuentes, data 4 from [Möller et al. 2022](https://doi.org/10.7554/eLife.82094). The source data are [CC BY 4.0](https://creativecommons.org/licenses/by/4.0/). The following calculations and hypothetical assignments are our own. Run python -B continuidad/identidad.py at the root of a fresh extraction. The script rewrites the seven CSV files in this directory. Use verify_csv.py to compare them with the distributed hashes.

- pairs.csv enumerates 720 full pairings in each of three fish. Each assignment lists second-hour worksheet rows in the order of initial rows within fish. No mapping has an assigned probability.
- summary.csv gives the minimum and maximum for each separate question. "dual" requires fewer branch and more soma events, "same" requires unchanged total, "dual_same" requires both, and "dual_within_one" allows a difference of one event in either direction as a sensitivity analysis. "changed_by_two_or_more" concerns totals only. Check maximum equality independently by intersecting the two multisets of totals.
- examples.csv shows the two selected mappings. restricted.csv keeps rows 39 and 41 paired to 48 and 49, respectively, and requires exactly initial rows 40, 42, 43 and 44 to meet both count changes. This leaves 18 complete assignments. one_link_C.csv asks what follows if one candidate link is fixed, without conditioning on the other links. A verified 40–47 link would establish one instance of equal total with both changes, conditional on the original counts.
- edits.csv moves one event between branch and soma, preserving the row total. Each of the 53 different possible edits involves one fish. To combine bounds, replace only that fish’s bound in the three-fish sum.
- modes.csv gives observed site combinations and the expected number of active cells with soma events only if the S soma labels are exchangeable across the T events of a given fish and hour. For an active cell with n events, the probability that all are somatic is C(S,n)/C(T,n). The code checks the expectation by enumerating allocation vectors with their combinatorial weights. This reference ignores target availability, dependence and cell history. It is not a test of specialization.
