## Supplementary Data 2 for "What do neuronal engulfment sites reveal about individual microglia in the developing brain?": figura.py

```
"""Read the data table and render the two language versions. Matplotlib >=3.7."""
from pathlib import Path
import csv
import matplotlib as mpl
mpl.use('Agg')
import matplotlib.pyplot as plt
from matplotlib.lines import Line2D
D=Path(__file__).resolve().parent
mpl.rcParams.update({'font.family':'DejaVu Sans','pdf.fonttype':42,'svg.fonttype':'none','svg.hashsalt':'km203'})
r=list(csv.DictReader((D/'tracking_3G.csv').open(encoding='utf8')))
def change(i,how):
    return float(r[i][how+'_off_um_min'])-float(r[i]['pre_um_min'])
flip=[i for i in range(14) if change(i,'graph')*change(i,'order')<0]
assert flip==[0,3,4,5,7,11]
navy='#102d40'; teal='#006960'; amber='#a84818'; grey='#486072'; light='#dce6eb'
for lang in ['ES','EN']:
    def L(es,en):return es if lang=='ES' else en
    def num(n):return (f'{n:+.3f}'.replace('-','−')).replace('.',L(',','.'))
    fig=plt.figure(figsize=(11.1,8.6),facecolor='white')
    def txt(x,y,s,n=11,c=navy,w='normal',**kw):
        fig.text(x,y,s,va='center',fontsize=n,color=c,fontweight=w,**kw)
    txt(.054,.954,L('MICROGLÍA    /    MOVIMIENTO','MICROGLIA    /    MOVEMENT'),10,teal,'bold')
    txt(.947,.954,L('1 PEZ CEBRA     ·     14 TRAYECTORIAS','1 ZEBRAFISH     ·     14 TRACKS'),10,teal,'bold',ha='right')
    txt(.054,.899,L('El sentido del cambio depende de cómo se unen los registros','How records are linked can reverse the direction of change'),19,navy,'bold')
    txt(.054,.847,L('En seis de los 14 registros iniciales, el cambio de rapidez invierte su signo al pasar del orden de las filas','For six of the 14 initial records, the change in speed switches sign when recorded links replace list order.'),11.4,grey)
    txt(.054,.817,L('a los enlaces del archivo. Cuatro pasan de negativo a positivo y dos de positivo a negativo.','Four switch from negative to positive and two from positive to negative.'),11.4,grey)
    font=10.5
    ax=fig.add_axes([.146,.222,.516,.493])
    ax.set_xlim(-.64,1.03);ax.set_ylim(13.6,-.6)
    ax.set_xticks([-.5,0,.5,1],L(['−0,5','0','+0,5','+1,0'],['−0.5','0','+0.5','+1.0']))
    ax.set_yticks([])
    ax.tick_params(axis='x',length=0,labelsize=10,pad=7,colors=grey)
    ax.spines[:].set_visible(False)
    ax.axvline(0,color=navy,lw=1.15)
    for x in [-.5,.5,1]:ax.axvline(x,color=light,lw=.8)
    for i in range(14):
        yy=.222+.493*(13.6-i)/14.2
        a=change(i,'order');b=change(i,'graph')
        fig.add_artist(Line2D([.054,.947],[yy-.01725]*2,color=light,lw=.6,transform=fig.transFigure,zorder=-2))
        ax.plot([a,b],[i,i],lw=2.4,color=amber if i in flip else '#b7c6cd',solid_capstyle='round')
        ax.plot(a,i,'o',markersize=9,mfc='white',mec=navy,mew=1.5)
        ax.plot(b,i,'D',markersize=5.4,mfc=teal,mec='white',mew=.5)
        txt(.089,yy,str(i+1),10.2,navy,'bold',ha='center')
        for xx,v,col in [(.72,a,navy),(.81,b,teal)]:
            txt(xx,yy,num(v),10,col,'bold' if i in flip else 'normal',ha='center',family='DejaVu Sans Mono')
        txt(.917,yy,L('Cambia','Switch') if i in flip else L('Igual','Same'),9.2,amber if i in flip else grey,'bold' if i in flip else 'normal',ha='center')
    for x,label in [(.089,L('Registro','Record')),(.403,L('Rapidez final menos inicial (µm/min)','Final minus initial speed (µm/min)')),(.72,L('Orden','Order')),(.81,L('Enlaces','Links')),(.917,L('Signo','Sign'))]:
        txt(x,.736,label,10,navy,'bold',ha='center')
    for x,marker,col,lab in [(.063,'o',navy,L('Por orden en cada lista','List order within each phase')),(.397,'D',teal,L('Por enlaces de seguimiento','Archived tracking links'))]:
        fig.add_artist(Line2D([x],[.776],marker=marker,mec=col,mfc='white' if marker=='o' else col,mew=1.4,markersize=7,transform=fig.transFigure))
        txt(x+.015,.776,lab,10,col,'bold')
    txt(.054,.153,L('Las dos reconstrucciones conservan la mediana de rapidez de cada fase.','Both reconstructions preserve the median speed of each phase.'),11.8,navy,'bold')
    txt(.054,.116,L('Cada fila parte de una trayectoria inicial. A la izquierda de cero la rapidez final es menor. Los símbolos coinciden','Each row starts from one initial track. Left of zero means a lower final speed. Overlapping symbols indicate the'),9.9,grey)
    txt(.054,.093,L('cuando se obtiene el mismo cambio. Se comparan 30 min antes y 20 min después de la fase activa de 10 min.','same difference. The comparison uses 30 min before and 20 min after the 10 min activation period.'),9.9,grey)
    txt(.054,.067,L('Al comparar bloques de diez imágenes, cambian de signo entre dos y cinco registros según los bloques elegidos.','With ten frames per phase, two to five records switch sign depending on which blocks are compared.'),9.9,grey)
    txt(.054,.03,L('Fuente','Source')+'   Möller et al. (2022)  ·  10.7554/eLife.82094  ·  Fig. 3G  ·  S-BIAD564, KM203  ·  tracking_3G.csv',8.8,teal,'bold')
    fig.canvas.draw()
    for item in fig.texts:
        bbox=item.get_window_extent(fig.canvas.get_renderer())
        assert bbox.x0>0 and bbox.x1<fig.bbox.x1, item.get_text()
    for fmt in ('png','pdf','svg'):
        meta={'CreationDate':None} if fmt=='pdf' else ({'Date':None} if fmt=='svg' else {})
        fig.savefig(D/('KM203_'+lang+'.'+fmt),dpi=180,metadata=meta)
    plt.close(fig)
```
