## Supplementary Data 2 for "What do neuronal engulfment sites reveal about individual microglia in the developing brain?": anticipar.py

```
"""KM203, one fish. Retrospective fixed-rule comparison, all predictions at frame 39.
Python 3.10+, NumPy. No network, model fitting, imputation or temporal interpolation.
This script expects the parent directory of historia/ to be Supplementary Data 2.
From the COSMOS working tree, also accepts the archived source bundle in control_20261214.
"""
from __future__ import annotations
import argparse, csv, hashlib, io, json
from datetime import datetime
from itertools import product
from math import dist, sqrt
from pathlib import Path
from statistics import mean, median
from zipfile import ZipFile
import numpy as np

H=Path(__file__).resolve().parent
SOURCE=H.parent
def require(test,reason):
    if not test: raise ValueError(reason)

# Pinned input fingerprints, independent of the checksums in the final bundle.
PINS={
    'km203/Points0_Spot.npy':'2a109a5e8756f84f4d4681c39b2c462aa740afcb00632796133fc9dadb85e4dd',
    'km203/Points0_SpotTimeOffset.npy':'7a8e569da6eaa92e3feb780106416a86eec8ec91832d0d73325a508a691b98cf',
    'km203/Points0_Track0.npy':'9122e5e9fdd813c2cb1482cae5bade0b75c784742f5415300cc720ffb0881202',
    'km203/Points0_TrackObject0.npy':'63f1bc821697de510691ef009f6f7fb6ba022371b6fcbe8d387497341c5a07fb',
    'km203/Points0_TrackEdge0.npy':'21f8959514a6d50eba7cf9d79d8679f188394fc8deb20bc2a0c2355082d443bc',
    'km203/156.json':'f94471333ded680dcb9a7d64ef63dad4f53bf6cc29a59754e87a865725d46499',
    'km203/158.json':'3420e7c7eb33fd09a595ef9e85c8b636bac6060422c9f8ded509f571b1e5eaab',
    'km203/160.json':'83e68943032fa69ecb1ffb41e044c37d4cb211de0dd7919479e4423d54b9caea',
    'km203/161.json':'067b1fd1eb90b4ffa2c3601c4212dce73e9ebed7f3a516755888b1310853a58d',
    'tracking_3G.csv':'07ec0faabb5ba7ac22118030be68fd217753b53e7fbcb1bedbd7f314382dc89e',
    'segments_3G.csv':'eee624f2e716c85cdead06afc96cfb7889955d78487cbc2a84268ab8f0f8b814'}
def inputs():
    if (SOURCE/'km203').is_dir():
        data={k:(SOURCE/k).read_bytes() for k in PINS}
    else:
        with ZipFile(SOURCE.parent/'control_20261214/Microglia_autores.zip') as z:
            with ZipFile(io.BytesIO(z.read('Supplementary_Data_2.zip'))) as source:
                data={k:source.read(k) for k in PINS}
    for k,blob in data.items():
        if k.endswith('.csv'):blob=blob.replace(b'\r\n',b'\n')
        require(hashlib.sha256(blob).hexdigest()==PINS[k],k)
    return data
data=inputs()
def array(k):return np.load(io.BytesIO(data['km203/Points0_'+k+'.npy']),allow_pickle=False)
def csv_rows(k):return list(csv.DictReader(io.StringIO(data[k].decode('utf-8'))))
def clock(k):
    d=json.loads(data[f'km203/{k}.json'])
    return [datetime.fromisoformat(d['time'][f'TimePoint{i+1}']) for i in range(d['frames'])]
def differences(v):return [(b-a).total_seconds() for a,b in zip(v,v[1:])]
series=[clock(j) for j in (160,156,158)]
full=clock(161)
require([len(v) for v in series+[full]]==[30,10,20,80],'clock sizes')
phase=sum(series,[])
dt= differences(phase);full_dt=differences(full)
require([dt[j]for j in [29,39,49]]==[77.969,87.405,.01],'phase boundaries')
require([i for i,x in enumerate(full_dt)if x<1]==[29,39,49,59,69],'joined boundaries')
require(all(dt[i]==full_dt[i] and 58<dt[i]<62 for i in range(59) if i not in (29,39,49)),'intervals')
labels=['pre1','pre2','pre3','on','off1','off2']
timing=[]
for j,name in enumerate(labels):
    b=10*j;end=b+9
    timing.append(dict(window=name,first_frame0=b,last_frame0=end,within_steps=9,
                       elapsed_s=round(sum(dt[b:end]),3),shortest_s=min(dt[b:end]),
                       longest_s=max(dt[b:end]),preceding_gap_phase_s=dt[b-1] if b else '',
                       preceding_gap_assembled_s=full_dt[b-1] if b else '',
                       zero_steps=0))

# The prediction inputs below use coordinates only through ON, not future track length.
# Sequential, unique nearest neighbours are checked in both directions. All spots at
# each adjacent frame are competitors, including those outside the 14 initial tracks.
spots=array('Spot'); frame=[];owner={}
for i,lo,hi in array('SpotTimeOffset'):
    require(i==len(frame),'offset')
    points={}
    for oid,x,y,z,_ in spots[lo:hi]:
        oid=int(oid);p=(float(x),float(y),float(z))
        require(oid not in owner and p not in points.values(),'duplicate ID or time-coordinate')
        points[oid]=p;owner[oid]=(int(i),p)
    frame.append(points)
require(len(owner)==len(spots)==1137 and len(frame[0])==14,'spot count')

def nearest(x,options):
    s=sorted((dist(x,b),key) for key,b in options.items())
    require(s[0][0]<s[1][0],'ambiguous step')
    return s[0][1]
def extend(paths,end):
    for t in range(len(paths[0]),end+1):
        for p in paths:
            src=p[-1]
            dst=nearest(frame[t-1][src],frame[t])
            require(nearest(frame[t][dst],frame[t-1])==src,'non-reciprocal step')
            p.append(dst)
        require(len({p[-1]for p in paths})==len(paths),'non-unique assignment')

def coords(paths):return np.array([[frame[j][pt] for j,pt in enumerate(path)]for path in paths],dtype=float)
def features(xyz,mode='step'):
    # Nine displacements from ten frames. No boundary-crossing step.
    out=[]
    for a in range(0,xyz.shape[1],10):
        step=np.diff(xyz[:,a:a+10,:],axis=1)
        if mode=='relative':step=step-np.median(step,axis=0)
        lengths=np.linalg.norm(step,axis=2)
        out.append(lengths.sum(axis=1)/(sum(dt[a:a+9])/60 if mode=='minute' else 9))
    return np.array(out)
def forecast(history):
    prior=history[2];current=history[3]
    common=median(prior)
    others=np.array([median(np.delete(prior,i)) for i in range(len(prior))])
    return dict(on_only=current,half_on=current/2,on_median=np.full(len(prior),median(current)),
                half_common=(current+common)/2,half_other=(current+others)/2,
                half_own=(current+prior)/2,pre_only=prior,
                pre_median=np.full(len(prior),common),extend_change=np.maximum(2*current-prior,0))
paths=[[k]for k in sorted(frame[0])]
extend(paths,39)
initial=coords(paths)
H0=features(initial)
pred=forecast(H0)
# Only after fixing the forecasts, continue the same 14 paths.
extend(paths,59)
xyz=coords(paths)
require(np.array_equal(xyz[:,:40,:],initial),'history changed')
W=features(xyz)
require(np.array_equal(W[:4],H0),'window changed')
# Retrospective provenance audit against stored IDs and worksheet rows.
members=array('TrackObject0')['ID_Object'];edges=array('TrackEdge0')
stored={}
for tid,start,end,first,last in array('Track0'):
    seq=sorted(map(int,members[start:end]),key=lambda u:owner[u][0])
    require(len({owner[u][0]for u in seq})==len(seq),'two records per frame')
    require({tuple(sorted((int(a),int(b)))) for a,b in edges[first:last]}==
            {tuple(sorted(pair))for pair in zip(seq,seq[1:])},'stored links')
    if owner[seq[0]][0]==0:stored[seq[0]]=(int(tid),seq)
require(len(stored)==14,'initial cohort')
for path in paths:require(path==stored[path[0]][1][:60],'stored trajectory discrepancy')
IDs=[stored[path[0]][0]for path in paths]
reference={int(r['track']):r for r in csv_rows('tracking_3G.csv')}
require(set(IDs)==set(reference),'worksheet crosswalk')
records=csv_rows('segments_3G.csv');require(len(records)==42,'segment count')
for row in records:
    i=IDs.index(int(row['track']));a,b=int(row['start0']),int(row['end0'])
    L=sum(dist(x,y)for x,y in zip(xyz[i,a:b],xyz[i,a+1:b+1]))
    require(abs(L-float(row['length_um']))<5e-5,'length')
    require((a,b) in [(0,29),(30,39),(40,59)],'worksheet interval')
for k in range(6):
    nzero=(np.linalg.norm(np.diff(xyz[:,10*k:10*k+10],axis=1),axis=2)==0).sum()
    timing[k]['zero_steps']=int(nzero)
require([z['zero_steps']for z in timing]==[2,3,5,0,0,1],'stationary successive positions')
require(len({tuple(u) for u in xyz.reshape(-1,3)})==826,'repeated positions')

def scalar(x):return round(float(x),10)
def ave(x):return scalar(mean(map(float,x)))
def mae(a,b):return ave(abs(a-b))
def med(x):return scalar(median(x))
def scores(p,y):
    res=p-y
    return dict(mae=ave(abs(res)),median_ae=med(abs(res)),rmse=scalar(sqrt(mean(res**2))),
                mean_signed_error=ave(res),over=int(sum(res>0)),under=int(sum(res<0)))
profiles=[];support=[];individual=[];sensitivity=[];weights=[];omitted=[]
for i,tid in enumerate(IDs):
    r=reference[tid]
    profiles.append(dict(pre_index=r['pre_index'],track=tid,pre_row=r['pre_row'],on_row=r['graph_on_row'],
                         off_row=r['graph_off_row'],**{name:scalar(X[i])for name,X in zip(labels,W)}))
for jj in [4,5]:
    y=W[jj];tag=labels[jj]
    err={k:abs(v-y)for k,v in pred.items()}
    for name,v in pred.items():
        support.append(dict(target=tag,rule=name,n=len(y),**scores(v,y),
                       own_lower=int(sum(err['half_own']<err[name])),own_higher=int(sum(err['half_own']>err[name]))))
    for i,tid in enumerate(IDs):
        individual.append(dict(pre_index=reference[tid]['pre_index'],track=tid,target=tag,observed=scalar(y[i]),
                         **{k:scalar(v[i])for k,v in pred.items()},
                         **{'abs_'+k:scalar(v[i])for k,v in err.items()},
                         own_minus_common=scalar(err['half_own'][i]-err['half_common'][i]),
                         own_minus_half_on=scalar(err['half_own'][i]-err['half_on'][i])))
        tmp=forecast(np.delete(H0,i,axis=1));out=np.delete(y,i)
        omitted.append(dict(target=tag,omitted_index=reference[tid]['pre_index'],track=tid,
                            own_minus_common=ave(abs(tmp['half_own']-out)-abs(tmp['half_common']-out)),
                            own_minus_half_on=ave(abs(tmp['half_own']-out)-abs(tmp['half_on']-out))))
    for j,w in product([0,1,2],[0,.25,.5,.75,1]):
        p=W[j];x=W[3]
        # Average over all 14! permutations of the PRE assignment by linearity.
        own=(1-w)*x+w*p;common=(1-w)*x+w*median(p)
        uniform=((1-w)*x[:,None]+w*p[None,:])
        weights.append(dict(target=tag,prior=labels[j],pre_weight=w,own=mae(y,own),common=mae(y,common),
                         shrink_only=mae(y,(1-w)*x),permuted_expected=ave(abs(y[:,None]-uniform).ravel()),
                         own_lower_than_common=int(sum(abs(own-y)<abs(common-y)))))
    keep=(np.linalg.norm(np.diff(initial[:,20:30,:],axis=1),axis=2)>0).all(axis=1)
    require(sum(keep)==10,'repeat filter')
    for name,V,unit in [('all',W,'um/step'),('positive_pre3_steps',W[:,keep],'um/step'),
                         ('per_minute',features(xyz,'minute'),'um/min'),
                         ('subtract_median_vector',features(xyz,'relative'),'um/step')]:
        for rule,estimate in forecast(V[:4]).items():
            sensitivity.append(dict(target=tag,mode=name,rule=rule,n=len(estimate),unit=unit,**scores(estimate,V[jj])))
for tag in ('off1','off2'):
    row={s['rule']:s for s in support if s['target']==tag}
    print(tag,'MAE', {k:round(v['mae'],6) for k,v in row.items()})
    for comp in ('common','half_on'):
        delta=[r['own_minus_'+comp]for r in omitted if r['target']==tag]
        print('drop one vs', comp, min(delta),max(delta))
require([r['own_lower']for r in support if r['rule']=='half_common']==[8,8],'wins over common')
require([r['own_lower']for r in support if r['rule']=='half_on']==[6,2],'wins over half ON')
require([round(r['mae'],5) for r in support if r['rule']=='half_own']==[.46705,.66013],'own')

def encode(rows):
    out=io.StringIO(newline='')
    writer=csv.DictWriter(out,fieldnames=list(rows[0]),lineterminator='\n')
    writer.writeheader();writer.writerows(rows)
    return out.getvalue().encode('utf8')
parser=argparse.ArgumentParser()
parser.add_argument('--write',type=Path,help='write to a new directory instead of checking expected CSVs')
args=parser.parse_args()
if args.write:args.write.mkdir(exist_ok=False)
for name,values in [('times',timing),('windows',profiles),('predictions',individual),('comparison',support),
                    ('by_weight',weights),('sensitivity',sensitivity),('leave_one_out',omitted)]:
    tab=encode(values);label=name+'.csv'
    if args.write:(args.write/label).write_bytes(tab)
    else:require(tab==(H/'expected'/label).read_bytes().replace(b'\r\n',b'\n'),'CSV differs '+name)
    print(('Wrote' if args.write else 'Verified'),label,len(values))
```
