## Supplementary Data 2 for "What do neuronal engulfment sites reveal about individual microglia in the developing brain?": README.md

# Does a track’s own movement history help anticipate its next block?

**KM203 · 14 microglial tracks, one zebrafish · exploratory analysis, 14 December 2026**

At the end of the activation block, we asked whether preceding movement helped anticipate the next recorded block after deactivation. Carrying forward the high activation value generally overestimated subsequent movement. The apparent gain from adding history depended on which rule we compared it with.

## Data and timing

The inputs come from [Möller and colleagues, Figure 3F–G](https://elifesciences.org/articles/82094#fig3), the [source worksheet](https://cdn.elifesciences.org/articles/82094/elife-82094-fig3-data3-v1.xlsx) and the KM203 series in [BioImage Archive S-BIAD564](https://www.ebi.ac.uk/biostudies/bioimages/studies/S-BIAD564). See the parent README and inventario203.json for extraction, attribution and terms of reuse. The calculations here are an exploratory secondary analysis. These movement observations come from a different series than the engulfment counts.

The 14 spots visible in frame 0 form the comparison set. At each new frame we linked a spot to its unique nearest neighbour and checked the reverse assignment, allowing all recorded spots to compete. We computed forecasts using only frames 0–39. All 14 paths continued through both subsequent blocks. A separate audit confirmed that all 826 transitions through frame 59 agreed with the stored graph, and that all 42 segment lengths agreed with the worksheet within 0.00005 µm. The input coordinates were already recorded in the archive. Tracking accuracy and absence of retrospective processing of those coordinates have not been independently verified.

Each window comprises ten frames and nine internal three-dimensional Euclidean step lengths. We use the mean of the nine lengths in µm per step. Frame indices start at zero. The nearest PRE block is 20–29, ON is 30–39, OFF1 is 40–49 and OFF2 is 50–59. Both OFF blocks are assessed from the same origin at frame 39. OFF1 is the immediate target. OFF2 is a later sensitivity check. No interpolation, cross-boundary displacement or data from frames 60–79 enter these estimates.

The joined clock has 0.010 s gaps after frames 29, 39 and 49. The component files show 77.969 s, 87.405 s and 0.010 s respectively. Within the four windows above, recorded spans are 539.889, 539.494, 539.216 and 538.733 s. The horizon is defined by block order. The true elapsed time across every boundary remains uncertain. There are no duplicate time–position keys. Five of 126 PRE3 steps have identical consecutive coordinates across two frames in four tracks. ON and OFF1 have none, and OFF2 has one. We retained zero steps. They may reflect measurement limits.

## Main comparison

Let X be a track’s ON mean, P its preceding PRE3 mean and M the median PRE3 mean across the 14 tracks available at the forecast origin. The following entries are mean absolute errors in µm per step. Each track has equal weight. All rules are fixed and have no parameters learned from OFF. The original study, the phase sequence and earlier analyses of these same records were known. The comparison is exploratory and provides no independent validation.

| Fixed rule | OFF1 | OFF2 |
|---|---:|---:|
| Carry X forward | 0.907 | 1.256 |
| Continue the last block change, max(0, 2X − P) | 2.110 | 2.463 |
| X/2, simple attenuation without PRE | 0.447 | 0.412 |
| (X + M)/2 | 0.470 | 0.647 |
| (X + P)/2 | 0.467 | 0.660 |
| P alone | 0.484 | 0.237 |

The half-weight comparison between a common and an individual PRE value was chosen before computing these errors, after earlier inspection of the same records. X/2 was added after seeing the first errors to ask whether attenuation alone could explain the apparent improvement. It is a stress test, not an estimated biological decay law. No weight was chosen by minimizing error. The change extrapolation refers to adjacent blocks, with no assumption that their clock spacing is equal.

For OFF1, X alone overestimated 13 of 14 outcomes. The individual midpoint beat X in 13 tracks, the common midpoint in eight, and X/2 in six. Compared with the common midpoint, it improved absolute error by 0.243 µm per step for initial record 14 and worsened it by 0.335 for record 8. Averaging over all tracks, the individual-minus-common error difference was −0.00271. On omission of one track and recomputation of the median, it ranged from −0.02826 to +0.01645. For OFF2 the mean difference changed to +0.01327. Using the individual midpoint improved median absolute error for OFF1 (0.385 vs 0.523) but increased root mean squared error (0.585 vs 0.566). Comparing with X/2, the mean signed errors of the individual midpoint and X/2 were +0.300 and −0.091 respectively. These summary errors describe a single recording and cannot establish calibration in other animals.

Removing each focal track from the common median gave an OFF1 mean absolute error of 0.470. A uniform permutation of the PRE assignments, retaining ON and OFF links, gives an expected error of 0.496 for the midpoint rule. We calculated this expectation over 14 × 14 possible pairings by linearity, without assuming independence of tracks. This benchmark retains the distribution of PRE values and changes their assignment. It cannot determine whether such assignments were biologically exchangeable.

At equal weights, using PRE1 (frames 0–9), PRE2 (10–19) or PRE3 (20–29) gave OFF1 errors of 0.473, 0.520 and 0.467 for individual history versus 0.476, 0.465 and 0.470 for common history. For the nearest PRE block, the descriptive ordering of X/2, individual midpoint and common midpoint persisted after excluding the four tracks with zero PRE steps, measuring within-window path length per minute, or subtracting each frame pair’s componentwise median displacement vector. The last transformation could remove coordinated motion as well as image drift. Its output is a different movement measure.

**Interpretation.** A large improvement over persistence does not show that using the cell’s own pre-activation movement is necessary. In this recording even simple attenuation reduced error. The individual and common history rules exchanged order across windows and error metrics. The study cannot establish whether the cell uses memory, whether movement compensation occurs, or whether movement predicts engulfment. A future comparison would need intact sequences from independent fish with defined phase timing, an untouched test set and a predefined error criterion.

## Reproduction

Extract Supplementary Data 2. Run `python -B historia/anticipar.py` from its root using Python 3.10+ and NumPy. The script checks the input hashes and compares the seven generated CSVs with the archived results after line-ending normalization. To write a separate copy, add `--write NEW_DIRECTORY`. Inputs are indexed by the parent files tracking_3G.csv and segments_3G.csv. The tables in expected/ preserve initial worksheet order identifiers (pre_index), recorded track identifiers and unrounded calculations displayed to ten decimal places.

- times.csv gives boundary gaps, elapsed times and zero steps.
- windows.csv gives all six observed means per track.
- predictions.csv lists rule outputs and absolute errors per track. Negative own_minus_common or own_minus_half_on favours the individual midpoint.
- comparison.csv summarizes error and signed bias (estimate minus observation). own_lower and own_higher compare the individual midpoint’s absolute error with the indicated row.
- by_weight.csv reports all three PRE choices and five fixed PRE weights. For weight w, own uses (1−w)X + wP, common uses (1−w)X + wM and shrink_only uses (1−w)X. permuted_expected is the expected absolute error averaged over all permutations of P.
- sensitivity.csv repeats forecasts using alternate scales, frames of reference and a PRE-only inclusion filter.
- leave_one_out.csv reports sensitivity to deleting each track, with medians recalculated. Deletion assesses influence within the fish. It cannot estimate transportability across fish.
