## Supplementary Data 2 for "What do neuronal engulfment sites reveal about individual microglia in the developing brain?": contraste.py

```
"""Observed and hypothetical quantities kept separate. Python 3.10+, openpyxl."""
from pathlib import Path
from itertools import combinations, permutations, product
import csv,hashlib,openpyxl
from fractions import Fraction as F
p=Path(__file__).resolve().parent
source=p.parent/'fuentes'/'elife-82094-fig3-data4-v1.xlsx'
assert __debug__ and hashlib.sha256(source.read_bytes()).hexdigest()=='8c00402f5f349c387e54cf7078fca2046d0c02fbbd1e97130650e3cd3a1b5d84'
ws=openpyxl.load_workbook(source,data_only=True).active
def save(name,rows):
    with (p/name).open('w',encoding='utf-8',newline='') as f:
        w=csv.DictWriter(f,fieldnames=rows[0],lineterminator='\n')
        w.writeheader();w.writerows(rows)
def ratio(b,s,u,v):return F(v*b,u*s) if u*s else None
def total(ix):return tuple(sum(cell[i][h] for i in ix) for h in (0,1))
def assess(links):
    up=both=paired=0
    for a,b in links:
        x,y=cell[a];r,s=cell[b]
        if (x+y)*(r+s)>0:
            paired+=1
            up+=int(s*(x+y)>y*(r+s))
        both+=int(x>r and s>y)
    assert both<=up<=paired
    return up,both,paired
cell={}; examples=[];bounds=[];pairs={};checks=[]
for animal,start,den in zip('ABC',[53,25,39],[(28,6,14,20),(28,26,2,52),(36,10,18,28)]):
    first=list(range(start,start+6));last=list(range(start+7,start+13))
    for k in first+last:
        s,b,t=[ws.cell(k,j).value for j in (4,5,6)]
        assert b+s==t and min(s,b)>=0
        assert ws.cell(k,2).value==('Pre-PST-1' if k in first else 'PST-1-ON')
        cell[k]=(b,s)
    b,s=total(first);u,v=total(last)
    z=(b,s,u,v)
    assert u<b and v>s
    t=den[0]+den[1];assert den[2]+den[3]==t and t%2==0
    for kind,attempts in [('fixed_fractions',den),('fixed_attempts',(t//2,)*4)]:
        assert all(0<n<=d for n,d in zip(z,attempts))
        rb,rs,ru,rv=[F(n,d) for n,d in zip(z,attempts)]
        assert ((rb==ru and rs==rv) if kind=='fixed_fractions' else (rb>ru and rs<rv))
        assert ratio(*z)==ratio(*attempts)*ratio(rb,rs,ru,rv)
        for j,phase in enumerate(['before','during']):
            i=2*j
            examples.append(dict(fish=animal,case=kind,phase=phase,recorded_branch=z[i],recorded_soma=z[i+1],
                synthetic_branch=attempts[i],synthetic_soma=attempts[i+1],synthetic_total=t,
                hypothetical_branch_fraction=F(z[i],attempts[i]),hypothetical_soma_fraction=F(z[i+1],attempts[i+1])))
    for mode in ['unchanged','one_site_change','one_count_change']:
        changes=[z]
        if mode=='one_site_change':
            for phase,g in product([0,2],[-1,1]):
                h=list(z);h[phase]+=g;h[phase+1]-=g
                if min(h)>=0:changes.append(tuple(h))
        if mode=='one_count_change':
            for ix,g in product(range(4),[-1,1]):
                h=list(z);h[ix]+=g
                if min(h)>=0:changes.append(tuple(h))
        assert all(r<a and w>l and w*a>r*l for a,l,r,w in changes)
        ratios=[ratio(*c) for c in changes]
        vals=[x for x in ratios if x is not None]
        bounds.append(dict(fish=animal,mode=mode,original_total_1=b+s,original_total_2=u+v,
                 change=F(u+v-b-s,b+s),min_factor=min(vals),max_finite_factor=max(vals),
                 undefined_if_zero=ratios.count(None),configurations=len(changes)))
    for m in range(7):
        result=[]
        for left,right in product(combinations(first,m),permutations(last,m)):
            links=list(zip(left,right));result.append((*assess(links),' '.join(f'{l}-{r}' for l,r in links)))
        pairs[animal,m]=min(result)
        checks.append(dict(animal=animal,common=m,n=len(result),min_share_up=min(result)[0],max_share_up=max(result)[0],
                           min_double=min(x[1] for x in result),max_double=max(x[1] for x in result)))
out=[]
for m in range(19):
    opts=[]
    for i,j,k in product(range(7),repeat=3):
        if i+j+k!=m:continue
        v=[pairs[a,n] for a,n in zip('ABC',(i,j,k))]
        opts.append((sum(r[0] for r in v),sum(r[1] for r in v),sum(r[2] for r in v),[r[3] for r in v]))
    rate,both,n,links=min(opts)
    assert rate==max(0,m-5)
    out.append(dict(n_shared=m,min_rise_soma_share=rate,also_double_in_this_example=both,
             evaluable_in_this_example=n,A=links[0],B=links[1],C=links[2]))
assert (out[13]['min_rise_soma_share'],out[13]['also_double_in_this_example'])==(8,0)
assert sum(r['n'] for r in checks)==39981
save('constructed.csv',examples);save('sensitivity.csv',bounds)
save('share_limits.csv',out);save('per_fish.csv',checks)
print('3 pairs of observationally indistinguishable scenarios; 19 partial-overlap bounds')
print(out[13],[(r['fish'],r['mode'],str(r['min_factor'])) for r in bounds])
```
