## Supplementary Data 2 for "What do neuronal engulfment sites reveal about individual microglia in the developing brain?": grafica.py

```
"""Generate the supplemental chart from minima across partial matchings.
Python 3.10.20, matplotlib 3.10.8. No interpolation or smoothing.
"""
import csv
from itertools import product
from pathlib import Path
import matplotlib
matplotlib.use('Agg')
import matplotlib.pyplot as plt
from matplotlib import rcParams
rcParams.update({'font.family':['Arial','DejaVu Sans'],'font.size':11,'pdf.fonttype':42,'svg.fonttype':'none'})
home=Path(__file__).resolve().parent
def load(name):
    with open(home/name,encoding='utf8') as f:return list(csv.DictReader(f))
per={(r['animal'],int(r['common'])):r for r in load('per_fish.csv')}
def limits(k):
    best=[100]*19
    for i in product(range(7),repeat=3):
        best[sum(i)]=min(best[sum(i)],sum(int(per[a,n][k]) for a,n in zip('ABC',i)))
    return best
first=limits('min_share_up');second=limits('min_double')
assert first==[int(r['min_rise_soma_share']) for r in load('share_limits.csv')]
assert second==[max(0,m-13)for m in range(19)] and first[13]==8
navy='#163448';green='#007369';red='#a64016';slate='#456072'
for lang in ('ES','EN'):
    def s(a,b):return a if lang=='ES' else b
    fig=plt.figure(figsize=(8.15,5.4),facecolor='white')
    ax=fig.add_axes([.076,.154,.89,.673])
    ax.set_xlim(-.6,18.9);ax.set_ylim(-1.1,14)
    for sp in ax.spines.values():sp.set_visible(False)
    for level in (0,2,5,8,10,13):
        ax.axhline(level,color='#d7e2e7' if level else '#93aab5',lw=.75,zorder=0)
    ax.axvspan(12.54,13.46,color='#e5edef',lw=0,zorder=-1)
    ax.set_yticks([0,2,5,8,10,13])
    ax.set_xticks(list(range(19)))
    ax.tick_params(axis='both',length=0,labelcolor=slate,labelsize=10)
    a=ax.get_xticklabels()[13];a.set_weight('bold');a.set_color(navy);a.set_size(12)
    ax.set_xlabel(s('Células presentes en ambas horas, de 18 posibles','Cells present in both hours, out of 18 possible'),color=navy,labelpad=9,weight='bold')
    ax.scatter(range(19),second,marker='s',s=80,facecolor='white',edgecolor=red,lw=1.55,zorder=3)
    ax.scatter(range(19),first,s=31,color=green,edgecolor='white',lw=.6,zorder=4)
    for vals,c in [(first,green),(second,red)]:
        for m in [13,18]:
            v=vals[m]
            ax.text(m+.36,v,str(v),va='center',ha='left',color=c,weight='bold',fontsize=12,zorder=6)
    from matplotlib.patches import Rectangle
    ax.add_patch(Rectangle((-.58,7.18),9.42,5.55,facecolor='white',edgecolor='#d7e2e7',lw=0.75,zorder=1))
    ax.text(.28,11.45,s('Aumenta la proporción en el soma','Higher share at the soma'),color=green,fontsize=12,weight='bold')
    ax.text(.28,10.52,s('Entre todas las captaciones de la célula','Among all engulfments in the cell'),color=slate,fontsize=10.5)
    ax.text(.28,8.89,s('Cambian los dos recuentos','Both counts change'),color=red,fontsize=12,weight='bold')
    ax.text(.28,7.93,s('Menos en ramas y más en soma','Fewer at branches, more at the soma'),color=slate,fontsize=10.5)
    ax.scatter(-.11,11.7,s=33,color=green,edgecolor='white',lw=.6)
    ax.scatter(-.11,9.14,marker='s',s=58,facecolor='white',edgecolor=red,lw=1.5)
    fig.text(.038,.944,s('Mínimo de células que cumplen cada criterio','Minimum number of cells meeting each criterion'),color=navy,weight='bold',fontsize=15)
    fig.text(.038,.879,s('Cada columna supone un número de células comunes. El valor real es desconocido.','Each column assumes a number of shared cells. The actual number is unknown.'),color=slate,fontsize=11)
    for suffix,dpi in [('png',320),('pdf',320)]:
        fig.savefig(home/('S1_'+lang+'.'+suffix),dpi=dpi,metadata={'Creator':'COSMOS'} if suffix=='pdf' else None)
    plt.close(fig)
```
