## Supplementary Data 2 for "What do neuronal engulfment sites reveal about individual microglia in the developing brain?": robustez.py

```
"""Independent binary matching check. No proposed links, Python 3.10+, openpyxl."""
from pathlib import Path
from itertools import product
from functools import lru_cache
import csv,openpyxl,hashlib
here=Path(__file__).resolve().parent
f=here.parent/'fuentes/elife-82094-fig3-data4-v1.xlsx'
assert __debug__ and hashlib.sha256(f.read_bytes()).hexdigest()=='8c00402f5f349c387e54cf7078fca2046d0c02fbbd1e97130650e3cd3a1b5d84'
w=openpyxl.load_workbook(f,data_only=True).active
def read(k):
    soma,branch,all_events=[w.cell(k,j).value for j in (4,5,6)]
    assert branch+soma==all_events
    return (branch,soma)
def maximum_avoiding(pair,criterion):
    before,after=pair[:6],pair[6:]
    def allowed(i,j):
        a,b=before[i];c,d=after[j]
        if criterion=='joint':return not(c<a and d>b)
        return (a+b)*(c+d)==0 or d*(a+b)<=b*(c+d)
    @lru_cache(None)
    def match(i,mask):
        if i==6:return 0
        best=match(i+1,mask)
        for j in range(6):
            if (1<<j)&mask==0 and allowed(i,j):
                best=max(best,1+match(i+1,mask|(1<<j)))
        return best
    return match(0,0)
groups={x:[i for i in range(k,k+13) if i!=k+6] for x,k in zip('ABC',[53,25,39])}
original={i:read(i) for ix in groups.values() for i in ix}
def scenarios():
    yield ('original',0,'none',original)
    for fish,idx in groups.items():
        for i in idx:
            b,s=original[i]
            for label,x,y in [('branch_to_soma',b-1,s+1),('soma_to_branch',b+1,s-1)]:
                if min(x,y)>=0:yield fish,i,label,{**original,i:(x,y)}
observed=[]
for a,i,action,cell in scenarios():
    out=dict(fish=a,row=i,edit=action)
    for rule in ['share','joint']:
        v=[maximum_avoiding(tuple(cell[k] for k in ix),rule)for ix in groups.values()]
        for x,no in zip('ABC',v):out[rule+'_avoid_'+x]=no
        for m in [13,18]:out[rule+'_min_'+str(m)]=max(0,m-sum(v))
    observed.append(out)
print(observed[0])
assert observed[0]['share_min_13']==8 and observed[0]['joint_min_18']==5
with (here/'one_reclassification.csv').open('w',encoding='utf-8',newline='') as h:
    cw=csv.DictWriter(h,fieldnames=list(observed[0]),lineterminator='\n')
    cw.writeheader();cw.writerows(observed)
from collections import Counter
print(len(observed)-1,Counter((r['share_min_13'],r['joint_min_13'],r['joint_min_18']) for r in observed[1:]))
```
