## Supplementary Data 2 for "What do neuronal engulfment sites reveal about individual microglia in the developing brain?": S1_EN.pdf

### Minimum number of cells meeting each criterion

Each column assumes a number of shared cells. The actual number is unknown.

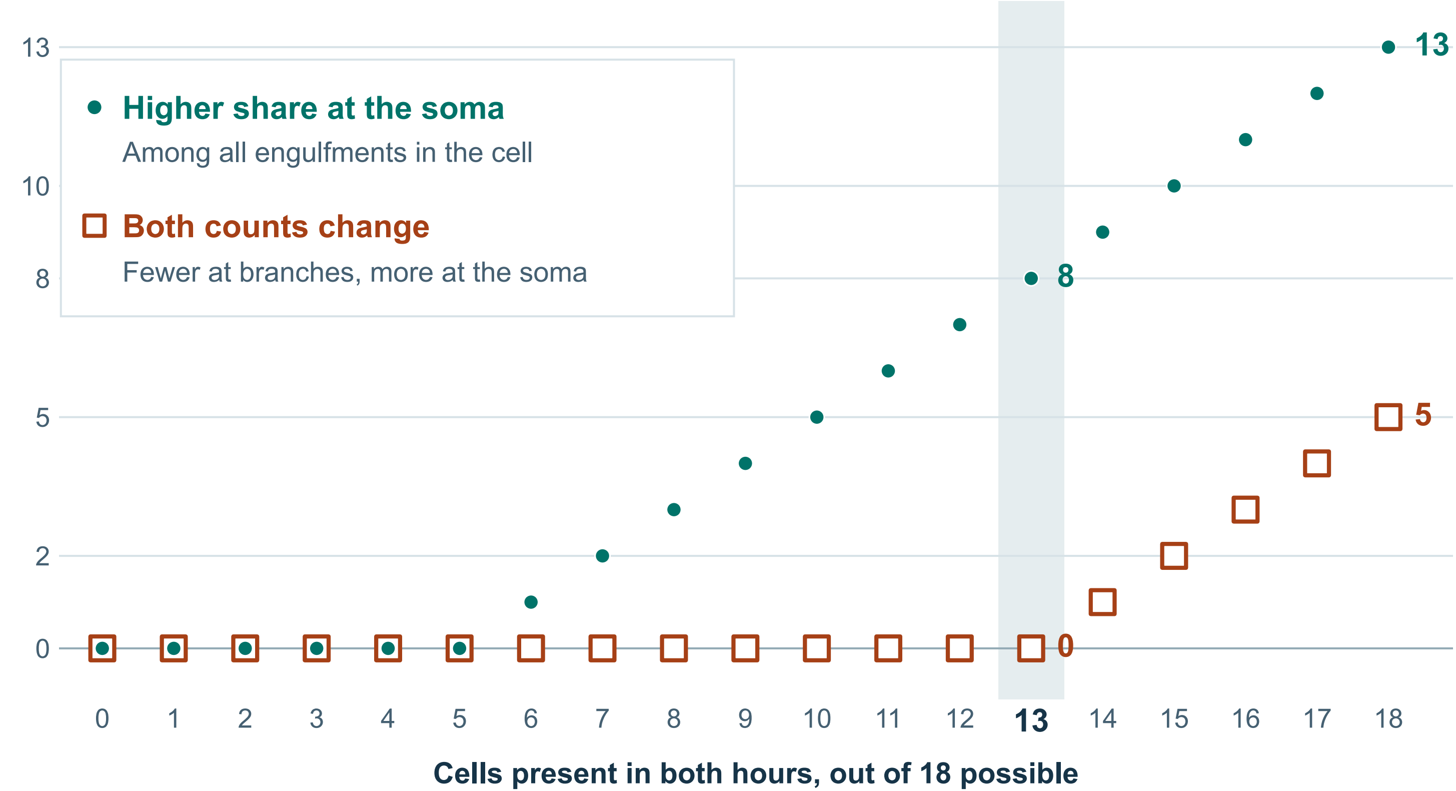
