## Supplementary Data 2 for "What do neuronal engulfment sites reveal about individual microglia in the developing brain?": S1_ES.pdf

### Mínimo de células que cumplen cada criterio

Cada columna supone un número de células comunes. El valor real es desconocido.

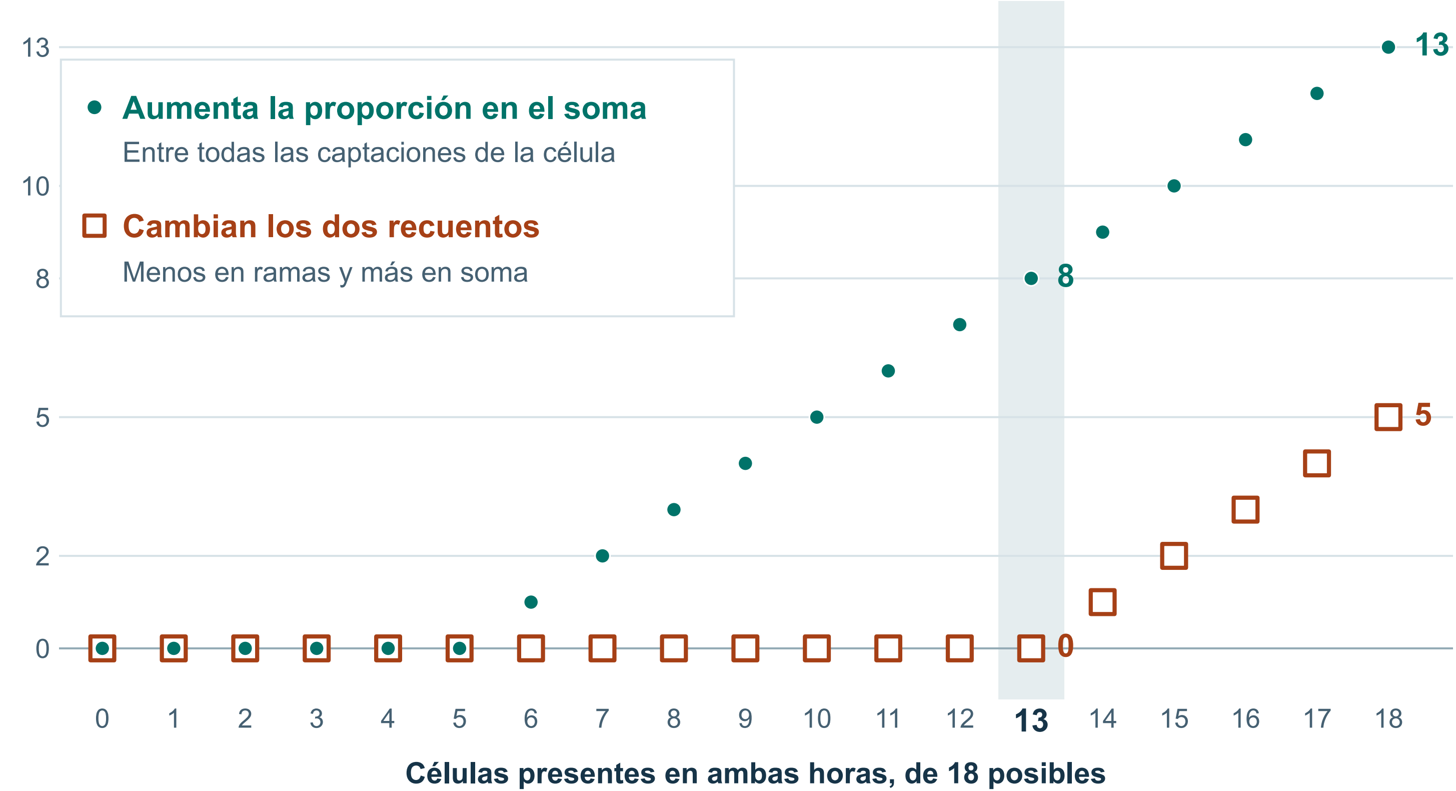
