## Supplementary Data 2 for "What do neuronal engulfment sites reveal about individual microglia in the developing brain?": KM203_EN.pdf

### How records are linked can reverse the direction of change

For six of the 14 initial records, the change in speed switches sign when recorded links replace list order. Four switch from negative to positive and two from positive to negative.

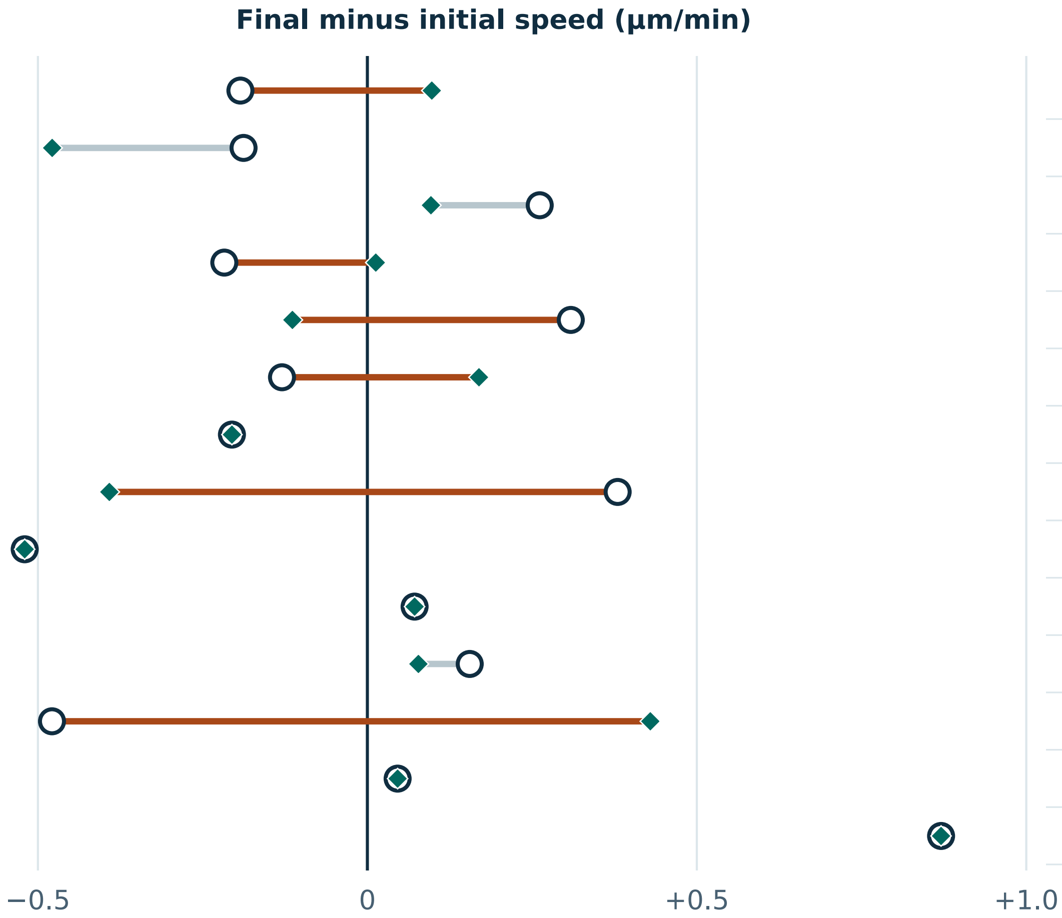



| Record | Order | Links | Sign |
| --- | --- | --- | --- |
| **1** | **−0.193** | **+0.098** | **Switch** |
| **2** | −0.188 | −0.478 | Same |
| **3** | +0.262 | +0.096 | Same |
| **4** | **−0.217** | **+0.013** | **Switch** |
| **5** | **+0.309** | **−0.114** | **Switch** |
| **6** | **−0.130** | **+0.169** | **Switch** |
| **7** | −0.206 | −0.206 | Same |
| **8** | **+0.380** | **−0.392** | **Switch** |
| **9** | −0.520 | −0.520 | Same |
| **10** | +0.072 | +0.072 | Same |
| **11** | +0.155 | +0.077 | Same |
| **12** | **−0.479** | **+0.429** | **Switch** |
| **13** | +0.046 | +0.046 | Same |
| **14** | +0.871 | +0.871 | Same |

#### Both reconstructions preserve the median speed of each phase.

Each row starts from one initial track. Left of zero means a lower final speed. Overlapping symbols indicate the same difference. The comparison uses 30 min before and 20 min after the 10 min activation period.

With ten frames per phase, two to five records switch sign depending on which blocks are compared.

**Source** **Möller et al. (2022) · 10.7554/eLife.82094 · Fig. 3G · S-BIAD564, KM203 · tracking_3G.csv**
