## Supplementary Data 2 for "What do neuronal engulfment sites reveal about individual microglia in the developing brain?": KM203_ES.pdf

### El sentido del cambio depende de cómo se unen los registros

En seis de los 14 registros iniciales, el cambio de rapidez invierte su signo al pasar del orden de las filas a los enlaces del archivo. Cuatro pasan de negativo a positivo y dos de positivo a negativo.

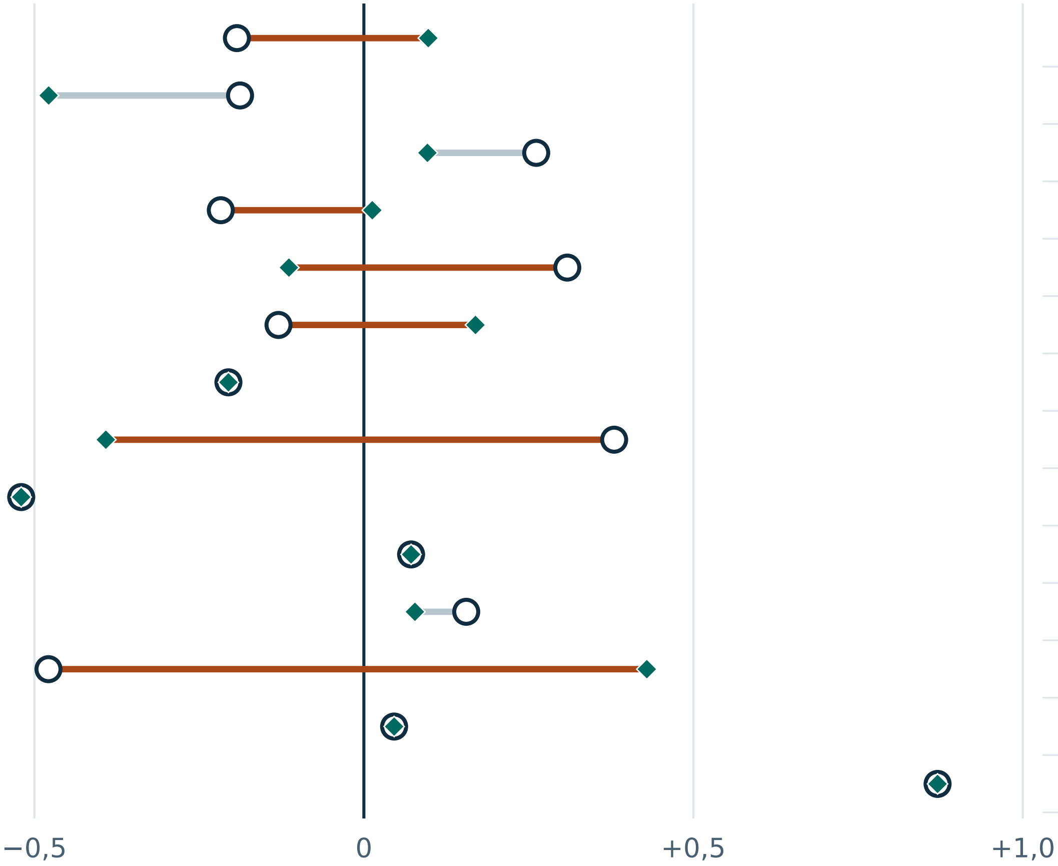


| Registro | Orden | Enlaces | Signo |
| --- | --- | --- | --- |
| **1** | **−0,193** | **+0,098** | **Cambia** |
| **2** | −0,188 | −0,478 | Igual |
| **3** | +0,262 | +0,096 | Igual |
| **4** | **−0,217** | **+0,013** | **Cambia** |
| **5** | **+0,309** | **−0,114** | **Cambia** |
| **6** | **−0,130** | **+0,169** | **Cambia** |
| **7** | −0,206 | −0,206 | Igual |
| **8** | **+0,380** | **−0,392** | **Cambia** |
| **9** | −0,520 | −0,520 | Igual |
| **10** | +0,072 | +0,072 | Igual |
| **11** | +0,155 | +0,077 | Igual |
| **12** | **−0,479** | **+0,429** | **Cambia** |
| **13** | +0,046 | +0,046 | Igual |
| **14** | +0,871 | +0,871 | Igual |

**Las dos reconstrucciones conservan la mediana de rapidez de cada fase.**

Cada fila parte de una trayectoria inicial. A la izquierda de cero la rapidez final es menor. Los símbolos coinciden cuando se obtiene el mismo cambio. Se comparan 30 min antes y 20 min después de la fase activa de 10 min.

Al comparar bloques de diez imágenes, cambian de signo entre dos y cinco registros según los bloques elegidos.

**Fuente Möller et al. (2022) · 10.7554/eLife.82094 · Fig. 3G · S-BIAD564, KM203 · tracking_3G.csv**
