## Supplementary Data 2 for "What do neuronal engulfment sites reveal about individual microglia in the developing brain?": leer203.py

```
import os,sys,json,io,csv,hashlib
from pathlib import Path
import h5py,requests,numpy as np
from urllib.parse import quote
from time import sleep
base=Path(__file__).resolve().parent
os.chdir(base)
source=base/'fuentes'
meta=base/'km203'
meta.mkdir(exist_ok=True)
cache=meta/'bloques'
cache.mkdir(exist_ok=True)
prefix='https://ftp.ebi.ac.uk/biostudies/fire/S-BIAD/564/S-BIAD564/Files/'
records=json.loads((base/'inventario203.json').read_text(encoding='utf8'))
def fetch(i,start,end):
 item=records[str(i)]
 size=item['Size']
 assert 0<=start<=end<size and end-start<524288 and item['path'].startswith('PST-1_experiments/km203/')
 f=cache/f'{i}_{start}_{end}.bin'
 if f.exists() and f.stat().st_size==end-start+1:return f.read_bytes()
 if '--online' not in sys.argv:raise ValueError('falta '+str(f))
 for trial in range(3):
  try:
   url=prefix+quote(item['path'],safe='/+')
   with requests.get(url,headers={'Range':f'bytes={start}-{end}','Accept-Encoding':'identity'},stream=True,timeout=25) as r:
    assert (r.status_code==206 and r.headers.get('Content-Range')==f'bytes {start}-{end}/{size}') or (start==0 and end+1==size and r.status_code==200),(r.status_code,r.headers.get('Content-Range'))
    data=r.content
    assert len(data)==end-start+1
    f.write_bytes(data)
    return data
  except Exception as e:
   print(i,trial,e,flush=True)
   if trial==2:raise
   sleep(1)
class Blocks(io.RawIOBase):
 def __init__(self,i):
  self.i=i
  self.n=records[str(i)]['Size']
  self.pos=0
  self.cache={}
 def seekable(self):return True
 def readable(self):return True
 def tell(self):return self.pos
 def seek(self,n,whence=0):
  self.pos=(0,self.pos,self.n)[whence]+n
  return self.pos
 def readinto(self,b):
  p=self.pos
  end=min(self.n,p+len(b))
  if p>=end:return 0
  k=131072
  for j in range((p//k)*k,end,k):
   if j not in self.cache:
    assert len(self.cache)<100
    self.cache[j]=fetch(self.i,j,min(j+k,self.n)-1)
   l=max(j,p)
   h=min(j+k,end)
   b[l-p:h-p]=self.cache[j][l-j:h-j]
  self.pos=end
  return end-p
def read(i):
 obj=Blocks(i)
 with h5py.File(obj,'r') as h:
  keys=list(h)
  frames=len(h['DataSet/ResolutionLevel 0'])
  x={'frames':frames,'keys':keys,'path':records[str(i)]['path']}
  print(i,frames,keys,flush=True)
  if 'DataSetInfo/TimeInfo' in h:
   x['time']={k:v.tobytes().decode('ascii','replace') for k,v in h['DataSetInfo/TimeInfo'].attrs.items() if k.startswith('TimePoint')}
  for part in ('Scene','Scene8'):
   if part+'/Content' not in h:continue
   for key,group in h[part+'/Content'].items():
    if not key.startswith('Points'):continue
    x[part+key]={'name':str(group.attrs.get('Name','')),'children':list(group)}
    print(part,key,x[part+key],flush=True)
    if part=='Scene':
     for tag in ['CoordsXYZR','Time','Edges']:
      if tag not in group:continue
      g=group[tag]
      assert g.size <100000
      a=g[:]
      print(tag,a.shape,a.dtype,flush=True)
      np.savetxt(meta/f'{i}_{key}_{tag}.csv',a,delimiter=',',fmt='%.10g')
  (meta/f'{i}.json').write_text(json.dumps(x,indent=2),encoding='utf8')
if __name__=='__main__':
 for i in (157,159,162):
  raw=fetch(i,0,records[str(i)]['Size']-1)
  (meta/f'{i}.txt').write_bytes(raw)
  print(raw[:99],flush=True)
 read(161)
 if '--todas' in sys.argv:
  for i in (160,156,158):read(i)
```
