## Supplementary Data 2 for "What do neuronal engulfment sites reveal about individual microglia in the developing brain?": movimiento.py

```
"""Reconstruct Fig. 3G, KM203. Python >=3.10. Uses only archived and published IDs.
The optional HDF5 extraction precedes this file. Run without -O.
"""
import csv, json, hashlib, sys
from math import dist
from collections import defaultdict
from pathlib import Path
from statistics import median
from itertools import product
from datetime import datetime
import numpy as np
import openpyxl
ROOT=Path(__file__).resolve().parent
KM=ROOT/'km203'
if not __debug__:raise RuntimeError('Enable assertions')
def save(name,rows):
    with (ROOT/name).open('w',encoding='utf-8',newline='') as f:
        w=csv.DictWriter(f,fieldnames=list(rows[0]),lineterminator='\n')
        w.writeheader()
        w.writerows(rows)
def sha(f):return hashlib.sha256(f.read_bytes()).hexdigest()
def load(i,kind):
    return np.load(KM/f'Points{i}_{kind}.npy',allow_pickle=False)

def layer(i):
    # Convert internal spot identifiers to exact temporal and spatial keys.
    spots=load(i,'Spot')
    coord={}
    for frame,lo,hi in load(i,'SpotTimeOffset'):
        for obj,x,y,z,_ in spots[lo:hi]:
            coord[int(obj)]=(int(frame),float(x),float(y),float(z))
    assert len(coord)==len(set(coord.values()))==len(spots)==1137
    members=load(i,'TrackObject0')['ID_Object']
    edges=load(i,'TrackEdge0')
    ids={}
    links=set()
    for tid,start,end,first,last in load(i,'Track0'):
        group=sorted(coord[int(m)] for m in members[start:end])
        assert len(set(g[0] for g in group))==len(group)
        path={tuple(sorted([coord[int(j)],coord[int(k)]])) for j,k in edges[first:last]}
        assert path==set(zip(group,group[1:]))
        links.update(path)
        ids[int(tid)]=group
    assert sum(map(len,ids.values()))==len(spots) and len(links)==len(edges)
    lookup={point:tid for tid,group in ids.items() for point in group}
    assert len(lookup)==len(spots)
    return ids,lookup,links

tracks,owner,whole=layer(0)
segments,part,short=layer(1)
assert owner.keys()==part.keys() and len(tracks)==16 and len(segments)==58
assert len(short)==1079 and len(whole)==1121 and short<whole
cuts=whole-short
assert {s:sum((p[0],q[0])==(s,s+1) for p,q in cuts) for s in (29,39,59)}=={29:14,39:14,59:14}
def length(points):
    return sum(dist(a[1:],b[1:]) for a,b in zip(points,points[1:]))

def workbook(n,check):
    f=ROOT/'fuentes'/f'elife-82094-fig3-data{n}-v1.xlsx'
    assert sha(f)==check
    return openpyxl.load_workbook(f,data_only=True).active
g=workbook(3,'6a04dae2222c9d2543e478b30730a252db20c6ba784cab9d196ab7aeb95e5501')
formulas=openpyxl.load_workbook(ROOT/'fuentes'/'elife-82094-fig3-data3-v1.xlsx').active
pools=defaultdict(dict)
records=[]
rows={}
for j in range(2,44):
    tid,phase,L,unit,seconds,speed=[g.cell(j,c).value for c in range(1,7)]
    phase_index=(j-2)//14
    assert phase==('30minpre','10minON','20minOFF')[phase_index]
    assert formulas.cell(j,6).value==f'=C{j}/E{j}' and unit=='um'
    assert abs(speed-L/seconds)<1e-15 and seconds==(1800,600,1200)[phase_index]
    group=segments[tid]
    assert [x[0] for x in group]==list(range(*[(0,30),(30,40),(40,60)][phase_index]))
    parent,={owner[x] for x in group}
    assert len(tracks[parent])==80 and phase_index not in pools[parent]
    pools[parent][phase_index]=j
    err=abs(length(group)-L)
    assert err<5e-5
    rows[j]=dict(row=j,stage=phase,segment=tid,track=parent,start0=group[0][0],end0=group[-1][0],
                 seconds=seconds,length_um=L,from_xyz_um=round(length(group),9),
                 abs_error_um=round(err,9),speed_um_min=60*L/seconds)
    records.append(rows[j])
assert len(pools)==14 and all(len(t)==3 for t in pools.values())
save('segments_3G.csv',records)

# All 826 transitions in the 60 frames used in the worksheet. A separate
# proximity check cannot certify tracking truth. Include all competing spots.
at=defaultdict(list)
for pt in owner:at[pt[0]].append(pt)
seams=[]
reciprocal=0
for p,q in sorted(whole):
    if owner[p] not in pools or q[0]>=60:continue
    assert owner[q]==owner[p] and q[0]==p[0]+1
    d=dist(p[1:],q[1:])
    next_best=min(dist(p[1:],a[1:]) for a in at[q[0]] if a!=q)
    prev_best=min(dist(q[1:],a[1:]) for a in at[p[0]] if a!=p)
    assert d<min(next_best,prev_best)
    reciprocal+=1
    if (p,q) in cuts:
        seams.append(dict(track=owner[p],from_frame0=p[0],to_frame0=q[0],from_segment=part[p],
                     to_segment=part[q],distance_um=round(d,7),other_forward_um=round(next_best,7),
                     other_reverse_um=round(prev_best,7)))
assert reciprocal==14*59 and len(seams)==28
save('seams_3G.csv',seams)

def stats(key,m):
    a,b,c=m.T
    ranks=1+(m[:,:,None]>m[:,None,:]).sum(axis=2)
    assert all(len(set(x))==3 for x in m)
    return dict(method=key,peak=int(((b>a)&(b>c)).sum()),closer=int((abs(c-a)<abs(b-a)).sum()),
                above=int((c>a).sum()),ranks='/'.join(str(s) for s in ranks.sum(axis=0)),
                **{k:round(float(median(col)),8) for k,col in zip(('pre','on','off'),m.T)})
def triplets(js):
    return np.array([[rows[v]['speed_um_min'] for v in triple] for triple in js])
byposition=[(j,j+14,j+28) for j in range(2,16)]
bygraph=[tuple(p[i] for i in range(3)) for p in sorted(pools.values(),key=lambda t:t[0])]
graphs=triplets(bygraph)
positions=triplets(byposition)
assert np.array_equal(np.sort(graphs,axis=0),np.sort(positions,axis=0))
comparison=[]
for i,(u,v) in enumerate(zip(byposition,bygraph),1):
    item=dict(pre_index=i,track=rows[v[0]]['track'],pre_row=v[0],pre_um_min=round(rows[v[0]]['speed_um_min'],9))
    for tag,js in [('order',u),('graph',v)]:
        a,b,c=[rows[k]['speed_um_min'] for k in js]
        item.update({f'{tag}_on_row':js[1],f'{tag}_off_row':js[2],f'{tag}_on_um_min':round(b,9),
            f'{tag}_off_um_min':round(c,9),f'{tag}_peak':int(a<b>c),f'{tag}_above':int(c>a),
            f'{tag}_closer':int(abs(c-a)<abs(b-a)),f'{tag}_margin_um_min':round(abs(b-a)-abs(c-a),9)})
    comparison.append(item)
save('tracking_3G.csv',comparison)
def switches(tag,old,new):
    u=old[:,2]-old[:,0]
    v=new[:,2]-new[:,0]
    return dict(method=tag,changes=int((u*v<0).sum()),to_positive=int(((u<0)&(v>0)).sum()),
                to_negative=int(((u>0)&(v<0)).sum()),initial_indices=' '.join(str(x+1) for x in np.where(u*v<0)[0]))
flips=[switches('nominal',positions,graphs)]
assert flips[0]['initial_indices']=='1 4 5 6 8 12'
assert flips[0]['to_positive']==4 and flips[0]['to_negative']==2

def as_order(w):
    # Hold the three lists fixed and replace the recorded links by position.
    ordered=np.empty_like(w)
    for idx,triple in enumerate(bygraph):
        for phase,j in enumerate(triple):
            ordered[(j-2)%14,phase]=w[idx,phase]
    return ordered
assert np.array_equal(as_order(graphs),positions)

# Speed with nominal durations, intervals and non-overlapping 10-frame windows.
summary=[stats('order',positions),stats('graph',graphs)]
assert summary[0]['ranks']=='/'.join(str(g[k].value) for k in ('I24','J24','J25'))=='21/42/21'
assert summary[1]['ranks']=='19/42/23'
assert [(r['peak'],r['closer'],r['above']) for r in summary]==[(14,14,7),(14,12,9)]
def perstep(i,k,start,stop):
    group=segments[rows[bygraph[i][k]]['segment']][start:stop]
    return length(group)/(len(group)-1)
steps=np.array([[perstep(i,0,0,30),perstep(i,1,0,10),perstep(i,2,0,20)] for i in range(14)])
summary.append(stats('nominal_interval_count',steps))
flips.append(switches('nominal_interval_count',as_order(steps),steps))
removed=steps.copy()
removed[:,2]=[(perstep(i,2,0,10)+perstep(i,2,10,20))/2 for i in range(14)]
summary.append(stats('exclude_49_to_50',removed))
flips.append(switches('exclude_49_to_50',as_order(removed),removed))
for a,c in product(range(3),range(2)):
    win=np.array([[perstep(i,0,a*10,a*10+10),steps[i,1],perstep(i,2,c*10,c*10+10)] for i in range(14)])
    summary.append(stats(f'blocks_pre_{a+1}_off_{c+1}',win))
    flips.append(switches(summary[-1]['method'],as_order(win),win))
assert [(min(v[k] for v in summary[4:]),max(v[k] for v in summary[4:])) for k in ('peak','closer','above')]==[(12,14),(11,13),(5,11)]
assert [(v['peak'],v['closer'],v['above']) for v in summary[2:4]]==[(14,12,9)]*2
save('sensitivity_3G.csv',summary)
save('switches_3G.csv',flips)
assert [x['pre_index'] for x in comparison if x['graph_closer']==0]==[8,9]
stress=[]
for e in (0,.01,.05,.10):
    pre,on,off=graphs.T
    stress.append(dict(relative_margin=e,guaranteed_peaks=int((on*(1-e)>np.maximum(pre,off)*(1+e)).sum())))
save('peak_margin_3G.csv',stress)
clock=[]
for idx in [160,156,158,161]:
    obj=json.loads((KM/f'{idx}.json').read_text())
    ts=[datetime.fromisoformat(obj['time'][f'TimePoint{j+1}']) for j in range(obj['frames'])]
    vals=[(b-a).total_seconds() for a,b in zip(ts,ts[1:])]
    clock.append(dict(id=idx,frames=len(ts),elapsed_s=round(sum(vals),5),median_step_s=round(median(vals),5),
                short_gap_after_index0=' '.join(str(i) for i,z in enumerate(vals) if z<1)))
assert [z['frames'] for z in clock]==[30,10,20,80]
assert clock[-1]['short_gap_after_index0'].startswith('29 39 49')
save('clock_3G.csv',clock)
e=workbook(2,'94505ac874bbc8d074721d83fa4b1938d8296d952676c62796cba38d193daccc')
assert [e[f'E{j}'].value for j in range(3,19)]==[1000000000]*16
print('42 segments, 14 linked traces, n=1 fish. Largest length discrepancy',max(z['abs_error_um'] for z in records))
print('Reciprocal neighbours',reciprocal,'of 826. No biological validation.')
for r in summary[:2]:print(r)
```
