## Supplementary Data 2 for "What do neuronal engulfment sites reveal about individual microglia in the developing brain?": auditoria.py

```
"""Independent input inventory, no network or implicit writes. Python 3.10+.
Usage: python -B auditoria.py --src <folder named sources> [--output <new-file>].
"""
import argparse, hashlib, csv, json
from xml.etree import ElementTree as ET
from pathlib import Path
from zipfile import ZipFile
HERE=Path(__file__).resolve().parent
def check(ok):
    if not ok: raise ValueError("Unrecognized source content")
def read_book(src):
    with ZipFile(src) as z:
        xml=lambda key: ET.fromstring(z.read("xl/"+key+".xml"))
        text=[''.join(x.itertext()) for x in xml("sharedStrings")]
        rows=xml("worksheets/sheet1").findall(".//{*}row")
    fish={}
    for row in rows:
        r={}
        for col in row:
            v=col.findtext("{*}v")
            if v: r[col.attrib["r"].rstrip("0123456789")]=text[int(v)] if col.attrib.get("t")=="s" else v
        if row.attrib["r"]=="1":
            header=[r[k] for k in "ABCDEFGH"]
            check(header==['Experiment','Treatment','Cell','NBM','BM','total','%NBM','%BM'])
        if r.get('A'): animal=r['A']
        if r.get('B') not in ('Pre-PST-1','PST-1-ON'): continue
        phase=fish.setdefault(animal,{}).setdefault(r['B'],[])
        check(int(r['D'])+int(r['E'])==int(r['F']))
        phase.append([int(r['C']),int(r['F'])])
    check(len(fish)==3 and all(len(f)==2 for f in fish.values()))
    check(all(sorted(i for i,_ in p)==[1,2,3,4,5,6] for f in fish.values() for p in f.values()))
    total=sum(n for f in fish.values() for p in f.values() for _,n in p)
    check(total==110)
    return dict(fields=header,completed=total,cell_label_and_count=fish)
def archive(path):
    photos={}
    distribution={}
    other={}
    with ZipFile(path) as z:
        for n in z.namelist():
            fname=Path(n).name
            if not n.endswith('.csv'): continue
            if '/photostatin_migration_persistence/' in n:
                key,phase=fname[:-4].rsplit('_',1)
                lines=z.read(n).decode().splitlines()
                start=next(i for i,line in enumerate(lines) if line.startswith('Position X,'))
                rows=list(csv.DictReader(lines[start:]))
                tracks={r['TrackID'] for r in rows}
                photos.setdefault(key,{})[phase]=tracks
            if '/mg_distribution/' in n:
                rows=list(csv.DictReader(z.read(n).decode().splitlines()[3:]))
                distribution[fname]=dict(rows=len(rows),intervals_s=sorted({(r['Birth [s]'],r['Death [s]']) for r in rows}))
            if '/3D_centrosome_tracking_wt/' in n:
                for suffix in ('Failed-events','Phagosomes'):
                    if fname.endswith('_'+suffix+'_Position.csv'):other.setdefault(suffix,[]).append(fname)
    check(len(photos)==6 and all(set(v)=={'OFF','ON'} for v in photos.values()))
    return dict(distribution=distribution,other_files=other,photostatin={k:dict(off_ids=len(v['OFF']),on_ids=len(v['ON']),
               common_numeric_ids=len(v['OFF']&v['ON'])) for k,v in photos.items()})
def run():
    p=argparse.ArgumentParser()
    p.add_argument('--src',type=Path,required=True)
    p.add_argument('--output',type=Path)
    args=p.parse_args()
    results={}
    for item in json.loads((HERE/'fuentes.json').read_text(encoding='utf-8')):
        name=item['file']
        path=args.src/name
        check(hashlib.sha256(path.read_bytes()).hexdigest()==item['sha256'])
        if path.suffix=='.xlsx': results[name]=read_book(path)
        elif path.suffix=='.zip': results[name]=archive(path)
        elif path.suffix=='.xml':
            root=ET.parse(path)
            marks=root.findall('.//Marker')
            fields=sorted({e.tag for m in marks for e in m})
            check(fields==['MarkerX','MarkerY','MarkerZ'])
            results[name]=dict(image=root.findtext('.//Image_Filename'),fields=fields,marks=len(marks))
    blob=(json.dumps(results,indent=2,sort_keys=True)+'\n').encode()
    if args.output:
        with args.output.open('xb') as out: out.write(blob)
    if (HERE/'inventario.json').exists(): check((HERE/'inventario.json').read_bytes()==blob)
    print('Inventory SHA-256',hashlib.sha256(blob).hexdigest())
if __name__=='__main__': run()
```
