## Supplementary Data 2 for "What do neuronal engulfment sites reveal about individual microglia in the developing brain?": intentos.py

```
"""Verify within-fish comparisons. Python 3.10+ standard library. Offline, no macros.
No writes by default. To save tables, pass --output PATH to an unused folder.
"""
from pathlib import Path
from zipfile import ZipFile
from xml.etree import ElementTree as ET
from itertools import combinations, product
from fractions import Fraction as F
from collections import Counter, defaultdict
from csv import DictWriter
import argparse, json, hashlib, math, io

HERE = Path(__file__).resolve().parent
source = HERE / "elife-82094-fig1-data2-v1.xlsx"
def require(ok, reason):
    if not ok:
        raise ValueError(reason)

def read():
    require(hashlib.sha256(source.read_bytes()).hexdigest()=="24e57303a1699e2b5470662cc013a37f874dcb1cc61591d5c790b6364dc5b670","Source differs")
    with ZipFile(source) as z:
        xml=lambda key:ET.fromstring(z.read("xl/"+key+".xml"))
        text=[''.join(x.itertext()) for x in xml("sharedStrings")]
        require([k.get("name") for k in xml("workbook").findall(".//{*}sheet")]==['Sheet1'],"Sheets")
        rows=xml("worksheets/sheet1").findall(".//{*}row")
    items=[]
    for row in rows:
        n=int(row.attrib["r"])
        r={}
        for col in row:
            a=col.attrib["r"].rstrip("0123456789")
            v=col.findtext("{*}v")
            if v:
                r[a]=text[int(v)] if col.attrib.get("t")=="s" else v
        if n==1:
            require([r[k] for k in "ABCDEFGHIJKL"]==["Experiment","Fish","Cell","Time (h)","BM","NBM","%BM","%NBM","Rate/h","Failed attempts","Failures/Hour","Total/hour"],"Header")
            continue
        if "C" not in r:
            require(r.get('A')=='Average' or not any(k in r for k in "DEFIJKL"),"unexpected data outside a cell row")
            continue
        if r.get("A"):
            experiment,fish=r["A"],int(r["B"])
        cell,b,s,failed=[int(r[k]) for k in "CEFJ"]
        h=F(r["D"])
        # Recover exact minute exposures only after checking against sheet precision.
        minutes=round(h*60)
        require(abs(h*60-minutes)<F(1,10**9) and minutes>0,"non-integer minutes")
        t=F(minutes,60)
        complete=b+s
        attempts=complete+failed
        for key,w in zip("IJKL",[complete/t,failed,failed/t,attempts/t]):
            require(math.isclose(float(r[key]),float(w),rel_tol=1e-12,abs_tol=1e-12),"rate at "+str(n)+key)
        items.append(dict(experiment=experiment,fish=fish,cell=cell,row=n,minutes=minutes,
                          BM=b,NBM=s,completed=complete,failed=failed,attempts=attempts,
                          fraction=str(F(complete,attempts))))
    require(len(items)==len({(d['experiment'],d['fish'],d['cell']) for d in items})==28,"Cell IDs")
    require(Counter((r["experiment"],r["fish"]) for r in items)=={("km162",1):5,("km164",1):7,("km164",2):7,("km174",2):9},"Fish")
    require([sum(r[k] for r in items) for k in ("BM","NBM","completed","failed")]==[218,105,323,207],"Totals")
    return items

def compare(items):
    records=[]
    for x,y in combinations(items,2):
        if (x['experiment'],x['fish'])!=(y['experiment'],y['fish']):continue
        a=x['completed']-y['completed']
        b=F(x['fraction'])-F(y['fraction'])
        outcome=('same_count' if a==0 else 'same_fraction' if b==0 else
                 'opposite' if a*b<0 else 'concordant')
        records.append(dict(experiment=x['experiment'],fish=x['fish'],row1=x['row'],row2=y['row'],
               min1=x['minutes'],min2=y['minutes'],completed1=x['completed'],completed2=y['completed'],
               failed1=x['failed'],failed2=y['failed'],attempts1=x['attempts'],attempts2=y['attempts'],
               fraction1=x['fraction'],fraction2=y['fraction'],equal_minutes=int(x['minutes']==y['minutes']),
               equal_completed=int(a==0),equal_attempts=int(x['attempts']==y['attempts']),comparison=outcome))
    same=[r for r in records if r['equal_minutes']]
    require((len(records),len(same))==(88,49),"pair coverage")
    for label,expected in [('equal_completed',[(12,14),(28,30)]),('equal_attempts',[(30,32)])]:
        require([(r['row1'],r['row2']) for r in same if r[label]]==expected,label)
    require(sum(r['equal_completed'] for r in records)==4,"count ties")
    return records

def sensitivity(items):
    # Recode exactly one event as a failure or success, leaving the number of attempts fixed.
    # Or add/remove one observed failure. All alternatives are synthetic.
    idx={r['row']:r for r in items}
    rows=[]
    for a,b in [(12,14),(28,30)]:
        first=[(idx[t]['completed'],idx[t]['failed']) for t in (a,b)]
        for code,delta in [('remove_failure',(0,-1)),('add_failure',(0,1)),('recode_success',(-1,1)),('recode_failure',(1,-1))]:
            for i in (0,1):
                values=first.copy()
                values[i]=tuple(x+y for x,y in zip(first[i],delta))
                r,s=[F(x,x+y) for x,y in values]
                rows.append(dict(row1=a,row2=b,operation=code,edited_row=[a,b][i],
                          equal_completed=int(values[0][0]==values[1][0]),fraction1=str(r),fraction2=str(s),
                          first_higher=int(r>s)))
    require(all(r["first_higher"] for r in rows if r["row1"]==28),"illustrative sensitivity")
    return rows

def asbytes(rows):
    h=io.StringIO(newline='')
    w=DictWriter(h,fieldnames=rows[0],lineterminator='\n')
    w.writeheader()
    w.writerows(rows)
    return h.getvalue().encode("utf-8")
def run():
    parser=argparse.ArgumentParser()
    parser.add_argument('--output',type=Path,help="new directory only")
    args=parser.parse_args()
    data=read()
    pairs=compare(data)
    same=[r for r in pairs if r['equal_minutes']]
    summary=Counter(r['comparison'] for r in same)
    print("Rows",len(data),"Within fish",len(pairs),"Equal minutes",len(same),dict(summary))
    print("Opposite rankings by fish",Counter((r['experiment'],r['fish']) for r in same if r['comparison']=='opposite'))
    print("Equal minutes by fish",Counter((r['experiment'],r['fish']) for r in same))
    for f in same:
        if f['equal_completed'] or f['equal_attempts']:
            print(f['row1'],f['row2'],f['min1'],f['fraction1'],f['fraction2'])
    outputs={'cells.csv':data,'pairs.csv':pairs,'sensitivity.csv':sensitivity(data)}
    if args.output:args.output.mkdir(parents=True,exist_ok=False)
    for name,rows in outputs.items():
        blob=asbytes(rows)
        if args.output:
            with (args.output/name).open('xb') as out:out.write(blob)
        if (HERE/'expected'/name).exists():
            require((HERE/'expected'/name).read_bytes()==blob,"Mismatch "+name)
        print(name,hashlib.sha256(blob).hexdigest())
if __name__=='__main__':run()
```
