## Supplementary Data 2 for "What do neuronal engulfment sites reveal about individual microglia in the developing brain?": referencia.py

```
"""Exact expectation for rank reversals under exchangeability of recorded attempts.
Conditional benchmark only. No tests of independence or biological equivalence.
"""
import sys
sys.dont_write_bytecode=True
from intentos import read, compare, require, combinations, F, defaultdict
from math import comb

def expected(g):
    n=sum(d['attempts'] for d in g)
    s=sum(d['completed'] for d in g)
    mass=comb(n,s)
    reverse=ties=observed=npairs=0
    for x,y in combinations(g,2):
        if x['minutes']!=y['minutes']: continue
        npairs+=1
        i,j=x['attempts'],y['attempts']
        a,b=x['completed'],y['completed']
        observed+=int((a-b)*(a*j-b*i)<0)
        total=0
        for a in range(i+1):
            for b in range(j+1):
                if 0<=s-a-b<=n-i-j:
                    w=comb(i,a)*comb(j,b)*comb(n-i-j,s-a-b)
                    total+=w
                    if (a-b)*(a*j-b*i)<0: reverse+=w
                    if a==b: ties+=w
        require(total==mass,'mass mismatch')
    return npairs,observed,F(reverse,mass),F(ties,mass)

def summary(data,fields):
    groups=defaultdict(list)
    for x in data: groups[tuple(x[k] for k in fields)].append(x)
    totals=[0]*4
    print('Strata:', *fields, '| pairs, observed opposite, expected opposite, expected same count')
    for key,g in groups.items():
        row=expected(g)
        if row[0]: print(*key, '|', *row[:2], *(round(float(f),4) for f in row[2:]))
        totals=[a+b for a,b in zip(totals,row)]
    require(totals[:2]==[49,14],'Wrong pairs')
    print('Total',*totals[:2],*(round(float(f),4) for f in totals[2:]))

if __name__=='__main__':
    data=read()
    compare(data)
    for strata in [('experiment','fish'),('experiment','fish','minutes')]:
        summary(data,strata)
```
