## Supplementary Data 2 for "What do neuronal engulfment sites reveal about individual microglia in the developing brain?": RESULTADO.md

# ¿Cuántos intentos hay detrás de diez captaciones?

**Dos células del mismo pez completaron diez captaciones en dos horas. Una lo hizo en doce intentos registrados y la otra en dieciocho.** Los recuentos por hora coinciden. La proporción de intentos que culminaron en captación cambia del 83,3 % al 55,6 % al comparar esas dos células. La diferencia de 27,8 puntos se refiere a dos células distintas, observadas durante el mismo tiempo. La planilla permite comparar duraciones, aunque no proporciona el instante de inicio de cada registro.

### Todos los empates en el número de captaciones

La [planilla de Möller y colaboradores para 1F y 1J](https://cdn.elifesciences.org/articles/82094/elife-82094-fig1-data2-v1.xlsx) reúne 28 células de cuatro peces. De los 88 pares posibles dentro de cada pez, 49 tienen igual duración registrada. Solo dos de esos 49 pares empatan en el recuento. El ejemplo de apertura se eligió después de conocer los resultados por ser el mayor contraste.

| Experimento y pez | Filas de la hoja | Células | Minutos por célula | Completadas | Fallidas | Completadas / intentos | Diferencia |
|---|---|---|---:|---|---|---|---:|
| km164, pez 1 | 12 y 14 | 4 y 6 | 120 | 10 y 10 | 8 y 9 | 10/18 y 10/19 | 2,9 puntos |
| km174, pez 2 | 28 y 30 | 2 y 4 | 120 | 10 y 10 | 2 y 8 | 10/12 y 10/18 | 27,8 puntos |

El contraste inverso también es informativo. En el único par de igual duración e igual número de intentos, las células 4 y 6 de km174, pez 2, completaron 10 y 11 de 18 intentos en dos horas (filas 30 y 32). La célula 4 figura en ambos contrastes.

**Cómo se cuenta.** Según los [métodos originales](https://pmc.ncbi.nlm.nih.gov/articles/PMC9674339/pdf/#page=24), la captación completada requiere cierre de la copa y transporte hacia el soma. Las anotaciones fallidas incluyen copas que persistieron al menos 1,5 minutos y que no llegaron a cerrarse o liberaron la diana. Sumamos las captaciones completadas mediante prolongaciones (BM, columna E) y las demás captaciones completadas (NBM, F). Para contar los intentos registrados añadimos las fallidas (J). Son 218 + 105 = 323 completadas y 207 fallidas. La planilla no desglosa estas últimas por BM y NBM. Una diana puede suscitar varios intentos y otra quedar sin abordar. Por eso la fracción describe la culminación entre intentos registrados. Quedan sin identificar las oportunidades previas, el número de dianas distintas, la capacidad intrínseca y el costo energético.

### ¿Qué explicación más sencilla resiste?

Un recuento alto puede coexistir con una menor proporción completada cuando también hubo más intentos. En 33 de los 49 pares ambas medidas ordenan igual las células, en 14 las ordenan al revés y en los dos restantes hay empate de recuentos. Los pares comparten células y las dos medidas comparten numerador.

Para comprobar cuánto puede surgir de la aritmética y la variabilidad del recuento, conservamos el número de intentos por célula y el total de captaciones completadas en cada pez y duración. Si todas las formas de distribuir esos éxitos entre los intentos fueran equiprobables, se esperarían **13,73 inversiones** en los 49 pares. Si se fija el total de éxitos de cada pez sin separar duraciones, la expectativa es **13,52**. La proximidad a las 14 observadas desaconseja atribuir las inversiones a estrategias celulares diferentes. Esta comparación descriptiva deja abierta la posibilidad de heterogeneidad. Los intentos repetidos sobre una diana o la dependencia temporal podrían vulnerar la intercambiabilidad.

En cada estrato con N intentos y S éxitos, dos células con i y j intentos reciben a y b éxitos con peso C(i,a) C(j,b) C(N−i−j,S−a−b) / C(N,S). Aquí C cuenta combinaciones. Hay inversión estricta cuando (a−b)(aj−bi) < 0. Sumamos sus probabilidades por linealidad de la esperanza, sin tratar los pares como independientes. El código verifica que los pesos suman uno en cada par. La comparación proporciona una esperanza bajo la referencia, sin una prueba de equivalencia ni un valor p.

**Sensibilidad a un evento.** Simulamos añadir o quitar una anotación fallida o reclasificar un evento en una u otra célula. En el par de km164 un cambio basta para empatar las fracciones o invertir su orden. En el par de km174 el orden se conserva en los ocho escenarios. Las reclasificaciones rompen el empate en captaciones. Esta comprobación acotada deja sin estimar el error real.

### ¿Qué permite trasladar este resultado a las dos horas de PST-1?

La comparación muestra qué información se pierde al contar únicamente los éxitos. Para [3H–I](https://cdn.elifesciences.org/articles/82094/elife-82094-fig3-data4-v1.xlsx) se observan otros animales. Las 36 filas con PST-1 suman 110 captaciones. Los rótulos celulares de 1 a 6 se repiten por hora dentro del pez. Los tres XML de [S-BIAD564](https://www.ebi.ac.uk/biostudies/bioimages/studies/S-BIAD564) tienen 29, 38 y 45 marcas, con tres coordenadas por marca. Las 112 marcas y las 110 captaciones se conservan por separado. Las marcas no contienen una clave que una la diana, la célula que completa la captación y la fila.

En el [archivo de trayectorias](https://github.com/max-brambach/microglia_centrosome/tree/b588b46398af76b96a3a69bb59b8e64852adda6c/data) los nombres requieren cautela. Para km188 el archivo identifica Fish1 y la hoja identifica Fish2. Para km190 los archivos y las imágenes indican Exp3 y la hoja Exp5. Las coincidencias espaciales son útiles para revisar candidatos. La continuidad exige enlazar la misma célula entre horas y documentar qué captación le corresponde. Una coincidencia o un cambio en el ID numérico de trayectoria por sí solo deja abierta esa pregunta. Las coordenadas de neuronas y microglías en km198 cubren un único intervalo. Los archivos de eventos fallidos y fagosomas de km122, km133 y km186 pertenecen a experimentos distintos.

**El dato que cambiaría la interpretación** sería una serie enlazada de la misma célula antes y después, con la diana visible antes del intento, su accesibilidad bajo un criterio explícito, el inicio de la copa y el desenlace, incluidos intentos repetidos y observaciones truncadas. Si las diferencias desaparecieran al comparar células con oportunidades semejantes, la disponibilidad local ganaría fuerza como explicación. Si persistieran, habría que distinguir cambios en el inicio de intentos y en su culminación. Aun así faltaría una comparación que atribuyera el cambio a regulación o compensación. Trasladar a estas células las fracciones de 1F y 1J ocultaría la incertidumbre que buscamos resolver.

### Reproducción

Con Python 3.10 o posterior, desde esta carpeta, sin red ni paquetes externos, ejecute

```text
python -B intentos.py
python -B referencia.py
```

El primer programa verifica el SHA-256 de la planilla, las cabeceras, los identificadores, la duración en minutos a partir de horas y las tasas por hora en I, K y L. Excluye las filas sin número de célula, incluidos los resúmenes. Contrasta las tres tablas de `expected` byte por byte. En `pairs.csv` las filas de igual duración llevan `equal_minutes=1`. Para generar copias indique `python -B intentos.py --output reconstruccion`. La carpeta de destino debe ser nueva. El segundo programa enumera exactamente las asignaciones de éxitos por pares y muestra ambas referencias.

El inventario de 3H–I es independiente. `fuentes.json` lista los cinco archivos públicos necesarios, sus nombres locales, enlaces y huellas SHA-256. Con las cinco fuentes en una carpeta, ejecute `python -B auditoria.py --src RUTA_DE_LAS_FUENTES`. Se verifica `inventario.json` sin modificarlo. La comprobación se limita a estas fuentes. Para la reconstrucción geométrica se conserva la auditoría previa de trazabilidad de COSMOS.

Datos y definiciones originales de Möller y colaboradores, [eLife 11:e82094 (2022)](https://doi.org/10.7554/eLife.82094), [CC BY 4.0](https://creativecommons.org/licenses/by/4.0/). La planilla original de la figura 1 se incluye sin cambios. Los contrastes y las tablas derivadas corresponden al reanálisis exploratorio de COSMOS del 14 de diciembre de 2026.
