## Supplementary Data 2 for "What do neuronal engulfment sites reveal about individual microglia in the developing brain?": pistas203.py

```
"""Extract small track tables of KM203 combined movie, no image volumes."""
from leer203 import Blocks,meta,h5py,np,json
import sys
stream=Blocks(161)
with h5py.File(stream,'r') as h:
 for k in ['Points0','Points1']:
  g=h['Scene8/Content/'+k]
  for entry in ['Spot','Track0','TrackEdge0','TrackObject0','Time','SpotTimeOffset','TrackSegment0','StatisticsType','StatisticsValue']:
   ds=g[entry]
   print(k,entry,ds.shape,ds.dtype.str,ds.dtype.names,ds.size*ds.dtype.itemsize,flush=True)
   if entry in ['TrackSegment0','StatisticsType','StatisticsValue'] or ds.size*ds.dtype.itemsize>2500000:continue
   a=ds[:]
   print(a[:1],flush=True)
   assert not a.dtype.hasobject
   np.save(meta/(k+'_'+entry+'.npy'),a,allow_pickle=False)
```
