## Supplementary Data 2 for "What do neuronal engulfment sites reveal about individual microglia in the developing brain?": README.md

# Supplementary Data 2 | Reading guide

Movement, cell identity and attempts. The auxiliary panels in this archive are separate from the two article figures. For an explanation of the computations accompanying Supplementary Tables S7–S9 see continuidad, historia and actividad.

# Supplementary Data 2 | Movement and linked observations

Explore the data first in [tracking_3G.csv](tracking_3G.csv) or the [English figure](KM203_EN.pdf) and [Spanish figure](KM203_ES.pdf). The article concerns the location of neuronal engulfment and microglial shape. This file also examines movement in one separate zebrafish. Its tracks do not supply the missing cell identities for engulfment.

## Sources and attribution

Möller and colleagues, [eLife 2022, 11:e82094](https://doi.org/10.7554/eLife.82094), Figure 3. Original numeric workbooks are included in fuentes for local reproducibility. [3E](https://cdn.elifesciences.org/articles/82094/elife-82094-fig3-data2-v1.xlsx) concerns a separate movement comparison. [3G](https://cdn.elifesciences.org/articles/82094/elife-82094-fig3-data3-v1.xlsx) contains the three speed lists used here. [3H–I](https://cdn.elifesciences.org/articles/82094/elife-82094-fig3-data4-v1.xlsx) contains the capture counts for the separate continuity analysis. The eLife article is [CC BY 4.0](https://creativecommons.org/licenses/by/4.0/). Calculations, crosswalks and illustrations are our exploratory reanalysis.

The KM203 inputs come from [BioImage Archive S-BIAD564](https://www.ebi.ac.uk/biostudies/bioimages/studies/S-BIAD564), recorded under PST-1_experiments/km203. See inventario203.json for file names. The local numbers 156–162 index entries in a downloaded file listing. They are not biological IDs. Only metadata and tracking arrays were extracted from selected byte ranges. Full image files were not downloaded or validated by whole-file checksum. This bundle contains the extracted numerical tables, not the microscopy recordings. Check reuse terms for the archival material before redistribution.

## Offline replay

Extract into a fresh directory. Python 3.10 or later, numpy and openpyxl are required. Run the following commands from the extracted directory without optimisation. The last command requires matplotlib and is optional.

```
python -B movimiento.py
python -B continuidad.py fuentes/elife-82094-fig3-data4-v1.xlsx
python -B figura.py
```

The first two commands regenerate CSV files. Compare the regenerated CSV files with the supplied hashes using `python -B verify_csv.py`. Figure rendering can vary with fonts. The HDF5 reader scripts are for an optional source audit. From a separate copy without the derived km203 folder, install h5py and requests and run `python -B leer203.py --online --todas`, then `python -B pistas203.py --online`. This requires byte-range support from the EBI server. The optional retrieval step does not establish the accuracy of the deposited tracks.

## How to inspect one result

Rows 2–15, 16–29 and 30–43 of the 3G workbook contain pre-activation, activation and post-activation segments. The order comparison matches the same position in each list. The graph comparison uses a segment ID in Points1, its three-dimensional spot coordinates and frame index, and the links stored in Points0 of Scene8/Content in the combined Alltogether.ims file. Of 80 frames, the 42 worksheet segments span the first 60. The remaining frames were excluded. Extra tracks do not enter the worksheet reconstruction.

- segments_3G.csv gives the source row, segment and longer track ID, zero-based frame limits, nominal seconds, published and reconstructed length in µm and mean speed in µm/min. Each length is the sum of successive Euclidean distances inside the segment. The two phase boundaries are excluded.
- seams_3G.csv gives the 28 cross-phase links, their distances and the nearest alternative in each direction. The 826 within- and between-phase steps were also checked for reciprocal nearest neighbours. Agreement supports the reconstruction of recorded tracks. Biological identity has not been independently validated.
- tracking_3G.csv is indexed by position in the initial list, starting at 1. The two reconstructions keep the same starting segment. “Peak” requires ON greater than both PRE and OFF. “Above” means OFF greater than PRE. “Closer” requires the absolute difference between OFF and PRE to be smaller than that between ON and PRE. A positive margin is the difference between those absolute distances, ON first. None is a test of physiological recovery.
- sensitivity_3G.csv reports counts and rank sums in PRE, ON, OFF order. The nominal speeds are based on 30, 10 and 20 minutes. Remaining rows measure mean displacement per recorded step in µm/step for 29, 9 and 19 steps, omitting one seam in a second check, and for six equal-window comparisons. clock_3G.csv shows intervals shorter than a second in the assembled clock. Frame indices are used for matching. No instantaneous speed is estimated across seams.
- switches_3G.csv asks whether the sign of OFF minus PRE changes between the two pairings. For example, initial record 8 changes from +0.380 to −0.392 µm/min. The six possible equal-length block comparisons use nonoverlapping blocks of ten frames within each phase. They are dependent sensitivity checks. peak_margin_3G.csv allows independent relative deviations at illustrative levels, without estimating measurement error.
- continuidad.py and the Spanish-column CSV files address the separate capture study. registros.csv lists counts. subconjuntos.csv covers every selected set of initial records. minimo and maximo_en_esas_filas are the smallest and largest numbers with both fewer branch and more soma captures after an injective within-fish match. minimo_reclasif allows a single site reclassification in one row. The calculations cannot tell which initial records were actually observed again.

With the archived links the PRE, ON and OFF rank sums are 19, 42 and 23. Pairing by list position reproduces 21, 42 and 21 in the published workbook. Matching sums do not identify the original pairing procedure. The observations are repeated tracks in one animal, not 14 independent animals. No new population significance test is claimed.

## Supplement 2, updated Tables S3-S4

Use Python 3.10+ and openpyxl. Run python -B captacion/coexistencia.py then python -B captacion/verificar.py. These checks cover within-fish count changes, separate sensitivities to count error and transfers, two selected rows, the nearest-track illustration and the 8, 8, 12 early-distance counts from 3G. Run python -B verify_csv.py after recalculation. Lean 4.19.0, lean --trust=0 captacion/Presencia.lean checks conditional logic only. See captacion/RESULTADO.md.


## Additional analyses for Supplement 2, Tables S5 and S6 and Figure S1

The figure compares lower bounds and is included in English and Spanish as vector PDF. After the calculations below, running `python -B identificacion/grafica.py` with Matplotlib 3.10.8 regenerates both versions from per_fish.csv, checking against share_limits.csv. PDF metadata may vary between exports.

Use a fresh extraction with Python 3.10.20, openpyxl 3.1.5, assertions enabled. Run from the root of this archive.

```
python -B oportunidad/intentos.py
python -B oportunidad/referencia.py
python -B identificacion/contraste.py
python -B identificacion/robustez.py
python -B verify_csv.py
```

The first two use only the Python standard library and the included, unchanged [Fig. 1 source data 2](https://cdn.elifesciences.org/articles/82094/elife-82094-fig1-data2-v1.xlsx) from Möller et al., eLife 2022, [CC BY 4.0](https://creativecommons.org/licenses/by/4.0/). They compare every within-fish pair with equal observation duration and compute the exact expected number of reversals under conditional exchangeability. Pairs can share cells. The main analysis stratifies by fish and duration. Only the sensitivity analysis pools durations within fish before allocating successes. Files under oportunidad/expected are derived, including the two tied pairs. The optional inventory in oportunidad/auditoria.py needs the separately sourced files listed in fuentes.json. It is unnecessary for reproducing Tables S5 and S6.

The two scripts under identificacion use Fig. 3 source data 4 from the same article. Columns D and E are soma and branch, respectively. "constructed" combines recorded success counts with hypothetical attempts. The sensitivity factors describe the change in soma-to-branch odds among completed events. Cases with zero branch denominators are counted separately. "share_limits" gives one feasible set of pairs per minimum. Pair identifiers are first- and second-hour row numbers. A zero count in either hour makes the change in share undefined. No probabilities are attached to assignments. The local enumeration covers 13,327 partial matchings per fish. A second implementation maximizes the number k of links avoiding each event by bipartite matching. A matching of size k can always be extended to m > k in the complete candidate graph within fish, summed across fish, so the sharp minimum is max(0,m−k). Single-site reclassification moves one success between sites in a cell-hour with its total fixed. Moves in identical rows count separately if the source row differs. Reassigning a duplicate success in the same direction within one row does not add a distinct case.

The optional formal check uses Lean 4.19.0. Run `lean --trust=0 -DwarningAsError=true identificacion/Observacion.lean`. It establishes that fixed site fractions cannot be inferred from successes by site and the total number of attempts alone. The proof certifies a counterexample under the stated observation map. It cannot verify cell identities, establish a biological mechanism or assign the constructed attempts to an animal.


## Tables S7 and S8

Run `python -B continuidad/identidad.py` and `python -B historia/anticipar.py` from a fresh extraction of Supplementary Data 2 with Python 3.10.20, openpyxl 3.1.5 and NumPy 2.2.6. Finally run `python -B verify_csv.py`. See the README in each directory. The two analyses use separate fish. One enumerates hypothetical record pairings for site counts. The other uses linked movement tracks and holds later blocks out of the inputs.


## Additional analysis, 15 December 2026

See actividad/README.md for Table 1 and Table S9. Run python -B actividad/enumerate_links.py and python -B actividad/covers.py before python -B verify_csv.py. CSV hashes use LF line endings. The optional proof actividad/Activity.lean checks deductions under the stated assumptions.
