## Supplementary Data 2 for "What do neuronal engulfment sites reveal about individual microglia in the developing brain?": verify_csv.py

```
from pathlib import Path
import hashlib, json
D = Path(__file__).resolve().parent
expected = json.loads((D/'sha256.json').read_text())
files = [f for f in expected if f.endswith('.csv')]
for f in files:
    if hashlib.sha256((D/f).read_bytes().replace(b'\r\n',b'\n')).hexdigest() != expected[f]:
        raise ValueError('CSV differs '+f)
print('CSV verified after LF normalization',len(files))
```
