## Supplementary Data 3 for "What do neuronal engulfment sites reveal about individual microglia in the developing brain?": check_labels.py

```
"""Independent check of dual changes from eLife figure 3 source data 4.
Run in extracted Supplementary Data 3. Python 3.12 with openpyxl.
Repeat label scenarios do not constitute validated single-cell tracks.
"""
from pathlib import Path
from itertools import combinations,permutations
from hashlib import sha256
import csv,json
from openpyxl import load_workbook
def main():
    source=Path('fuentes/elife-82094-fig3-data4-v1.xlsx')
    sheet=load_workbook(source,data_only=True).active
    assert [sheet.cell(1,k).value for k in range(2,7)]==['Treatment','Cell','NBM','BM','total']
    book={}
    for fish,start in [('A',53),('B',25),('C',39)]:
        phases=[]
        for offset,name in [(0,'Pre-PST-1'),(7,'PST-1-ON')]:
            rows={}
            for r in range(start+offset,start+offset+6):
                treatment,x,s,b,total=[sheet.cell(r,k).value for k in range(2,7)]
                assert treatment==name and s+b==total and x not in rows
                rows[x]=(s,b,r)
            assert sorted(rows)==list(range(1,7))
            phases.append(rows)
        book[fish]=phases
    def dual(a,b):return int(b[0]>a[0] and b[1]<a[1])
    labels=range(1,7)
    nominal={fish:sum(dual(x[i],y[i]) for i in labels) for fish,(x,y) in book.items()}
    swaps=[]
    for fish,(x,y) in book.items():
        for i,j in combinations(labels,2):
            count=sum(nominal.values())+dual(x[i],y[j])+dual(x[j],y[i])-dual(x[i],y[i])-dual(x[j],y[j])
            swaps.append((fish,i,j,count))
    assert len(swaps)==45
    with open('one_swap.csv','w',newline='',encoding='utf8') as out:
        w=csv.writer(out);w.writerow(['fish','second_hour_label_1','second_hour_label_2','double_changes_across_fish']);w.writerows(swaps)
    anchors={58,36,37,46,47,51}
    feasible={(0,0,0,0)}
    for x,y in book.values():
        single=set()
        for n in range(7):
            for a in combinations(labels,n):
                for b in permutations(labels,n):
                    pairs=list(zip(a,b))
                    active=sum(min(sum(x[i][:2]),sum(y[j][:2]))>0 for i,j in pairs)
                    changed=sum(dual(x[i],y[j]) for i,j in pairs)
                    included=sum((x[i][2] in anchors)+(y[j][2] in anchors) for i,j in pairs)
                    single.add((n,active,changed,included))
        feasible={tuple(i+j for i,j in zip(u,v)) for u in feasible for v in single}
    bounds=[]
    for n,a in sorted({(n,a) for n,a,_,_ in feasible}):
        allowed=[d for m,e,d,_ in feasible if m==n and e==a]
        bounds.append([n,a,min(allowed),max(allowed)])
    assert len(bounds)==51 and bounds[-1]==[18,16,5,14]
    assert [q[2] for q in bounds if q[0]==13]==[0,1,2]
    assert min(d for _,_,d,inc in feasible if inc==6)==5
    with open('independent_bounds.csv','w',newline='',encoding='utf8') as out:
        w=csv.writer(out);w.writerow(['shared','evaluable','min_dual','max_dual']);w.writerows(bounds)
    result=dict(source_sha256=sha256(source.read_bytes()).hexdigest(),same_numbers=nominal,
                single_swap_range=[min(v[-1] for v in swaps),max(v[-1] for v in swaps)],
                minimum_with_six_inclusions=5,conditional=True)
    print(result)
    Path('label_summary.json').write_text(json.dumps(result,indent=2)+'\n',encoding='utf8')
if __name__=='__main__':main()
```
