## Supplementary Data 3 for "What do neuronal engulfment sites reveal about individual microglia in the developing brain?": etapas.py

```
"""Reanálisis exploratorio. Python >=3.10, openpyxl 3.1.5. Ver LEEME.md.
Uso: python -B etapas.py [directorio_con_los_dos_xlsx]
Los módulos identidad e inclusion se reproducen sin cambios y leen sys.argv[1].
"""
from pathlib import Path
from itertools import permutations, combinations, product
import csv, json, sys, hashlib
from openpyxl import load_workbook
if not __debug__:
    raise RuntimeError("Ejecutar sin -O")
base=Path(__file__).resolve().parent
sources=Path(sys.argv[1]) if len(sys.argv)>1 else base/'fuentes'
f1=sources/'elife-82094-fig1-data2-v1.xlsx'
f3=sources/'elife-82094-fig3-data4-v1.xlsx'
sys.argv[1:]=[str(f3)]
import inclusion
from identidad import groups, rows, csv_out, ROOT
assert ROOT==base

def totals(R,idx):
    return tuple(map(sum,zip(*(R[r] for r in idx))))
def compare(a,b):
    return a[0]*b[1]<a[1]*b[0]
def match_cost(R,links):
    return sum(abs(R[i][k]-R[j][k]) for i,j in links for k in (0,1))
def augment(x,y):
    # Los máximos por vía son los menores totales comunes que permiten ambos éxitos.
    return tuple(max(a,b) for a,b in zip(x,y))
def subs(t,u):
    return tuple(a-b for a,b in zip(t,u))
def rowlabel(t):
    return " ".join(map(str,t))
def floor_share(x,y):
    # Mínimo de fallos que permite fracción somática inicial >= final.
    # A total de fallos dado, la peor asignación coloca todos los iniciales en soma
    # y todos los finales en ramas. El coste de igualar ambos recuentos da un límite.
    limit=sum(abs(a-b) for a,b in zip(x,y))
    for n in range(limit+1):
        for a in range(n+1):
            if (x[0]+a)*(y[1]+n-a)>=x[1]*y[0]:
                return n
    raise ArithmeticError()

def stress(R,pre,on,k):
    pairs=list(product(combinations(pre,6-k),combinations(on,6-k)))
    change=[]
    for u,v in pairs:
        a,b=totals(R,u),totals(R,v)
        assert min(sum(a),sum(b))>0
        change.append((b[0]-a[0],a[1]-b[1],compare(a,b)))
    return dict(omitidas_por_hora=k,selecciones=len(change),min_soma=min(a for a,b,c in change),
        min_caida_rama=min(b for a,b,c in change),
        min_soma_un_error=min(a-int(totals(R,u)[1]>0 or totals(R,v)[0]>0)
          for (a,b,c),(u,v) in zip(change,pairs)),
        proporcion_sube=sum(c for a,b,c in change),ambos_estrictos=sum(a>0 and b>0 for a,b,c in change))
def label_changes(x):
    for i in (0,1):
        if x[i]>0:
            yield x[0]+2*i-1,x[1]+1-2*i

allfish={}; scenarios=[]; examples=[]; tests=[]; adversarial=[]
for f,(p,q) in groups.items():
    x,y=totals(rows,p),totals(rows,q)
    t=augment(x,y)
    assert x[0]<y[0] and x[1]>y[1]
    assert compare(x,y) and min(x+y)>0
    for k in (0,1,2):
        tests.append(dict(pez=f,**stress(rows,p,q,k)))
    costs=[]
    for perm in permutations(q):
        links=list(zip(p,perm))
        c=match_cost(rows,links)
        # Segunda vía independiente del valor absoluto. Número conjunto de intentos.
        common=sum(sum(augment(rows[i],rows[j])) for i,j in links)
        assert 2*common-sum(x)-sum(y)==c
        costs.append((c,perm))
        scenarios.append(dict(pez=f,inicial=rowlabel(p),final=rowlabel(perm),fallos_minimos=c))
    assert len(costs)==720
    lo,left=min(costs)
    hi,right=max(costs)
    fixed=match_cost(rows,list(zip(p,q)))
    for name,order in [('min',left),('Cell',q),('max',right)]:
        for u,v in zip(p,order):
            ti=augment(rows[u],rows[v])
            fp,fo=subs(ti,rows[u]),subs(ti,rows[v])
            assert min(fp+fo)>=0 and subs(ti,fp)==rows[u] and subs(ti,fo)==rows[v]
            examples.append(dict(pez=f,escenario=name,inicial=u,final=v,intentos_soma_por_hora=ti[0],
                intentos_rama_por_hora=ti[1],fallo_soma_pre=fp[0],fallo_rama_pre=fp[1],
                fallo_soma_on=fo[0],fallo_rama_on=fo[1]))
    s=0
    for h,ids in enumerate([p,q]):
        for i in ids:
            for alt in label_changes(rows[i]):
                R={**rows,i:alt}
                a,b=totals(R,p),totals(R,q)
                assert sum(a)==sum(x) and sum(b)==sum(y)
                cost=min(match_cost(R,zip(p,perm)) for perm in permutations(q))
                adversarial.append(dict(pez=f,fila=i,soma=alt[0],rama=alt[1],
                    min_fraccion=floor_share(a,b),min_fijos_pez=sum(abs(k-l) for k,l in zip(a,b)),
                    min_fijos_celulas=cost,min_fijos_segun_Cell=match_cost(R,zip(p,q))))
                s+=1
    assert s>0
    allfish[f]=dict(pre=x,on=y,intentos_iguales_pez_por_hora=t,
                    max_fallos_pre_que_obligan_subida_soma=y[0]-x[0]-1,
                    max_fallos_on_que_obligan_descenso_ramas=x[1]-y[1]-1,
                    fallos_pre=subs(t,x),fallos_on=subs(t,y),
                    minimo_para_borrar_aumento_fraccion=floor_share(x,y),
                    minimo_fijos_pez=sum(abs(a-b) for a,b in zip(x,y)),
                    minimo_fijos_celulas=lo,maximo_del_minimo=hi,si_Cell_persiste=fixed)
assert len(adversarial)==53
assert [(a['minimo_fijos_pez'],a['minimo_fijos_celulas'],a['maximo_del_minimo'],a['si_Cell_persiste'])
        for a in allfish.values()]==[(13,13,21,19),(20,20,26,24),(17,17,29,27)]
csv_out('seleccion.csv',tests)
csv_out('correspondencias.csv',scenarios)
csv_out('ejemplos.csv',examples)
csv_out('etiqueta.csv',adversarial)
# Otra serie de los autores, con fallos registrados, independiente de los cálculos de la figura 3.
assert hashlib.sha256(f1.read_bytes()).hexdigest()=='24e57303a1699e2b5470662cc013a37f874dcb1cc61591d5c790b6364dc5b670'
s=load_workbook(f1,data_only=True)['Sheet1']
assert [s.cell(1,i).value for i in [1,2,3,4,5,6,10]]==['Experiment','Fish','Cell','Time (h)','BM','NBM','Failed attempts']
actual=[];summaries=[]
for u,v,e,w in [(2,6,'km162',1),(9,15,'km164',1),(18,24,'km164',2),(27,35,'km174',2)]:
    assert (s.cell(u,1).value,s.cell(u,2).value)==(e,w)
    rec=[]
    for i in range(u,v+1):
        cell,h,b,a,m=[s.cell(i,j).value for j in (3,4,5,6,10)]
        assert h>0 and min(b,a,m)>=0 and b+a>0
        n=b+a+m
        rec.append(dict(experimento=e,pez=w,fila=i,celula=cell,minutos=round(h*60),ramas=b,soma=a,
             fallos=m,todos=n,mayoria_exitos=int(b>a),mayoria_sobre_todos=int(b>a+m),
             margen=b-a-m,resiste_una_reclasificacion_en_su_fila=int(b-a-m>2)))
    actual+=rec
    summaries.append(dict(experimento=e,pez=w,filas=len(rec),
        **{col:sum(r[col] for r in rec) for col in ['ramas','soma','fallos','todos','mayoria_exitos','mayoria_sobre_todos']}))
assert [sum(r[key] for r in actual) for key in ['ramas','soma','fallos','todos']]==[218,105,207,530]
assert [r["fila"] for r in actual if r['mayoria_sobre_todos']]==[10,15,27,28,31,34]
# Efecto de un error en todo el conjunto, frente a exigir robustez individual en cada fila.
def wins(l):return sum(2*r['ramas']>r['todos'] for r in l)
once=[]
for i,row in enumerate(actual):
    for d in [-1,1]:
        if min(row['ramas']+d,row['soma']-d)>=0:
            once.append(wins([*actual[:i],{**row,'ramas':row['ramas']+d,'soma':row['soma']-d},*actual[i+1:]]))
csv_out('fig1_celulas.csv',actual)
csv_out('fig1_peces.csv',summaries)
out=dict(figura3=allfish,figura1=summaries,min_max_mayoria_con_un_error_global=[min(once),max(once)])
(ROOT/'etapas.json').write_text(json.dumps(out,indent=2)+'\n',encoding='utf-8')
print(summaries, min(once),max(once))
```
