## Supplementary Data 3 for "What do neuronal engulfment sites reveal about individual microglia in the developing brain?": identidad.py

```
"""Exploración de identificación parcial. Python 3.10+ y openpyxl 3.1.5.
Uso: python identidad.py [ruta al XLSX de la figura 3, datos fuente 4].
Fuentes, supuestos y alcance en DECISION.md. Sin acceso a la red.
"""
import csv, hashlib, json, sys
from fractions import Fraction as Q
from itertools import combinations, permutations, product
from pathlib import Path
import openpyxl

ROOT = Path(__file__).resolve().parent
FILE = "elife-82094-fig3-data4-v1.xlsx"
SRC = Path(sys.argv[1]) if len(sys.argv)>1 else ROOT.parent / "precision_20261214" / "fuentes" / FILE
SHA = "8c00402f5f349c387e54cf7078fca2046d0c02fbbd1e97130650e3cd3a1b5d84"
if hashlib.sha256(SRC.read_bytes()).hexdigest()!=SHA:
    raise ValueError("El archivo no coincide con la versión estudiada")
book = openpyxl.load_workbook(SRC, data_only=True)
s = book["Km187_DMSO_Fish1"]
starts = {"A":(53,"km188-Exp2-Fish2"),"B":(25,"km190-Exp5-Fish1"),"C":(39,"km190-Exp5-Fish2")}
rows, groups = {}, {}
for f,(n,label) in starts.items():
    assert s.cell(n,1).value==label
    groups[f] = tuple(tuple(range(i,i+6)) for i in (n,n+7))
    for block,condition in zip(groups[f],("Pre-PST-1","PST-1-ON")):
        for index,i in enumerate(block,1):
            typ,num,a,b,t=[s.cell(i,col).value for col in range(2,7)]
            assert (typ,num,a+b)==(condition,index,t) and min(a,b)>=0
            rows[i]=(a,b) # D y E. No se interpreta 0/0 como cero en G o H.
def csv_out(name, records):
    with (ROOT/name).open("w",newline="",encoding="utf-8") as fh:
        writer=csv.DictWriter(fh,fieldnames=list(records[0]),lineterminator="\n")
        writer.writeheader()
        writer.writerows(records)
def margins(i,j):
    return rows[j][0]-rows[i][0], rows[i][1]-rows[j][1]
def dual(i,j):
    return min(margins(i,j))>0
def active(i):
    return sum(rows[i])>0
def share(i):
    return Q(rows[i][0],sum(rows[i]))
def up(i,j):
    return active(i) and active(j) and share(i)<share(j)
def switches(pair):
    # Una única etiqueta de sitio puede cambiar en cualquiera de las dos filas.
    # Se preservan el propietario, el total y la correspondencia.
    x,y=map(rows.get,pair)
    for k,(a,b) in enumerate((x,y)):
        for delta in (-1,1):
            if min(a+delta,b-delta)<0:
                continue
            ns=[x,y]
            ns[k]=(a+delta,b-delta)
            yield pair[k],delta,ns[1][0]>ns[0][0] and ns[1][1]<ns[0][1]

result,checks,poss,summary=[],[],[],{}
for f,(pre,on) in groups.items():
    for h,block in enumerate((pre,on),1):
        for r in block:
            pairs=[(i,j) for i,j in product(pre,on) if r==(i if h==1 else j)]
            ok=sum(dual(*k) for k in pairs)
            g,l=map(min,zip(*(margins(*k) for k in pairs)))
            fail=next(((i,j,u,d) for i,j in pairs for u,d,z in switches((i,j)) if not z),None)
            rec=dict(pez=f,hora=h,fila=r,soma=rows[r][0],ramas=rows[r][1],
                     pares_con_ambos=ok,pares_posibles=len(pairs),
                     min_aumento_soma=g,min_descenso_ramas=l,
                     exige_ambos=int(ok==6),exige_ambos_incluso_con_un_error=int(ok==6 and fail is None))
            checks.append(rec)
            if ok==6:
                result.append(dict(**rec,ejemplo_que_pierde_garantia=str(fail)))
    # Búsqueda posterior a la observación. Mismas cuatro filas, ambos emparejamientos.
    comparable=0
    for a,b in product(combinations(pre,2),combinations(on,2)):
        if not all(up(*p) for p in product(a,b)):
            continue
        comparable+=1
        orders=[tuple(zip(a,order)) for order in permutations(b)]
        counts=[sum(dual(*p) for p in order) for order in orders]
        if sorted(counts)==[0,2]:
            poss.append(dict(pez=f,cero=str(orders[counts.index(0)]),dos=str(orders[counts.index(2)])))
    # Integración de las pruebas previas de omisión bajo la misma definición de evento.
    def sums(block):
        a,b=map(sum,zip(*(rows[i] for i in block)))
        return a,a+b
    def ratios(a,b):
        x,m=sums(a)
        y,n=sums(b)
        diff=Q(y,n)-Q(x,m)
        return diff,min([diff]+([diff-Q(1,n)] if y>0 else [])+([diff-Q(1,m)] if x<m else []))
    diff,pert=map(list,zip(*(ratios(a,b) for a,b in product(combinations(pre,4),combinations(on,4)))))
    full=[sum(dual(i,j) for i,j in zip(pre,perm)) for perm in permutations(on)]
    summary[f]=dict(pre=sums(pre),on=sums(on),n=len(diff),min_pp=round(float(min(diff)*100),4),
                    min_pp_con_error=round(float(min(pert)*100),4),inversiones=sum(d<0 for d in pert),
                    empates=sum(d==0 for d in pert),ambos_seis_comunes=[min(full),max(full)],
                    si_Cell_fuera_persistente=[[i,j] for i,j in zip(pre,on) if dual(i,j)],
                    bloques_dos_activas_por_hora_con_aumento_en_todo_enlace=comparable,
                    bloques_cero_vs_dos=sum(x["pez"]==f for x in poss))
assert [x['fila'] for x in result]==[58,36,37,51]
assert all(x["exige_ambos_incluso_con_un_error"]==0 for x in result)
assert all(v["n"]==225 and v["min_pp"]>0 for v in summary.values())
assert [sum(x) for x in zip(*(v["ambos_seis_comunes"] for v in summary.values()))]==[5,14]
assert [len(v['si_Cell_fuera_persistente']) for v in summary.values()]==[3,4,4]
# Dos formas de completar las 6 correspondencias, sin alterar los otros cuatro vínculos.
examples=[]
for idx,last in enumerate(((32,33),(33,32)),1):
    perm=(34,35,36,37)+last
    assert set(perm)==set(groups["B"][1])
    for i,j in zip(groups["B"][0],perm):
        examples.append(dict(escenario=idx,pre=i,on=j,soma_1=rows[i][0],ramas_1=rows[i][1],
            soma_2=rows[j][0],ramas_2=rows[j][1],proporcion_1=str(share(i)),
            proporcion_2=str(share(j)) if active(j) else "NA",ambos=int(dual(i,j))))
    e=examples[-6:]
    assert sum(r["ambos"] for r in e)==2*idx
    assert sum(up(r["pre"],r["on"]) for r in e)==5
# Solo se comprueba la pertenencia de las filas 36 y 37 de B. Los antecedentes deben ser distintos.
w=[]
for i,j in permutations(groups["B"][0],2):
    links=[(i,36),(j,37)]
    least=min(int(remains)+int(dual(*links[1-k])) for k,p in enumerate(links)
              for _,_,remains in switches(p))
    w.append(dict(pre_36=i,pre_37=j,minimo_con_un_error=least))
assert len(w)==30 and min(x["minimo_con_un_error"] for x in w)==1
csv_out("36_filas.csv",checks)
csv_out("cuatro_filas.csv",result)
csv_out("ejemplo_B.csv",examples)
csv_out("bloques.csv",poss)
csv_out("dos_pertenencias_B.csv",w)
data=dict(sha256=SHA,hoja=s.title,datos=summary)
(ROOT/"resumen.json").write_text(json.dumps(data,indent=2)+"\n",encoding="utf-8")
print(json.dumps(summary,ensure_ascii=False))
```
