## Supplementary Data 3 for "What do neuronal engulfment sites reveal about individual microglia in the developing brain?": inclusion.py

```
"""Número mínimo de respuestas afirmativas de inclusión, con horas intercambiables.
Se conocen filas concretas incluidas en ambas horas, sin pareja y sin restricciones adicionales.
Usa la misma lectura de Excel que identidad.py. Genera todas las soluciones mínimas.
"""
from identidad import groups, dual, switches, combinations, permutations, csv_out, ROOT, json
from math import comb, factorial
from itertools import chain

targets={"A":(58,), "B":(36,37), "C":(46,47,51)}
summary={}
solutions=[]
for fish,(pre,on) in groups.items():
    ids=pre+on
    bit={r:1<<j for j,r in enumerate(ids)}
    selected=sum(bit[i] for i in targets[fish])
    # Cada pareja con ambos cambios puede perder a lo sumo una unidad del conteo.
    vulnerable={(i,j):dual(i,j) and any(not remains for _,_,remains in switches((i,j)))
                for i in pre for j in on}
    dp=[99]*(1<<12)
    best=err=99
    inspected=matched=0
    witness=error_witness=None
    for size in range(7):
        for left in combinations(pre,size):
            for right in permutations(on,size):
                inspected+=1
                pairs=tuple(zip(left,right))
                mask=sum(bit[x] for x in left+right)
                count=sum(dual(*p) for p in pairs)
                dp[mask]=min(dp[mask],count)
                if mask & selected != selected: continue
                matched+=1
                lower=count-int(any(vulnerable[p] for p in pairs))
                if count<best:best,witness=count,pairs
                if lower<err:err,error_witness=lower,pairs
    assert inspected==sum(comb(6,k)**2*factorial(k) for k in range(7))==13327
    # Una confirmación obliga a cubrir la fila. Las demás pueden estar cubiertas o no.
    # Mínimo sobre todos los superconjuntos de cada máscara de filas obligatorias.
    for b in bit.values():
        for m in range(1<<12):
            if not m&b: dp[m]=min(dp[m],dp[m|b])
    full=dp[-1]
    assert best==full==dp[selected] and max(dp)==full
    minimal=min(m.bit_count() for m,x in enumerate(dp) if x==full)
    assert minimal==len(targets[fish])
    for m,x in enumerate(dp):
        if x==full and m.bit_count()==minimal:
            solutions.append(dict(pez=fish,filas=" ".join(str(i) for i in ids if bit[i]&m),minimo=x))
    summary[fish]=dict(enlaces_parciales=inspected,compatibles=matched,filas=targets[fish],
        minimo=best,minimo_un_error_en_este_pez=err,ejemplo_minimo=witness,
        ejemplo_pares_ante_error=error_witness,necesarias= minimal,
        maximos_garantizables_por_numero_de_respuestas=[
            max(x for m,x in enumerate(dp) if m.bit_count()==k) for k in range(13)])
total=sum(s["minimo"] for s in summary.values())
loss=max(s["minimo"]-s["minimo_un_error_en_este_pez"] for s in summary.values())
assert total==5 and total-loss==4 and sum(s['necesarias'] for s in summary.values())==6
csv_out('soluciones_minimas.csv', solutions)
(ROOT/'inclusion.json').write_text(json.dumps(dict(peces=summary,minimo=total,
    minimo_con_una_reclasificacion_en_total=total-loss),indent=2)+"\n",encoding='utf-8')
print("Minimum guarantees with one fewer answer per fish:",
      [d["maximos_garantizables_por_numero_de_respuestas"][d['necesarias']-1] for d in summary.values()])
```
