## Supplementary Data 3 for "What do neuronal engulfment sites reveal about individual microglia in the developing brain?": LEEME.md

# Supplementary Data 3 | Reading guide

From this extracted folder run python -B check_labels.py with Python 3.12 and openpyxl 3.1.5. The script reads the original Fig. 3 source data 4 worksheet, tests same-number matching and all 45 single label swaps and independently enumerates the bounds. Compare independent_bounds.csv to the four corresponding columns in Supplementary Data 2, actividad/limits.csv. These scenarios are conditional and do not validate tracks. Plotting code here is historical. See Supplementary Data 4 for the current figures. For the separate attempt example km162-1, see site_examples.csv.

## Table S10. Where did the attempts begin?

Run python -B sitios.py from the extracted folder. The script reads both worksheets and checks their file hashes and column order. Figure 1 source data 2 and Figure 3 source data 4 have different column orders and describe separate series. No observations are transferred between them. The additional analysis is exploratory.

site_summary.csv and site_examples.csv give the hypothetical allocations shown in Table S10. The 55% figure was chosen for illustration after inspection. The analysis retains each cell’s observed branch successes, soma successes and recorded failure count. Each failed attempt may have begun at either site. In site_bounds.csv the required_gap field denotes the minimum absolute within-cell difference in attempts between sites. Zero allows ties, one excludes ties, and two further excludes differences of one. For each possible number of branch failures per fish, a running table retains every attainable pair of cumulative branch failures and number of cells with a strict branch majority. No probability model is assigned. The two allocations are possibilities, not recovered annotations.

window_bounds.csv reassigns hypothetical somatic successes from the later to the earlier window according to onset. All other boundaries are resolved, sites are fixed and failures are grouped by onset. Here none means that even zero earlier failures cannot guarantee increased soma initiations. S10 is a separate reading sheet in both languages.

En la carpeta extraída, ejecutar python -B sitios.py. La tabla S10 explica la sensibilidad al momento de inicio y a la localización de los fallos. Las asignaciones propuestas son sintéticas. Las celdas y la serie de origen se conservan en los CSV y la planilla correspondiente.

# Supplementary Data 3 · Datos suplementarios 3

This archive accompanies the full manuscript. Möller et al. (2022), eLife 11:e82094. Source worksheets retain the published values. The two series are separate. A–C denote counts in the photoactivation series only. Rows in the other workbook belong to four fish with recorded failed attempts. No cross-series mapping is assumed.

Extract into a writable folder and run the following from that folder with Python 3.12.16 and openpyxl 3.1.5, without optimisation.

    python -B etapas.py
    python -B referencia.py

The first command reads both source workbooks, also runs identidad.py and inclusion.py, and enumerates missing cell links. The second calculates exact reference distributions for the other series. The 13 CSV and 4 JSON files can be regenerated offline. In seleccion.csv, omitidas_por_hora is the number of excluded rows per hour per fish. min_soma_un_error permits one site relabelling per fish. In inclusion.json, one relabelling applies to the entire series. In etapas.json, minimo_fijos_pez is the fewest hypothetical failures with unchanged attempts per site in one fish across the two hours. These failures were not recorded. The column si_Cell_persiste assumes persistent cell labels, which are unverified. The row numbers in soluciones_minimas.csv refer to Figure 3 source data 4. The archive includes the revised graphics script as a convenience copy. Run it from the extracted Supplementary_Data_1 folder using that archive’s instructions.

Para reproducir los cálculos, ejecutar las dos órdenes anteriores. En la serie de fotoactivación, las seis inclusiones se refieren a la presencia de una célula en los recuentos de la otra hora. No se exige conocer la pareja exacta. Los fallos de la otra serie no se imputan a esta. La copia de graphics.py requiere los archivos de Datos suplementarios 1.

## Fuentes


Möller K et al., *A role for the centrosome in regulating the rate of neuronal efferocytosis by microglia in vivo*, eLife 11, e82094 (2022), [artículo y métodos](https://doi.org/10.7554/eLife.82094), [CC BY 4.0](https://creativecommons.org/licenses/by/4.0/). Se incluyen en fuentes/ dos planillas públicas originales sin modificaciones. Las tablas y el código de reanálisis son material derivado de esta revisión. Las fuentes originales contienen recuentos de los autores por célula, no los fotogramas del microscopio.

- [Figura 3, datos fuente 4](https://cdn.elifesciences.org/articles/82094/elife-82094-fig3-data4-v1.xlsx). SHA-256 `8c00402f5f349c387e54cf7078fca2046d0c02fbbd1e97130650e3cd3a1b5d84`. Hoja Km187_DMSO_Fish1, varios peces. Filas 53–58 y 60–65 en A, 25–30 y 32–37 en B, 39–44 y 46–51 en C. Columnas D y E, en ese orden soma y ramas. La columna C es una etiqueta por bloque con persistencia entre horas por confirmar.
- [Figura 1, datos fuente 2](https://cdn.elifesciences.org/articles/82094/elife-82094-fig1-data2-v1.xlsx). SHA-256 `24e57303a1699e2b5470662cc013a37f874dcb1cc61591d5c790b6364dc5b670`. Sheet1, filas 2–6, 9–15, 18–24 y 27–35. D duración, E ramas, F soma y J fallos registrados. El orden de los sitios cambia de una planilla a otra. Ningún identificador se comparte entre las dos series.


## Qué cotejar


| Resultado | Archivos |
|---|---|
| Soma, ramas y selección adversa | etapas.json, seleccion.csv |
| 28 células y cuatro peces, comparaciones y referencia | fig1_celulas.csv, fig1_peces.csv, comparaciones.csv, referencia.json |
| Mínimos hipotéticos de fallos, correspondencias y etiquetas de sitio | etapas.json, correspondencias.csv, ejemplos.csv, etiqueta.csv |
| Inclusiones y trayectorias hipotéticas de la revisión anterior | inclusion.json, soluciones_minimas.csv, resumen.json, 36_filas.csv, cuatro_filas.csv, bloques.csv, ejemplo_B.csv, dos_pertenencias_B.csv |

En comparaciones.csv el signo −1 representa una inversión, 0 un empate en al menos una medida y 1 un orden concordante. Las fracciones se guardan como texto racional. En cada estrato se fijan éxitos y fallos por célula y el total de éxitos por rama. Para un par con n y m éxitos dentro de N con B etiquetas de rama, el peso exacto de asignar i y j etiquetas de rama es C(n,i) C(m,j) C(N−n−m,B−i−j) / C(N,B). Se suman las probabilidades de inversión por linealidad de la esperanza, sin suponer pares independientes.

En etapas.json, minimo_para_borrar_aumento_fraccion cuenta los fallos necesarios para que la proporción de intentos en soma pueda empatar o descender, otra pregunta. Se reparten de la forma más adversa, en soma antes o en ramas después. El resultado coincide aquí con minimo_fijos_pez para los tres peces. No es una identidad general. El texto se centra en la condición más concreta de igualdad de los recuentos de intentos por vía. Ningún fallo de la figura 1 se añade a la figura 3.

En ejemplos.csv se indican fallos hipotéticos para asignaciones completas de coste mínimo, coste máximo y etiquetas Cell persistentes. La expresión "máximo" se refiere al mayor de los mínimos. En etiqueta.csv se cambia una etiqueta por vez y se vuelven a minimizar los costes. Hay 53 cambios distintos de fila y dirección. En los cálculos de pertenencia, las respuestas afirmativas obligan a incluir cada fila sin fijar su pareja. Una trayectoria visible por sí sola no acredita inclusión.

La verificación informática comprueba los resultados bajo los supuestos expresados. Las correspondencias, los intentos latentes y su clasificación clínica o biológica siguen sujetos a evidencia independiente.
