## Supplementary Data 3 for "What do neuronal engulfment sites reveal about individual microglia in the developing brain?": referencia.py

```
"""Comparaciones descriptivas dentro de pez y duración. Primero ejecutar etapas.py."""
import csv, json
from itertools import combinations,groupby
from fractions import Fraction as F
from math import comb
from pathlib import Path
base=Path(__file__).resolve().parent
rows=[]
with (base/"fig1_celulas.csv").open(encoding="utf-8") as src:
    for d in csv.DictReader(src):
        rows.append({k:(int(v) if k!='experimento' else v) for k,v in d.items()})
def keys(r):return r['experimento'],r['pez'],r['minutos']
def sign(x):return int(x>0)-int(x<0)
def probs(b,n,m):
    return F(b,n),F(b,m)
def compare(i,j,n1,n2,m1,m2):
    return sign(i*n2-j*n1)*sign(i*m2-j*m1)
def choose(n,k):
    return comb(n,k) if 0<=k<=n else 0
pairs=[]
nullA=nullB=F(0)
for key,group in groupby(sorted(rows,key=keys),key=keys):
    rs=list(group)
    n=sum(r["ramas"]+r["soma"] for r in rs)
    b=sum(r["ramas"] for r in rs)
    denom=comb(n,b)
    for r in rs:
        ni=r["ramas"]+r["soma"]
        for k in range(ni+1):
            weight=F(comb(ni,k)*choose(n-ni,b-k),denom)
            nullA+=weight*(2*k>ni)
            nullB+=weight*(2*k>r["todos"])
    for x,y in combinations(rs,2):
        n1,n2=[r["ramas"]+r['soma'] for r in (x,y)]
        m1,m2=x['todos'],y['todos']
        b1,b2=x['ramas'],y['ramas']
        sel=compare(b1,b2,n1,n2,m1,m2)
        tot=num=0
        for i in range(n1+1):
            for j in range(n2+1):
                w=comb(n1,i)*comb(n2,j)*choose(n-n1-n2,b-i-j)
                tot+=w
                if compare(i,j,n1,n2,m1,m2)==-1:num+=w
        assert tot==denom
        robust=[]
        for h,k in [(1,-1),(1,1),(2,-1),(2,1)]:
            i,j=b1+k*(h==1),b2+k*(h==2)
            if 0<=i<=n1 and 0<=j<=n2:
                robust.append(compare(i,j,n1,n2,m1,m2))
        pairs.append(dict(exp=key[0],pez=key[1],minutos=key[2],fila_i=x['fila'],fila_j=y['fila'],
            rama_exitos_i=str(F(b1,n1)),rama_exitos_j=str(F(b2,n2)),
            rama_todos_i=str(F(b1,m1)),rama_todos_j=str(F(b2,m2)),signo=sel,
            inversion_estable_un_error=int(sel==-1 and all(z==-1 for z in robust)),
            inversion_esperada=str(F(num,denom))))
assert len(pairs)==49 and sum(r['signo']==-1 for r in pairs)==8
with (base/"comparaciones.csv").open("w",encoding="utf-8",newline="") as dst:
    cw=csv.DictWriter(dst,fieldnames=list(pairs[0]),lineterminator="\n")
    cw.writeheader()
    cw.writerows(pairs)
p=sum(F(r['inversion_esperada']) for r in pairs)
v=dict(esperadas_mayoria_exitos=float(nullA),esperadas_mayoria_todos=float(nullB),esperadas_inversiones=float(p),
       suma_exacta=str(p),observadas={k:sum(r['signo']==k for r in pairs) for k in [-1,0,1]},
       robustas=sum(r['inversion_estable_un_error'] for r in pairs))
(base/'referencia.json').write_text(json.dumps(v,indent=2)+'\n',encoding='utf-8')
print(v)
```
