## Supplementary Data 3 for "What do neuronal engulfment sites reveal about individual microglia in the developing brain?": S10_ES.docx

**El mismo total admite dos repartos celulares**

En el primer pez se registraron 43 captaciones en ramas, 19 en el soma y 43 fallos. ¿En cuántas de las cinco células predominaban los intentos en ramas? Supongamos que 15 fallos empezaron en ramas. Eso da 58 intentos en ramas de 105 en total. Todavía importa qué célula hizo cada intento.

**Dos ejemplos posibles en el primer pez**

| **Fila de la planilla** | **Intentos** | **Éxitos en ramas** | **Fallos en ramas Ejemplo 1 / 2** | **Intentos en ramas Ejemplo 1 / 2** |
| --- | --- | --- | --- | --- |
| **2** | 22 | 8 | 13 / 4 | 21 / 12 |
| **3** | 18 | 6 | 1 / 4 | 7 / 10 |
| **4** | 30 | 15 | 1 / 1 | 16 / 16 |
| **5** | 16 | 6 | 0 / 3 | 6 / 9 |
| **6** | 19 | 8 | 0 / 3 | 8 / 11 |

En la fila 3, de 18 intentos, siete empezarían en ramas en el primer ejemplo y diez en el segundo. Al sumar las filas, los dos repartos dan 58 intentos en ramas, pero predominan en dos células en el primero y en cinco en el segundo.

**El mismo contraste en los cuatro peces**

| **Serie y pez** | **Células** | **Intentos en ramas / total** | **Células con mayoría en ramas¹** |
| --- | --- | --- | --- |
| **km162-1** | 5 | 58 / 105 | 2–5 |
| **km164-1** | 7 | 84 / 153 | 2–6 |
| **km164-2** | 7 | 65 / 119 | 3–6 |
| **km174-2** | 9 | 84 / 153 | 4–8 |

¹ Extremos compatibles en un escenario ilustrativo elegido tras ver los datos. Fijamos en cada pez un 55 % de intentos en ramas, redondeado a un recuento entero. En cada célula exigimos una diferencia de al menos dos intentos entre sitios y mantuvimos los éxitos por sitio y el total de fallos. Los sitios de los fallos son hipotéticos. Se supone que cada intento conserva su sitio. No son intervalos de confianza.

**Otra serie. ¿Cuándo empezó la captación?**

En B, si q de los 14 éxitos en el soma de la segunda hora empezaron en la primera, por inicio se comparan 7 + q y 14 − q. Si los demás límites están resueltos y q ≤ 3, hasta 6 − 2q fallos iniciales obligan a un aumento de intentos en el soma. Para q = 0, 1, 2 y 3 son 6, 4, 2 y 0. Con cuatro cruces, ni cero fallos iniciales bastan para garantizarlo. El número de cruces se desconoce.
