## Supplementary Data 3 for "What do neuronal engulfment sites reveal about individual microglia in the developing brain?": sitios.py

```
"""Exploratory sensitivity. Run inside the extracted Supplementary_Data_3 folder.
Python 3.12 and openpyxl 3.1.5. No simulations or external input.
"""
from pathlib import Path
from itertools import groupby
import hashlib, csv, json
from openpyxl import load_workbook
ROOT=Path(__file__).resolve().parent
def source(key,expected):
    path=ROOT/'fuentes'/f'elife-82094-{key}-v1.xlsx'
    assert hashlib.sha256(path.read_bytes()).hexdigest()==expected
    w=load_workbook(path,read_only=True,data_only=True)
    rows=list(w.worksheets[0].values)
    w.close()
    return [None]+rows
def save(name,out):
    with (ROOT/name).open('w',encoding='utf-8',newline='') as file:
        w=csv.DictWriter(file,list(out[0]),lineterminator='\n')
        w.writeheader()
        w.writerows(out)
raw=source('fig1-data2','24e57303a1699e2b5470662cc013a37f874dcb1cc61591d5c790b6364dc5b670')
assert raw[1][4:6]==('BM','NBM') and raw[1][9].strip()=='Failed attempts'
groups=[range(2,7),range(9,16),range(18,25),range(27,36)]
all_bounds=[];witnesses=[];summaries=[]
# x is the unobserved number of failures beginning at a branch.
# Compress joint assignments by total x and number of cells with a strict branch majority.
def states(g,margin):
    d={(0,0):()}
    for _,b,s,f in g:
        nxt={}
        for x in range(f+1):
            delta=b+x-(s+f-x)
            if abs(delta)<margin:continue
            for (t,m),w in d.items():
                nxt.setdefault((t+x,m+int(delta>0)),w+(x,))
        d=nxt
    return d
for block in groups:
    exp,fish=raw[block.start][:2]
    key=str(exp)+'-'+str(fish)
    g=[(i,raw[i][4],raw[i][5],raw[i][9]) for i in block]
    B,S,F=[sum(r[j] for r in g) for j in (1,2,3)]
    N=B+S+F;n=len(g)
    assert all(type(v)==int and v>=0 for r in g for v in r)
    assert len(set(raw[i][2] for i in block))==n
    # 55% chosen after inspection as a common, illustrative group majority.
    target=(55*N+50)//100
    k=target-B
    for margin in (0,1,2):
        d=states(g,margin)
        possible=[]
        for u in range(F+1):
            vals=sorted(m for h,m in d if u==h)
            if not vals:continue
            row=dict(series=key,cells=n,attempts=N,required_gap=margin,branch_failures=u,branch_attempts=B+u,
                     min_cells=min(vals),max_cells=max(vals),possible_cells=' '.join(map(str,vals)))
            all_bounds.append(row)
            if 2*(B+u)>N and 2*min(vals)<n<2*max(vals):possible.append(u)
        if margin==0:
            assert min(m for t,m in d)==sum(b>s+f for _,b,s,f in g)
            assert max(m for t,m in d)==sum(b+f>s for _,b,s,f in g)
        if margin==2:
            assert k in possible and possible==list(range(min(possible),max(possible)+1))
            vals=[m for t,m in d if t==k]
            summaries.append(dict(series=key,cells=n,branch_success=B,soma_success=S,failures=F,
                            attempts=N,illustrative_branch_attempts=target,illustrative_branch_failures=k,
                            min_cells=min(vals),max_cells=max(vals),start_reversal=min(possible),end_reversal=max(possible)))
            for case,q in [('low',min(vals)),('high',max(vals))]:
                x=d[(k,q)]
                assert sum(x)==k and sum(b+i>s+f-i for (_,b,s,f),i in zip(g,x))==q
                for (r,b,s,f),u in zip(g,x):
                    assert abs((b+u)-(s+f-u))>=2 and 0<=u<=f
                    witnesses.append(dict(series=key,synthetic=case,xlsx_row=r,branch_success=b,soma_success=s,failures=f,
                              hypothetical_branch_failures=u,hypothetical_soma_failures=f-u,
                              branch_attempts=b+u,soma_attempts=s+f-u))
assert [(r['min_cells'],r['max_cells']) for r in summaries]==[(2,5),(2,6),(3,6),(4,8)]
assert [sum(r[k] for r in summaries) for k in ['branch_success','soma_success','failures','attempts']]==[218,105,207,530]
assert [sum(2*b>b+s for block in groups for i in block for b,s in [raw[i][4:6]])]==[24]
assert sum(2*raw[i][4]>sum(raw[i][j] for j in (4,5,9)) for block in groups for i in block)==6
assert sum(2*(raw[i][4]+raw[i][9])>sum(raw[i][j] for j in (4,5,9)) for block in groups for i in block)==28
save('site_bounds.csv',all_bounds);save('site_examples.csv',witnesses);save('site_summary.csv',summaries)
# Separate series. Only the window assignment of somatic successes changes.
p=source('fig3-data4','8c00402f5f349c387e54cf7078fca2046d0c02fbbd1e97130650e3cd3a1b5d84')
assert p[1][3:5]==('NBM','BM')
limits=[]
for code,r0,r1 in [('A',53,60),('B',25,32),('C',39,46)]:
    a,b=[sum(p[i][3] for i in range(start,start+6)) for start in (r0,r1)]
    for q in range(b+1):
        diff=(b-q)-(a+q)
        limits.append(dict(fish=code,first_soma=a,next_soma=b,hypothetical_carryover=q,
            gain_by_start=diff,largest_total_first_failures_for_forced_gain=diff-1 if diff>0 else 'none'))
        for F in range(0,20):
            # Even if every first-window failure began at the soma and no later failures did.
            assert all((b-q)>(a+q+x) for x in range(F+1))==(F<diff)
assert [v['largest_total_first_failures_for_forced_gain'] for v in limits if v['fish']=='B'][:5]==[6,4,2,0,'none']
save('window_bounds.csv',limits)
print('OK. Individual data from two unlinked series. Examples are synthetic.')
```
