## Supplementary Data 4 for "What do neuronal engulfment sites reveal about individual microglia in the developing brain?": datos.py

```
"""Replicate numerical layers from self-contained tables. Python 3.10+."""
from pathlib import Path
from fractions import Fraction as Q
from statistics import median,mean
from itertools import combinations,product
import csv,hashlib,math
root=Path(__file__).resolve().parent
def source(folder):
    global home
    home=Path(folder)
    for line in (home/'inputs.sha256').read_text().splitlines():
        sha,key=line.split('  ',1)
        assert hashlib.sha256((home/key).read_bytes()).hexdigest()==sha
def read(key):
    with (home/'input'/key).open(encoding='utf-8-sig',newline='') as f:return list(csv.DictReader(f))
def save(key,data):
    with (home/key).open('w',newline='',encoding='utf-8') as f:
        w=csv.DictWriter(f,list(data[0]));w.writeheader();w.writerows(data)
def neonatal():
    g=read('groneck.csv')
    lo,hi=[list(map(int,[r[k] for k in ('low','median','high')])) for r in g]
    assert [(r['day'],r['n'],r['free_detected']) for r in g]==[('10','9','1'),('14','9','0')]
    bound=math.sqrt((hi[1]+.5)*(hi[2]+.5)/(lo[1]-.5)/(lo[0]-.5))
    assert .58050<bound<.58051
    save('group.csv',[dict(n=8,GM_factor_cap=bound,lower_relative_fall=1-bound,SC_break_even=1/bound)])
    dav=read('davies.csv')
    def limits(x):
        n,c,e=map(int,[x[k] for k in ['N','AAT','activity']])
        return n,n-e,list(range(max(0,c-e),min(c,n-e)+1))
    n,m,u=limits(dav[0]);j,l,v=limits(dav[1])
    ds=[dict(CLD=a,RDS=b,all_pp=float(100*(Q(a,n)-Q(b,j))),negative_pp=float(100*(Q(a,m)-Q(b,l)))) for a,b in product(u,v)]
    save('bands.csv',ds)
    assert len(ds)==9 and min(z['negative_pp'] for z in ds)>26
    tab=lambda k:{i['id'].upper():i for i in read(k)}
    birth,cap,oc,cap2=map(tab,('tabla1.csv','activity.csv','sluis_t3.csv','sluis_t2.csv'))
    group=[k for k in birth if int(birth[k]['gestacion_semanas'])<37 and int(birth[k]['edad_dias'])<28 and k in oc and oc[k]['C']!='ND' and cap[k]['R']!='ND']
    assert group==list('DGHIJKLMPQ')
    rows=[]
    for k in group:
        A,R,C,L=map(int,[cap[k]['A'],cap[k]['R'],oc[k]['C'],oc[k]['L']])
        assert int(cap2[k]['R'])==R and A>=C
        U=A-C;gap=R-U
        # C derived from A. Vary A, R and bound fraction f, not C independently.
        # R and A rounded by 5 units; sensitivity independent of the paper's assay uncertainty.
        frac=Q(C,A)
        out=dict(id=k,A=A,C=C,free=L,capacity=R,A_minus_C=U,gap=gap,frac_proxy=float(frac),
                 max_fraction_for_AAT_only=float(1-Q(R,A)),gap_after_5_units=float(max(0,R-5)-(A+5)*(1-frac)))
        for e in [5,10,15]:
            r=max(0,R-5)*(1-Q(e,100));a=(A+5)*(1+Q(e,100));f=max(Q(0),frac-Q(5,100))
            out['gap_worst_'+str(e)]=float(r-a*(1-f))
            out['max_fraction_'+str(e)]=float(1-r/a)
        rows.append(out)
    save('S25.csv',rows)
    assert [(r['id'],r['gap']) for r in rows if r['gap']>0]==[('D',208),('H',5)]
    assert [r['id'] for r in rows if r['gap_worst_5']>0]==['D'] and not any(r['gap_worst_10']>0 for r in rows)
    # All ten pools, then the same seven target infants whose reported activity is zero.
    perf=[];errors=[]
    for r in rows:
        donors=[x for x in rows if x!=r]
        pools=[[x['capacity'] for x in donors if p(x)] for p in (
            lambda x:True,lambda x:bool(x['free'])==bool(r['free']),lambda x:bool(x['free'])==bool(r['free']) and bool(x['C'])==bool(r['C']))]
        err=lambda a:abs(median(a)-r['capacity'])
        errors.append(dict(id=r['id'],free=r['free'],all=err(pools[0]),activity=err(pools[1]),both=err(pools[2]),size=mean(err(t) for t in combinations(pools[1],len(pools[2])))))
    save('errors.csv',errors)
    for q in [errors,[r for r in errors if r['free']==0]]:
        perf.append(dict(n=len(q),**{k:mean(x[k] for x in q) for k in ['all','activity','both','size']}))
    assert [round(r[k],1) for r in perf for k in ['all','activity','both']]==[256,83,95,78.6,75.7,92.9]
    assert round(perf[1]['size'],1)==86.9
    assert all(q['both']-q['activity']==int(next(t['change_in_absolute_error'] for t in read('infants.csv') if t['id']==q['id'])) for q in errors if q['free']==0)
    save('estimates.csv',perf)
    return lo,hi,bound,ds,rows,perf
def micro():
    raw=read('36_filas.csv')
    out=[]
    for a,b in product('ABC','12'):
        r=[q for q in raw if q['pez']==a and q['hora']==b];assert len(r)==6
        out.append(dict(fish=a,period=b,branch=sum(int(k['ramas']) for k in r),soma=sum(int(k['soma']) for k in r)))
    save('events.csv',out)
    a=[r for r in raw if r['pez']=='A' and (r['hora']=='2' or r['fila']=='58')]
    assert len(a)==7 and min(int(k['soma']) for k in a[1:])==1 and max(int(k['ramas'])+int(k['soma']) for k in a[1:])==4
    c=sorted([r for r in read('candidates.csv') if r['field']=='C' and r['mark']=='14' and r['label'] in ['3','4']],key=lambda q:q['label'])
    op,=[r for r in read('optical_paths.csv') if r['frame']=='65' and r['neighbors']=='6' and all(r[k]=='0' for k in ['dx','dy','dz'])]
    assert len(c)==2 and [op['level3'],op['level4']]==['120','421']
    data=[]
    for k in c:
        profile,=[p for p in read('morph_profiles.csv') if p['field']=='C' and p['on']=='1' and p['xlsx_row']==k['row']]
        v=[y for t,y in sorted((int(p['t']),float(p['Sphericity'])) for p in read('morph_frames.csv') if p['field']=='C' and p['on']=='1' and p['start_object']==profile['start_object'])]
        assert len(v)==10
        diff=100*((math.prod(v[5:])/math.prod(v[:5]))**.2-1)
        assert abs(diff-float(k['psi_change_pct']))<.001
        data.append(dict(label=k['label'],movement_um=k['spot_distance'],surface_um=k['segment_distance'],level=int(op['level'+k['label']]),change=diff,**{'f'+str(i+61):x for i,x in enumerate(v)}))
    save('M3_14.csv',data)
    return out,a,c,data
if __name__=='__main__':
    source(root)
    if (root/'input/groneck.csv').exists():neonatal()
    else:micro()
```
