## Supplementary Data 4 for "What do neuronal engulfment sites reveal about individual microglia in the developing brain?": Fig1_EN.pdf

### a Engulfment sites shifted in all three fish

PST-1 exposure preceded both hours. Light activation began in hour two. One symbol per engulfment.

● **Branches** ■ **Soma**

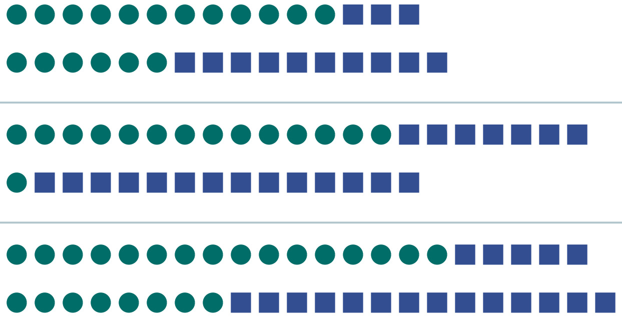

| Fish | | Branch + soma | Total |
|---|---|---|---|
| **A** | Before | 12 + 3 | **15** |
| | During | 6 + 10 | **16** |
| **B** | Before | 14 + 7 | **21** |
| | During | 1 + 14 | **15** |
| **C** | Before | 16 + 5 | **21** |
| | During | 8 + 14 | **22** |

### b Fish A. What could have happened to the cell in row 58?

If counted again, it must match one of the six rows in the second hour.

**Before · row 58**

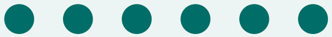

**6 on branches, 0 on soma**

Cell total = 6

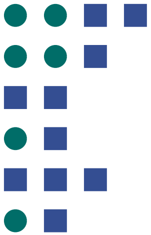

| During | | Total |
|---|---|---|
| Row 60 | 2 + 2 | **4** |
| Row 61 | 2 + 1 | **3** |
| Row 62 | 0 + 2 | **2** |
| Row 63 | 1 + 1 | **2** |
| Row 64 | 0 + 3 | **3** |
| Row 65 | 1 + 1 | **2** |

**In any possible match, this cell’s total would fall from 6 to at most 4.**

The total in A rose from 15 to 16. It is unknown whether the cell in row 58 was counted again.
