## Supplementary Data 4 for "What do neuronal engulfment sites reveal about individual microglia in the developing brain?": Fig1_ES.pdf

### a En los tres peces cambió el sitio de las captaciones

La exposición a PST-1 precedió a ambas horas. Se activó en la segunda. Un símbolo por captación.

| Pez | | ● Ramas ■ Soma | Ramas + soma | Total |
|---|---|---|---|---|
| **A** | Antes | ●●●●●●●●●●●●■■■ | 12 + 3 | **15** |
| | Durante | ●●●●●●■■■■■■■■■■ | 6 + 10 | **16** |
| **B** | Antes | ●●●●●●●●●●●●●●■■■■■■■ | 14 + 7 | **21** |
| | Durante | ●■■■■■■■■■■■■■■ | 1 + 14 | **15** |
| **C** | Antes | ●●●●●●●●●●●●●●●●■■■■■ | 16 + 5 | **21** |
| | Durante | ●●●●●●●●■■■■■■■■■■■■■■ | 8 + 14 | **22** |

### b Pez A. ¿Qué pudo ocurrirle a la célula de la fila 58?

Si volvió a contarse, debe corresponderle una de las seis filas de la segunda hora.

**Antes · fila 58**

●●●●●●

**6 en ramas y 0 en soma**

Total de la célula = 6

| Durante | | | Total |
|---|---|---|---|
| Fila 60 | ●●■■ | 2 + 2 | **4** |
| Fila 61 | ●●■ | 2 + 1 | **3** |
| Fila 62 | ■■ | 0 + 2 | **2** |
| Fila 63 | ●■ | 1 + 1 | **2** |
| Fila 64 | ■■■ | 0 + 3 | **3** |
| Fila 65 | ●■ | 1 + 1 | **2** |

**En cualquier pareja posible, el total de la célula bajaría de 6 a 4 o menos.**

En A, el total pasó de 15 a 16. Se desconoce si la célula de la fila 58 se contó en la segunda hora.
