## Supplementary Data 4 for "What do neuronal engulfment sites reveal about individual microglia in the developing brain?": Fig2_EN.pdf

### a Which of the two cells does the engulfment mark belong to?

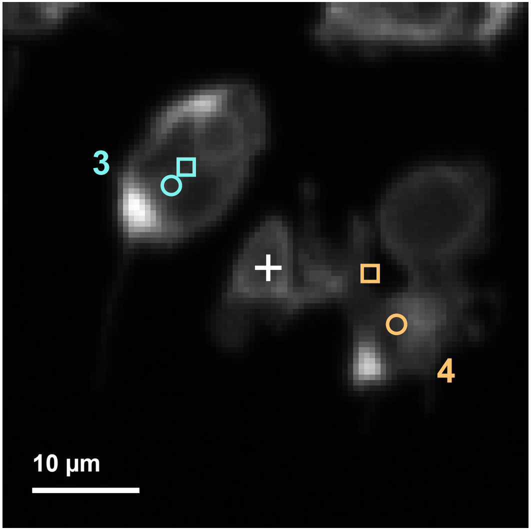


Field M3, mark 14, frame 65. Maximum projection of 36 planes.

#### Distance to the + mark (µm)

| | 3 | 4 |
| --- | --- | --- |
| ○ Movement point | **11.85** | 13.07 |
| □ Surface center | 12.11 | **9.52** |

#### Signal continuity in 3D

Intensity threshold that preserves a connection

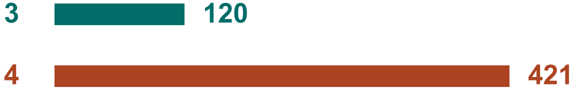


**Signal favors cell 4. The link remains unconfirmed.**

### b The direction of sphericity change depends on the candidate

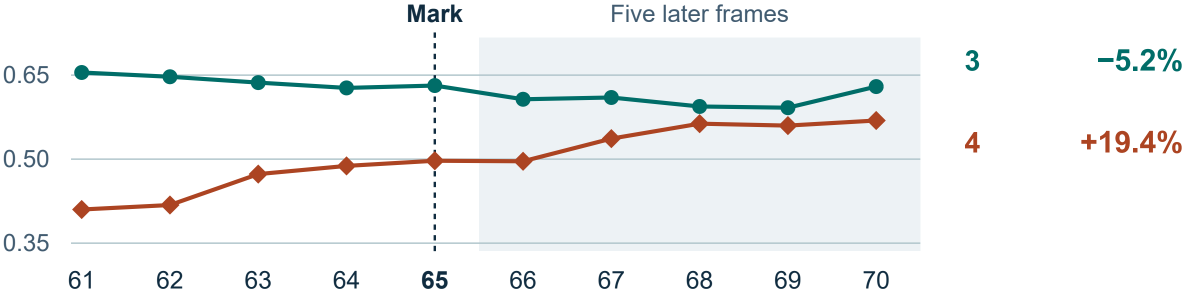


Change in geometric mean sphericity from frames 61–65 to frames 66–70.
