## Supplementary Data 4 for "What do neuronal engulfment sites reveal about individual microglia in the developing brain?": Fig2_ES.pdf

### **a** ¿A cuál de las dos células corresponde la marca de captación?

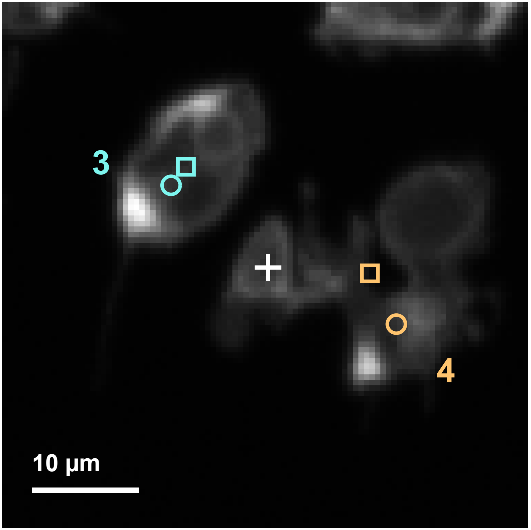


Campo M3, marca 14, imagen 65. Proyección máxima de 36 planos.

#### Distancia a la marca + (µm)

| | 3 | 4 |
| --- | --- | --- |
| ○ Punto de movimiento | **11,85** | 13,07 |
| □ Centro de superficie | 12,11 | **9,52** |

#### Continuidad de la señal en 3D

Umbral de intensidad para conservar la conexión

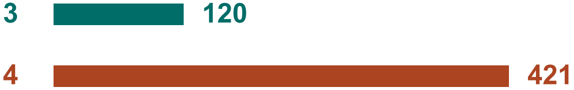


**La señal favorece a la célula 4. Falta confirmar el enlace.**

### **b** La dirección del cambio de esfericidad depende de la candidata

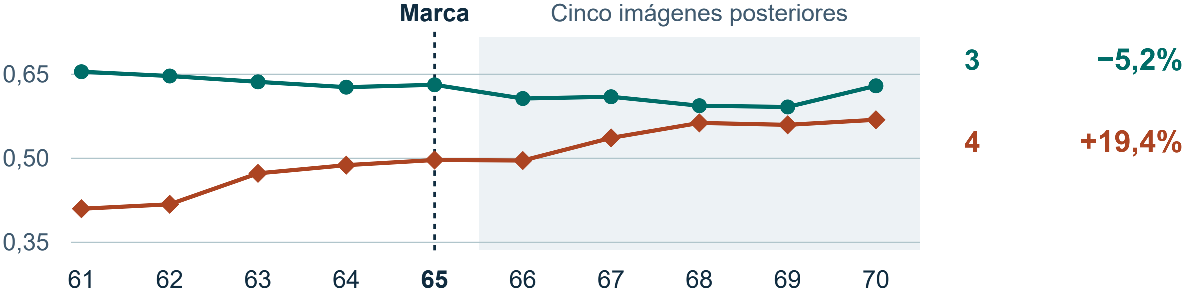


Cambio de la media geométrica de la esfericidad de las imágenes 61–65 a las 66–70.
