## Supplementary Data 4 for "What do neuronal engulfment sites reveal about individual microglia in the developing brain?": figuras.py

```
"""Vector charts for the two reanalyses. Run separately in each archive. No network."""
import os,sys,math,io
from pathlib import Path
from reportlab.pdfgen import canvas
from reportlab.lib.colors import HexColor
from reportlab.pdfbase import pdfmetrics
from reportlab.pdfbase.ttfonts import TTFont
from reportlab.lib.utils import ImageReader
import pypdfium2 as pdf
from PIL import Image
import datos
root=Path(__file__).resolve().parent
datos.source(root)
fontpath=Path(os.environ.get('FONTS','C:/Windows/Fonts'))
for name,file in [('R','arial.ttf'),('B','arialbd.ttf')]:pdfmetrics.registerFont(TTFont(name,str(fontpath/file)))
ink='#102C40';mut='#415B70';sea='#006D68';coral='#AC4422';blue='#344E92';rule='#B0C5CB';fade='#ECF5F3';lilac='#F0F3FA';gray='#EDF2F5';white='#FFFFFF'
W=470
def L(a,b):return a if es else b
def fmt(a,n=1,plus=False):
    t=(('%+.' if plus else '%.')+str(n)+'f')%a
    return (t.replace('.',',') if es else t).replace('-','−')
def start(num,h):
    global c,H,path,positions
    H=h;positions=[];path=root/(num+'_'+('ES' if es else 'EN'))
    c=canvas.Canvas(str(path)+'.pdf',pagesize=(W,h),invariant=1)
    c.setTitle(num+'  /  '+('ES' if es else 'EN'));c.setAuthor('COSMOS')
def tx(x,y,s,z=9.8,b=False,col=ink,a='l',maxw=None):
    s=str(s);font='B' if b else 'R';w=pdfmetrics.stringWidth(s,font,z)
    if maxw and w>maxw:z=z*maxw/w;w=maxw
    if z<8.2:print('SMALL',path.name,round(z,1),s)
    x-={'l':0,'c':w/2,'r':w}[a]
    if x<-.1 or x+w>W+.1 or y+z/4>H or y<z*.68:print('EDGE',path.name,x,y,s)
    for x0,x1,y0,t in positions:
        if abs(y-y0)<min(8,z*.7) and min(x+w,x1)-max(x,x0)>1:print('OVERLAP',path.name,s,t)
    positions.append((x,x+w,y,s));c.setFillColor(HexColor(col));c.setFont(font,z);c.drawString(x,H-y,s)
def line(x,y,x1,y1,col=rule,w=.7,dash=None):
    c.saveState();c.setStrokeColor(HexColor(col));c.setLineWidth(w)
    if dash:c.setDash(dash)
    c.line(x,H-y,x1,H-y1);c.restoreState()
def bar(x,y,w,h,col=fade,stroke=None):
    c.setFillColor(HexColor(col))
    if stroke:c.setStrokeColor(HexColor(stroke));c.setLineWidth(1)
    c.rect(x,H-y-h,w,h,fill=1,stroke=bool(stroke))
def dot(x,y,r,col=sea,fill=None,shape='o'):
    c.setFillColor(HexColor(fill or col));c.setStrokeColor(HexColor(col));c.setLineWidth(1.2)
    if shape=='o':c.circle(x,H-y,r,stroke=1,fill=1)
    elif shape=='s':c.rect(x-r,H-y-r,r*2,r*2,fill=1,stroke=1)
    else:
        p=c.beginPath();p.moveTo(x,H-y+r*1.25);p.lineTo(x+r*1.25,H-y);p.lineTo(x,H-y-r*1.25);p.lineTo(x-r*1.25,H-y);p.close();c.drawPath(p,fill=1,stroke=1)
def title(y,let,s):
    if y>22:line(3,y-17,W-3,y-17,rule,.8)
    tx(4,y,let,13.5,True,sea);tx(25,y,s,12.4,True,ink,maxw=440)
def end():
    c.showPage();c.save()
    with pdf.PdfDocument(str(path)+'.pdf') as d:
        img=d[0].render(scale=600/72).to_pil().convert('RGB')
        img.save(str(path)+'.tif',compression='tiff_lzw',dpi=(600,600))
        img.thumbnail((2250,3250),Image.Resampling.LANCZOS);img.save(str(path)+'.png')
        img.thumbnail((730,1060),Image.Resampling.LANCZOS);img.save(str(path)+'_proof.png')
def E1():
    lo,hi,cap,ds,rows,perf=E
    start('Fig1',452)
    title(14,'A',L('El máximo del día 14 quedó por debajo de la mediana inicial','The day 14 maximum was below the initial median'))
    tx(4,34,L('Complejo EN–AAT por componente secretor de IgA (ng/µg)','NE–AAT complex per IgA secretory component (ng/µg)'),9.6,False,mut)
    tx(425,33,L('Actividad libre','Free activity'),9.6,True,ink,'c')
    tx(425,45,L('detectable','detected'),9.6,False,mut,'c')
    X=lambda x:67+x*2.56
    bar(X(45),49,X(79)-X(45),88,fade)
    line(X(45),49,X(45),99,sea,.7,[2,2]);line(X(79),74,X(79),137,sea,.7,[2,2])
    for j,(v,y) in enumerate([(lo,69),(hi,118)]):
        tx(4,y+3,L('Día ','Day ')+str(10+4*j),10.8,True)
        a,b,d=map(X,v);line(a,y,d,y,ink,1.45)
        for k in (a,d):line(k,y-4,k,y+4,ink,1.3)
        dot(b,y,3.7,sea)
        for i,(x,n) in enumerate(zip((a,b,d),v)):tx(x,y-9,n,10.5,True,sea if i==1 else ink,'c')
        tx(425,y+4,['1 / 9','0 / 9'][j],11,True,ink,'c')
    tx((X(79)+X(45))/2,94,'45 < 79',10,True,sea,'c')
    tx(4,151,L('Cada línea abarca el mínimo y el máximo. El punto señala la mediana.','Each line spans the minimum and maximum. The dot marks the median.'),9.4,False,mut)
    title(183,'B',L('¿En cuántos niños con dos pruebas negativas bajó el cociente?','How many infants who tested negative twice had a lower ratio?'))
    tx(4,202,L('Con nueve pares completos y rangos mínimo–máximo, al menos cuatro de los ocho.','With nine complete pairs and minimum–maximum ranges, at least four of the eight.'),9.7,False,mut)
    for i in range(9):
        x=5+i*27;bar(x,216,24,23,sea if i>=4 else gray)
        tx(x+12,231,i+1,10.8,True,white if i>=4 else mut,'c')
    tx(59,254,L('Posición','Rank'),9.6,False,mut,'c')
    tx(180,254,L('Cinco valores ≥79','Five values ≥79'),9.5,True,sea,'c')
    tx(264,218,L('Los nueve acabaron en 45 o menos.','All nine ended at 45 or below.'),9.6,True,ink)
    tx(264,234,L('A lo sumo uno de los cinco tuvo','At most one of the five had'),9.6)
    tx(264,248,L('actividad libre detectable.','detectable free activity.'),9.6)
    tx(264,267,'5 − 1 = 4',13.7,True,sea)
    title(298,'C',L('¿Cuánto tuvo que bajar la media geométrica del cociente?','How far did the geometric mean of the ratio have to fall?'))
    tx(4,317,L('Los ocho con dos pruebas negativas. Se admite un redondeo de ±0,5 ng/µg en cada visita.','Eight infants tested negative twice. Values allow for rounding of ±0.5 ng/µg at each visit.'),9.4,False,mut)
    for j,vals in enumerate([[21.5,78.5],[12.5,45.5]]):
        y=331+30*j
        tx(4,y+16,L('Día ','Day ')+str(10+4*j),10,True)
        for i in range(8):
            x=58+i*50.8;bar(x,y,47.7,23,fade if j==0 else lilac)
            tx(x+23.8,y+15.6,['≥','≤'][j]+fmt(vals[i//4]),10,True,sea if j==0 else blue,'c')
    tx(4,404,L('Las posiciones de ambos días pueden corresponder a niños distintos.','The infant at a given rank can differ between visits.'),9.3,False,mut)
    tx(4,429,L('Media final / inicial','Final / initial mean'),10.1,True)
    tx(122,429,'≤ '+fmt(cap,3),12.3,True,sea)
    tx(224,429,L('Descenso grupal de al menos 41,9 %','Group decline of at least 41.9%'),11.8,True,sea)
    tx(4,447,L('El límite corresponde a la media geométrica. El cociente de un niño pudo aumentar.','The bound applies to the geometric mean. The ratio could have risen in an individual infant.'),9.2,False,mut)
    end()
def E2():
    ds=E[3]
    start('Fig2',389)
    title(14,'A',L('¿Cuántos niños con la banda de AAT de unos 80 kDa se excluirían?','How many infants with the ~80 kDa AAT band would be excluded?'))
    tx(4,33,L('Si se exigiera actividad libre detectable en al menos un lavado','If inclusion required detectable free activity in at least one lavage'),9.7,False,mut)
    for x,s in [(5,L('Grupo','Group')),(135,L('Con banda','With band')),(238,L('Con actividad','With activity')),(391,L('Banda sin actividad','Band without activity'))]:tx(x,55,s,9.7,True,mut,'l' if x==5 else 'c')
    for j,t in enumerate(datos.read('davies.csv')):
        y=78+j*22
        if j==0:bar(3,y-14,463,20,gray)
        tx(5,y,L(['EPC','SDR resuelto'][j],['CLD','Resolved RDS'][j]),10.2,True)
        for k,x in [('AAT',135),('activity',238)]:tx(x,y,t[k]+' / '+t['N'],10.5,False,ink,'c')
        a=[d[t['group']] for d in ds]
        tx(391,y,str(min(a))+'–'+str(max(a)),11.4,True,sea,'c')
    tx(5,122,L('En 14–18 de los 26 niños con banda, ningún lavado mostró actividad detectable.','In 14–18 of 26 infants with a band, no lavage showed detectable activity.'),10.1,True,sea)
    title(156,'B',L('El mismo numerador responde a dos preguntas distintas','The same numerator answers two different questions'))
    tx(5,176,L('Ejemplo hipotético. Los mismos ocho niños con banda y sin actividad detectable en cada grupo.','Hypothetical example. Each group keeps the same eight infants with the band alone.'),9.6,False,mut)
    tx(335,198,L('Frecuencia','Proportion'),9.4,True,mut,'c')
    tx(429,198,L('Diferencia','Difference'),9.4,True,mut,'c')
    for j,den in enumerate([(20,17),(10,15)]):
        y=218+j*65
        tx(5,y,L(['Todos los niños clasificados','Solo quienes nunca tuvieron actividad detectable'][j],['All classified infants','Only infants with no detectable activity at any visit'][j]),10.3,True)
        for i,k in enumerate(den):
            yy=y+i*17+17
            tx(14,yy,L(['EPC','SDR resuelto'][i],['CLD','Resolved RDS'][i]),9.4,False,mut)
            for u in range(k):
                x=104+u*9.65
                if u<8:bar(x,yy-8,7.8,9,sea)
                else:bar(x,yy-8,7.8,9,white,rule)
            tx(340,yy,'8/'+str(k)+'   '+fmt(800/k)+'%',9.6,True,ink,'c')
        val=next(row for row in ds if row['CLD']==row['RDS']==8)
        tx(429,y+25,fmt(val[['all_pp','negative_pp'][j]],1,True)+' pp',11.5,True,blue,'c')
    line(3,331,467,331)
    tx(4,350,L('Diferencia en las nueve combinaciones posibles de recuentos','Difference across all nine possible combinations of counts'),10,True)
    for j,key in enumerate(('all_pp','negative_pp')):
        q=[d[key] for d in ds]
        tx(5+226*j,370,L(['Todos','Sin actividad'][j],['All','No activity'][j]),9.4,False,mut)
        tx(84+226*j,370,fmt(min(q),1,True)+L(' a ',' to ')+fmt(max(q),1,True)+' pp',10.3,True,blue)
    tx(5,386,L('pp, puntos porcentuales. Se resta la frecuencia en SDR resuelto de la frecuencia en EPC.','pp, percentage points. The difference is CLD minus resolved RDS.'),9,False,mut)
    end()
def E3():
    rows,perf=E[4:]
    start('Fig3',461)
    title(14,'A',L('¿Cuánta elastasa añadida inhibió cada muestra?','How much added elastase did each sample inhibit?'))
    tx(4,33,L('Diez prematuros. Cada fila reúne aspirados de un solo niño en un intervalo de hasta 12 horas.','Ten preterm infants. Each row represents one infant’s aspirates pooled within a 12-hour window.'),9.6,False,mut)
    dot(9,49,3.1,sea)
    tx(18,52,L('Inhibición medida','Measured inhibition'),9.4,True,sea)
    dot(168,49,3.1,blue,white,'s')
    tx(179,52,L('Máximo si solo actuara la AAT no complejada','Ceiling if only uncomplexed AAT contributed'),9.4,True,blue)
    scale=lambda v:164+v*.164
    for v in (0,500,1000):
        x=scale(v);tx(x,74,v,8.8,False,mut,'c');line(x,78,x,294,rule,.45,[1.5,2])
    for x,s in [(14,'ID'),(55,'AAT'),(106,L('Complejo','Complex')),(382,L('Máximo','Ceiling')),(440,L('Medida','Measured'))]:
        tx(x,74,s,9.2,True,mut,'c')
    for j,g in enumerate((False,True)):
        y=90+148*j
        bar(3,y-11,464,15,gray)
        tx(7,y,L(['Actividad libre cero','Actividad libre detectable'][j],['Zero free activity','Detectable free activity'][j]),9.3,True)
        for i,r in enumerate([r for r in rows if bool(r['free'])==g]):
            yy=y+18+i*18
            if r['id']=='D':bar(3,yy-11,464,16,fade)
            for x,s,b,col in [(14,'id',True,ink),(55,'A',False,ink),(106,'C',False,ink),(382,'A_minus_C',True,blue),(440,'capacity',True,sea)]:
                tx(x,yy,r[s],9.8,b,col,'c')
            x1,x2=scale(r['A_minus_C']),scale(r['capacity'])
            line(x1,yy-3.1,x2,yy-3.1,rule,1.45)
            close=abs(x1-x2)<7.5
            dot(x1,yy-3.1-(3.75 if close else 0),2.8,blue,white,'s')
            dot(x2,yy-3.1+(3.75 if close else 0),2.95,sea)
    tx(4,312,L('En D, 960 − 278 = 682. La inhibición medida fue 890, una diferencia de +208.','In D, 960 − 278 = 682. Measured inhibition was 890, a difference of +208.'),10.2,True,sea)
    tx(4,329,L('Unidades por g de albúmina. AAT y complejo en nmol. Inhibición en nmol equivalentes de AAT activa.','Per g albumin. AAT and complex in nmol. Inhibition in nmol active AAT equivalents.'),9.1,False,mut,maxw=460)
    title(360,'B',L('¿Cómo cambia el error al elegir a los niños de referencia?','How does the choice of comparators affect estimation error?'))
    tx(4,378,L('Error absoluto medio al excluir por turno a cada niño. Menos es mejor.','Mean absolute error when leaving each infant out in turn. Lower is better.'),9.6,False,mut)
    for x,t in [(5,L('Niños evaluados','Infants evaluated')),(196,L('Sin agrupar','All others')),(299,L('Por actividad','By activity')),(412,L('Y por complejo','Both tests'))]:
        tx(x,399,t,9.5,True,mut,'l' if x==5 else 'c')
    for j,r in enumerate(perf):
        y=419+j*19
        if j:bar(3,y-13,464,18,fade)
        tx(5,y,L(['Los diez','Siete con actividad cero'][j],['All ten','Seven with zero activity'][j]),9.7,True)
        for x,k in zip([196,299,412],['all','activity','both']):tx(x,y,fmt(r[k],j),10.5,True,ink,'c')
    tx(4,456,L('Al agrupar también por detección del complejo, el error bajó en uno de siete niños y subió en seis.','Matching on complex detection as well reduced error for one of the seven and increased it for six.'),9.3,False,mut)
    end()
def M1():
    vals,a,_,_=M
    start('Fig1',415)
    title(14,'a',L('En los tres peces cambió el sitio de las captaciones','Engulfment sites shifted in all three fish'))
    tx(5,33,L('La exposición a PST-1 precedió a ambas horas. Se activó en la segunda. Un símbolo por captación.','PST-1 exposure preceded both hours. Light activation began in hour two. One symbol per engulfment.'),9.6,False,mut)
    dot(141,49,3.1,sea);tx(149,52,L('Ramas','Branches'),9.5,True,sea)
    dot(228,49,2.95,blue,blue,'s');tx(237,52,L('Soma','Soma'),9.5,True,blue)
    tx(4,52,L('Pez','Fish'),9.3,True,mut);tx(380,52,L('Ramas + soma','Branch + soma'),9.3,True,mut,'c');tx(448,52,'Total',9.3,True,mut,'c')
    def events(r,s,x,y,dx,rad):
        for k in range(r+s):dot(x+k*dx,y,rad,sea if k<r else blue,None,'o' if k<r else 's')
    for i,k in enumerate(vals):
        y=72+i*18+i//2*9
        if i in [2,4]:line(3,y-15,467,y-15)
        if i%2==0:tx(10,y+8.5,k['fish'],11,True)
        tx(38,y,L('Antes','Before') if i%2==0 else L('Durante','During'),9.5)
        r,s=k['branch'],k['soma'];events(r,s,103,y-3,10.5,3.18)
        tx(380,y,f'{r} + {s}',10,False,ink,'c');tx(448,y,r+s,10.8,True,ink,'c')
    title(214,'b',L('Pez A. ¿Qué pudo ocurrirle a la célula de la fila 58?','Fish A. What could have happened to the cell in row 58?'))
    tx(5,234,L('Si volvió a contarse, debe corresponderle una de las seis filas de la segunda hora.','If counted again, it must match one of the six rows in the second hour.'),9.7,False,mut)
    bar(3,250,179,92,fade)
    tx(15,269,L('Antes   ·   fila 58','Before   ·   row 58'),10.6,True)
    events(int(a[0]['ramas']),int(a[0]['soma']),22,293,22,5)
    tx(15,318,L('6 en ramas y 0 en soma','6 on branches, 0 on soma'),10,True,sea)
    tx(15,334,L('Total de la célula = 6','Cell total = 6'),9.7)
    tx(206,260,L('Durante','During'),9.8,True,mut);tx(448,260,'Total',9.3,True,mut,'c')
    for i,r in enumerate(a[1:]):
        y=277+i*15.4
        tx(205,y,L('Fila ','Row ')+r['fila'],9.5,False)
        b,s=int(r['ramas']),int(r['soma'])
        events(b,s,266,y-3,15,3.7)
        tx(378,y,f'{b} + {s}',9.5,False,ink,'c')
        tx(448,y,b+s,9.8,True,ink,'c')
    line(3,370,467,370)
    tx(5,390,L('En cualquier pareja posible, el total de la célula bajaría de 6 a 4 o menos.','In any possible match, this cell’s total would fall from 6 to at most 4.'),10.4,True,sea)
    tx(5,407,L('En A, el total pasó de 15 a 16. Se desconoce si la célula de la fila 58 se contó en la segunda hora.','The total in A rose from 15 to 16. It is unknown whether the cell in row 58 was counted again.'),9.5,False,mut)
    end()
def M2():
    import numpy as np
    _,_,coord,vals=M
    start('Fig2',419)
    title(14,'a',L('¿A cuál de las dos células corresponde la marca de captación?','Which of the two cells does the engulfment mark belong to?'))
    a=np.load(root/'input/stack_4.npy',allow_pickle=False)
    assert a.shape==(36,96,96)
    projection=Image.fromarray(np.rint((a.max(0).astype(float)-a.min())/(a.max()-a.min())*255).astype('uint8')).resize((1728,1728),Image.Resampling.NEAREST)
    side=197;u=side/96;off=29
    c.drawImage(ImageReader(projection),5,H-off-side,side,side)
    for i,k in enumerate(coord):
        color=['#7DF5EE','#FFC46E'][i]
        for ty,shape in [('spot','o'),('segment','s')]:
            x=5+u*(float(k[ty+'_x'])-504+.5);y=off+u*(float(k[ty+'_y'])-610+.5)
            c.setStrokeColor(HexColor(color));c.setLineWidth(1.3)
            if shape=='o':c.circle(x,H-y,3.4,fill=0,stroke=1)
            else:c.rect(x-3,H-y-3,6,6,fill=0,stroke=1)
        tx(5+[18,81][i]*u,off+[30,68][i]*u+3,i+3,12.6,True,color,'c')
    x,y=5+u*48.5,off+u*48.5
    line(x-5,y,x+5,y,white,1.6);line(x,y-5,x,y+5,white,1.6)
    line(16,212,16+u*10/.51015645,212,white,2)
    tx(16,205,'10 µm',9,True,white)
    tx(226,39,L('Distancia a la marca + (µm)','Distance to the + mark (µm)'),10.5,True)
    for i,x in enumerate((391,443)):tx(x,61,i+3,11,True,[sea,coral][i],'c')
    for i,key in enumerate(['movement_um','surface_um']):
        y=80+i*21;dot(229,y-3,3.1,mut,white,['o','s'][i])
        tx(241,y,L(['Punto de movimiento','Centro de superficie'][i],['Movement point','Surface center'][i]),9.2)
        for j,x in enumerate([391,443]):tx(x,y,fmt(float(vals[j][key]),2),10.3,i==j,[sea,coral][j] if i==j else ink,'c')
    line(224,116,466,116)
    tx(226,135,L('Continuidad de la señal en 3D','Signal continuity in 3D'),10.5,True)
    tx(226,151,L('Umbral de intensidad para conservar la conexión','Intensity threshold that preserves a connection'),9.3,False,mut,maxw=239)
    for i,k in enumerate(vals):
        y=173+23*i;col=[sea,coral][i];level=k['level']
        tx(227,y+3,i+3,10.3,True,col);bar(246,y-4,level*.405,8,col);tx(253+level*.405,y+3,level,10.2,True,col)
    tx(226,218,L('La señal favorece a la célula 4. Falta confirmar el enlace.','Signal favors cell 4. The link remains unconfirmed.'),9.3,True,ink,maxw=239)
    tx(5,241,L('Campo M3, marca 14, imagen 65. Proyección máxima de 36 planos.','Field M3, mark 14, frame 65. Maximum projection of 36 planes.'),9.4,False,mut)
    title(273,'b',L('La dirección del cambio de esfericidad depende de la candidata','The direction of sphericity change depends on the candidate'))
    xx=lambda t:49+33.1*t;yy=lambda v:372-(v-.35)*210
    bar(xx(4.5),295,xx(9.5)-xx(4.5),80,gray)
    for t in [.35,.5,.65]:line(45,yy(t),xx(9.5),yy(t),rule,.55);tx(37,yy(t)+3,fmt(t,2),9,False,mut,'r')
    line(xx(4),293,xx(4),376,ink,.9,[2,2])
    tx(xx(4),289,L('Marca','Mark'),9.1,True,ink,'c')
    tx(xx(7),289,L('Cinco imágenes posteriores','Five later frames'),9,False,mut,'c')
    for t in range(10):tx(xx(t),389,61+t,9.2,t==4,ink,'c')
    for j,k in enumerate(vals):
        col=[sea,coral][j];v=[k['f'+str(61+t)] for t in range(10)]
        for t in range(9):line(xx(t),yy(v[t]),xx(t+1),yy(v[t+1]),col,1.55)
        for t,z in enumerate(v):dot(xx(t),yy(z),2.2,col,None,['o','d'][j])
        y=yy(v[-1])+[-6,12][j];tx(380,y,j+3,10.7,True,col);tx(462,y,fmt(k['change'],1,True)+'%',11.3,True,col,'r')
    tx(5,410,L('Cambio de la media geométrica de la esfericidad de las imágenes 61–65 a las 66–70.','Change in geometric mean sphericity from frames 61–65 to frames 66–70.'),9.1,False,mut,maxw=460)
    end()
def S25():
    rows=E[4];d=rows[0]
    start('S25',635)
    tx(5,16,L('S25     /     ASPIRADOS TRAQUEALES     •     ANÁLISIS EXPLORATORIO','S25     /     TRACHEAL ASPIRATES     •     EXPLORATORY ANALYSIS'),9.6,True,sea)
    tx(5,43,L('¿Basta la antitripsina para explicar la inhibición?','Can antitrypsin alone account for inhibition?'),16.7,True,ink)
    tx(5,65,L('En una mezcla por prematuro comparamos la capacidad de inhibir elastasa neutrofílica humana','For each preterm infant, we compared inhibition of added human neutrophil elastase in pooled'),10)
    tx(5,79,L('añadida con el máximo atribuible a la α1-antitripsina (AAT) que podría seguir disponible.','aspirates with the most that potentially available α1-antitrypsin (AAT) could account for.'),10)
    title(111,'A',L('Supuestos y unidades','Assumptions and units'))
    for i,t in enumerate(L([
        'A es la AAT inmunorreactiva y C la elastasa estimada en complejo con AAT, ambas en nmol/g de albúmina.',
        'R es la inhibición en nmol equivalentes de AAT activa/g. Con una molécula de AAT por enzima, escalas',
        'comparables y sin reutilización del complejo, A − C es un máximo. Atribuye actividad plena incluso a la AAT',
        'restante que podría estar inactiva. Si solo contribuyera la AAT, se esperaría R ≤ A − C.'],
        ['A is immunoreactive AAT and C is the estimate of elastase bound to AAT, both in nmol/g albumin.',
         'R is inhibition in nmol active AAT equivalents/g. Assuming one AAT molecule per enzyme, comparable',
         'scales and no reuse of bound AAT, A − C is an upper bound. This credits all remaining AAT with full activity,',
         'including any inactive material. If only AAT contributed, we would expect R ≤ A − C.'])):
        tx(5,131+14*i,t,9.65,False,ink,maxw=460)
    for x,s in zip([20,74,124,180,235,304,369,435],['ID','A','C','R','A − C',L('Brecha','Gap'),L('e = 5 %','e = 5%'),L('e = 10 %','e = 10%')]):tx(x,198,s,9.6,True,mut,'c')
    line(4,205,466,205)
    for j,k in enumerate(rows):
        y=219+16*j
        if j==0 or j%2==1:bar(4,y-11,462,15,fade if j==0 else gray)
        for x,s in zip([20,74,124,180,235,304,369,435],['id','A','C','capacity','A_minus_C','gap','gap_worst_5','gap_worst_10']):
            v=k[s]
            if x>=300:v=fmt(v,int(x>310),True)
            tx(x,y,v,9.5,x==20 or j==0,sea if x>=300 and k[s]>0 else ink,'c')
    tx(5,382,L('Brecha = R − (A − C). Las dos últimas columnas muestran el mínimo bajo cada supuesto de error.','Gap = R − (A − C). The last two columns give the minimum under each error scenario.'),9.25,False,mut,maxw=458)
    title(412,'B',L('¿Qué haría desaparecer la diferencia en D?','What could remove the difference in D?'))
    for i,t in enumerate(L([
        'En D, 890 − (960 − 278) = 208. Con A y R fijos, para que bastara la AAT, la fracción unida tendría que ser',
        'como máximo 1 − 890/960 = 7,3 %. La fracción estimada a partir de la tabla es 278/960 ≈ 29,0 %.',
        'C procede de A y de una fracción densitométrica. Para conservar esa dependencia, redujimos la fracción',
        'C/A en cinco puntos porcentuales, con un mínimo de cero. También restamos cinco unidades a R y',
        'sumamos cinco a A. Después redujimos R y aumentamos A en la misma proporción e, con R ≥ 0.'],
        ['In D, 890 − (960 − 278) = 208. At fixed A and R, AAT alone could suffice only if the bound fraction',
         'were at most 1 − 890/960 = 7.3%. The fraction implied by the table is 278/960 ≈ 29.0%.',
         'C is derived from A and a densitometric fraction. To preserve that dependence, we lowered the fraction',
         'C/A by five percentage points, flooring it at zero. We also subtracted five units from R and added five to A.',
         'We then lowered R and increased A by the same proportion e, keeping R non-negative.'])):tx(5,432+14*i,t,9.7,False,ink,maxw=460)
    tx(5,511,'max(0, R − 5) × (1 − e) − (A + 5) × (1 + e) × [1 − max(0, C/A − '+fmt(.05,2)+')]',10.2,True,sea,maxw=458)
    for i,t in enumerate(L([
        'La brecha de D sigue positiva con e = 5 % y puede desaparecer con e = 10 %. En H basta variar A y R',
        'cinco unidades manteniendo fija la fracción. Son escenarios hipotéticos. No estiman el error de los ensayos.',
        'Una brecha positiva cuestiona la explicación exclusiva por AAT o los supuestos de medición. No identifica',
        'otro inhibidor. Una brecha negativa tampoco excluye que intervengan otros inhibidores.'],
        ['D retains a positive gap at e = 5% but can lose it at 10%. In H, varying A and R by five units suffices',
         'with the fraction held fixed. These scenarios are hypothetical. They do not estimate assay error.',
         'A positive gap challenges either an AAT-only explanation or the measurement assumptions. It cannot',
         'identify another inhibitor. A negative gap also remains compatible with contributions from other inhibitors.'])):tx(5,535+14*i,t,9.5,False,ink,maxw=460)
    line(5,592,466,592)
    tx(5,608,L('Fuente   Sluis et al. [7], tablas 1–3. Diez prematuros con SDR, antes del día 28, con ensayos completos.','Source   Sluis et al. [7], tables 1–3. Ten preterm infants with RDS and complete assays before day 28.'),9.1,False,mut,maxw=458)
    tx(5,624,'doi.org/10.1183/09031936.94.07020251      •      Figuras_S25.zip      /      datos.py      /      S25.csv',9.1,True,mut)
    end()
if __name__=='__main__':
    el=(root/'input/groneck.csv').exists()
    if el:E=datos.neonatal()
    else:M=datos.micro()
    for es in (True,False):
        if el:E1();E2();E3();S25()
        else:M1();M2()
```
