## Supplementary Data 4 for "What do neuronal engulfment sites reveal about individual microglia in the developing brain?": README.md

## 26 December 2026 · Reading the panels

Figure 1 compares two periods of the same experiment. The light was switched on after exposure to PST-1. Figure 2 compares geometric means across frames 61–65 and 66–70. The image mark occurs in frame 65. Numerical inputs are unchanged.

# Supplementary Data 4 | Reading guide

These are the plotting files for the article. In a fresh directory, run python -B datos.py, then python -B figuras.py with the dependencies in requirements.txt and Arial regular and bold. Set FONTS to the directory containing arial.ttf and arialbd.ttf. Input tables are derived from Supplementary Data 1 and 3. The numerical files describe both figures.

# Figuras reproducibles · 20 diciembre 2026

Extraer en una carpeta aparte. Ejecutar desde esa carpeta con Python 3.12. Los cálculos no requieren conexión. Los archivos CSV son también la alternativa tabular a las figuras.

1. python -B datos.py
2. python -B figuras.py

El primer paso usa la biblioteca estándar. El segundo necesita las dependencias indicadas en requirements.txt y las fuentes Arial normal y negrita, arial.ttf y arialbd.ttf. La variable FONTS permite señalar su carpeta. Los archivos de fuente no se redistribuyen. Se generan figuras en inglés y español, PDF vectorial con datos de imagen cuando aplica, TIFF a 600 ppp y PNG para lectura. Los archivos con sufijo proof son vistas reducidas.

Unpack into a separate folder and run the two commands above. The first recreates tables from the input directory using the Python standard library. The second uses requirements.txt and the two Arial files in the directory named by FONTS. The reference checksums describe the supplied version. Rendering can vary with font or library version. The source data, assumptions and derived quantities follow.

La figura 1 reúne las 36 filas de recuentos de Möller et al., figura 3, datos fuente 4. Tomamos los registros de 36_filas.csv de Supplementary_Data_3.zip. Solo mostramos las seis correspondencias posibles de la fila 58. Ninguna se atribuye como observada. El orden de las marcas en el dibujo agrupa los eventos por sitio, sin representar su orden temporal.

La figura 2 usa el recorte M3.14 (stack_4.npy) y las tablas de Supplementary_Data_1.zip, derivados de S-BIAD564 y de las trayectorias de Brambach. La columna de archivo C de las tablas de imagen identifica el campo M3 y no se ha asociado con el pez C de recuentos. La proyección de máximos usa la escala lineal completa del recorte, ampliación por vecino más próximo y la misma escala física del trabajo previo. Los marcos 61–70 incluyen información posterior a la marca. La conexión óptica no resuelve identidad.

Möller et al. https://doi.org/10.7554/eLife.82094
https://www.ebi.ac.uk/biostudies/bioimages/studies/S-BIAD564
https://github.com/max-brambach/microglia_centrosome/tree/b588b46398af76b96a3a69bb59b8e64852adda6c

Figure 1 uses worksheet row IDs from Supplementary Data 3. Figure 2 uses the M3.14 image crop, coordinates and time series from Supplementary Data 1. Separate series, no assumed linkage. No synthetic tracks.
